# Non-Ordinary Visual Spaces, Self-Motion and Sense of Agency in Near-Death Experiences

**DOI:** 10.64898/2026.11.26.769601

**Authors:** France Lerner, Paulo Cezar Rocha dos Santos, Guillaume Tahar

**Affiliations:** Contemplative Neuroscience and Neurophenomenology Lab, Department of Education, University of Haifa, Haifa, Israel; IDOR – D’Or Institute for Research and Education, Rio de Janeiro, Brazil; IDOR Pioneer Science Initiative, Rio de Janeiro, Brazil; Guangdong Technion -Israel Institute of Technology (GTIIT), Shantou, Guangdong, China

**Keywords:** Near-Death Experiences, Non-Ordinary States of Consciousness, Non-Ordinary Visual Spaces, Self-Motion, Self-Location, Sense of Agency, Visual-Field Geometry

## Abstract

Near-death experiences (NDEs) are a subset of non-ordinary states of consciousness in which people frequently report unusual perceptions of space and self-motion. How the occurrence of self-motion varies across the visual-field boundary configurations described in first-person accounts remains underinvestigated.

Alongside a semi-structured digital questionnaire, participants represented their NDE visual spaces schematically, outlining visual-field boundaries and marking self-location and self-motion direction. Across successive reconstructions, we examined visual-field geometry and extent in relation to self-location, the subjective experience of where one feels located, and self-motion, the perceived movement of the self through visual space. In spaces with reported self-motion, we also examined whether the movement was experienced as voluntarily initiated or controlled.

Self-motion predominated in conical visual fields and in fields bounded by more strongly curved elliptic arcs. Self-motion was absent in most fields bounded by flatter elliptic arcs and in most fully ellipsoidal fields. Among spaces with self-motion, passive agency predominated in conical fields. Active agency was more frequent in ellipsoidal than in conical fields and was reported in half of the fully ellipsoidal fields with self-motion. Sparse data limited these exploratory comparisons. The analysis yielded no clear evidence of an association between perceived velocity magnitude and agency.

These findings suggest that visual-field geometry is associated with whether self-motion occurs during the NDE Core and, when it occurs, with whether it is experienced as voluntarily initiated or controlled. The reconstruction approach provides a framework for investigating the spatial organization of first-person experience in NDEs.

## 1 INTRODUCTION

Non-ordinary states of consciousness (NOSC) differ from ordinary waking consciousness in perceptual, cognitive, affective, embodied, or self-related features (Timmermann et al., 2023). The Inventory of Non-ordinary Experiences (INOE) adopts a phenomenological distinction between departures from ordinary experience and their attributed causes or meanings (Taves et al., 2023)..

Near-death experiences (NDEs) have been described as episodes of disconnected consciousness with rich experiential content and often mystical features, typically occurring in situations involving actual, potential, or perceived physical threat (Martial et al., 2025). They may be followed by lasting changes in attitudes and behaviour (Greyson, 2013). The present study includes NDEs reported in life-threatening circumstances and NDE-like experiences reported in their absence. In a retrospective comparison of these groups, Charland-Verville et al. (2014) found no significant differences in total scores or individual feature frequencies on the Greyson Near-Death Experience Scale. In our sample, we observed no differences in the visuospatial features depicted in the graphic representations of NDEs and NDE-like experiences.

In ordinary waking vision, the visual field is the region of space visible at a given moment during steady fixation (Spector, 1990). Clinical disturbances of visual perception illustrate how the spatial organization of visual experience can depart from that of ordinary vision (ffytche et al., 2010). In reports of near-death experiences (NDEs), these departures concern the geometry and extent of the experienced visual field itself. Reported configurations range from constricted conical fields to expanded fields bounded by elliptic arcs and fully ellipsoidal fields (Lerner et al., 2026). Some accounts describe omnidirectional (360*^◦^*) vision (see Supplementary Material, Subject NDE Sequence Descriptions).

The ineffability of NDEs poses a methodological challenge. In our sample, 41 of 50 participants (82.0%) gave the maximum rating to Item 20 of the Near-Death Experience Content (NDE-C) Scale (Martial et al., 2020), “You sense that the experience cannot be described adequately in words” (see Supplementary Material, NDE-C Scale, Item 20). Vision was the dominant modality and was reported in all NDE spaces (100%). Auditory, tactile, olfactory, gustatory, thermosensory, and nociceptive experiences were less frequent and more variable (see Supplementary Material, Sensory Modalities Questionnaire). This motivates a focus on visual phenomenology, as the visuospatial and temporal organization of NDE spaces remains understudied.

Graphical reconstructions complement verbal accounts and allow researchers to document first-person visual experience systematically. In the Dreamachine project, developed with Anil Seth and colleagues, participants drew their visual experiences after immersive stroboscopic stimulation. An analysis of 10,598 drawings characterized the geometry of the induced phenomena (Grove et al., 2026), providing a methodological precedent despite differences in experimental conditions.

Our previous study distinguished Out-of-Body Experiences (OBEs), involving a parasomatic viewpoint referenced to the physical body and surrounding space, from the NDE Core, in which the first-person perspective (1PP) is centered on a self-location no longer anchored to the physical body or physical space (Lerner et al., 2021; Huang et al., 2017). Self-location denotes the subjective experience of where one is situated (Ionta et al., 2011; Blanke, 2012; Pfeiffer et al., 2014). During OBEs and NDEs, it may shift to an extracorporeal parasomatic position constituting the center of awareness, potentially accompanied by disownership of the physical body (Green, 1968; Guterstam and Ehrsson, 2012). Here, self-location refers to the extracorporeal first-person position from which NDE visual spaces are experienced, independently of their occurrence during OBE phases.

Previous studies documented self-motion in tunnel experiences (Drab, 1981) and mapped its trajectories in reconstructed NDE visual fields (Lerner et al., 2026). We examine how self-location and self-motion occurrence vary with visual-field geometry and extent, situating these questions within research on ego-motion (Warren, 1990). In movement planning, target locations can be represented in eye-centred or body-centred coordinates (Cohen and Andersen, 2002). Our analysis uses the experiencer’s reported first-person viewpoint as the reference frame for self-motion direction.

In vision science, self-motion perception is investigated through optic flow, the global pattern of visual motion generated as an observer moves relative to the environment (Gibson, 1950, 1979). During straight locomotion through a stationary environment, the pattern expands radially ahead of a forward-moving observer and contracts ahead of a backward-moving observer (Gibson, 1954). Optic flow is a major visual cue for estimating self-motion, including heading, the direction of travel (Warren, 1976; Warren and Hannon, 1988; Lappe et al., 1999). Ego-motion perception also draws on vestibular information (Mergner et al., 1995).

Self-motion can also be experienced without physical displacement. Vection denotes this illusion of self-motion (Palmisano et al., 2015). Visually induced vection can be strengthened by broad peripheral stimulation (Brandt et al., 1973a) and longer exposure to optic flow (Seno et al., 2018). Other forms include auditory vection (Väljamäe, 2009), arthrokinetic vection induced by passive limb movement (Brandt et al., 1977), and biomechanical vection induced by stepping on a rotating platform while seated (Riecke et al., 2011). Thus, sensory cues can induce or enhance self-motion illusions alone or in combination (Keshavarz et al., 2014). In this study, we define self-motion phenomenologically as perceived movement relative to the experienced environment, without presupposing optic flow, vestibular input, or other established mechanisms. Active and passive agency denote, respectively, the presence and absence of a sense of voluntarily initiating or controlling self-motion.

We hypothesized that self-motion profiles would vary with visual-field boundary geometry: fast, directional self-motion along predominantly linear, axis-aligned trajectories in constricted conical fields; fewer reports of fast self-motion in expanded fields bounded by ellipsoidal arcs; and less frequently reported self-motion in fully ellipsoidal, omnidirectional (360*^◦^*) fields. We examined whether the occurrence of self-motion and, among spaces with reported self-motion, the proportion of active agency varied across visual-field geometries. We also tested whether reporting a fast self-motion descriptor was associated with active agency after accounting for visual-field geometry.

## 2 METHODS

### 2.1 Participants and recruitment

Participants were eligible if they were aged 18 years or older and fluent in English. The exclusion criteria were a diagnosis of intellectual disability and being under legal guardianship. Recruitment took place through the International Association for Near-Death Studies (IANDS, USA) website under the announcement “The sense of space, feelings of motion, emotions, and sensations in NDEs” (IANDS research participation page). NDE screening used the Greyson Near-Death Experience Scale (Greyson, 1983) and Near-Death Experience Content Scale (NDE-C; Martial et al., 2020), with respective cutoffs of *≥* 7 and *≥* 27.

All 101 volunteers completed the preliminary questionnaire (66 female, 33 male, 2 non-binary, *M*_age_ = 53= 52.3 years, *SD* = 13.9). The remaining 47 did not schedule a session, and their reasons were not recorded. The 1.5–3-hour synchronous session may have contributed to the lower completion rate. The Ethics Committee of the Unit for Interdisciplinary Studies at Bar-Ilan University, Ramat Gan, approved the study (IRB No. ISU202208001). All participants gave informed consent. Participation was voluntary and remote, and participants could withdraw at any time. Data were anonymized upon collection, and drawings were subsequently converted to grayscale (Adobe Photoshop 2024, v25.4).

### 2.2 Design and theoretical framework

The study adopted a phenomenological-experimental design to characterize the spatial and perceptual organization of out-of-body experiences (OBEs) and near-death experiences (NDEs) as first-person phenomena. It combined phenomenology of embodied perception (Husserl, 1982) with ecological and embodied approaches (Gibson, 2014; Thompson, 2010; Madary, 2016), conceptualizing experience as perspectival, horizon-structured, and spatially organized.

First-person reports were treated as structured data to identify recurring visual-field configurations, operationalized as quantitative variables following experimental phenomenology (Albertazzi et al., 2011; Albertazzi, 2013, 2021) and neurophenomenological approaches that preserve experiential structure (Thompson, 2010).

### 2.3 Procedure and data acquisition

Data were collected during synchronous Google Meet sessions combining a structured Google Forms questionnaire with guided graphical reconstruction (Supplementary Material, *Main Questionnaire*). Participants received standardized instructions and a reference sheet containing NDE space pictograms, symbolic conventions (Supplementary Material, *Catalogue*), and illustrative OBE and NDE configurations (Supplementary Material, *Examples*) beforehand.

The researcher facilitated task comprehension and correct symbol usage without interpreting or classifying participants’ experiences. Participants were unaware of the hypotheses. Neither interviewer blinding nor inter-rater reliability procedures were implemented, representing methodological limitations. Sessions lasted approximately 1.5–3 hours, depending on experiential complexity.

### 2.4 Experiential structuring

Participants segmented their experiences into discrete experiential units corresponding to out-of-body experience (OBE) and/or near-death experience (NDE) phases, following questionnaire instructions (Supplementary Material, *Main Questionnaire*, pp. 3–4). OBEs were classified as Dissociative or Associative according to predefined definitions (Supplementary Material, *Main Questionnaire*, p. 2). The units were ordered chronologically relative to the NDE core sequence and reconstructed on separate pages, maintaining a one-to-one correspondence between experiential units and graphical reconstructions.

### 2.5 Graphical reconstruction

Participants reconstructed OBEs and NDEs using a blue pen (1.00 mm tip).

For OBE reconstructions, participants reviewed illustrative examples (Supplementary Material, *Examples*, pp. 1, 5), then outlined the physical space in which the OBE occurred using standardized symbols: a circle for the physical body, a cross for self-location, an arrow for self-motion direction, and squares for other beings (e.g., medical staff or animals).

For NDE reconstructions, participants reviewed illustrative examples (Supplementary Material, *Examples*, pp. 2–4), then consulted the catalogue of NDE pictograms (Supplementary Material, *Catalogue*, pp. 1–3) to select, for each experiential sequence, the pictogram best matching the boundaries of the space in which they experienced themselves. This selection provided a standardized geometric framework for quantitative classification and comparison across participants.

The catalogue provided standardized pictograms representing different visual-space boundary geometries (Supplementary Material, *Catalogue*, pp. 1–3). For each experiential sequence, participants could select the pictogram closest to the space they had perceived. If they selected one, they redrew it, refining its geometry to match the space as they had experienced it. They could also represent a spatial configuration absent from the catalogue or choose not to represent a space. The same pictogram could be reused across sequences when the experienced space recurred.

Participants completed their individualized reconstructions by adding self-locations (numbered crosses), self-motion trajectories (arrows), rotations, perceived mental imagery such as entities (squares), and other phenomenological features. All drawings used a fixed vertical frame aligned with gravity. The bottom of the page represented the ground or physical floor, and the top represented the ceiling, sky, or upward extension, maintaining a vertical frame aligned with gravitational orientation.

The pictograms thus provided a standardized geometric framework for classification and comparison without restricting participants to predefined configurations, whereas the individualized drawings constituted the primary empirical records analyzed.

### 2.6 Questionnaire and variables

The questionnaire combined closed- and open-response items completed alongside each graphical reconstruction. Closed items recorded the number of self-locations, the presence or absence of self-motion, perceived velocity, trajectory direction, sense of agency, emotional valence and intensity, and sensory modalities. Open responses described each experiential sequence; only spelling corrections were made, preserving participants’ original wording.

Self-motion was classified as present or absent. Analyses of perceived velocity and agency were restricted to spaces with reported self-motion. Perceived velocity magnitude was distinguished from the temporal characteristics of movement. Perceived velocity was classified as high if at least one of the following descriptors was selected (“fast,” “extremely fast,” or “at the speed of light”). These categories represent subjective reports rather than measured physical velocities.

Agency over self-motion was classified as active or passive. Responses described the direction of self-motion relative to the participant’s viewpoint and the shape of the path. The number of self-locations was retained as a count, and spaces were also classified as having single or multiple self-locations.

Visual-field extent was measured from the graphical reconstructions and distinguished from the position of self-location relative to the depicted boundary. Self-location positions in B and C spaces were described qualitatively because several drawings did not permit unambiguous classification as inside, on, or outside the boundary.

### 2.7 Data analysis

We analyzed visual spaces in R by category (A, B, C1–C4, and C5) and compared conic spaces (A) with pooled ellipsoidal spaces (B and C1–C5). Descriptive summaries included all eligible spaces, with denominators specific to each variable. Because participants could contribute multiple spaces, we distinguished space counts from participant counts throughout. We did not impute missing measurements and retained documented discrepancies between questionnaire responses and graphical records.

Self-motion prevalence was calculated across all eligible spaces. Agency proportions were calculated among spaces with reported self-motion and an available agency response. The number of self-locations and the proportions of single and multiple self-locations were summarized by visual-space category. Comparisons of self-motion prevalence and active agency between conic and ellipsoidal geometries used logistic generalized estimating equations with an independence working correlation and participant-level clustering.

For the primary description of visual-field extent, we averaged available angles within each space, giving spaces equal weight regardless of the number of recorded self-locations. Individual angles provided a complementary description. We compared B and C1–C4 spaces using an identity-link generalized estimating equation with an independence working correlation and participant-level clustering. The sensitivity analysis excluded spaces with incomplete numerical coverage among registered measurements. We documented discrepancies between questionnaire and drawing-based location counts separately without imputing additional angles. We summarized C5 measurements separately and excluded them from the comparison.

Among spaces with reported self-motion, we used a logistic generalized estimating equation with an independence working correlation and participant-level clustering to compare the odds of active agency between spaces with and without at least one reported fast self-motion descriptor, adjusting for visual-space geometry. For the clustered models, we used the Mancl–DeRouen small-sample correction for covariance estimates (Mancl and DeRouen, 2001). Confidence intervals and two-sided tests for regression coefficients were based on an approximate Student’s *t* distribution with *G − p* degrees of freedom, where *G* is the number of contributing participants and *p* is the number of estimated regression coefficients. No multiplicity adjustment was applied across research questions or sensitivity analyses.

Model diagnostics included convergence, cluster leverage, and leave-one-participant-out analyses to assess sensitivity to individual participants and identify separation or unstable estimation. Clustered estimates were interpreted cautiously where outcome cells were sparse; the small-sample correction was not assumed to eliminate instability associated with rare outcomes. All inferential analyses were exploratory, and interpretation considered effect estimates, confidence intervals, and sensitivity analyses rather than statistical significance alone.

For each C5 occurrence, we counted all earlier and later spaces within the participant’s sequence, including nonadjacent spaces. A space could contribute to several C5 anchors, so counts represent occurrence pairs that are neither independent nor mutually exclusive. We summarized initial and final C5 occurrences separately for all sequences and for multispace sequences. Sequence-context comparisons were descriptive.

## 3 RESULTS

### 3.1 Self-location and self-motion

Of the 50 participants in the study, 47 contributed 108 spaces across the four principal categories: 28 A, 31 B, 20 C1–C4, and 29 C5 spaces. Multiple self-locations were reported in 82.1% of A spaces (23/28), 45.2% of B spaces (14/31), 35.0% of C1–C4 spaces (7/20), and 17.2% of C5 spaces (5/29; Figure 1).

**Figure 1.**
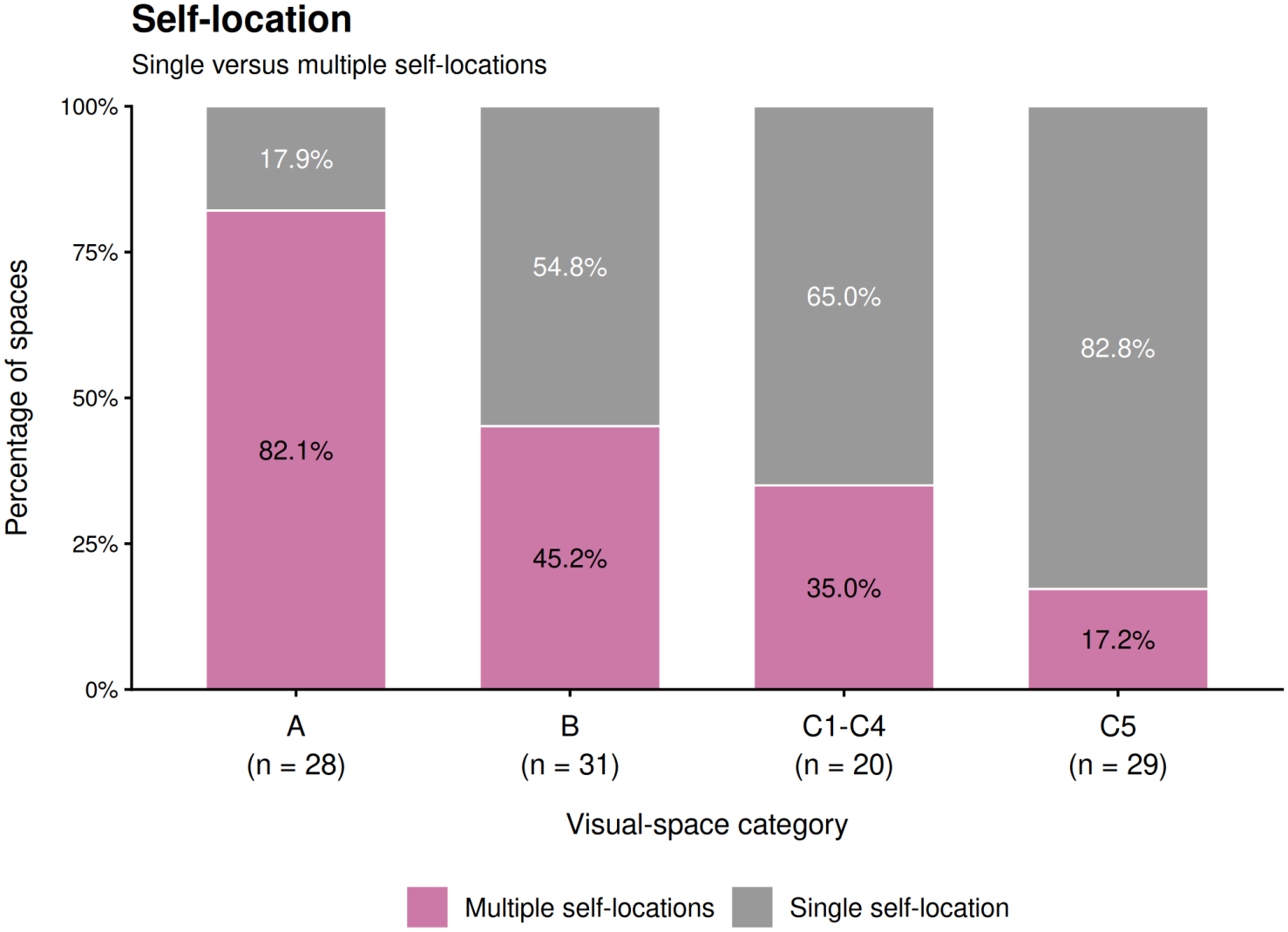
Single versus multiple self-location by visual-space category. A spaces were predominantly associated with multiple self-locations, whereas C5 spaces were predominantly associated with a single self-location.

Self-motion was reported in 67 of 108 spaces: 27/28 A (96.4%), 19/31 B (61.3%), 9/20 C1–C4 (45.0%), and 12/29 C5 (41.4%, Figure 2). It predominated in A and B, while its absence predominated in C1–C4 (11/20, 55.0%) and C5 (17/29, 58.6%). Self-motion was more frequent in conic than pooled ellipsoidal spaces (96.4% vs. 50.0%, exploratory participant-clustered odds ratio [OR] 27.00, 95% confidence interval [CI] 3.12–233.9, *p* = .0035), see Supplementary Table S10. Excluding the participant who contributed the only conic space without self-motion precluded a finite logistic odds ratio.

**Figure 2.**
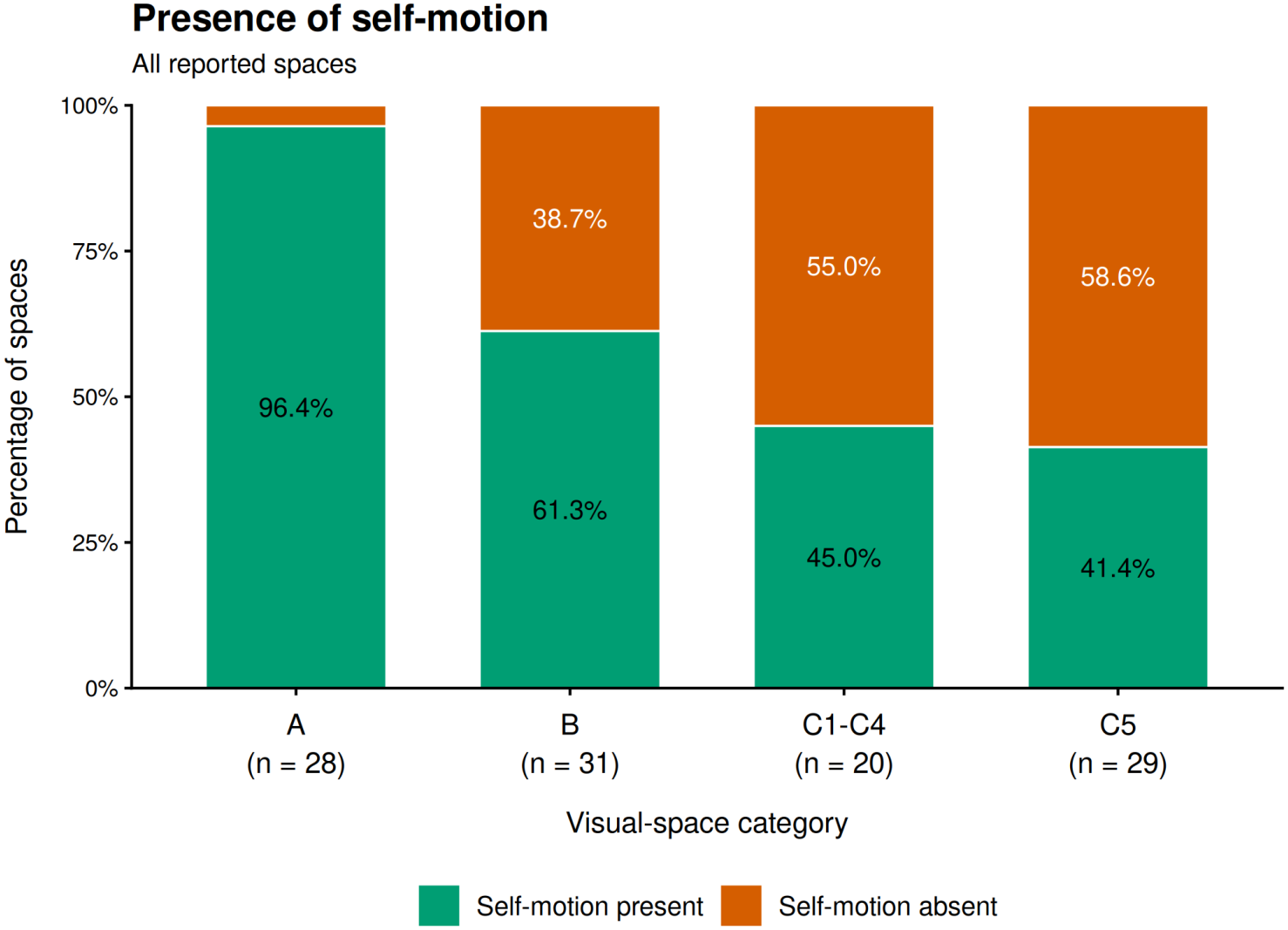
Presence and absence of self-motion by visual-space category. Self-motion was reported in most A and B spaces, while its absence predominated in C1–C4 and C5 spaces.

### 3.2 Agency during self-motion

Agency responses were available for all 67 spaces with reported self-motion from 38 participants. Active agency was reported in 1/27 A (3.7%), 6/19 B (31.6%), 2/9 C1–C4 (22.2%), and 6/12 C5 spaces (50.0%, Figure 4). Passive agency predominated in A, B, and C1–C4. Active and passive agency were equally frequent in C5. We excluded 18 agency responses from spaces without reported self-motion.

Among spaces with reported self-motion, active agency was reported in 1/27 conic spaces (3.7%) and 14/40 pooled ellipsoidal spaces (35.0%). The exploratory participant-clustered model estimated an odds ratio of 0.0714 for conic relative to pooled ellipsoidal spaces (95% CI 0.0097–0.528, *p* = .011). In the sensitivity analysis, excluding the participant who contributed the only conic space with active agency left no conic spaces with active agency, and the model could no longer estimate a finite log odds ratio. Both geometry comparisons were sensitive to the exclusion of a single participant. Participant-clustered results for self-motion, agency, velocity magnitude, and visual-field extent are summarized in the Supplementary Tables and Figures (table entitled “Participant-clustered comparisons of self-motion, agency, velocity magnitude, and visual-field extent”).

### 3.3 Velocity magnitude

High velocity (“Fast,” “Extremely Fast,” or “At the Speed of Light”) was reported in 34 spaces: 16 of 27 A spaces (59.3%), 8 of 19 B spaces (42.1%), 4 of 9 C1–C4 spaces (44.4%), and 6 of 12 C5 spaces (50.0%, Figure 3). Among 67 spaces with reported self-motion from 38 participants, there was no clear evidence of an association between reporting a fast self-motion descriptor and active agency after adjustment for visual-space geometry (OR = 1.04, 95% CI 0.18–5.93, *p* = .960).

**Figure 3.**
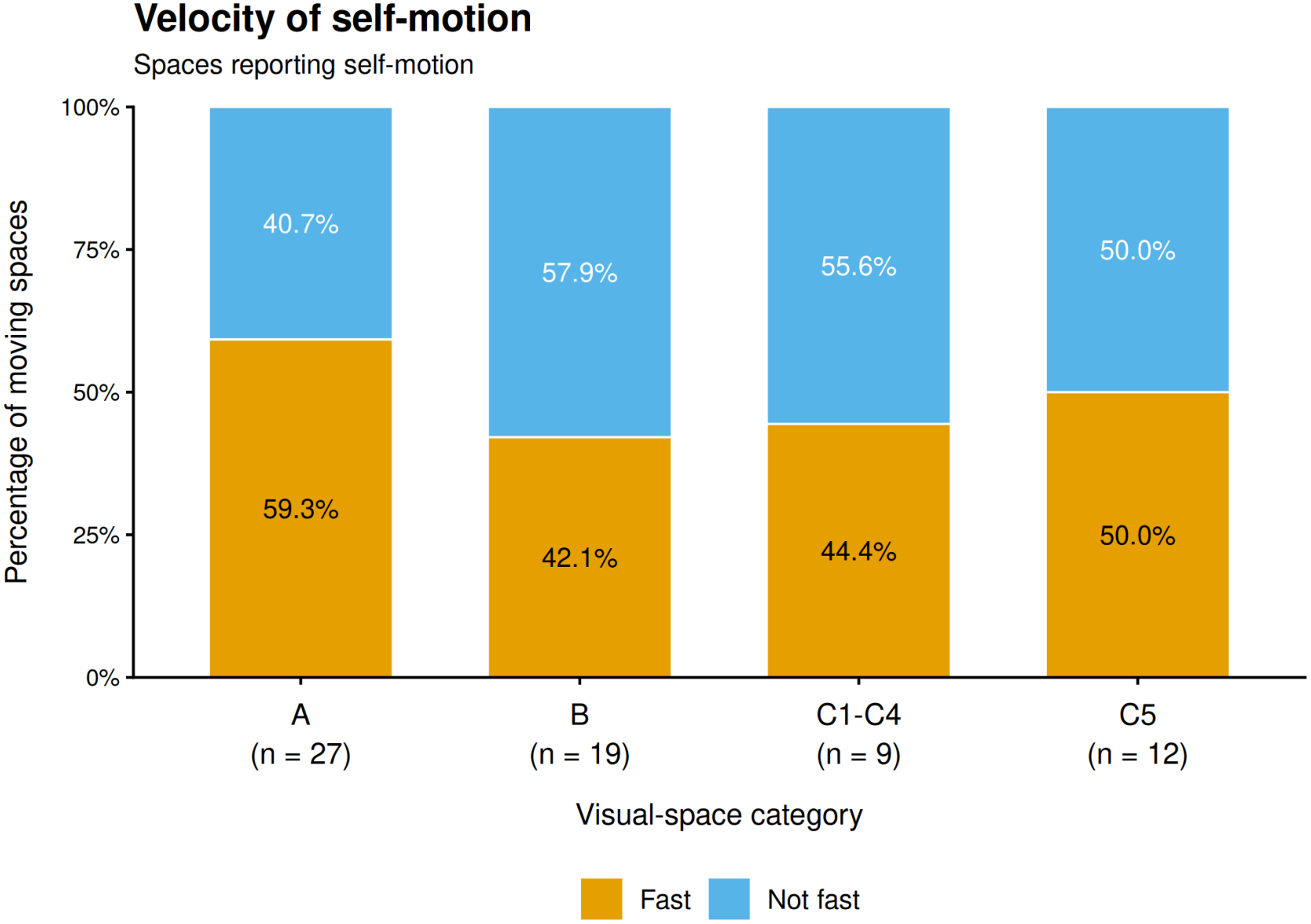
Perceived self-motion velocity by visual-space category. At least one fast descriptor (“fast,” “extremely fast,” or “at the speed of light”) was selected in 16 of 27 A spaces (59.3%), 8 of 19 B spaces (42.1%), 4 of 9 C1–C4 spaces (44.4%), and 6 of 12 C5 spaces (50.0%).

### 3.4 Visual-field extent

Available angular measurements covered 28 B spaces and 19 C1–C4 spaces, contributed by 31 participants. Using within-space means, visual-field extent averaged 204.8*^◦^* in B (*SD* = 105.5*^◦^*; range 8–360*^◦^*) and 131.0*^◦^* in C1–C4 spaces (*SD* = 49.3*^◦^*; range 50.5–225*^◦^*). The distributions overlapped substantially. The primary distributions of within-space means and the complementary distributions of individual measurements are presented in the Supplementary Tables and Figures (figures entitled ”Visual-field extent in B and C1–C4 spaces” and ”Individual visual-field extent measurements in B and C1–C4 spaces”, respectively).

The exploratory clustered mean difference was 73.8*^◦^* (95% CI 6.1–141.5*^◦^*; *p* = .034). Excluding one B space with partial numerical coverage yielded a difference of 70.4*^◦^* (95% CI *−*0.1–140.9*^◦^*; *p* = .0503), retaining the direction but increasing uncertainty around the contrast. All 31 available C5 measurements, distributed across 26 spaces, were 360*^◦^*; C5 was excluded from the comparison.

### 3.5 Sequence context and first-space size

Counting all earlier and later spaces relative to each C5 occurrence yielded 42 preceding pairs (15 A, 12 B, 8 C1–C4, and 7 C5) and 32 following pairs (5 A, 14 B, 6 C1–C4, and 7 C5). These include non-adjacent occurrences and repeated contributions to different C5 anchors; they are not independent observations. Ten C5 occurrences were first and 15 were last, including five isolated C5 spaces. Excluding isolated spaces, the corresponding boundary counts were five and ten. Occurrence-pair counts and sequence-boundary counts are reported separately in the supplementary Tables and Figures (table entitled ”Visual-space occurrences before and after C5 within participants’ sequences”).

Among 47 participants with a first space in a principal category, subjective size showed no clear association with first-space category (Fisher’s exact test, *p* = .172). Human-sized reports were descriptively most frequent in A spaces (13/21, 61.9%), compared with B (3/7, 42.9%), C1–C4 (2/9, 22.2%), and C5 spaces (3/10, 30.0%).

## 4 DISCUSSION

Reported self-motion was more frequent in conical visual fields than in the pooled ellipsoidal categories, whereas active agency was less frequent in conical fields among spaces with reported self-motion. Both comparisons were exploratory and sensitive to the exclusion of a single participant. After adjustment for visual-space geometry, there was no clear evidence of an association between reporting a fast self-motion descriptor and active agency. The graphical reconstructions show how experiencers located their first-person viewpoint and depicted paths of self-motion relative to the visual-field boundaries.

Research on immersive video (Toida, 2026), virtual environments (Basting et al., 2017; Pretto et al., 2009), optic-flow perception (Li and Cheng, 2011), spatial presence (Hartmann et al., 2015), and bodily self-consciousness (Dieguez and Blanke, 2011; Lenggenhager et al., 2007; Serino et al., 2013; Huang et al., 2017) shows how visual-field structure contributes to first-person spatial experience. These paradigms offer a framework for interpreting the observed relations among geometry, self-location, and self-motion without directly investigating NDEs.

Within this framework, NDE visual spaces may be internally generated representations that recruit processes involved in visual perception and the sensorimotor organization of self-motion (Berthoz, 2002; Jeannerod, 2001; Cullen, 2019). Imagined brightness can modulate pupil diameter. Laeng and Sulutvedt (2014) found that pupils constricted when participants imagined bright shapes or scenes and dilated when they imagined dark ones, while viewing the same neutral grey screen. Borst and Kosslyn (2008) found that mental images preserve depictive spatial relationships and support systematic scanning comparable to that observed in visual perception. Together, these studies show that voluntary visual imagery can engage physiological responses and visuospatial processes associated with perception in the absence of corresponding visual input. They motivate the hypothesis that similar processes may contribute to NDE visual experience.

Participants identified successive NDE core spaces by changes in experienced visual-field boundaries and reconstructed them in the order they remembered. People spontaneously segment activity into meaningful events that organize recall and description (Zacks and Swallow, 2007; Zacks et al., 2001). Sequence representations can encode element order and timing alongside larger structures (Dehaene et al., 2015). Spatial layout can shape perception and action (Charalambous and Djebbara, 2023). During active navigation in virtual reality, doorway crossings were associated with changes in theta activity linked to event segmentation (Dumesnil et al., 2026). Analogously, changes in internally experienced visual-field boundaries may organize the NDE core into distinct episodes.

Among spaces with reported self-motion, the proportions of active and passive agency varied across visual-field categories. To interpret this variation, we draw on multifactorial accounts of agency that emphasize motor intentions, sensory predictions, feedback, and contextual cues. Experiments suggest that voluntary action can contribute to body ownership and that temporally congruent feedback can strengthen the sense of agency (Tsakiris et al., 2006, 2010). The timing of intention and movement is particularly relevant to Subject 11’s B6 account, discussed below. The participant reported an interval between deciding to move and experiencing the onset of self-motion.

We situate these accounts of agency within the spatial organization of NDE experience by examining self-location, visual-field extent, and the occurrence, paths, and perceived speed of self-motion across visual-space categories. In considering how these features relate to visual-field geometry, we discuss the foci of expansion and contraction and ask whether B and C configurations may reflect perspective-dependent transformations of C5 geometry. We then return to agency through individual C5 accounts in which experiencers described making a choice before a transition.

### 4.1 Self-location across NDE visual-space categories

In the present study, self-location refers to the experienced center of perceptual awareness within each NDE space, rather than the perceived position of the physical body. Whereas self-location, first-person perspective, and body location are generally integrated in ordinary embodied experience, they may become dissociated during out-of-body experiences (OBEs) and NDEs (Lerner et al., 2026; Huang et al., 2017). The reconstructed self-locations can therefore be understood as disembodied perceptual viewpoints from which participants reported perceiving the extent and configuration of NDE visual-field boundaries and undergoing the experience without feeling located in their physical bodies. This is consistent with accounts of OBEs involving extracorporeal yet egocentric visuospatial perspectives (Blanke et al., 2005), and with evidence implicating visuo-vestibular and other multisensory processes in self-location and first-person perspective (Ionta et al., 2011; Pfeiffer et al., 2014).

In some NDE accounts, experiencers reported seeing their physical body from an external viewpoint and experiencing it as insentient. In these accounts, the experienced self-location is spatially distinct from the perceived location of the body. This distinction can be considered within a multisensory account of bodily awareness, which depends on the integration of signals from within and outside the body (Lucci and Pazzaglia, 2015).

This distinction raises the question of how locations within the experienced visual field are represented relative to the first-person viewpoint. In ordinary vision, spatial locations can be represented in multiple egocentric reference frames, including eye-centred coordinates (Andersen et al., 1997). Around the time of a saccade, parietal neurons update the eye-centred representation of previously seen locations (Duhamel et al., 1992; Colby and Goldberg, 1999). Remapping the locations of attended targets has been proposed to contribute to visual stability across saccades (Cavanagh et al., 2010). Spatial updating in ordinary vision offers an analogy for how spatial relations within the visual field might remain coherent as the experienced viewpoint changes during the NDE core.

Accordingly, the reconstructed self-locations may correspond to successive viewpoint-centred positions within the experienced visual space. However, this remains a phenomenological hypothesis: the mechanisms described above have been investigated under ordinary visual conditions, and the present retrospective study provides no physiological measurements capable of establishing their involvement in NDEs.

The proportion of spaces with multiple self-locations was highest in A and lowest in C5 (Figure 1). Multiple self-locations were reported in 23 of 28 A spaces (82.1%), 14 of 31 B spaces (45.2%), 7 of 20 C1–C4 spaces (35.0%), and 5 of 29 C5 spaces (17.2%). A single marked self-location predominated in C5 spaces (24 of 29, 82.8%).

Because self-locations correspond to the explicitly reported positions from which perceptual awareness was experienced, their number identifies differentiated viewpoints or waypoints along the experienced trajectory, while their spatial arrangement reveals how that trajectory is organized within each visual-space category. The following analysis draws on participants’ completed graphical reconstructions, which refine the standardized pictograms of the NDE visual-space taxonomy by incorporating participant-specific self-locations, self-motion trajectories, and the locations of mental imagery (e.g., entities).

The graphical reconstructions clarify this result: in A shapes, successive self-locations commonly occupy different positions along the principal axis of the visual space. Subject 1’s A5 reconstruction places SL1 near the wider end of the convergent cone-shaped form and SL2 farther along its central axis, connected by an arrow (Supplementary Material, *Graphic Representations*, Subject 1, p. 7). Subject 5 similarly positioned SL1 at the lower end of an A1 space and SL2 farther forward along the same longitudinal trajectory (Supplementary Material, *Graphic Representations*, Subject 5, p. 19). Subject 10’s A5 representation places SL1 and SL2 at opposite points of an upward vertical trajectory, whereas the later A9 space positions them at the ends of a downward trajectory (Supplementary Material, *Graphic Representations*, Subject 10, pp. 43–47). Comparable endpoint structures appear in Subject 11’s A-shaped spaces, where two self-locations delimit the trajectory between converging cone-shaped boundaries (Supplementary Material, *Graphic Representations*, Subject 11, pp. 51, 58).

These self-locations represent explicitly differentiated positions occupied by the experiential viewpoint along the reported path, experienced as stationary phases or points at which movement ceased.

B and C spaces show a more heterogeneous relationship between self-location and trajectory, with marked positions distributed along curved or multidirectional paths. Subject 6’s B12 drawing contains several self-locations connected by differently oriented arrows within a portion of a circle, indicating successive changes in position and direction rather than displacement along a single axis (Supplementary Material, *Graphic Representations*, Subject 6, p. 26). The same participant’s C1 and C2 drawings each contain two self-locations toward opposite regions of an almost flat circular arc (Supplementary Material, *Graphic Representations*, Subject 6, pp. 27–28). Subject 10’s B6 contains two separated self-locations within a portion of a circle, whereas the subsequent B7 space has one location associated with reported rotations of perspective (Supplementary Material, *Graphic Representations*, Subject 10, pp. 44, 46). Thus, multiple self-locations in B and C configurations do not necessarily indicate linear progression but may record reorientation, lateral displacement, rotation, return, or movement between distinct regions of the phenomenal field.

C5 presents the clearest contrast, with reconstructions commonly depicting one self-location within a full circle or ellipse. Subjects 1 and 5 each depict a single self-location within a full ellipse, centrally placed for Subject 5. Subject 6’s later C5 depicts one self-location within a full circle. Subject 10 depicts rightward rotation at one self-location without translation to a second position, and one of Subject 11’s repeated single-location C5 reconstructions also depicts rotation (Supplementary Material, *Graphic Representations*, Subject 1, p. 6; Subject 5, p. 20; Subject 6, p. 29; Subject 10, p. 45; Subject 11, pp. 53, 55, 57). These cases illustrate how self-location can remain stable as the first-person perspective rotates or the surrounding space changes.

Exceptions to the dominant C5 pattern nevertheless occur. Subject 6’s first C5 reconstruction contains several self-locations and self-motion trajectories within a full circular visual space, associated with different experiential contents and perceived self-motion velocities (Supplementary Material, *Graphic Representations*, Subject 6, p. 25). This demonstrates that full-circle/full-ellipse geometry does not intrinsically impose a single self-location. Although C5 predominantly favors a stable, unified viewpoint at the group level, it remains compatible with multiple self-locations and multidirectional self-motion trajectories.

A possible interpretation of C5 concerns the relationship between the phenomenal visual field and memory-based egocentric spatial representations of surrounding space. Using a spatial-memory paradigm combining fMRI and MEG, Zhang et al. (Zhang et al., 2022) investigated retrieval of previously encoded target locations within and outside the visual field. Targets situated behind the observer preferentially recruited medial temporal lobe–parietal interactions, whereas targets to the left or right recruited frontoparietal networks more strongly. MEG further showed earlier activation of the medial temporal lobe–parietal network during retrieval. These findings suggest that the parietal cortex contributes to egocentric representations of surrounding space through interactions with distinct networks involved in spatial memory retrieval and spatial processing.

Importantly, Zhang et al.’s findings concern memory-based spatial representations, not omnidirectional visual perception. They demonstrate that locations outside the currently visible field can be retrieved relative to an egocentric reference frame, distinguishing visually available space from spatially represented but non-visible surrounding space.

The fully surrounding C5 configurations raise the phenomenological hypothesis that this distinction becomes less pronounced in experience. Regions ordinarily represented outside the visual field may become simultaneously incorporated into a unified omnidirectional visual experience. C5 would therefore reflect not simply an enlargement of the ordinary visual field, but a modification of the relationship between spatial representation and visual experience.

Within the NDE core, this surrounding organization may no longer be centered on the physical body but on the experienced self-location constituting the origin of the first-person perspective. The predominance of a single self-location in C5 suggests that a fully surrounding visual field need not entail the disappearance of perspectival organization. Rather, C5 may combine a stable perspectival origin with simultaneous visual access to the surrounding phenomenal space. Seeing one sector of a learned 360*^◦^* panorama can cue memory for another sector outside the current field of view (Robertson et al., 2016). By analogy, we hypothesise that successive partial views in different directions from a single, stable C5 self-location can be integrated into a coherent representation of the surrounding visual space.

In conical A spaces, successive self-locations often followed the trajectory’s principal axis. In B spaces (circular or elliptic segments) and C1–C4 spaces (flatter arcs), self-location arrangements varied, and some paths were curved or multidirectional. Self-motion was reported in 19 of 31 B spaces (61.3%) and 9 of 20 C1–C4 spaces (45.0%; Figure 2). In fully surrounding C5 spaces, a single marked self-location predominated (Figure 1).

This interpretation is consistent with neuroscientific accounts of self-location (Ionta et al., 2011) and the distinction between the location of the first-person perspective and that of the perceived body (Huang et al., 2017). In the NDE reconstructions, marked self-locations primarily correspond to first-person-perspectival anchors rather than represented physical-body locations. Such anchors need not remain numerically singular: successive positions may structure the origin, development, and endpoint of experienced trajectories.

Visual-space categories differ in field-boundary morphology and in how the first-person viewpoint is organized within the experienced space. The reconstructions suggest that these features are related.

The experienced viewpoint provides a spatial reference for self-motion trajectories. Visual-space geometry and visual-field extent may constrain trajectory direction and perceived velocity, as discussed below.

### 4.2 Self-motion across NDE visual-space categories

We examine how visual-field boundary geometry and extent relate to self-motion kinematics, including speed, and changes in self-location and first-person orientation.

The graphical reconstructions provide preliminary observations concerning possible geometric relationships among B, C1–C4, and C5 configurations. Subject 6’s sequence comprises B12, represented by an elliptical arc, followed by C1 and C2, represented by elliptical arcs of lower curvature, and subsequently C5, represented by a complete ellipse (Supplementary Material, *Graphic Representations*, Subject 6, pp. 26–29). This sequence raises the hypothesis that B and C1–C4 may represent different portions of the elliptical visual-field boundary of C5, with variations in perceived curvature and visual-field extent potentially arising from changes in self-location relative to that boundary.

Subject 21 provides a further example of a possible perceptual zooming-in effect between successive B2 and C3 configurations (Supplementary Material, *Graphic Representations*, Subject 21, pp. 102–103). In B2, the participant annotated the distance to an entity as “Roughly 15 yards from me” (p. 102), whereas in C3, the self-location is represented closer to a more extended visual-field boundary (p. 103). The measured visual-field extent increased from 28.7*^◦^* to 121.3*^◦^*, corresponding to an approximately 4.2-fold increase. This transition may illustrate how a shift in self-location could be associated with an increase in visual-field extent and a reduction in perceived boundary curvature.

A complementary observation is provided by Subject 10’s B6–C5–B7 sequence, which includes rotations of the first-person perspective in C5 and B7 (Supplementary Material, *Graphic Representations*, Subject 10, pp. 44–46). Such transitions suggest that differences between partial and fully surrounding elliptical visual-field boundaries may also involve changes in the position or orientation of the first-person perspective. Whereas B and C1–C4 configurations may involve translational displacement, changes in heading, or rotation of the first-person perspective, C5 configurations more frequently exhibit a stable self-location. Together, these observations suggest that the experienced visual-field configuration may depend on both its geometric properties and the position and orientation of the first-person perspective relative to its boundaries.

Self-motion was reported in most A and B spaces, while its absence predominated in C1–C4 and C5 spaces (Figure 2). The proportion of spaces without self-motion was highest in C5 (58.6%), followed by C1–C4 (55.0%). The graphical reconstructions illustrate trajectory organization within each category. Perceived velocity magnitude was summarized among eligible profiles from spaces with reported self-motion (Figure 3).

The self-motion responses distinguished egocentric movement directions (e.g., forward, upward, leftward) from descriptions of trajectory organization (e.g., movement around a centre). Reports of self-location at the centre were considered separately as spatial-position information rather than self-motion. This distinction allows the analysis to differentiate movement direction, trajectory geometry, and self-location in relation to the experienced visual-field boundaries.

#### 4.2.1 Self-motion trajectory types and directionality in A spaces

The graphical reconstructions indicate that self-motion in A spaces predominantly followed rectilinear trajectories aligned with the principal longitudinal axis of the experienced visual-field configuration. Successive self-locations commonly marked positions along this axis. In Subject 1’s A5 configuration, SL1 lies near the wider end of the convergent boundaries and SL2 farther along the central axis (Supplementary Material, *Graphic Representations*, Subject 1, p. 7). Subject 5’s A1 similarly connects two self-locations along a forward trajectory (Supplementary Material, *Graphic Representations*, Subject 5, p. 19). Subject 10’s A5 and A9 configurations show upward and downward axial trajectories, respectively (Supplementary Material, *Graphic Representations*, Subject 10, pp. 43–47), while Subject 11’s A-shaped spaces contain self-locations delimiting trajectories between convergent boundaries (Supplementary Material, *Graphic Representations*, Subject 11, pp. 51, 58).

In the kinematics of self-motion, heading specifies the instantaneous direction of translational velocity, whereas the path describes the spatial trajectory followed over time. During rectilinear translation, heading remains constant in a fixed reference frame, while during curvilinear translation it changes along the trajectory, remaining tangent to the path at each point. Heading must therefore be distinguished from egocentric orientation, which specifies the orientation of the first-person perspective and may change independently of translational movement (Li, 2025). The A-space reconstructions suggest that self-motion trajectories were predominantly aligned with the principal longitudinal axis of the experienced visual-field configuration, without establishing whether heading and first-person perspective orientation were consistently aligned.

A relevant geometric analogy is provided by optic flow during rectilinear translation, characterized by a focus of expansion in the heading direction and a focus of contraction opposite to it (Warren, 1990). The alignment of self-motion trajectories with convergent or divergent A-space boundaries raises the possibility that these configurations represent different orientations of a similar conical geometry relative to the direction of self-motion. This comparison concerns spatial geometry and does not imply the presence of retinal optic flow during NDEs.

Subject 10 illustrates this possibility: the A5 and subsequent A9 configurations exhibit approximately reversed orientations of the visual-field boundaries and opposing axial self-motion directions (Supplementary Material, *Graphic Representations*, Subject 10, pp. 43, 47). The intervening B6, C5, and B7 configurations include reported changes in self-orientation, particularly rotations in C5 and B7 (Supplementary Material, *Graphic Representations*, Subject 10, pp. 43–47). These observations suggest that the distinction between convergent and divergent A-space configurations may partly depend on the orientation of the egocentric reference frame relative to the visual-field boundaries, rather than necessarily reflecting distinct underlying geometries.

A complementary analogy concerns lane-keeping, where the angular configuration of flanking boundaries, including splay-angle information, contributes to the perception of lateral position and heading along a rectilinear path (Li and Chen, 2010). This provides a geometric comparison for the alignment of A-space trajectories with their longitudinal boundaries, without implying that the corresponding retinal information was present during NDEs.

Questionnaire responses concerning first NDE spaces provide complementary descriptive evidence. Among A configurations accompanied by self-motion, reported directions were predominantly forward and/or upward; backward or downward motion, U-turns, and movement around a centre were not reported. B and C non-C5 configurations showed more heterogeneous directional responses, including movement around a centre. These category-specific observations involve relatively small samples and were not subjected to a dedicated statistical comparison of directionality.

Additional within-subject sequences illustrate both continuity and variation in A-space geometry. Subject 9 reported two successive A5 configurations (Supplementary Material, *Graphic Representations*, Subject 9, pp. 39–40), whereas Subject 23 transitioned from A9 to A8 following an intervening C5 space (Supplementary Material, *Graphic Representations*, Subject 23, pp. 111–113). The latter sequence suggests a possible change in the orientation of the experienced visual-field configuration, although no rotation was explicitly reported.

Taken together, the reconstructions and questionnaire responses suggest that A spaces predominantly combine rectilinear, longitudinally aligned self-motion trajectories with comparatively restricted egocentric directionality. Differences between convergent and divergent configurations may additionally involve changes in self-orientation relative to the experienced visual-field boundaries.

#### 4.2.2 Self-motion types and directionality in B spaces

In contrast to the predominantly rectilinear and longitudinally aligned trajectories observed in A spaces, B-space reconstructions show a more heterogeneous organization of self-motion relative to the experienced visual-field boundaries. Trajectories are less consistently aligned with a single longitudinal axis and may involve changes in direction, lateral displacement, reversal of direction, or curvature. Changes in egocentric orientation may also occur independently of translational self-motion.

In Subject 6’s B12 reconstruction, several self-locations are connected by arrows indicating different movement directions within a visual space represented by a circular arc, suggesting successive changes in self-location and reported self-motion direction rather than displacement along a single rectilinear trajectory (Supplementary Material, *Graphic Representations*, Subject 6, p. 26). Subject 10’s B6 contains two spatially separated self-locations within a partially circular visual field, whereas the subsequent B7 configuration contains a single self-location accompanied by reported rotations of the first-person perspective (Supplementary Material, *Graphic Representations*, Subject 10, pp. 44, 46). These reconstructions illustrate different spatial organizations of self-motion, distinguishing translational displacement between successive self-locations from rotations of the first-person perspective represented at a single self-location.

This distinction is relevant to the kinematics of curved self-motion. Whereas heading remains aligned with a rectilinear trajectory during straight translation, it changes continuously along a curved trajectory, with the velocity vector tangent to the path at each point (Warren, 1990; Li, 2025). Experimental research further indicates that visual path perception depends on optic-flow information specifying the relationship between translation and rotation, allowing the curvature of the trajectory to be estimated beyond heading alone (Li and Cheng, 2011). These findings provide a geometric framework for distinguishing changes in trajectory curvature and heading from rotations of the first-person perspective. However, the graphical reconstructions do not establish that comparable optic-flow mechanisms operated during NDEs.

B spaces may therefore exhibit an intermediate organization between the predominantly rectilinear trajectories of A spaces and the more distributed or translationally stable configurations of C spaces. Their partially circular or ellipsoidal visual-field boundaries remain compatible with directed translational self-motion, while trajectories may involve changes in heading, curvature, or direction of displacement. Rotations of the first-person perspective constitute a distinct change in egocentric orientation that does not necessarily involve translational displacement. Because trajectory type and directionality were not subjected to a dedicated category-level statistical analysis, this interpretation remains descriptive and based primarily on the graphical reconstructions.

#### 4.2.3 Self-motion types and directionality in C spaces

In Subject 6’s C1 and C2 reconstructions, marked self-locations occupy different regions of nearly flat circular arcs (Supplementary Material, *Graphic Representations*, Subject 6, pp. 27–28). These examples illustrate how self-locations can be distributed within C1–C4 visual fields. Across this category, self-motion was absent in 11 of 20 spaces (55.0%; Figure 2).

C5 configurations, characterized by complete circular or ellipsoidal visual fields, predominantly contain a single self-location. This appears in Subject 1’s C5 reconstruction (Supplementary Material, *Graphic Representations*, Subject 1, p. 6), Subject 5’s C5 (Supplementary Material, *Graphic Representations*, Subject 5, p. 20), Subject 6’s later C5 (Supplementary Material, *Graphic Representations*, Subject 6, p. 29), and Subject 11’s repeated C5 configurations (Supplementary Material, *Graphic Representations*, Subject 11, pp. 53, 55, 57). Across the 29 C5 spaces, 17 were classified as having no self-motion (58.6%; Figure 2).

Although a single self-location predominates in C5 reconstructions, changes in egocentric orientation may occur without translational displacement. Subject 10’s C5 reconstruction represents a rightward rotation of the first-person perspective at a single self-location (Supplementary Material, *Graphic Representations*, Subject 10, p. 45), illustrating the distinction between egocentric orientation and translational displacement, consistent with ecological approaches to spatial experience (Warren, 1990). Subject 6’s first C5 reconstruction depicts several self-locations and translational trajectories within a complete circular field (Supplementary Material, *Graphic Representations*, Subject 6, p. 25). Together, the two reconstructions illustrate rotation at a single self-location and translation between self-locations within C5 visual fields.

Across categories, the reconstructions suggest a progression from predominantly rectilinear trajectories in A spaces, through heterogeneous trajectories in B spaces, toward more distributed or translationally stable organizations in C spaces. These patterns are characteristic of their respective categories, with some exceptions.

These observations raise a further hypothesis: differences between visual-space configurations may partly reflect transformations of egocentric orientation relative to the experienced visual-field boundaries rather than distinct underlying geometries.

Visual alloaesthesia and related visuospatial disturbances, involving transposition, rotation, tilting, or inversion of the perceived visual field, provide a clinical analogue potentially involving visual–vestibular integration and central visuospatial processing (Girkin and Miller, 2001; Ffytche et al., 2010). Research on out-of-body experiences similarly implicates visual, vestibular, and somatosensory integration in altered self-location and first-person perspective (Blanke et al., 2004; Blanke and Arzy, 2005). Orientation differences across A and B configurations, together with C5 rotations at a single self-location, may therefore involve transformations of the egocentric visuospatial reference frame. Such transformations could modify the experienced orientation or extent of the visual field without necessarily requiring a corresponding change in its underlying spatial geometry. However, the reconstructions neither establish an invariant underlying geometry nor distinguish definitively between rotation of the viewpoint and rotation of the experienced visual scene. This remains a phenomenological hypothesis, without implying that NDE configurations constitute visual alloaesthesia or share its proposed neurological mechanisms.

The observed proportion of fast self-motion was higher in conical A spaces than in pooled ellipsoidal spaces (59.3% vs. 45.0%; Figure 3). Among the ellipsoidal categories, C5 was closest to A (50.0%). The C1–C4 and C5 proportions are based on 9 and 12 spaces, respectively.

Experimental findings provide relevant perceptual comparisons. Brandt et al. demonstrated the contribution of retinal motion distribution, particularly peripheral vision, to visually induced self-motion (Brandt et al., 1973b). Pretto et al. showed that field-of-view restriction alters perceived forward speed (Pretto et al., 2009), while Segawa et al. found that perceived speed from radial flow increases with stimulation area, particularly peripheral stimulation (Segawa et al., 2012). These findings implicate visual-field extent and retinal motion distribution in perceived self-motion dynamics, without establishing comparable mechanisms during NDEs.

Our previous study found that A spaces were predominantly achromatic and B spaces predominantly chromatic, with more mixed distributions in C1–C4 and C5 (Lerner et al., 2026). Whether chromaticity is associated with the occurrence of self-motion or, when self-motion is reported, with its perceived velocity magnitude remains an open question.

### 4.3 Sense of agency over self-motion across NDE visual-space categories

The experience of self-motion does not necessarily entail a sense of agency: self-motion denotes perceived displacement relative to the environment, whereas agency concerns whether that displacement is experienced as self-initiated or controlled (Synofzik et al., 2008b). This distinction is particularly relevant to NDEs, where perceived self-motion can reach extremely high subjective velocities and intensities in the absence of overt bodily movement, without necessarily being experienced as voluntarily initiated or controlled.

Self-motion perception and agency are interacting but distinct dimensions. Action control and predictive mechanisms contribute to self-motion processing (Rineau et al., 2023b), while externally generated or passive self-motion remains perceptually available and voluntary control modifies its processing (Rineau et al., 2023a; Hughes et al., 2024). Agency depends on relations among intention, action, and consequences, informed by predictive, sensorimotor, and contextual cues (Synofzik et al., 2008a; Bertoni et al., 2025); motor intention and agency are themselves partially dissociable (Seghezzi et al., 2019).

Figure 4 shows the proportions of active and passive agency in A, B, C1–C4, and C5 spaces with reported self-motion. In a separate analysis, we examined whether perceived velocity magnitude was associated with active agency after accounting for visual-field geometry.

**Figure 4.**
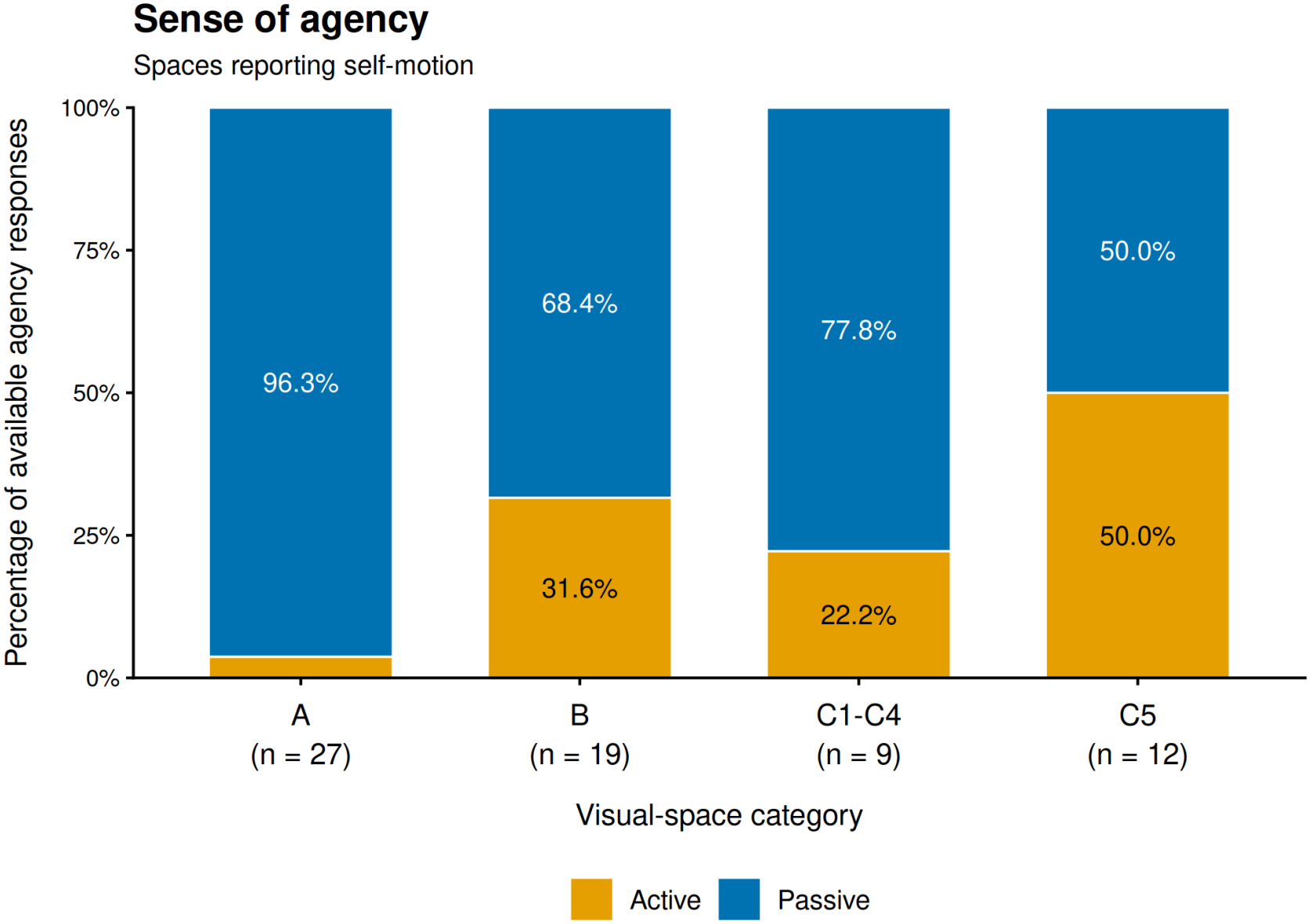
Sense of agency among spaces reporting self-motion, by visual-space category. Percentages are calculated within each category: A (*n* = 27), B (*n* = 19), C1–C4 (*n* = 9), and C5 (*n* = 12). All included spaces had an available agency response. Responses recorded in spaces without self-motion were excluded.

#### 4.3.1 Sense of agency over self-motion in A spaces

Among the 27 A spaces with reported self-motion, 26 were classified as having passive agency (96.3%) and one as having active agency (3.7%; Figure 4).

The graphic reconstructions show predominantly rectilinear self-motion trajectories aligned with the principal longitudinal axis of the experienced visual-field configuration. Subject 7, A1 (p. 33), represented self-motion along a longitudinal axis between approximately parallel visual-field boundaries (Supplementary Material, *Graphic Representations*, Subject 7, p. 33). Subject 11, A5 (p. 51), represented a trajectory along the principal axis of a convergent configuration (Supplementary Material, *Graphic Representations*, Subject 11, p. 51), whereas Subject 21, A9 (p. 100), depicted continuous self-motion along a forward and upward trajectory through a divergent configuration (Supplementary Material, *Graphic Representations*, Subject 21, p. 100). These examples demonstrate that spatially organized self-motion trajectories could be experienced without voluntary initiation or control.

The only A space classified as having active agency was Subject 42’s A7. The participant reported moderate perceived velocity, and the reconstruction depicts self-motion from SL1 toward SL2 within a convergent configuration (Supplementary Material, *Graphic Representations*, Subject 42, p. 177).

Experimental findings provide a relevant comparison. Rineau et al. (Rineau et al., 2023a) showed that externally generated self-motion remains perceptually available, while active control modifies its processing. Hughes et al. (Hughes et al., 2024) found that increasing virtual speed strengthened perceived self-motion during passive viewing. Although Hughes et al. did not measure agency, their findings demonstrate that high perceived self-motion velocities can occur without voluntary control, not that increasing velocity reduces agency.

Only one A space with reported self-motion was classified as having active agency (Figure 4), limiting assessment of the association between perceived velocity magnitude and agency within this category.

#### 4.3.2 Sense of agency over self-motion in B spaces

Among the 19 B spaces with reported self-motion, 13 were classified as having passive agency (68.4%) and six as having active agency (31.6%; Figure 4). The observed proportion of active agency was higher in B spaces than in A spaces (3.7%).

Subject 1 reported active agency during extremely slow self-motion in B6 (p. 4) and slow self-motion in the subsequent B2 sequence (p. 5), both involving transitions between successive self-locations (Supplementary Material, *Graphic Representations*, Subject 1, pp. 4–5). Subject 26, B4 (p. 124), similarly represented active agency during moderate-velocity forward self-motion from SL1 toward SL2 (Supplementary Material, *Graphic Representations*, Subject 26, p. 124).

An exception is Subject 11, who reported active agency during very rapid B6 self-motion between successive self-locations within a narrowed visual-field configuration (Supplementary Material, *Graphic Representations*, Subject 11, pp. 54, 56). The participant explained that “one chooses the destination, zooms toward it, arrives while slowing down, and appreciates the place.” The B6–C5 reconstructions alternated between narrowed B6 configurations during self-motion and expanded C5 configurations after arrival (Supplementary Material, *Graphic Representations*, Subject 11, pp. 52–57). As the participant stated, “each time one jumps from one place to another, the horizon line is narrowed like B6, and at each stop one returns to C5.” In this individual sequence, the reported zoom-like self-motion and alternation between B6 and C5 suggest a possible scaling transformation of the experienced visual field during transitions between self-locations. However, whether this transformation was homothetic, preserving relative visual-field geometry, cannot be determined from the reconstructions alone.

In Subject 11’s B6 account, active agency appeared to concern choosing the destination, with little indication of continuous control over perceived speed or trajectory. The participant also reported a delay between deciding to move and experiencing movement onset. A timing study of voluntary bodily movement provides a comparison for the interval between conscious intention and movement onset (Matsuhashi and Hallett, 2008). Temporal delays may also weaken perceived control while leaving causal judgments of agency intact (Wen, 2019). In this account, rapid perceived self-motion coexisted with active agency over destination selection.

Among spaces with reported self-motion, active agency was more frequent in B than in A spaces (31.6% versus 3.7%; Figure 4). The geometry-adjusted analysis yielded no clear evidence of an association between perceived velocity magnitude and active agency.

#### 4.3.3 Sense of agency in C configurations

We discuss C1–C4 and C5 separately because their visual-field boundaries differ. C1–C4 reconstructions show changes in position and orientation, with self-locations distributed across flatter arcs. Most C5 reconstructions depict one marked self-location within a fully surrounding visual field.

#### 4.3.4 Sense of agency over self-motion in C1–C4 spaces

Self-motion was reported in 9 of 20 C1–C4 spaces (45.0%; Figure 2). The graphic reconstructions show self-locations distributed across curved or extended visual-field configurations rather than consistently aligned along a principal longitudinal axis. Subject 6’s C1 and C2 reconstructions, for example, depict self-locations in different regions of nearly flat circular arcs (Supplementary Material, *Graphic Representations*, Subject 6, pp. 27–28). These arrangements may reflect variations in experienced self-location and its position relative to the visual-field boundaries, rather than exclusively translational self-motion along a single trajectory. This spatial relationship is consistent with the geometric framework previously introduced for measuring visual-field extent relative to self-location ((Lerner et al., 2026), Figure 2). Changes in spatial orientation may additionally be considered in relation to the hypothesis of visual alloaesthesia discussed above.

Among spaces with reported self-motion, active agency was observed in two of nine C1–C4 spaces (22.2%) and one of 27 A spaces (3.7%; Figure 4). Contemporary models relate sense of agency to the relationship between intention, prediction, and experienced consequences (Wolpe and Rowe, 2014; Rineau et al., 2023a). The C1–C4 findings suggest that agency may be experienced across different organizations of self-motion, self-location, and spatial perspective.

C1–C4 configurations also include rotations, multiple self-locations, and transitions between regions of the experienced visual field. Ecological approaches to self-motion perception emphasize the integration of visual, vestibular, and body-related spatial information (Warren and Wertheim, 1990). These frameworks provide a relevant comparison for the phenomenological variability observed in C1–C4 spaces. Overall, C1–C4 spaces exhibit an intermediate phenomenological organization. The C1–C4 reconstructions also illustrate greater variability in self-location and spatial orientation than the C5 reconstructions.

#### 4.3.5 Sense of agency over self-motion in C5 spaces

Self-motion was absent in 17 of 29 C5 spaces (58.6%) and present in 12 (41.4%; Figure 2). Among the 12 C5 spaces with reported self-motion, six were classified as having active agency (50.0%) and six as having passive agency (50.0%). C5 had the highest observed proportion of active agency among spaces with reported self-motion, compared with 3.7% in A, 31.6% in B, and 22.2% in C1–C4 (Figure 4).

In C5, 24 of 29 spaces (82.8%) contained one marked self-location, often depicted within a fully surrounding visual field. Subjects 39 and 42 represented their C5 phases within encompassing configurations (Supplementary Material, *Graphic Representations*, Subject 39, p. 165; Subject 42, p. 176). These examples suggest a comparatively stable experiential reference frame rather than continuous displacement between successive positions.

Subject 39 connected this spatial stability with decision-making, describing a “holding space to decide which direction to go” and stating that going “home” was “just a thought with an intention away.” The participant reported: “Therefore I decided to return and in that decision the next vision was my feet going first” (Supplementary Data, *Sequence Description*, Subject 39, Space 1, C5, p. 17; Supplementary Material, *Graphic Representations*, Subject 39, p. 165). The participant also recalled being upset with their mother and linked the decision to return to the wish to avoid leaving that emotional connection unresolved (Supplementary Data, Subject 39, Space 1, C5, p. 17).

Subject 42 described being given the choice between “let go” and “go back to my body and return to earth to finish my journey” (Supplementary Data, *Sequence Description*, Subject 42, Space 1, C5, p. 18; Supplementary Material, *Graphic Representations*, Subject 42, p. 176). Subject 22 was informed that returning remained possible “if I desired” (Supplementary Data, *Sequence Description*, Subject 22, Space 2, C5, p. 12; Supplementary Material, *Graphic Representations*, Subject 22, p. 109). Subject 17 wanted to remain but recognized the need to return to care for her children (Supplementary Data, *Sequence Description*, Subject 17, Space 3, C5, p. 10; Supplementary Material, *Graphic Representations*, Subject 17, p. 85). The verbal reports suggest that motor intentionality, expressed through the selection or initiation of a subsequent transition, may be distinguished from the sense of agency associated with ongoing self-motion.

In Subject 11’s repeated C5–B6 sequence, the participant reported rapid self-motion toward a chosen destination in B6 and explained that “at each stop one returns to C5.” The participant added that “the field of vision changes when one moves, or when one is at rest.” The reconstructions alternate between C5 configurations (pp. 53, 55, 57) and B6 configurations (pp. 54, 56) (Supplementary Data, *Sequence Description*, Subject 11, Spaces 3–7, C5–B6–C5–B6–C5, pp. 8–9; Supplementary Material, *Graphic Representations*, Subject 11, pp. 53–57). The C5 phases were characterised by a relatively stable self-location without perceived self-motion. This suggests that a stable spatial reference frame may provide the context for choosing a subsequent transition.

Seghezzi et al. (2019) distinguishes motor intentionality, action execution, outcome monitoring, and sense of agency as related but partially separable components of voluntary action. This distinction helps separate intention or decision from subsequent movement, without implying that the same neural processes operate during NDEs. Yang et al. (2023) describe self-referenced spatial coding, offering a conceptual comparison for how locations and directions can be organized relative to a stable spatial reference point, rather than a neural explanation for C5.

The predominance of a single marked self-location and the frequent absence of reported self-motion in C5 (17 of 29 spaces; Figure 2) are consistent with its interpretation as a stable spatial reference frame. Among the 12 C5 spaces with reported self-motion, six were classified as having active agency and six as having passive agency (Figure 4). In some C5 accounts, the possibility of returning to earthly life came into awareness from a relatively stable self-location. The experiencer’s turning toward that possibility can be understood in terms of what Husserl calls receptivity, the most elementary form of the ego’s activity (Husserl, 1975, § 17). The decision whether to return is a further act.

To address the limits of 2D reconstructions, we are developing MIST (Mapping Interface for Altered States of Consciousness), an interactive tool for reconstructing experienced spaces in shared 3D coordinates and quantifying geometry, self-location, orientation, trajectories, and perceived self-motion, including velocity profiles. These measures could inform and constrain computational models of subjective experience (Suzuki, 2026), including generative and hierarchical models of perception and motor intentionality (Djebbara and Bogotá, 2026). Comparisons with meditative and drug-induced experiences could test whether these spatial patterns extend beyond NDEs while distinguishing first-person measures from proposed generative mechanisms.

## CONFLICT OF INTEREST STATEMENT

The authors declare that the research was conducted in the absence of any commercial or financial relationships that could be construed as a potential conflict of interest.

## AUTHOR CONTRIBUTIONS FUNDING

The authors received no specific funding for this work.

## DATA AVAILABILITY STATEMENT

The datasets generated and/or analysed during the current study are available from the corresponding author on reasonable request. Only anonymized data can be shared, in order to protect participant confidentiality.

## Notes

### Competing Interest Statement

The authors have declared no competing interest.

