## Supplementary Tables and Figures for "Non-Ordinary Visual Spaces, Self-Motion and Sense of Agency in Near-Death Experiences"

#### 1 TABLES

**Table S1.** Distribution of shapes for subjects with a single NDE part ($n = 21$).

| | **A** | **B** | **C1–4** | **C5** | **Other (freehand)** | **No space** |
|---|---|---|---|---|---|---|
| **Count** | 3 | 3 | 8 | 5 | 1 | 1 |
| **Relative frequency** | 14.3% | 14.3% | 38.1% | 23.8% | 4.8% | 4.8% |

**Table S2.** Self-Motion orientations (rectilinear) in Dissociative vs. Associative OBEs. Angles measured in a 2D page-fixed frame: $0^\circ$ = rightward horizontal, $90^\circ$ = upward vertical. Subject 24, whose S-Ms were rotational, is not included in this table even though they reported both an Associative and a Dissociative OBE.

| **Subject ID** | **Dissociative orientation ($^\circ$)** | **Associative orientation ($^\circ$)** | **Relative angle ($^\circ$)** |
|---|---|---|---|
| 5 | 90.0 | -90.0 | -180.0 |
| 11 | 45.7 | -90.0 | -135.7 |
| 14 | 90.0 | -90.0 | -180.0 |
| 29 | 56.0 | -39.7 | -95.7 |
| 30 | 62.7 | -149.5 | -212.2 |
| 33 | 21.2 | 178.0 | 156.8 |
| 34 | 90.0 | -90.0 | -180.0 |
| 39 | 122.2 | -40.6 | -162.8 |
| 42 | 79.4 | -99.0 | -178.4 |
| 44 | -131.7 | -166.3 | -34.6 |

**Table S3.** Occurrences of visual-space categories in intermediate positions within NDE sequences containing more than one recorded position. Percentages are calculated within each visual-space category.

| | **A** | **B** | **C1–C4** | **C5** |
|---|---|---|---|---|
| Total occurrences | 25 | 28 | 12 | 24 |
| Intermediate occurrences | 1 | 16 | 7 | 9 |
| Non-intermediate occurrences | 24 | 12 | 5 | 15 |
| Intermediate occurrences (%) | 4.0 | 57.1 | 58.3 | 37.5 |

An intermediate position is neither the first nor the last recorded position in a participant's sequence. Single-position sequences were excluded. Denominators are category occurrences within eligible sequences, not numbers of participants. Participants may contribute multiple occurrences; these summaries are descriptive and no inferential tests are reported.

**Table S4.** Visual-space occurrences before and after C5 within participants’ sequences. Counts include all earlier or later occurrences relative to each C5, not only immediate neighbors. Sequence-boundary events are reported separately.

| Visual-space category | Before C5 | After C5 |
| --- | ---: | ---: |
| A | 15 | 5 |
| B | 12 | 14 |
| C1–C4 | 8 | 6 |
| C5 | 7 | 7 |
| Other | 0 | 0 |
| No space | 0 | 0 |
| Total occurrence pairs | 42 | 32 |

| Sequence scope | C5 first in sequence | C5 last in sequence |
| --- | ---: | ---: |
| All sequences | 10 | 15 |
| Sequences with multiple spaces | 5 | 10 |

The analysis includes 29 C5 occurrences. Each earlier or later space is counted once for each relevant C5 occurrence within the same participant sequence; therefore, a space may contribute to more than one occurrence pair. Counts are not independent observations or mutually exclusive proportions of the 29 C5 spaces.

Five isolated C5 spaces are both first and last in their respective sequences. They are included in the all-sequences boundary counts but excluded from the multiple-space counts. Boundary events must not be added to occurrence-pair totals. “No space” is a recorded response category, distinct from the absence of an earlier or later sequence position.

**Table S5.** Subjects and pages for Dissociative vs. Associative OBE phases (from Supplementary Material: *Graphic Representations*).

| Subject ID | Page | OBE Phase |
|:---|:---:|:---:|
| 1 | 3 | Dissociative |
| 4 | 14 | Dissociative |
| 5 | 18 | Dissociative |
| 5 | 21 | Associative |
| 6 | 23 | Dissociative |
| 6 | 30 | Associative |
| 7 | 32 | Dissociative |
| 8 | 36 | Dissociative |
| 9 | 41 | Associative |
| 10 | 48 | Associative |
| 11 | 50 | Dissociative |
| 11 | 59 | Associative |
| 12 | 65 | Associative |
| 13 | 67 | Dissociative |
| 14 | 71 | Dissociative |
| 14 | 74 | Associative |
| 15 | 78 | Associative |
| 17 | 82 | Dissociative |
| 19 | 91 | Dissociative |
| 20 | 98 | Associative |
| 21 | 106 | Associative |
| 24 | 115 | Dissociative |
| 24 | 117 | Associative |
| 29 | 132 | Dissociative |
| 29 | 136 | Associative |
| 30 | 138 | Dissociative |
| 30 | 140 | Associative |
| 33 | 147 | Dissociative |
| 33 | 149 | Associative |
| 34 | 151 | Dissociative |
| 34 | 153 | Associative |
| 37 | 158 | Dissociative |
| 39 | 164 | Dissociative |
| 39 | 166 | Associative |
| 40 | 169 | Associative |
| 41 | 171 | Dissociative |
| 42 | 175 | Dissociative |
| 42 | 179 | Associative |
| 44 | 184 | Dissociative |
| 44 | 186 | Associative |
| 46 | 192 | Associative |
| 47 | 194 | Dissociative |
| 49 | 203 | Associative |
| 50 | 205 | Dissociative |

### 2 ADDITIONAL STATISTICAL TABLES

**Table S6.** Single versus multiple self-location by visual-space category. Values are counts with row percentages in parentheses.

| Visual-space category | Multiple self-locations | Single self-location |
| --- | --- | --- |
| A | 23 (82.1%) | 5 (17.9%) |
| B | 14 (45.2%) | 17 (54.8%) |
| C non-C5 | 7 (35.0%) | 13 (65.0%) |
| C5 | 5 (17.2%) | 24 (82.8%) |

**Table S7.** Presence versus absence of self-motion by visual-space category. Values are counts with row percentages in parentheses.

| Visual-space category | Self-motion present | Self-motion absent |
| --- | --- | --- |
| A | 27 (96.4%) | 1 (3.6%) |
| B | 19 (61.3%) | 12 (38.7%) |
| C non-C5 | 9 (45.0%) | 11 (55.0%) |
| C5 | 12 (41.4%) | 17 (58.6%) |

**Table S8.** Sense of agency among spaces reporting self-motion, by visual-space category. Values are counts with percentages calculated within each category.

| Visual-space category | Active agency | Passive agency |
| --- | --- | --- |
| A ($n = 27$) | 1 (3.7%) | 26 (96.3%) |
| B ($n = 19$) | 6 (31.6%) | 13 (68.4%) |
| C1–C4 ($n = 9$) | 2 (22.2%) | 7 (77.8%) |
| C5 ($n = 12$) | 6 (50.0%) | 6 (50.0%) |
| Total ($n = 67$) | 15 (22.4%) | 52 (77.6%) |

The analysis includes 67 spaces contributed by 38 participants. All spaces reporting self-motion had an available agency response. Agency responses recorded in spaces without self-motion were excluded from this analysis but preserved in the source data.

**Table S9.** Exploratory analysis of the subjective size of the first NDE space by first-space visual category. Values are counts with row percentages in parentheses.

| First-space category | Human size | Infinitely big | Infinitely small |
| --- | --- | --- | --- |
| A | 13 (61.9%) | 8 (38.1%) | 0 (0.0%) |
| B | 3 (42.9%) | 4 (57.1%) | 0 (0.0%) |
| C non-C5 | 2 (22.2%) | 7 (77.8%) | 0 (0.0%) |
| C5 | 3 (30.0%) | 6 (60.0%) | 1 (10.0%) |

Fisher's exact test: $p = .172$.

**Table S10.** Participant-clustered comparisons of self-motion, agency, velocity profile and visual-field extent.

| **Analysis** | **Spaces** | **Participants** | **Estimate (95% CI) or test statistic** | $p$ |
| --- | ---: | ---: | --- | ---: |
| Self-motion: A versus B+C | 108 | 47 | OR = 27.00 (3.12–233.9) | .0035 |
| Active agency among moving spaces: A versus B+C | 67 | 38 | OR = 0.0714 (0.0097–0.528) | .011 |
| Active agency: fast descriptor reported versus none | 67 | 38 | OR = 1.04 (0.18–5.93) | .960 |
| VFE: B minus C1–C4 | 47 | 31 | Mean difference = $73.78^\circ$ ($6.08$ to $141.48^\circ$) | .0337 |
| VFE sensitivity analysis: complete registered coverage | 46 | 31 | Mean difference = $70.41^\circ$ ($-0.10$ to $140.92^\circ$) | .0503 |

*Methods.* Analyses used generalized estimating equations with an independence working correlation and participant-clustered Mancl–DeRouen covariance correction. Binary outcomes used a logit link; VFE used an identity link. Confidence intervals and two-sided tests used approximate $t$ references with degrees of freedom equal to the number of participants minus the number of model parameters.

*Comparisons.* A denotes conic spaces; B+C combines B, C1–C4, and C5. The first two rows estimate the odds of self-motion and active agency, respectively, in A relative to B+C. The analysis included 67 spaces with reported self-motion from 38 participants. It compared the odds of active agency between spaces with and without at least one reported fast self-motion descriptor, adjusting for conic versus ellipsoidal geometry.

*Limitations.* Only one conic space lacked self-motion and only one moving conic space reported active agency. Removing the participant contributing the respective rare outcome produced separation in each binary geometry comparison. The adjusted velocity model also had one unstable participant-deletion fit. Estimates should therefore be interpreted cautiously. Reported $p$ values are not adjusted across research questions, and the VFE sensitivity analysis is not an independent confirmation of the primary result. Temporal-descriptor comparisons were descriptive only and are not included in this table.

### 3 FIGURES

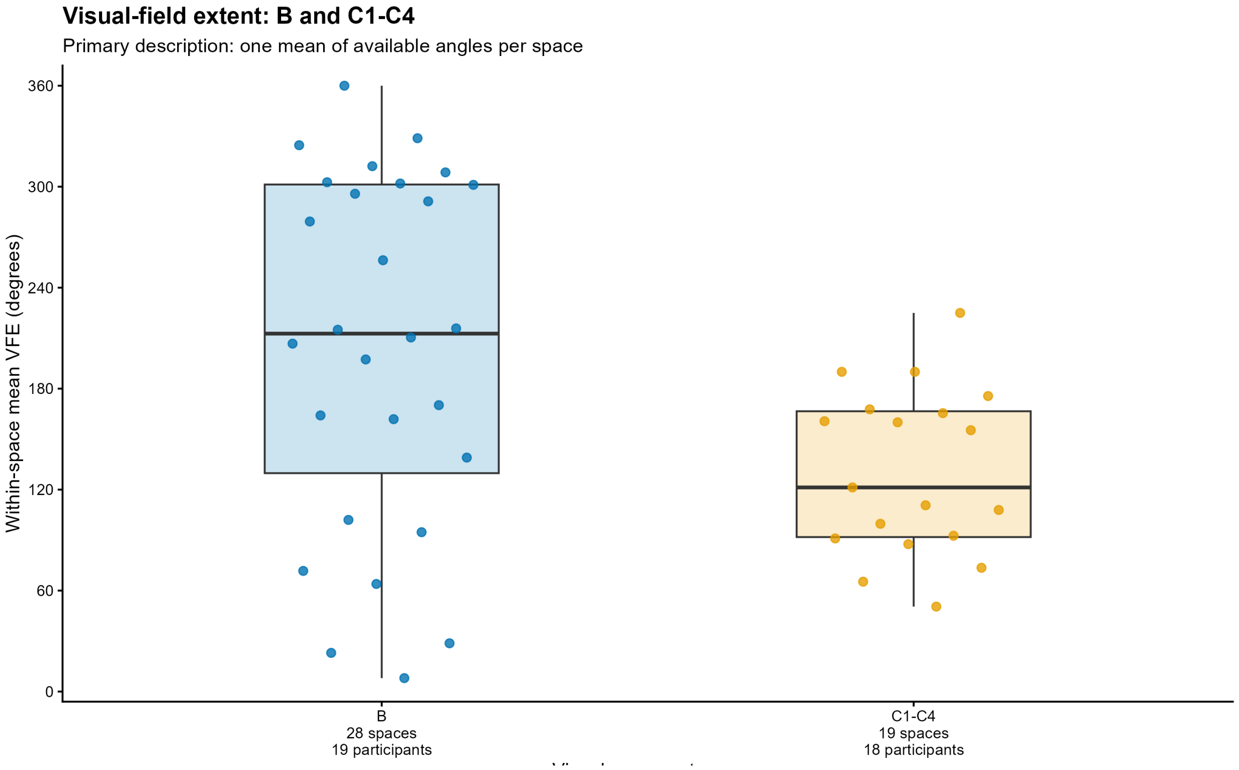


Figure S1: Visual-field extent in B and C1–C4 spaces, using the mean of the available angular measurements within each space. The analysis includes 28 B spaces and 19 C1–C4 spaces, contributed by 31 participants overall. Each space contributes one value, irrespective of its number of recorded self-locations. Spaces without a numerical measurement were excluded, and missing measurements were not imputed. C5 spaces were analysed separately.

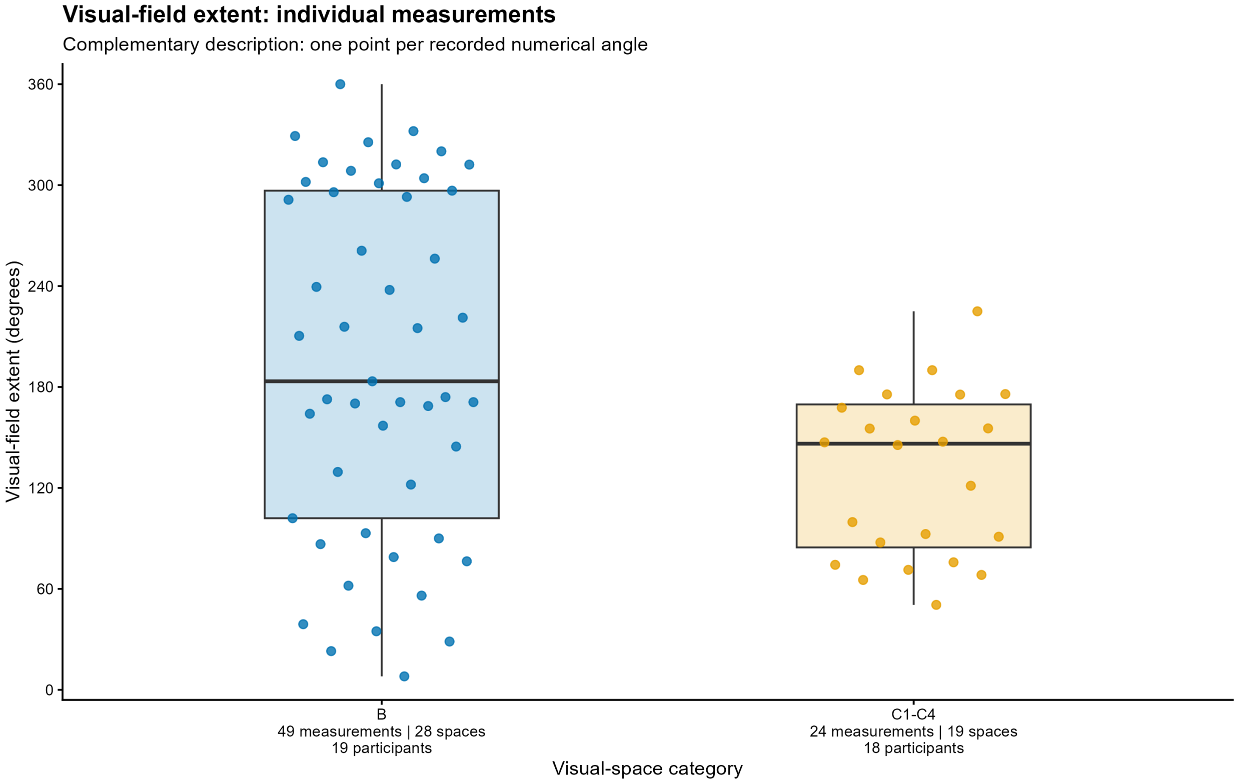


Figure S2: Individual visual-field extent measurements in B and C1–C4 spaces. The figure includes 49 measurements from 28 B spaces and 24 measurements from 19 C1–C4 spaces. This complementary description retains variation between recorded self-locations; spaces with more available measurements contribute more observations. Measurements may be repeated within spaces and participants and should not be interpreted as independent observations. Missing measurements were not imputed, and C5 was excluded.
