## Supplementary material for "Non-Ordinary Visual Spaces, Self-Motion and Sense of Agency in Near-Death Experiences": Catalogue.pdf

### Catalogue of NDE Space Pictograms & Lexicon and Legend Symbol

#### Pictograms A, B, C:

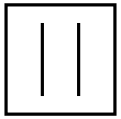
**A1**

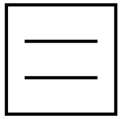
**A2**

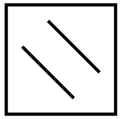
**A3**

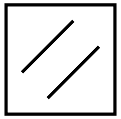
**A4**

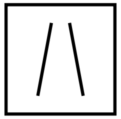
**A5**

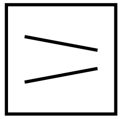
**A6**

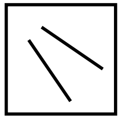
**A7**

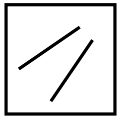
**A8**

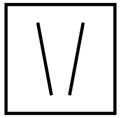
**A9**

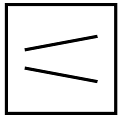
**A10**

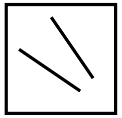
**A11**

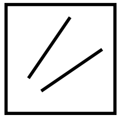
**A12**

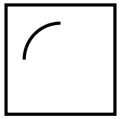

**B1**

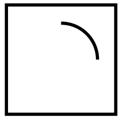

**B2**

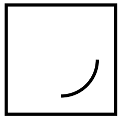

**B3**

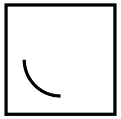

**B4**

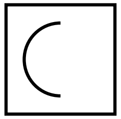

**B5**

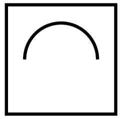

**B6**

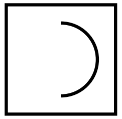

**B7**

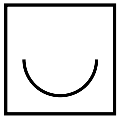

**B8**

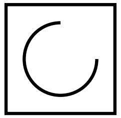

**B9**

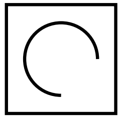

**B10**

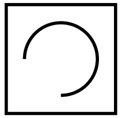

**B11**

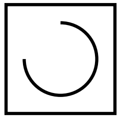

**B12**

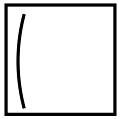

**C1**

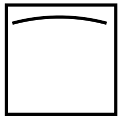

**C2**

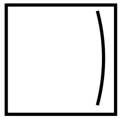

**C3**

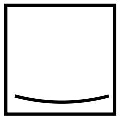

**C4**

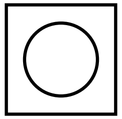

**C5**

### Exceptions:

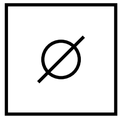

**No space**

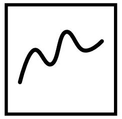

**Other space (freely hand-drawn)**

### Legend Symbols:

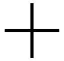

**Self-Location**

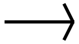

**Self-Motion Direction**

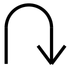

**Self-Motion U-Turn**

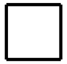

**Entities/Beings**

### Lexicon:

**Near-Death Experience (NDE):** A **Near-Death Experience (NDE)** is a profound transcendental mental experience that typically occurs following a life-threatening situation (e.g., cardiac arrest, coma, traumatic brain injury). However, NDEs can also arise in circumstances that do not jeopardize life, such as during meditation or migraines.

**Out-of-Body Experience (OBE):** An **Out-of-Body Experience (OBE)** is a phenomenon in which an individual perceives the physical world and/or their own physical body from an extracorporeal point of view. This experience is accompanied by the impression of separating from or departing from the physical body and/or the physical world, followed by a sense of reuniting with or returning to the physical body and/or the physical world.

**Types of Out-of-Body Experiences (OBEs)**:

1. **Dissociative Out-of-Body Experience (Dissociative OBE):** A phenomenon in which an individual perceives the physical world and/or their own physical body from an extracorporeal point of view, with the impression of separating from or departing from their physical body and/or the physical world.
2. **Associative Out-of-Body Experience (Associative OBE):** A phenomenon in which an individual perceives the physical world and/or their own physical body from an extracorporeal point of view, with the impression of reuniting with or returning to their physical body and/or the physical world.

**Key Concepts Related to NDE and OBE**:

- **Physical Body:** The corporeal body that has material existence.
- **Extracorporeal Point of View:** The perspective from which an individual perceives the physical world and/or their physical body while experiencing the sensation of being outside their corporeal body.
- **Extracorporeal Space:** The space from which an individual perceives their surroundings while having the impression of being outside their corporeal body.

**Self Mapping in NDE and OBE**:

- **Self-Location (S-L):** The place where an individual feels their ”self” is located while being in an extracorporeal space and/or experiencing an extracorporeal point of view.
- **Self-Motion (S-M):** The sensation of movement experienced by the self while having the impression of being outside the physical body in an extracorporeal space and/or from an extracorporeal point of view.
- **Self-Motion U-Turn:** A sensation of making a U-turn while outside the physical body in an extracorporeal space and/or from an extracorporeal point of view. In NDEs, this U-turn sensation is often perceived as a turning point where the self, either voluntarily or involuntarily, decides to return to the physical body and/or the physical world.
