## Supplementary material for "Non-Ordinary Visual Spaces, Self-Motion and Sense of Agency in Near-Death Experiences": Examples.pdf

### EXAMPLE OBE DISSOCIATIVE

Given name initials & Family name or Pseudonym: J. DOE

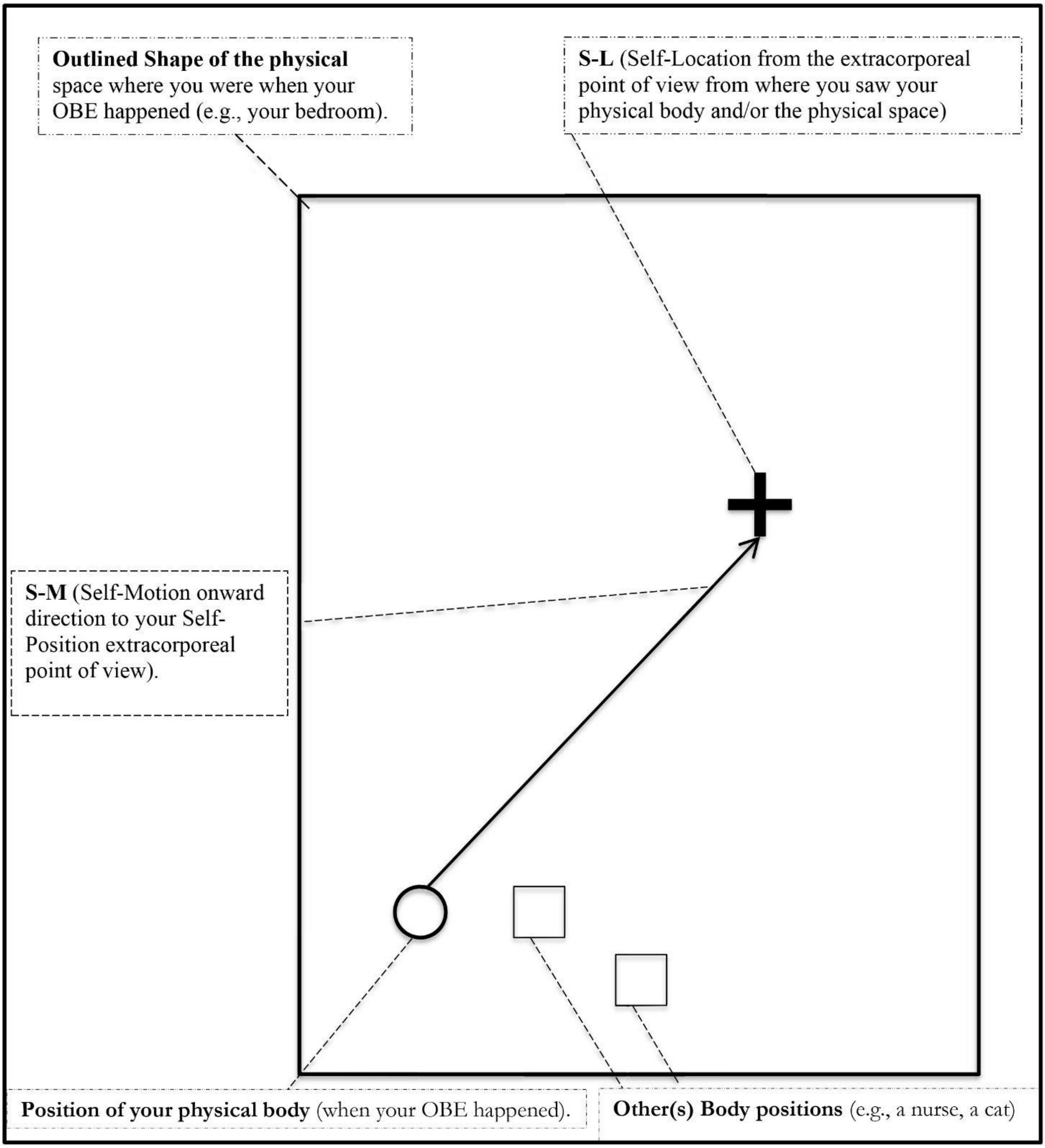

### EXAMPLE: TYPE A NDE SPACES SHAPES OUTLINES

Given name initials & Family name or Pseudonym: J. DOE

Part number according to the chronological order of your NDE: 1/5

NDE Code Spaces Shapes Outlines Number (or OTHER): A5

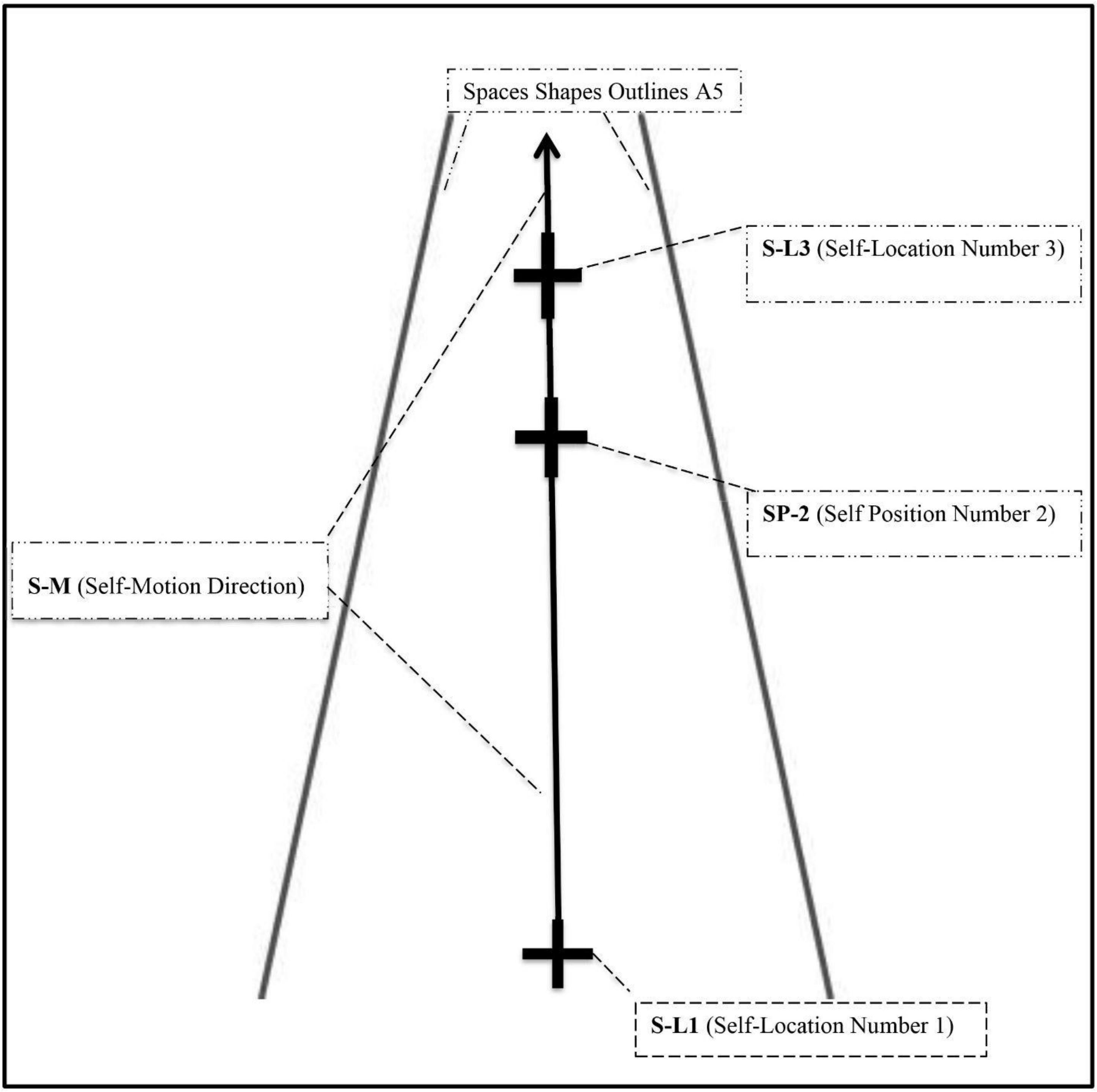

### EXAMPLE: TYPE B NDE SPACES SHAPES OUTLINES

Given name initials & Family name or Pseudonym: J. DOE

Part number according to the chronological order of your NDE: 2/3

NDE Code Spaces Shapes Outlines Number (or OTHER) B10

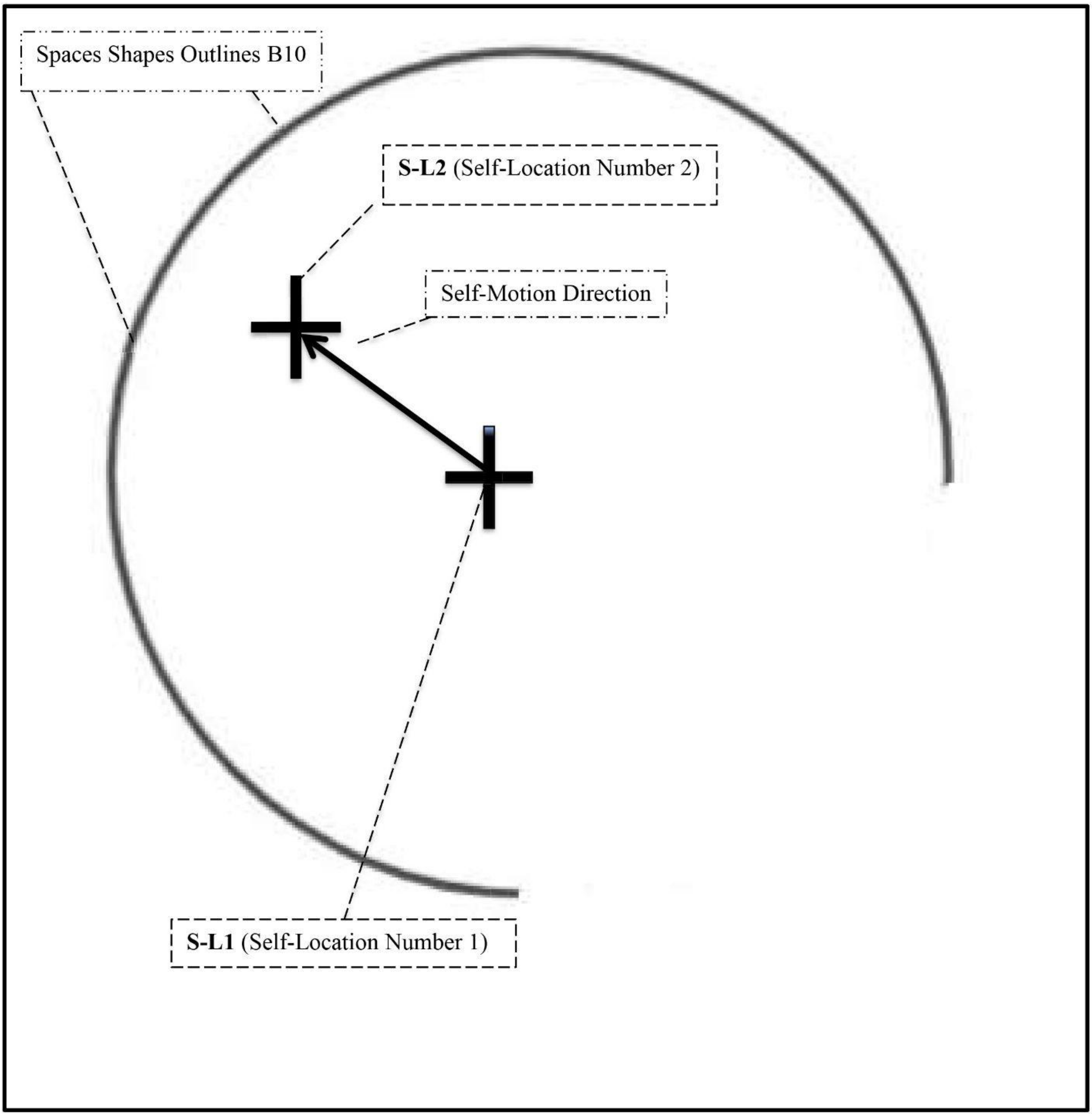

### EXAMPLE: TYPE C NDE SPACES SHAPES OUTLINES

Given name initials & Family name or Pseudonym: J. DOE

Part number according to the chronological order of your NDE: 3/3

NDE Code Spaces Shapes Outlines Number (or OTHER): C5

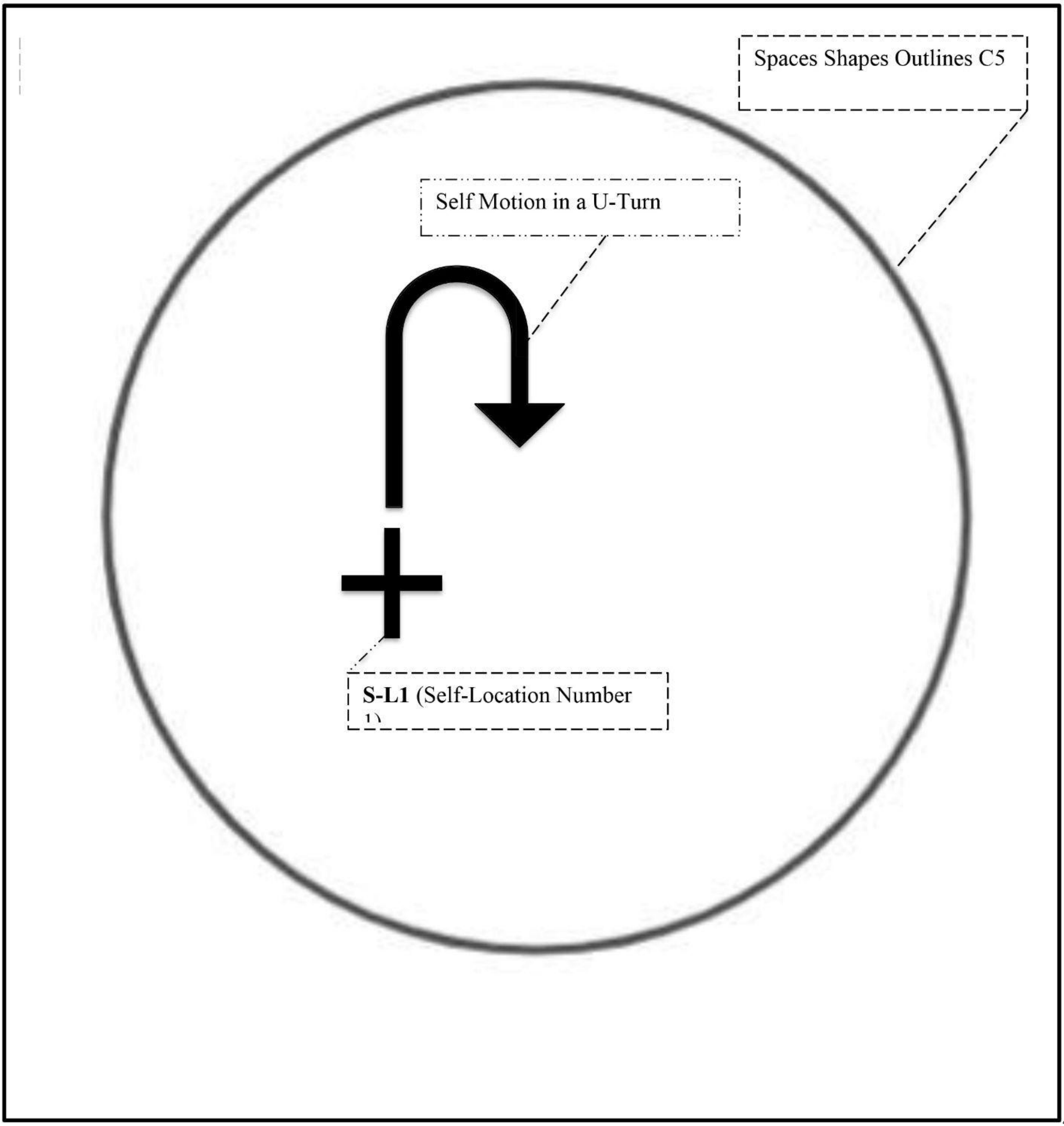

### EXAMPLE OBE ASSOCIATIVE

Given name initials & Family name or Pseudonym: J. DOE

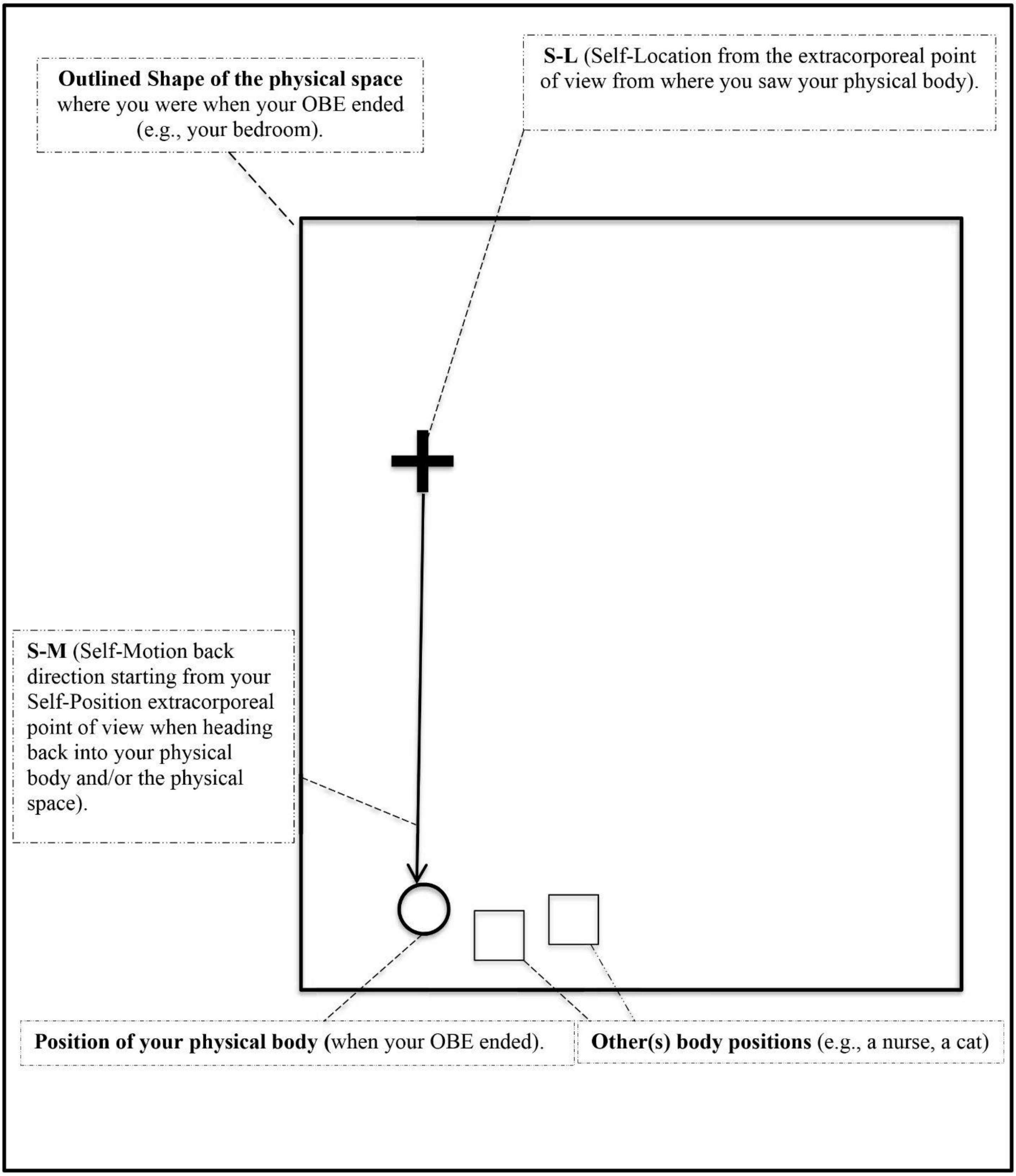
