## Supplementary material for "Non-Ordinary Visual Spaces, Self-Motion and Sense of Agency in Near-Death Experiences": Graphic Representations.pdf

### Out-of-Body and Near-Death Experience Graphic Representations

#### *A Study of 50 Subjects*

### *Subject 1*

Sequence: part/space

1 OBE + 4 NDE

- OBE Dissociative
- B6
- B2
- C5
- A5

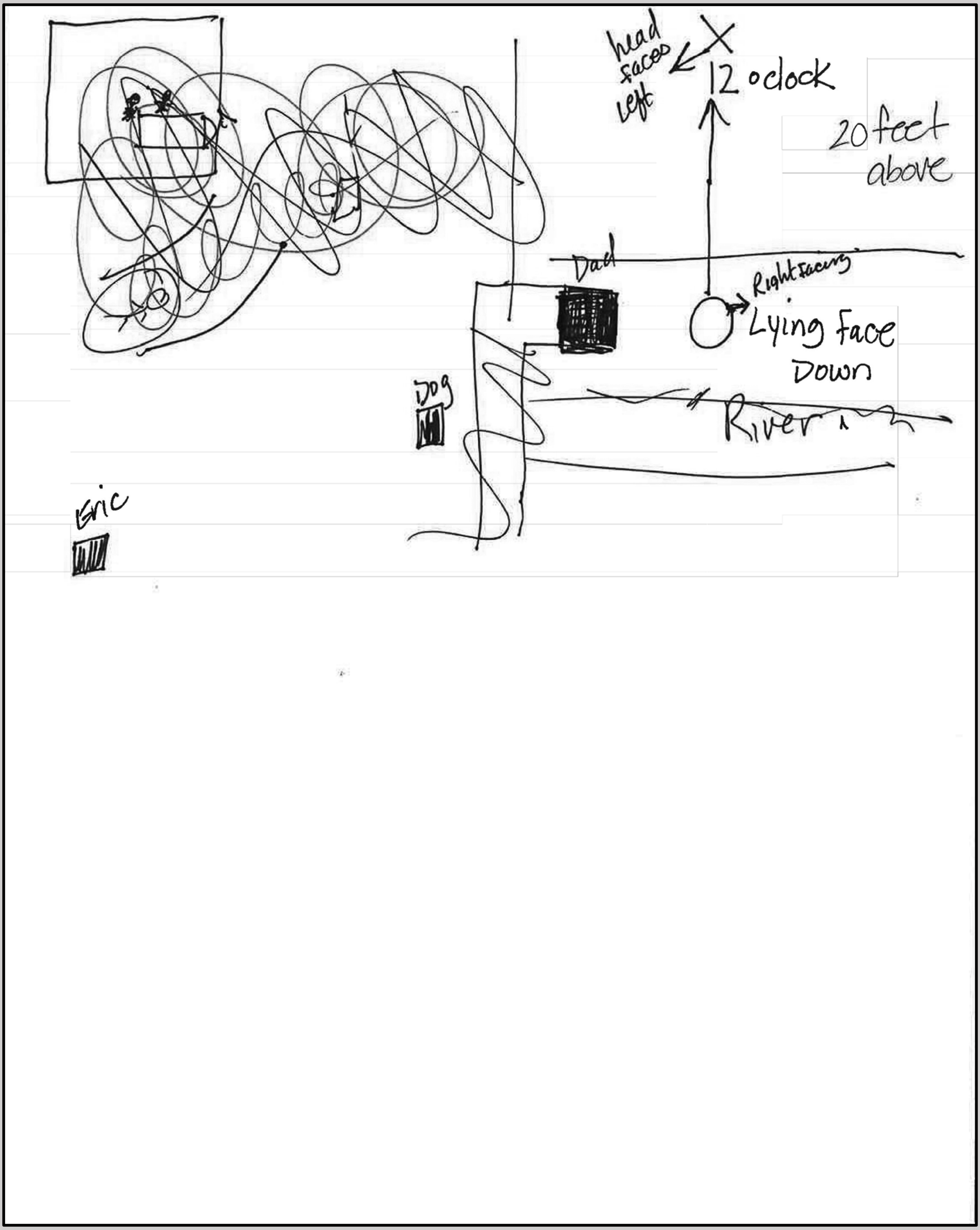


- OBE Dissociative

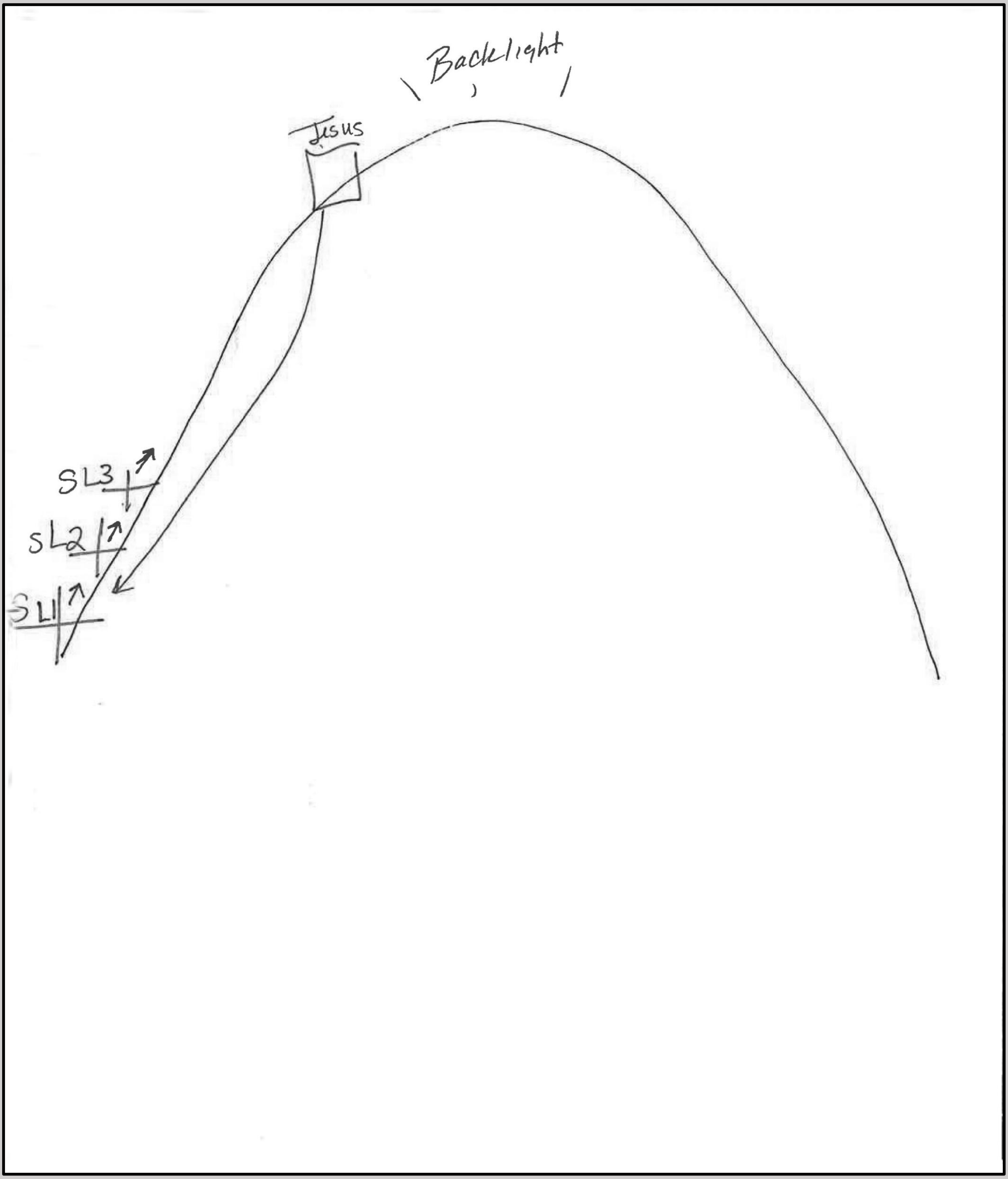


- B6

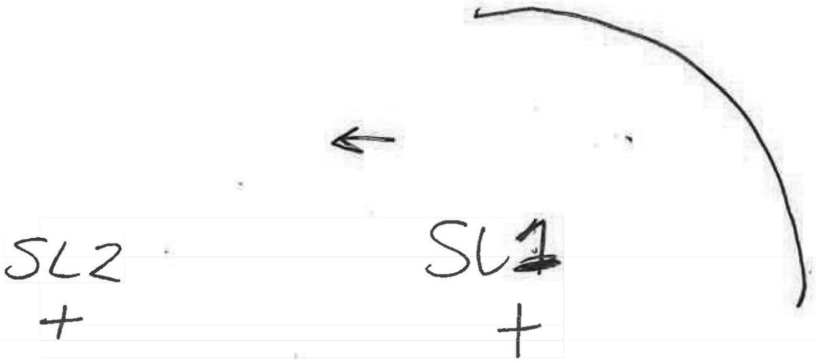


- B2

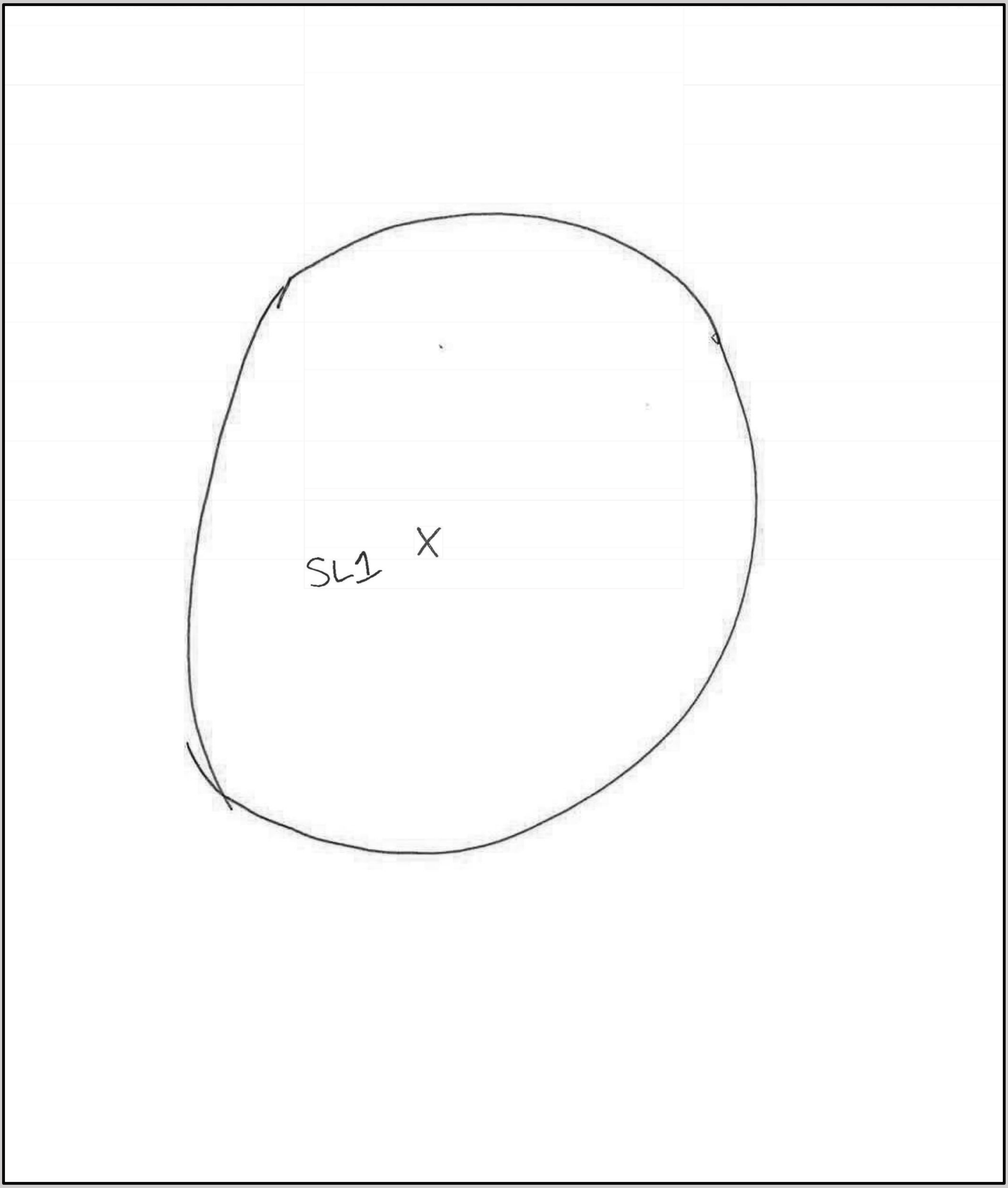


- C5

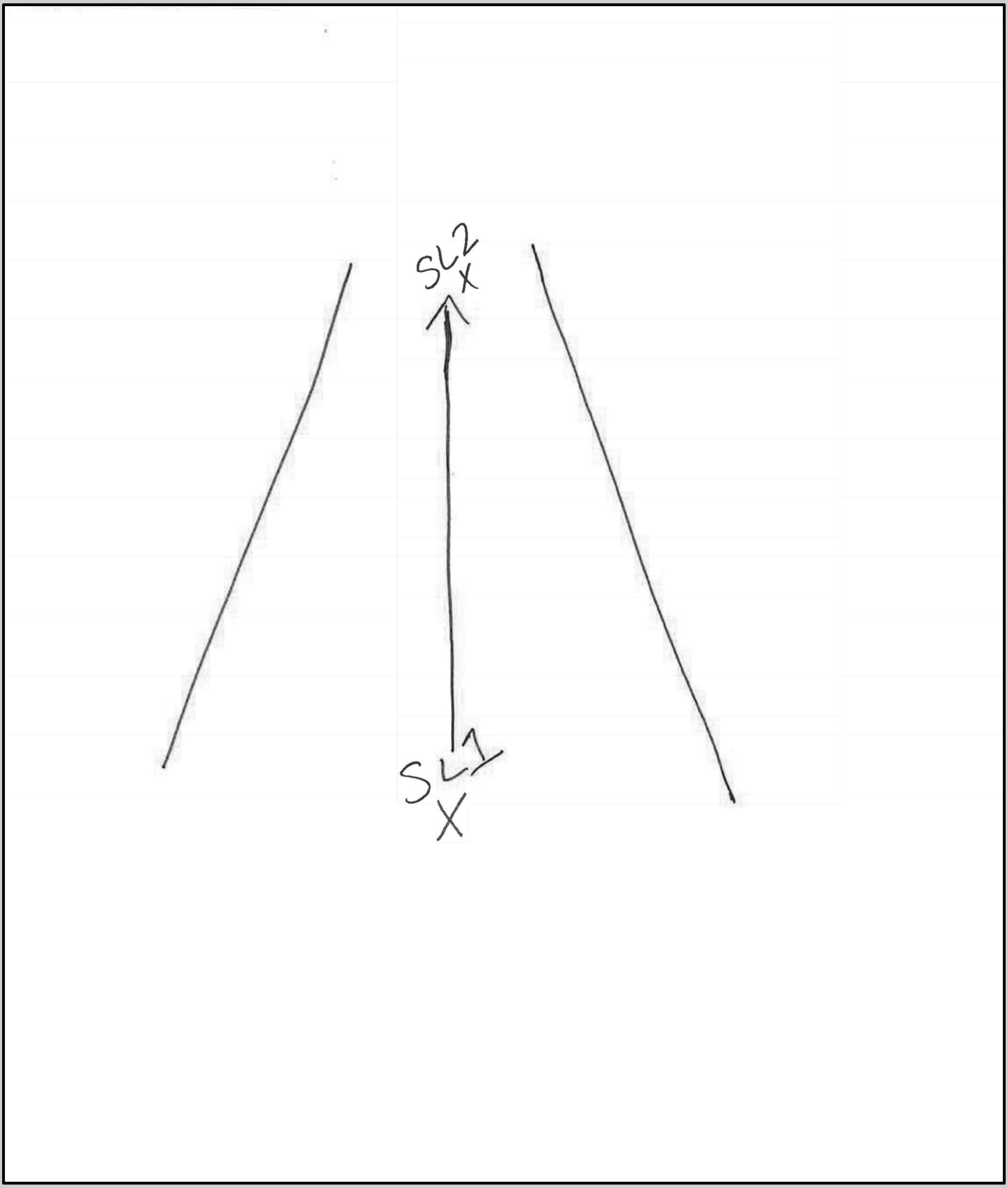


- A5

### *Subject 2*

Sequence: part/space

1 NDE

- Other space (freely hand-drawn)

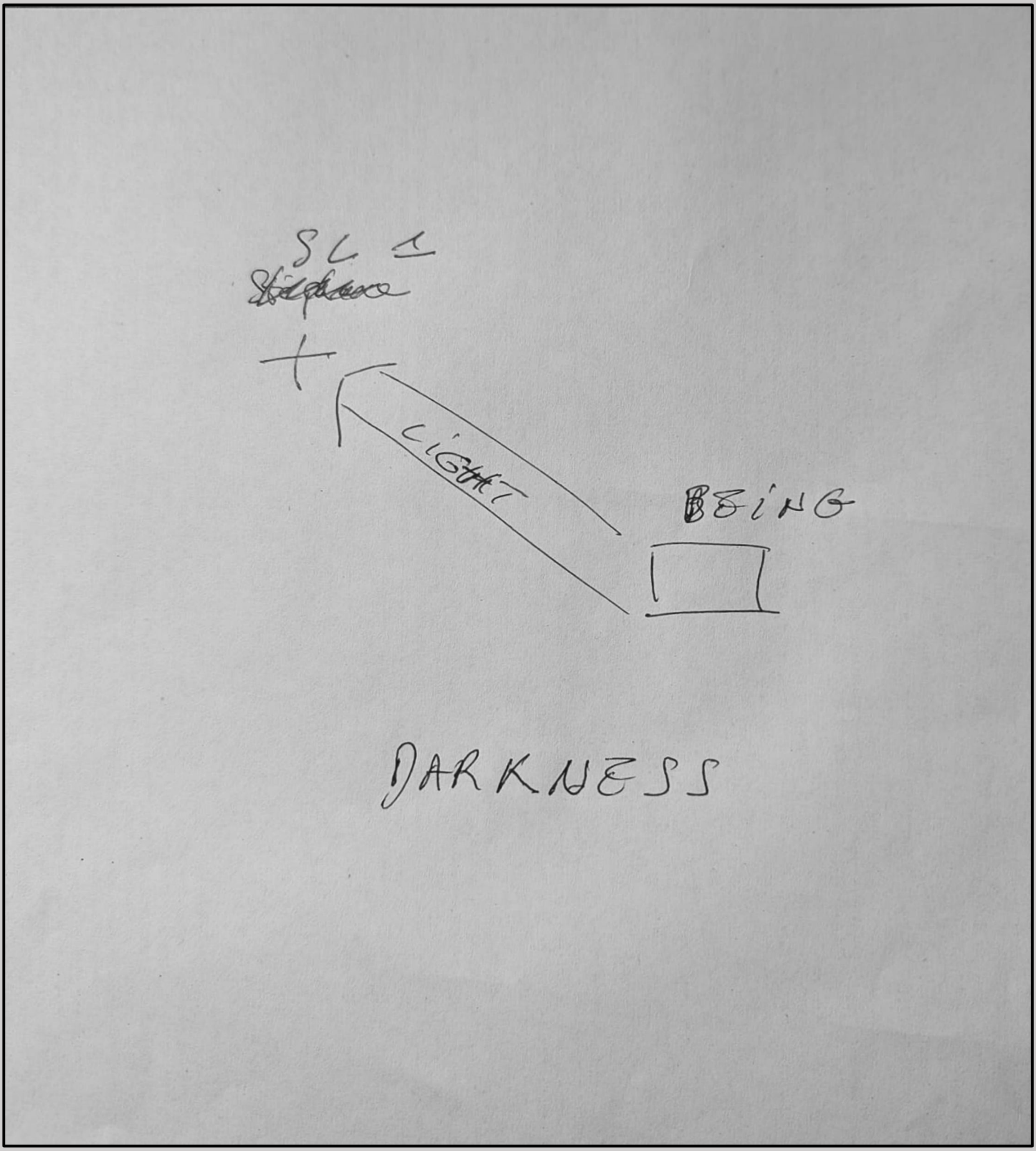


- Other space (freely hand-drawn)

### *Subject 3*

Sequence: part/space

2 NDE

- A1
- B11

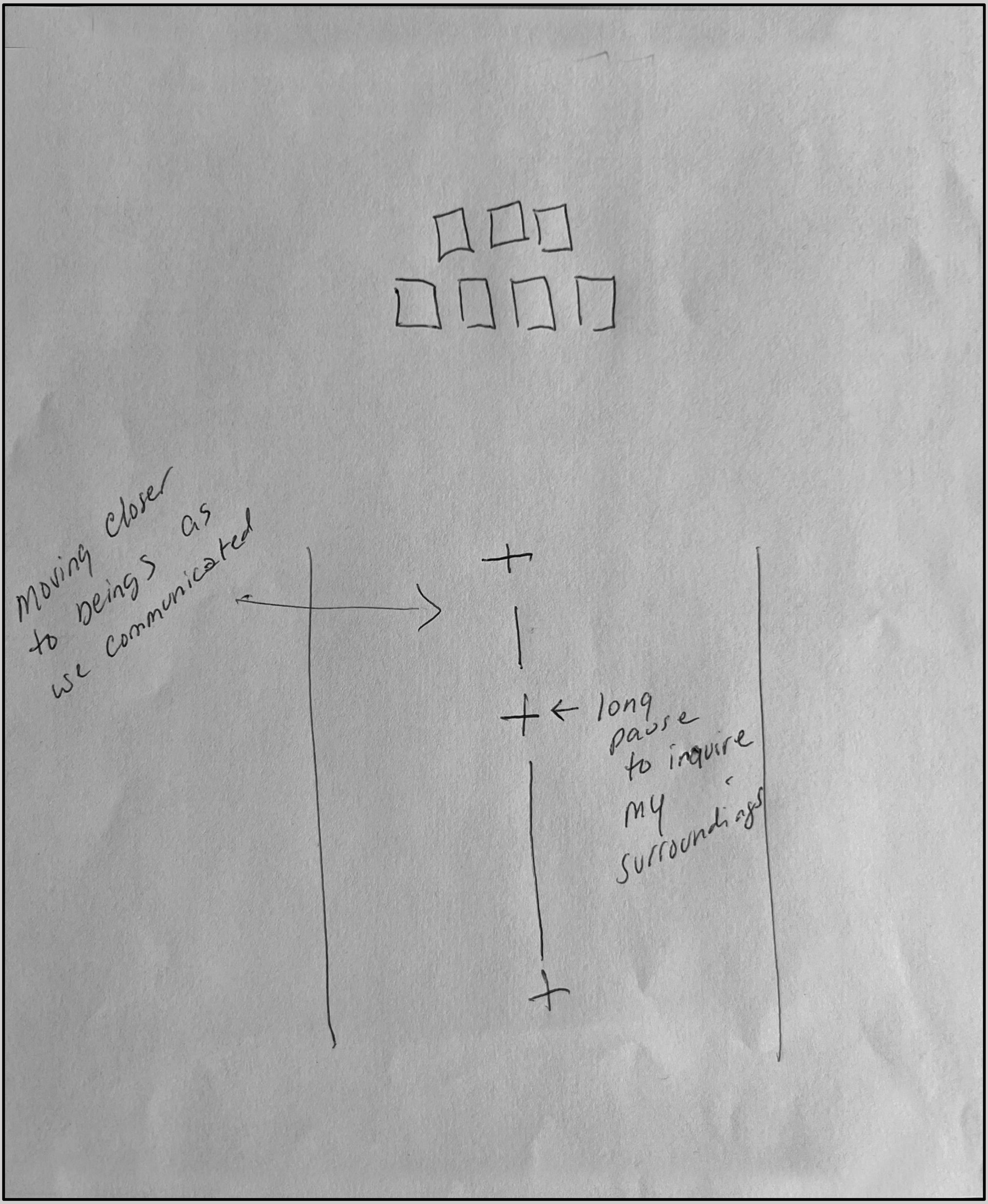

Moving closer to beings as we communicated
← long pause to inquire my surroundings


• A1

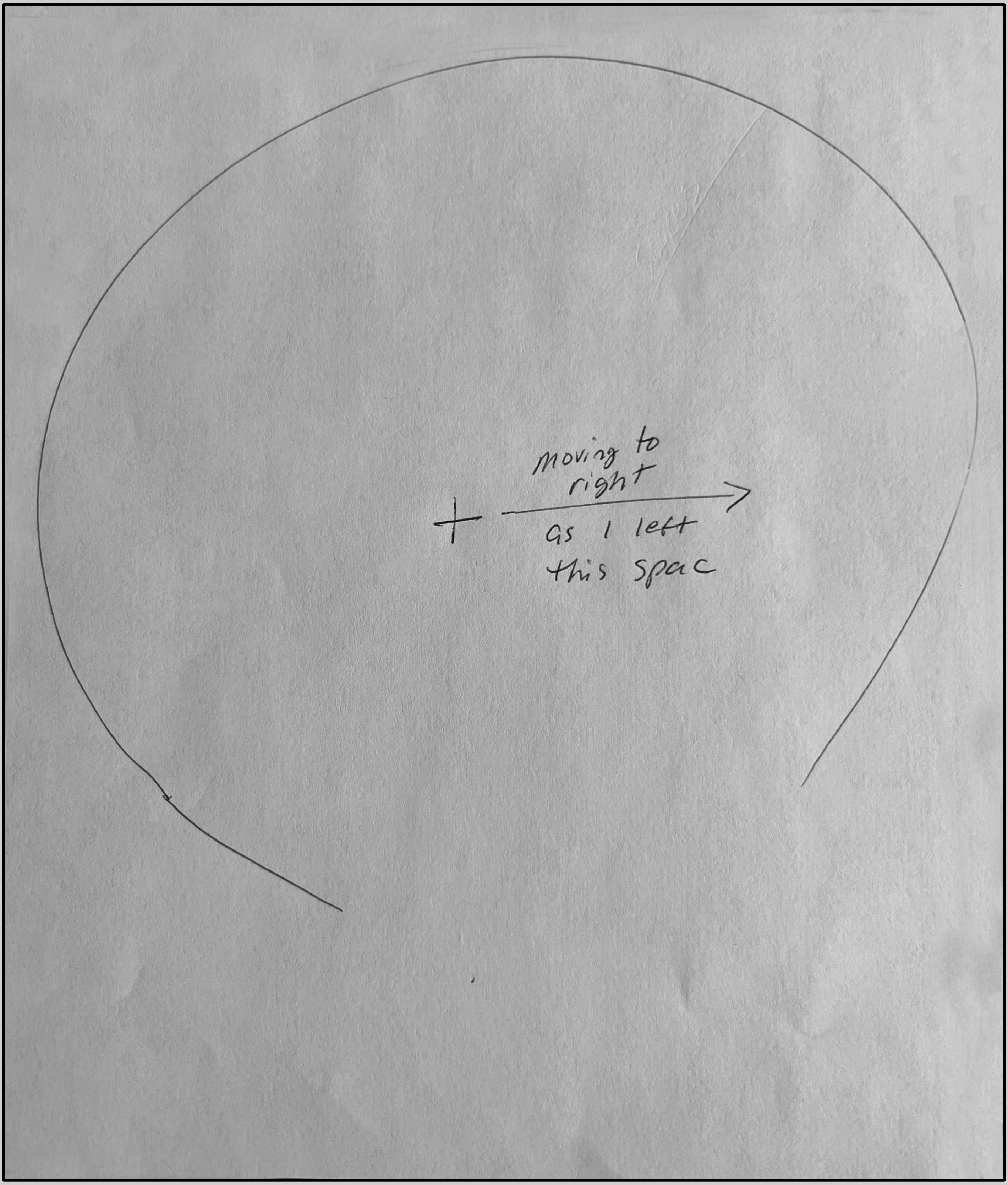


• B11

*Subject 4*

Sequence: part/space

1 OBE + 2 NDE

- OBE Dissociative
- A1
- B10

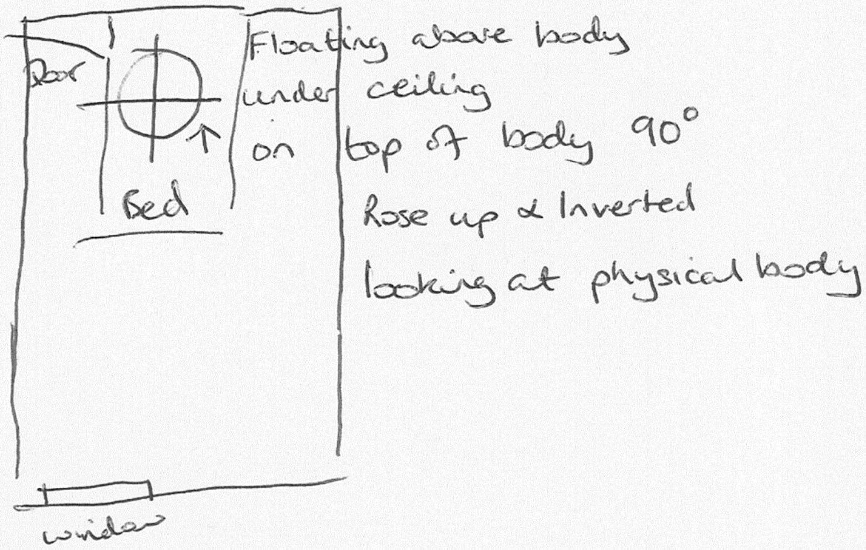


- OBE Dissociative

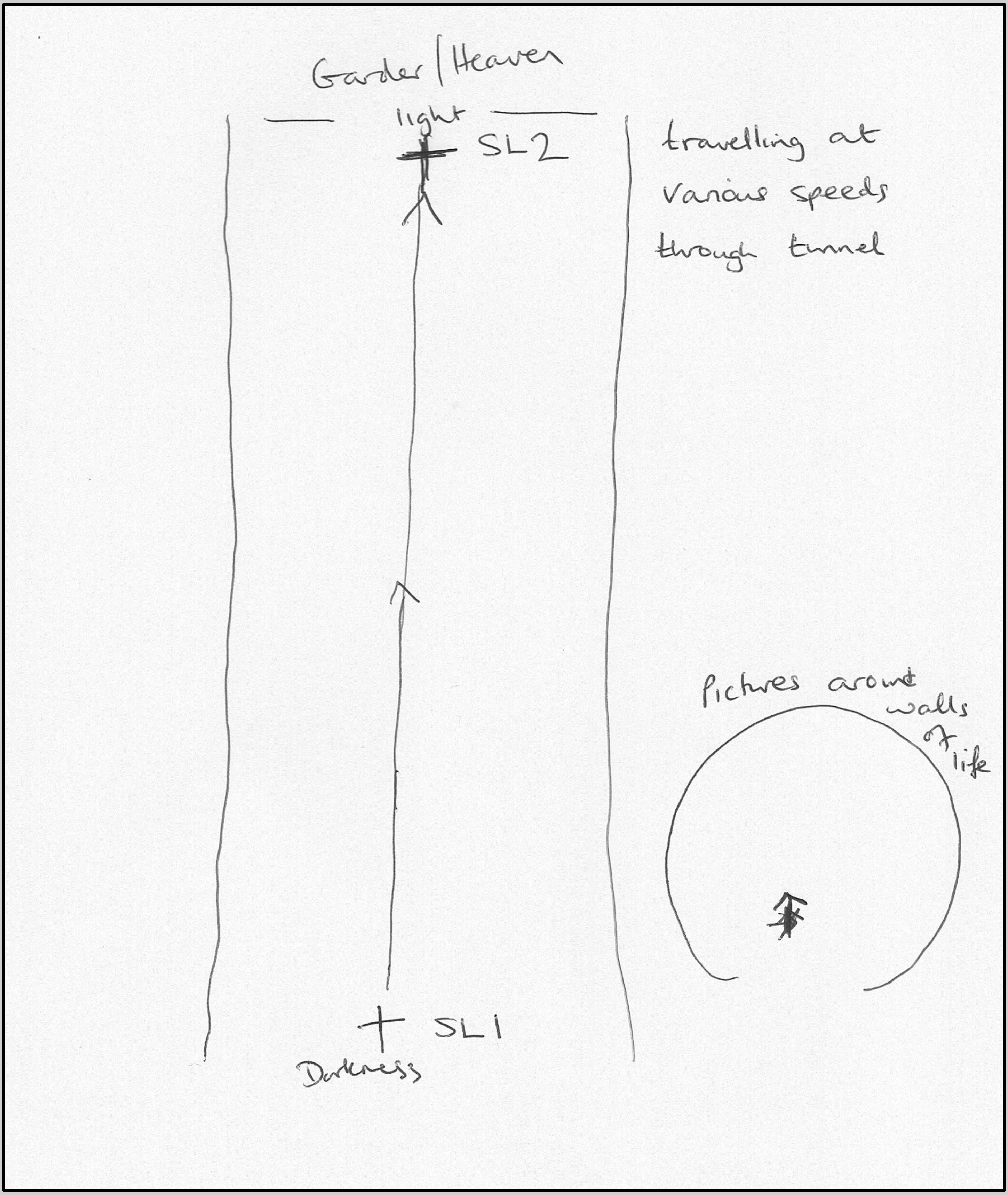

Garden/Heaven
light
SL2
travelling at various speeds through tunnel
Pictures around walls of life
SL1
Darkness


- A1

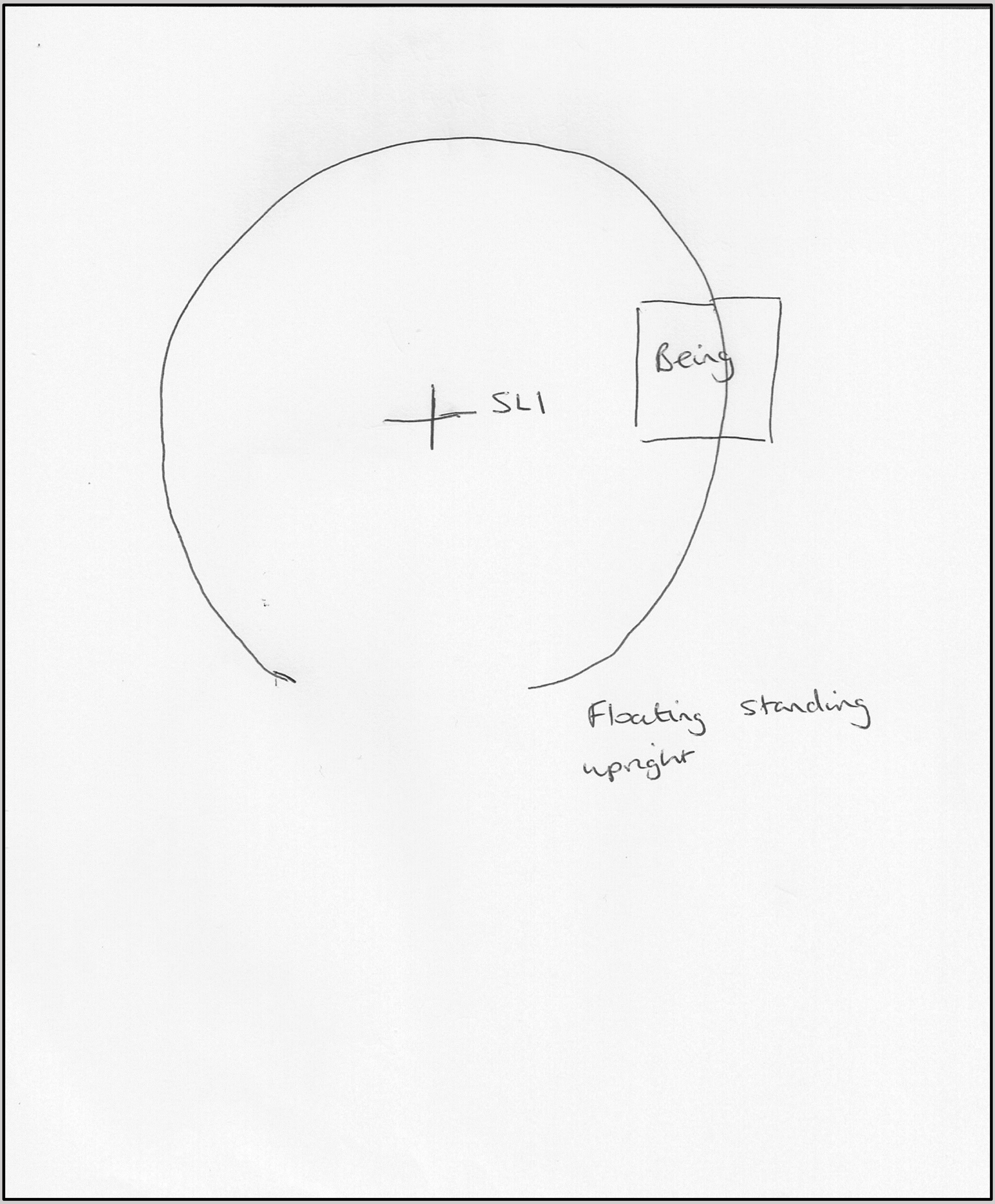


- B10

### *Subject 5*

Sequence: part/space

2 OBE + 4 NDE

- OBE Dissociative
- A1
- C5
- OBE Associative

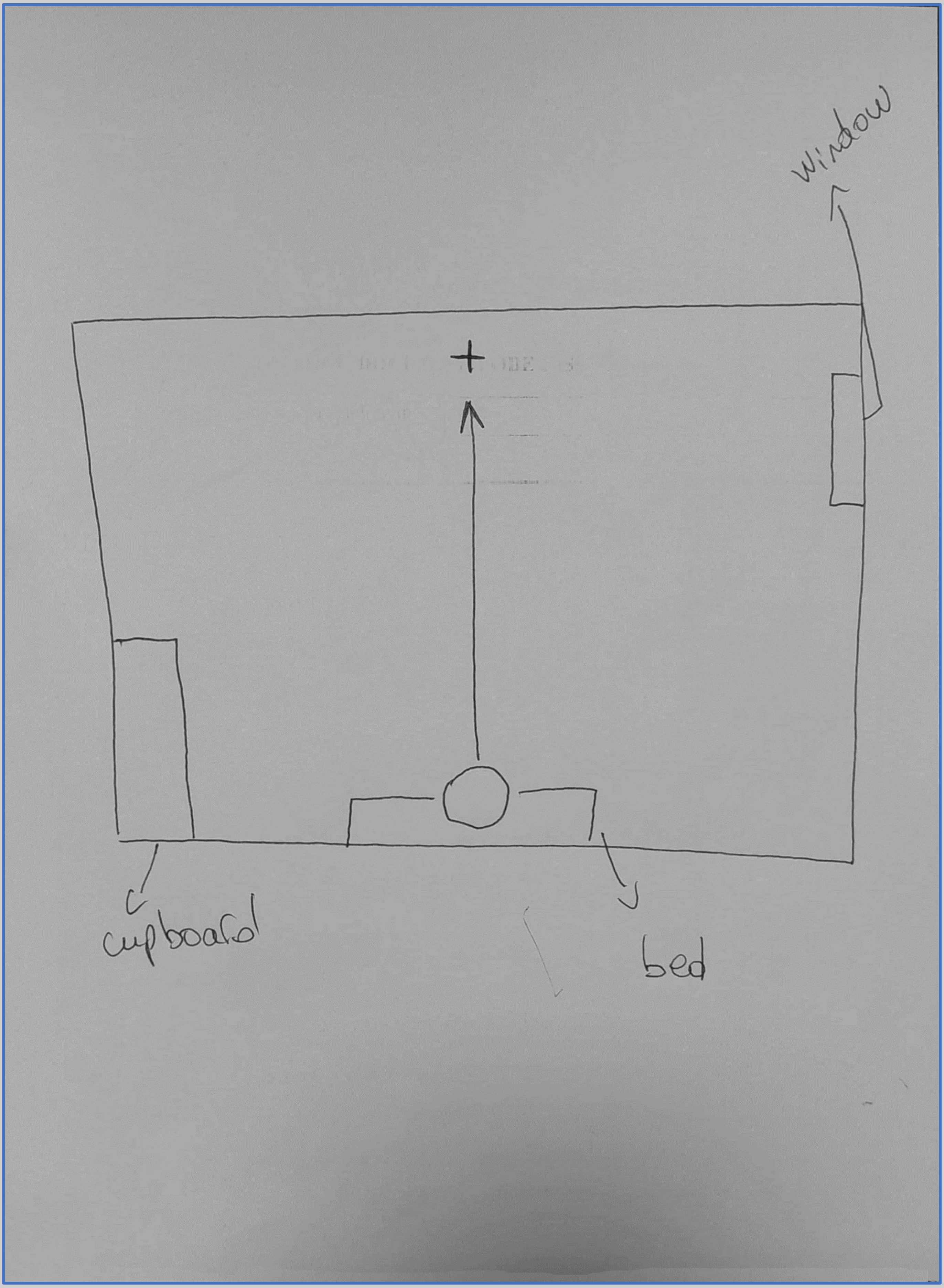


- OBE Dissociative

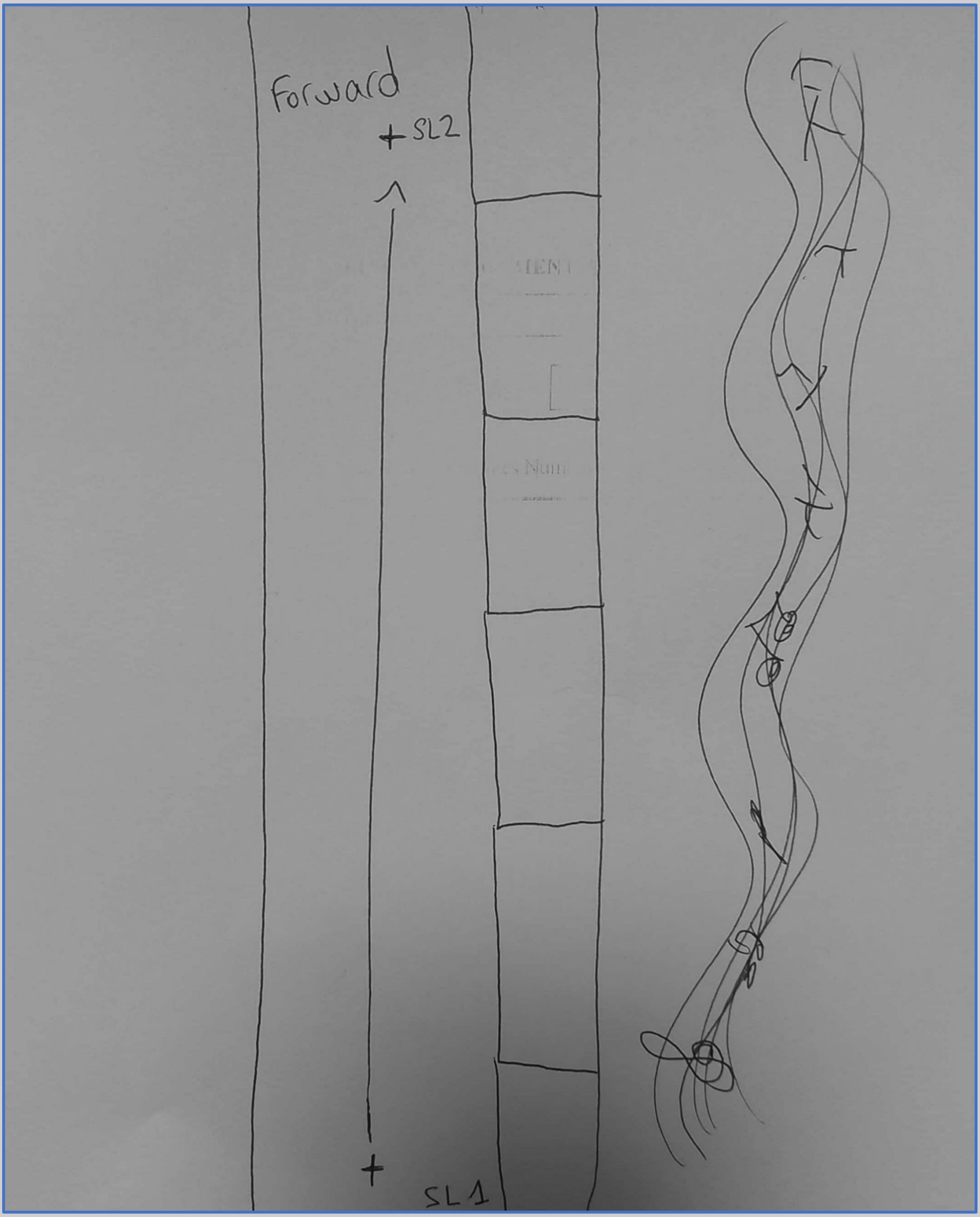


• A1

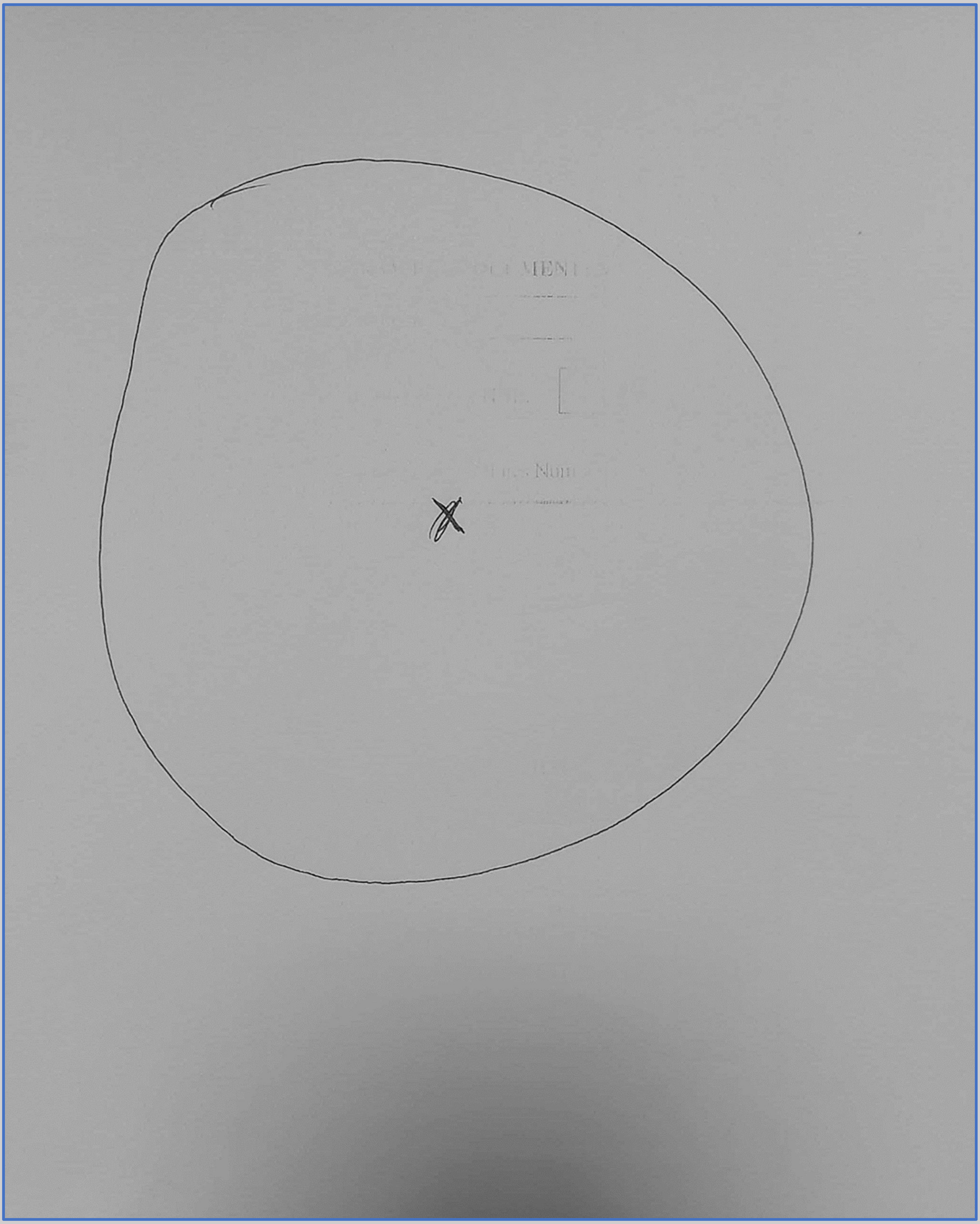


- C5

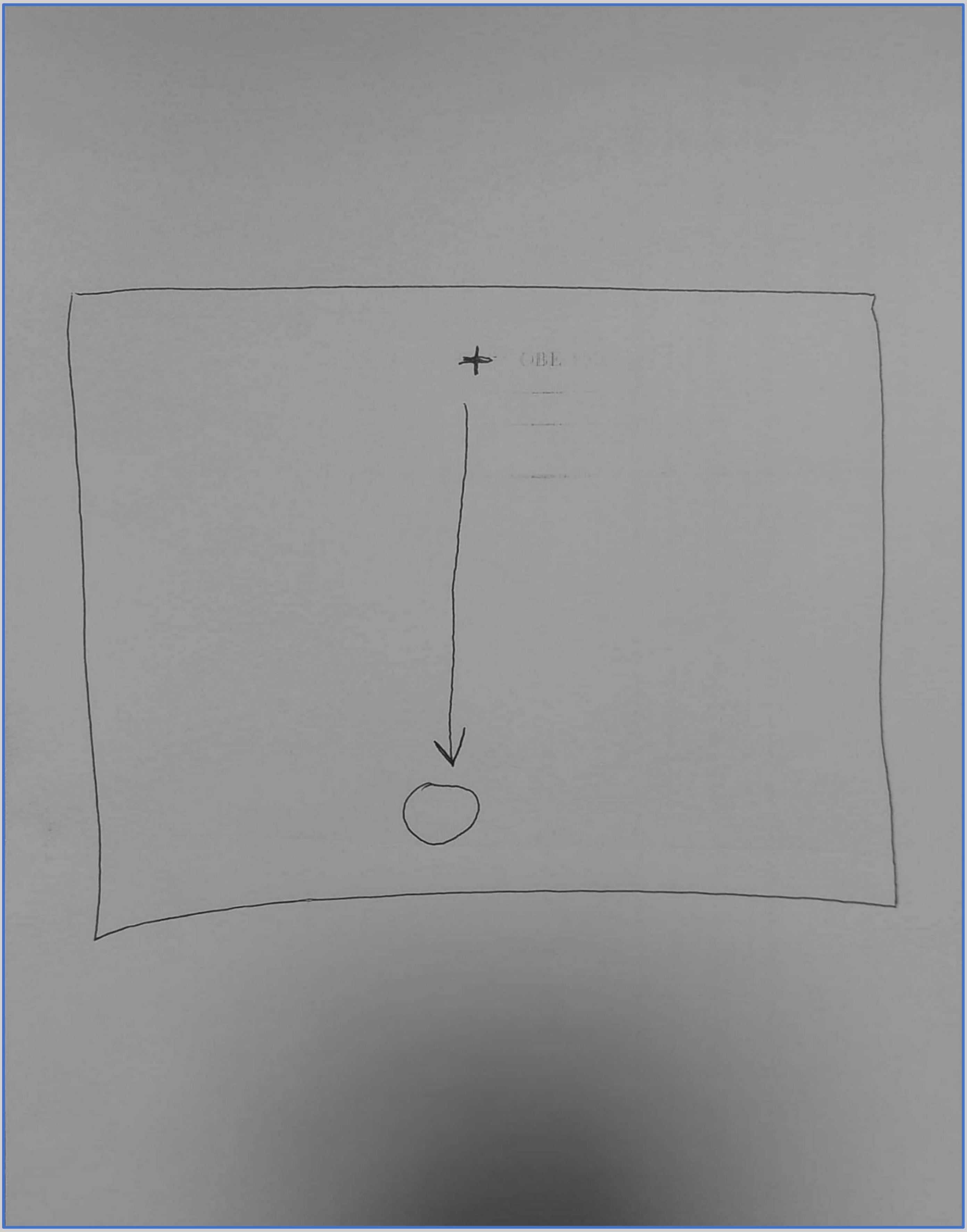


- OBE Associative

### *Subject 6*

Sequence: part/space

2 OBE + 6 NDE

- OBE Dissociative
- A1
- C5
- B12
- C1
- C2
- C5
- OBE Associative

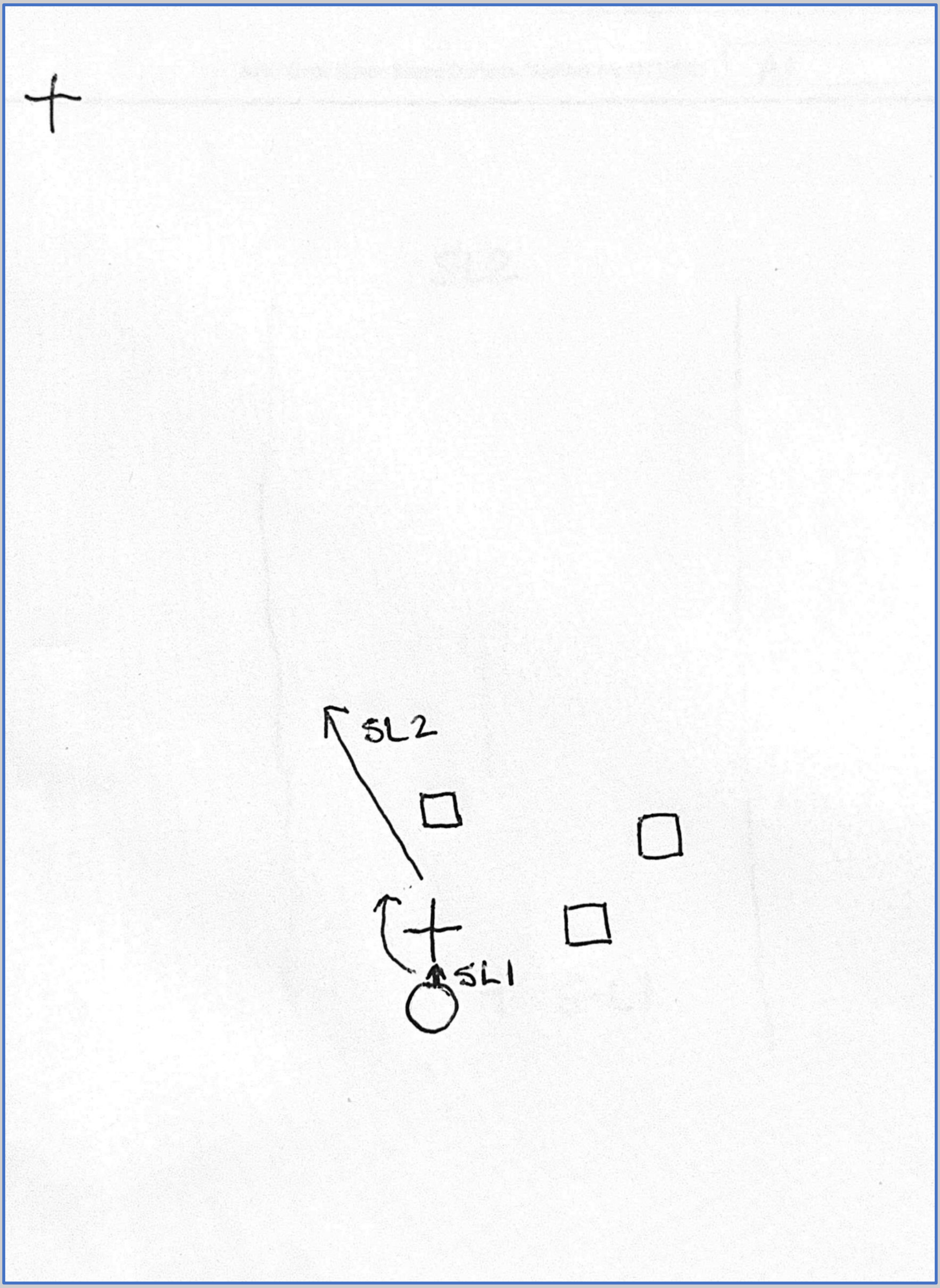


- OBE Dissociative

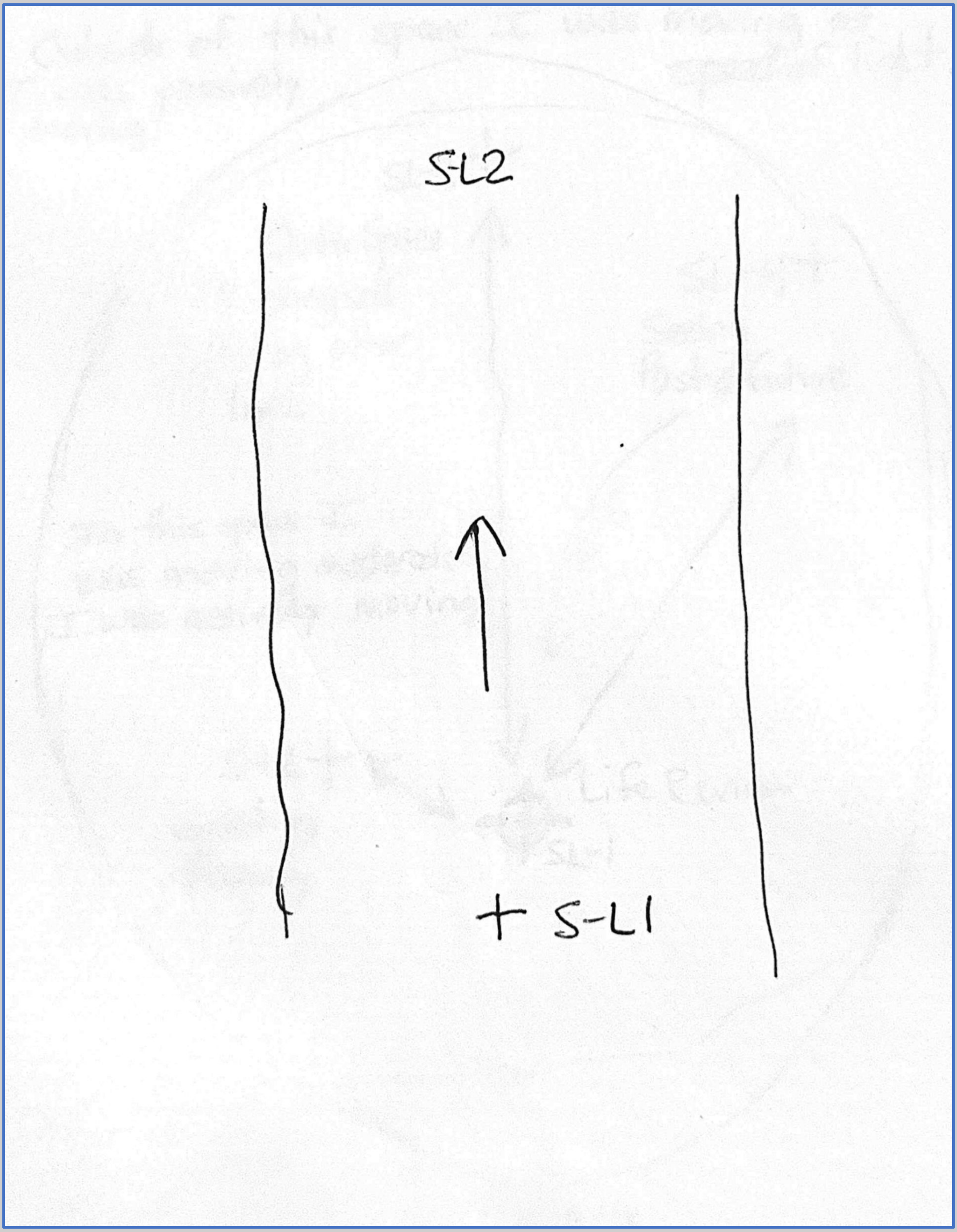


• A1

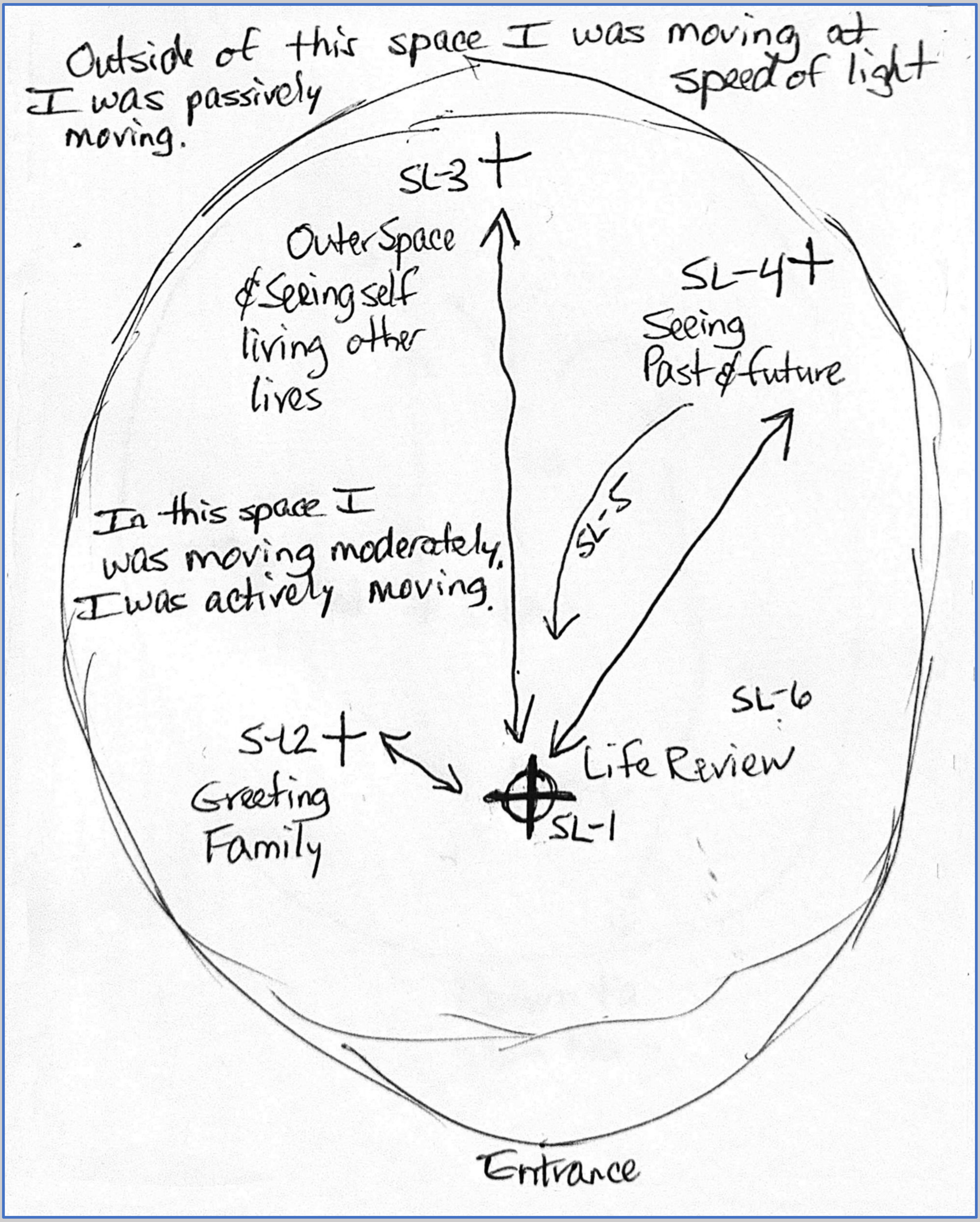

Outside of this space I was moving at speed of light
I was passively moving.
SL-3
Outer Space & Seeing self living other lives
SL-4
Seeing Past & future
SL-5
In this space I was moving moderately. I was actively moving.
SL-6
Life Review
S-L2
Greeting Family
SL-1
Entrance


- C5

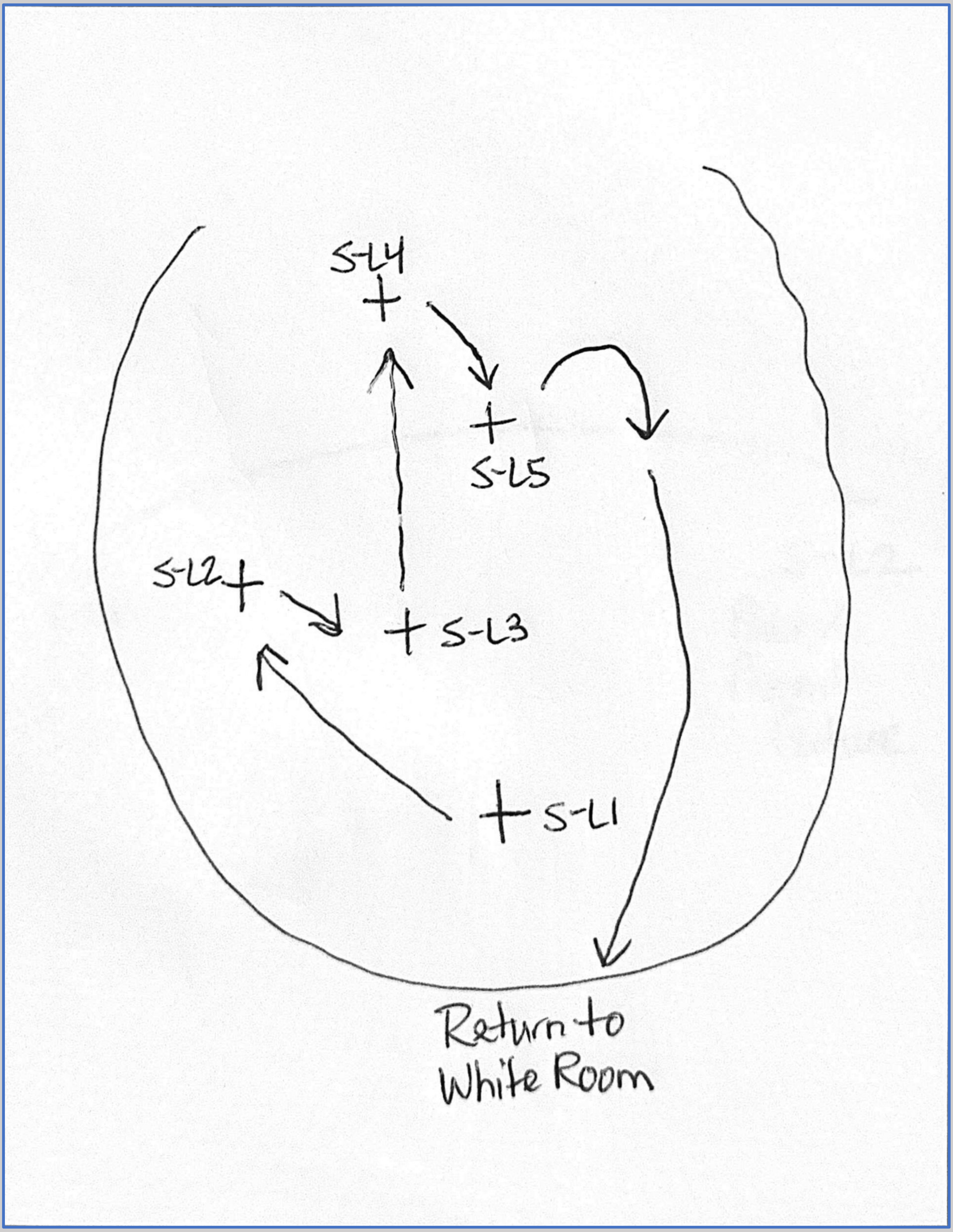


- B12

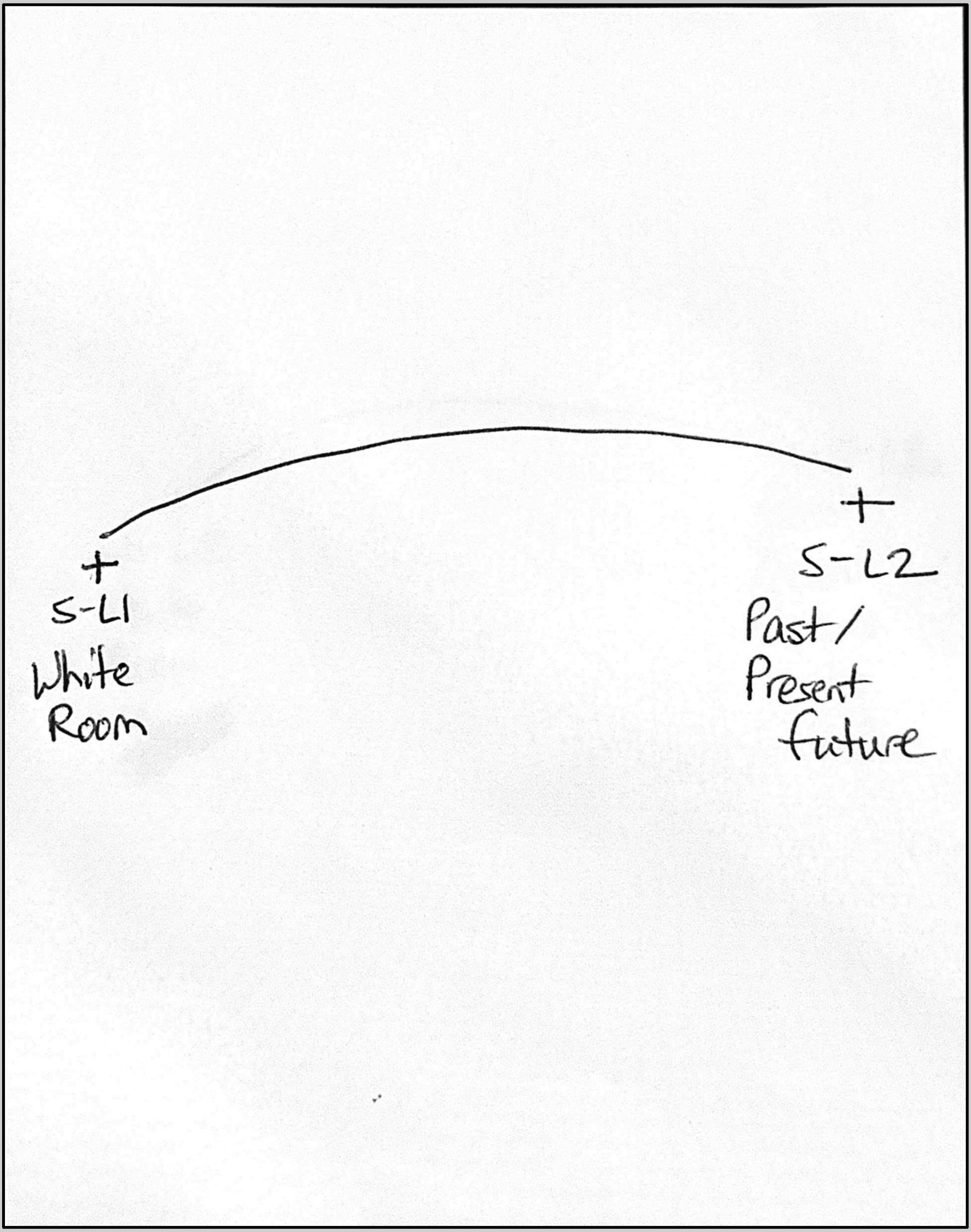


• C1

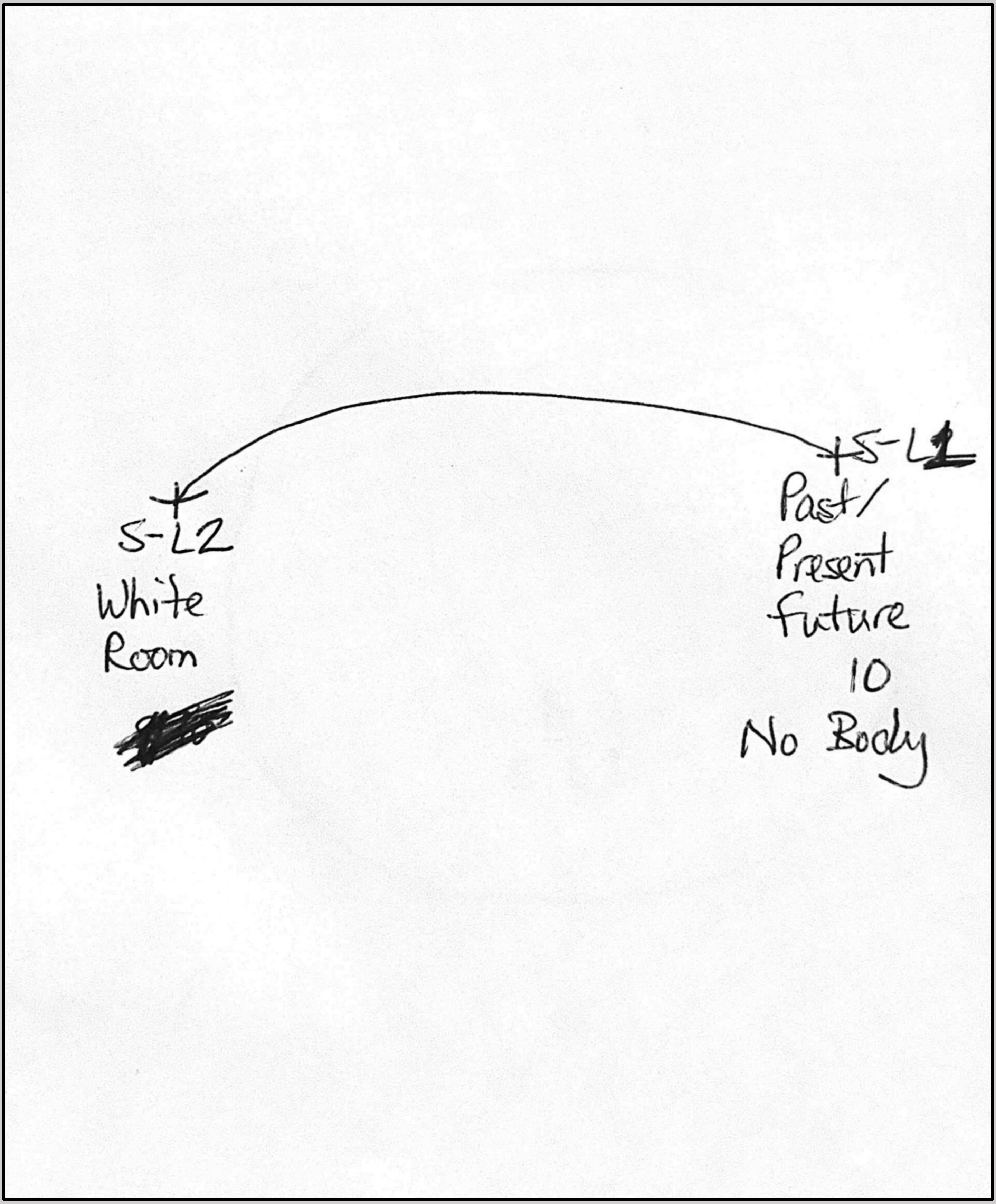


- C2

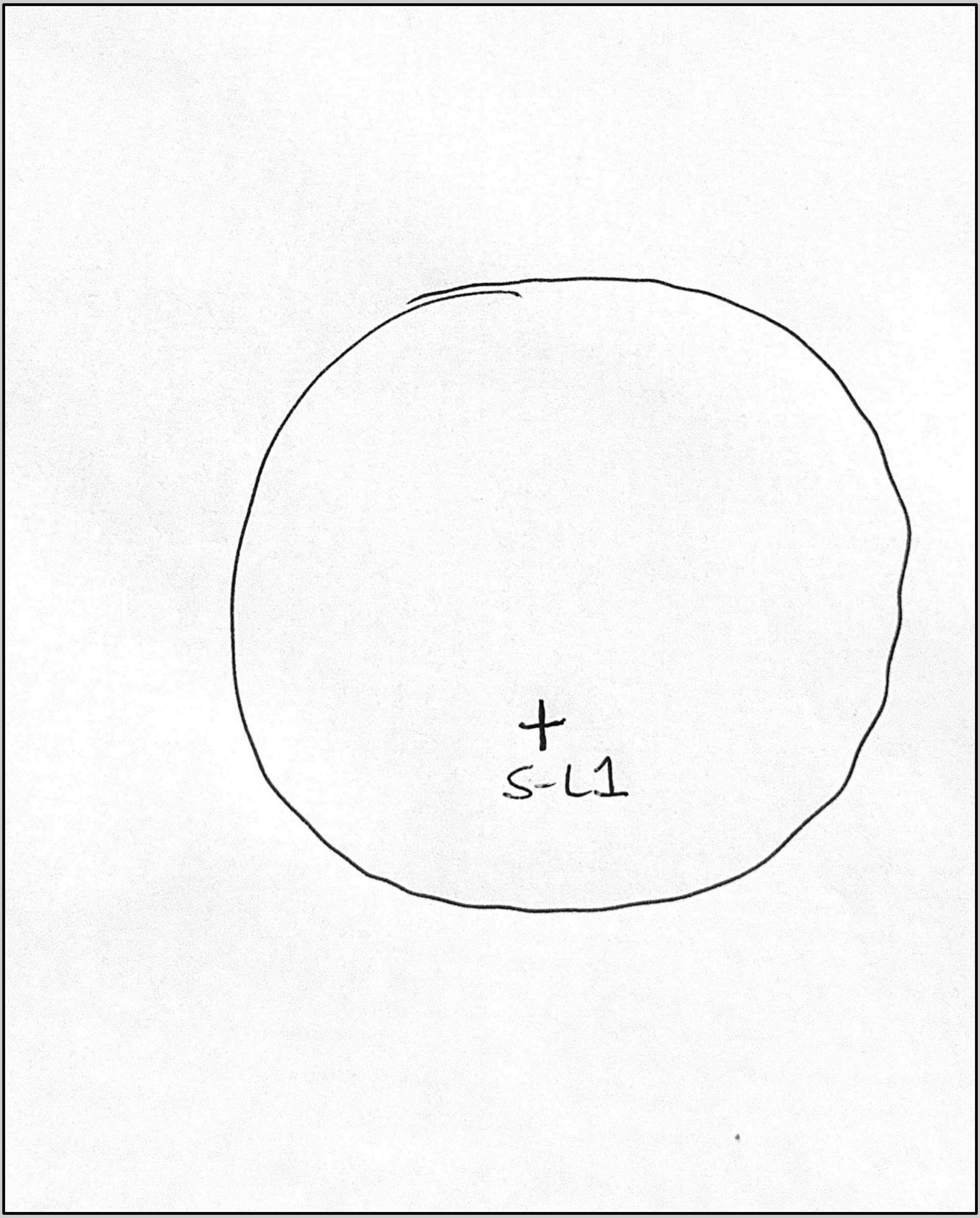


- C5

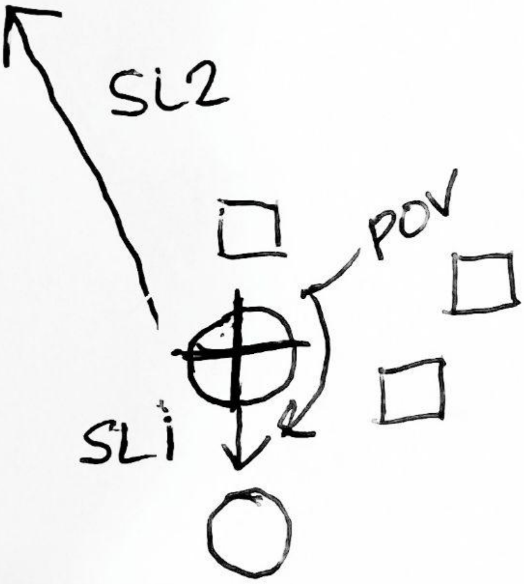


- OBE Associative

### *Subject 7*

Sequence: part/space

1 OBE + 2 NDE

- OBE Dissociative
- A1
- C2

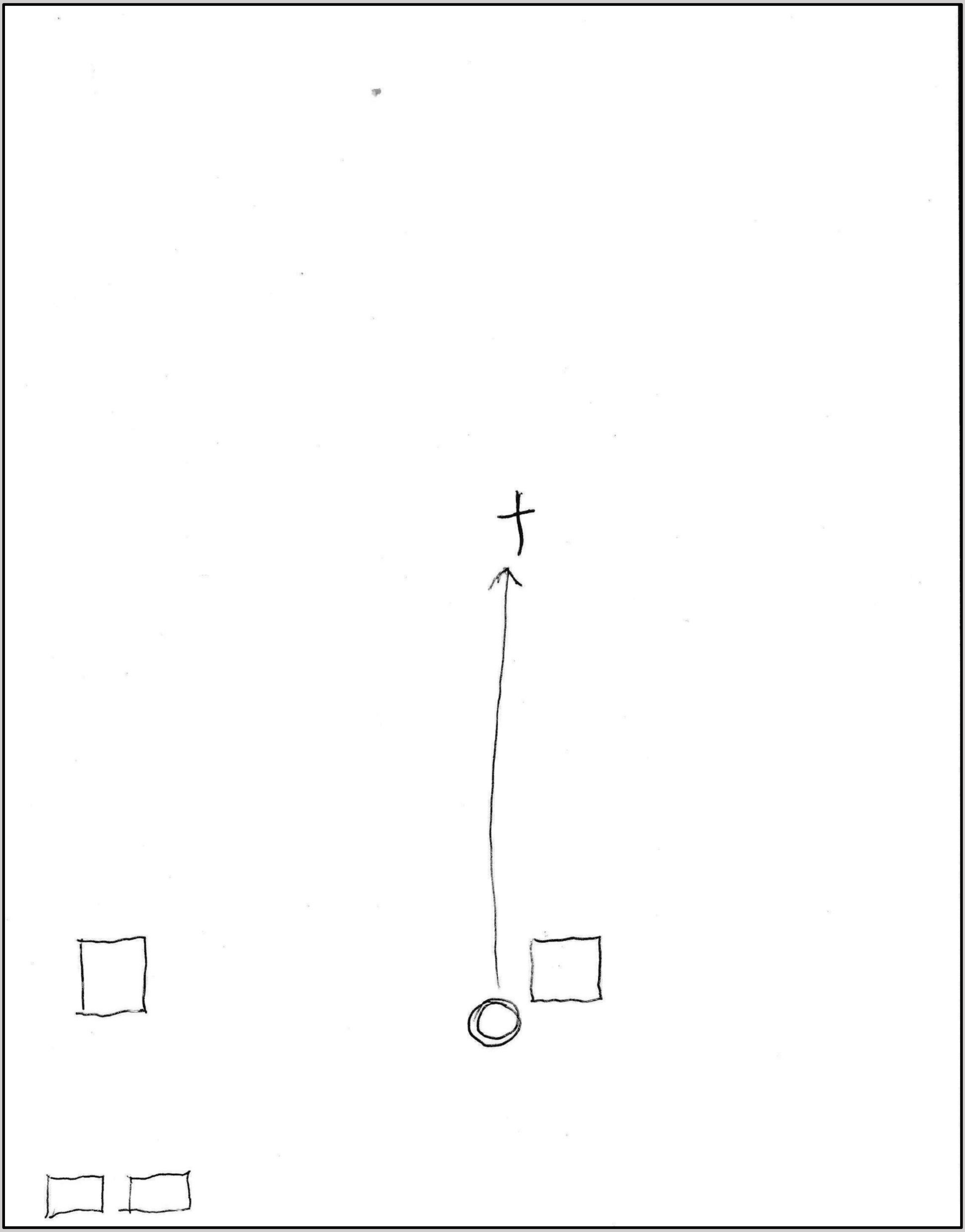

- OBE Dissociative

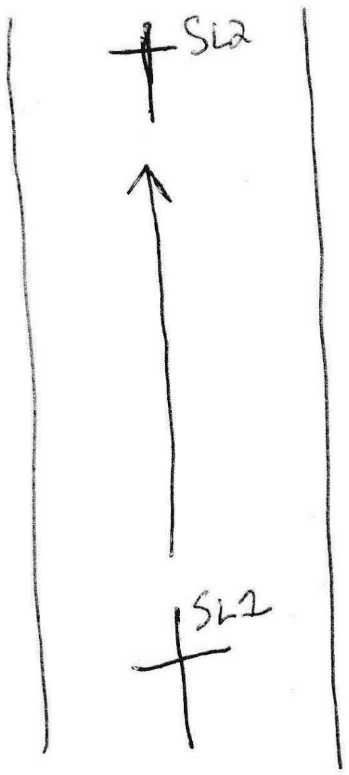


- A1

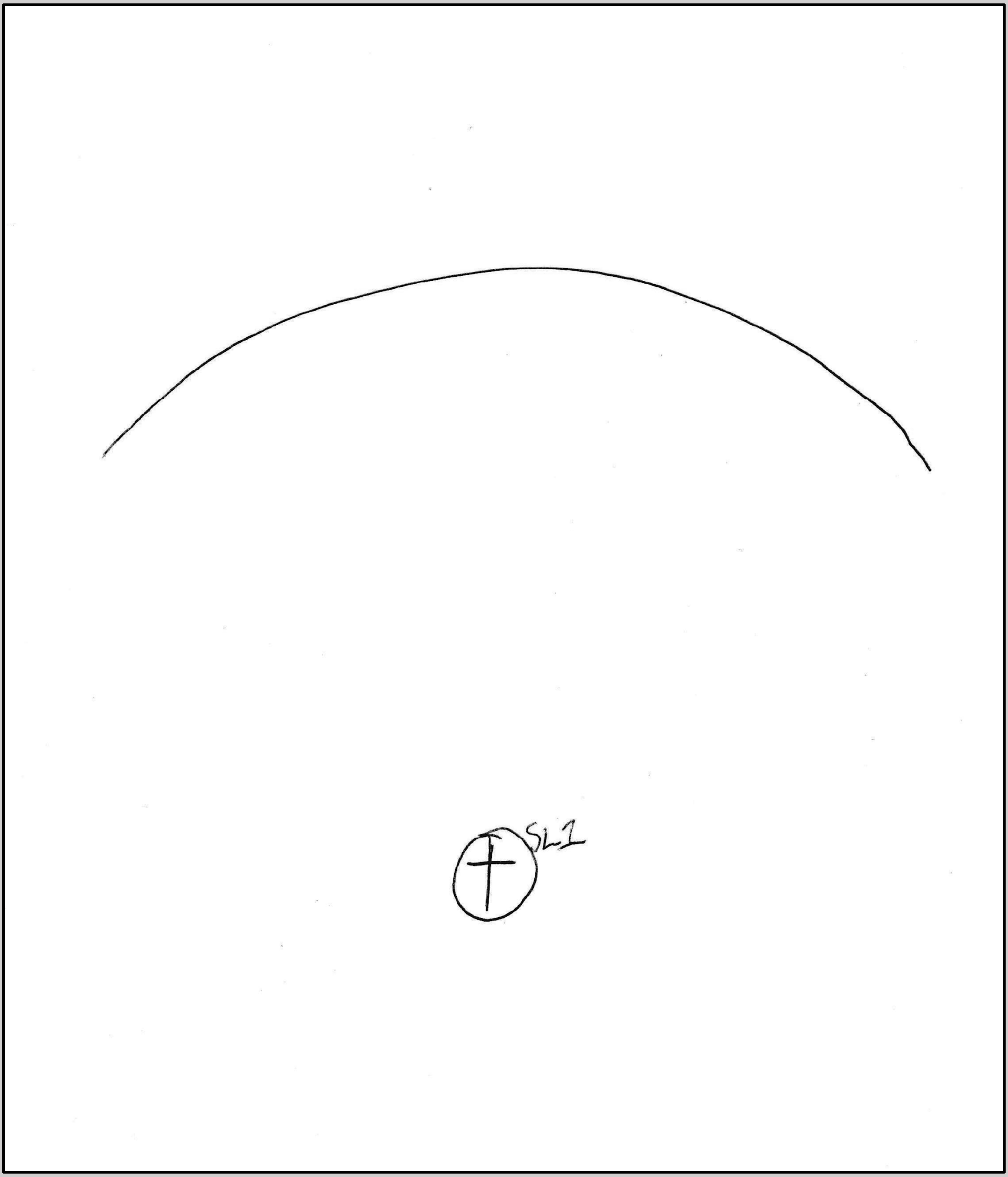


- C2

### *Subject 8*

Sequence: part/space

1 OBE + 1 NDE

- OBE Dissociative
- A2

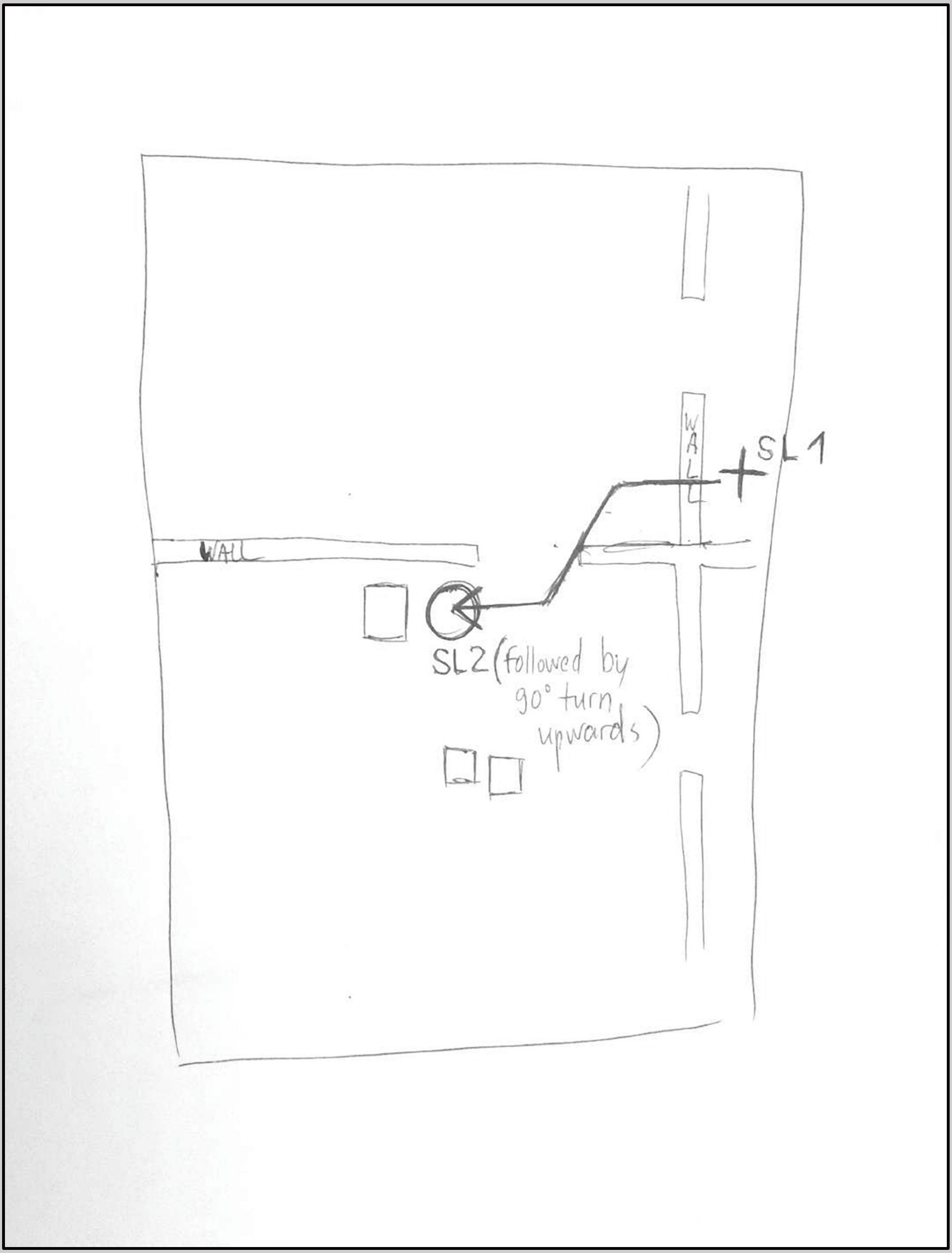


- OBE Dissociative

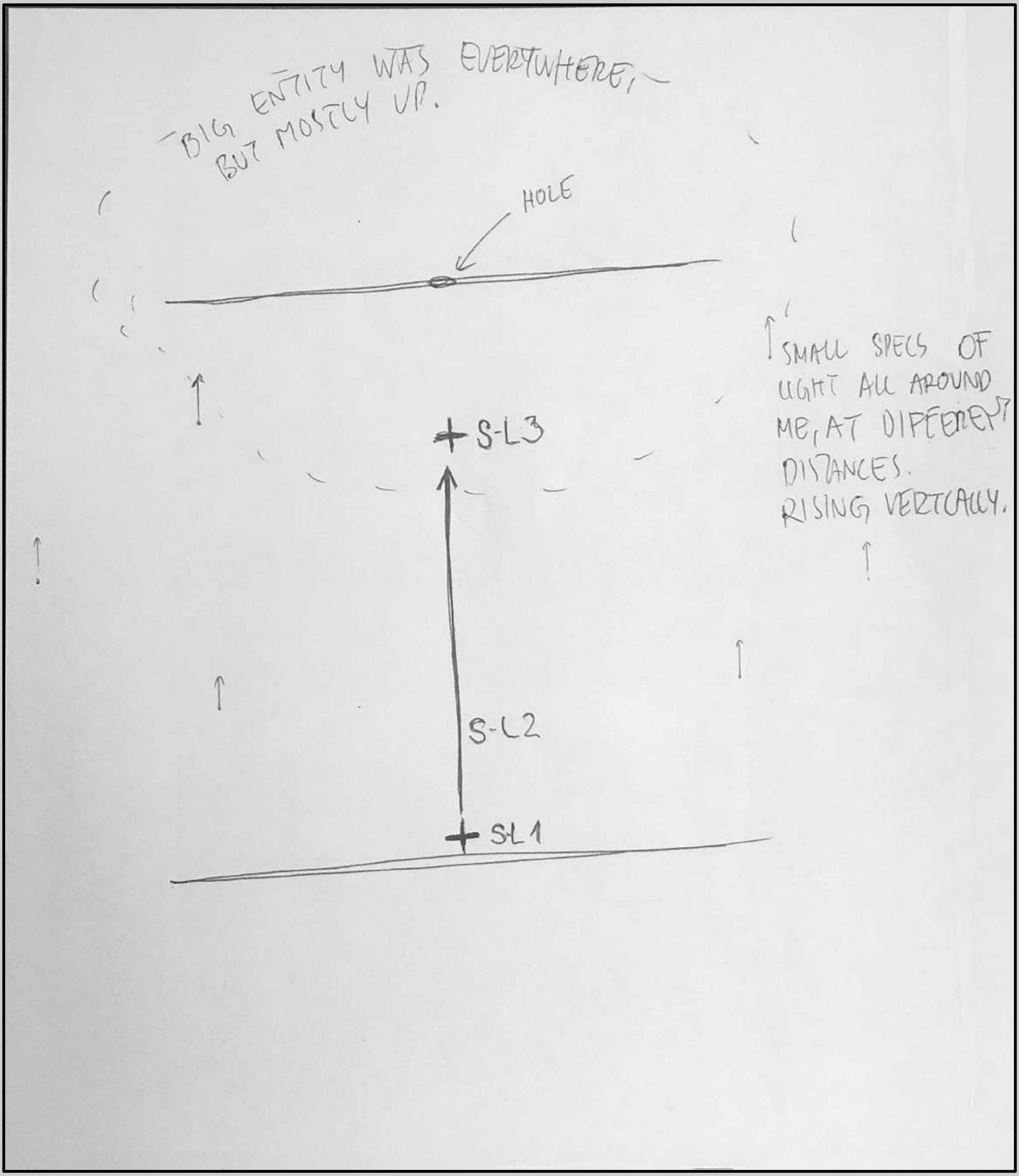

BIG ENTITY WAS EVERYWHERE, BUT MOSTLY UP.
HOLE
SMALL SPECS OF LIGHT ALL AROUND ME, AT DIFFERENT DISTANCES. RISING VERTCALLY.
S-L3
S-L2
S-L1


- A2

### *Subject 9*

Sequence: part/space

1 OBE + 2 NDE

- A5
- A5
- OBE Associative

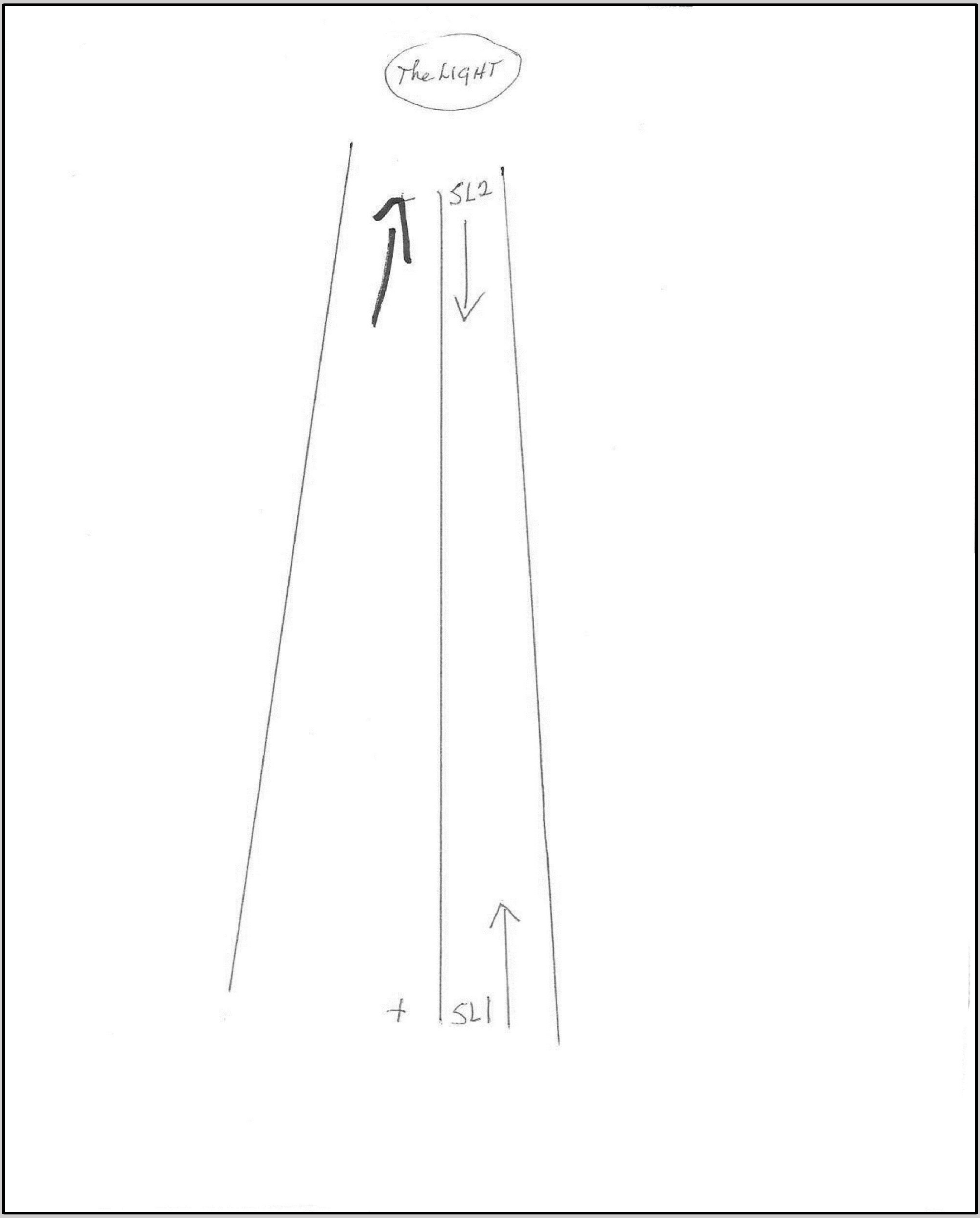


- A5

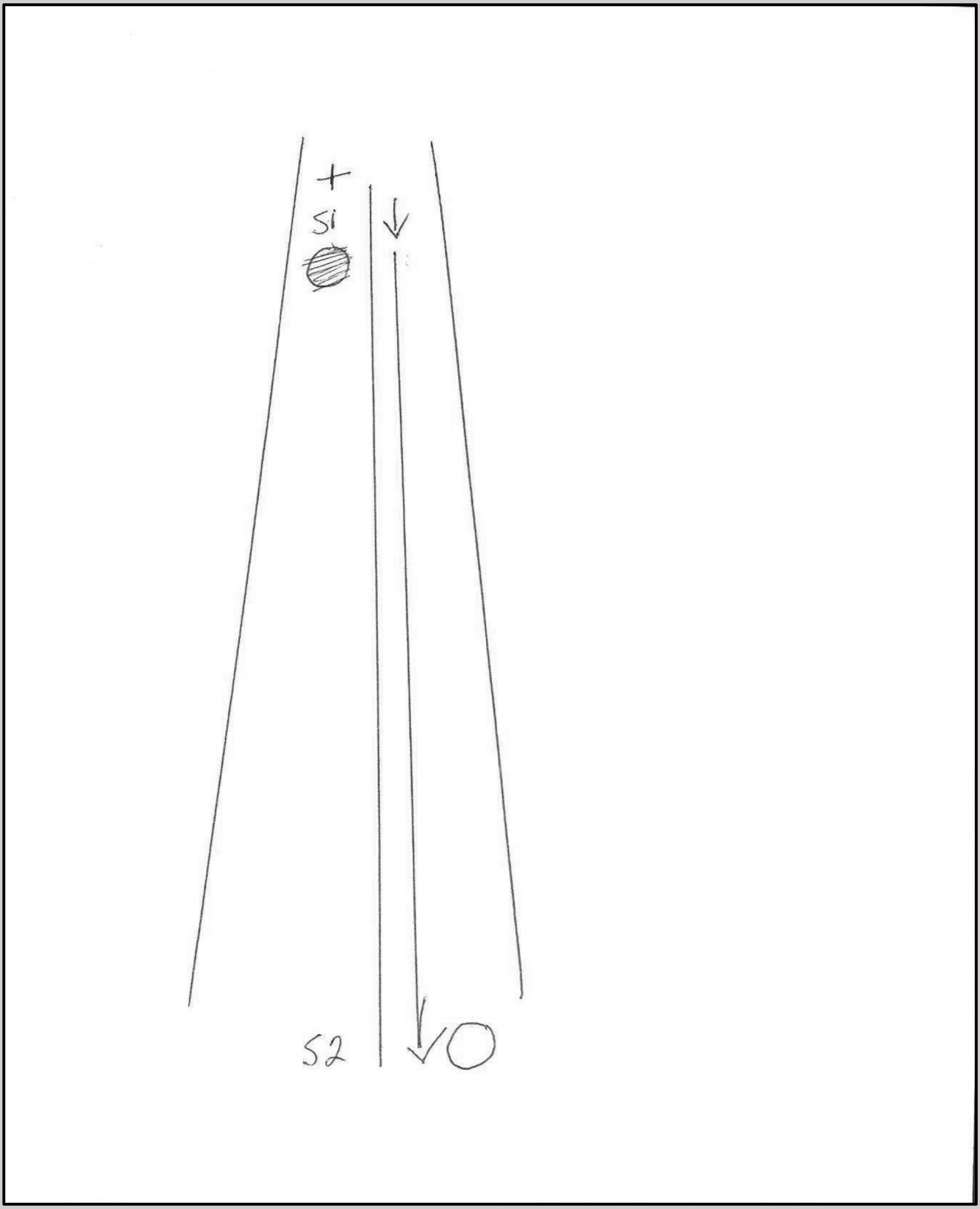


- A5

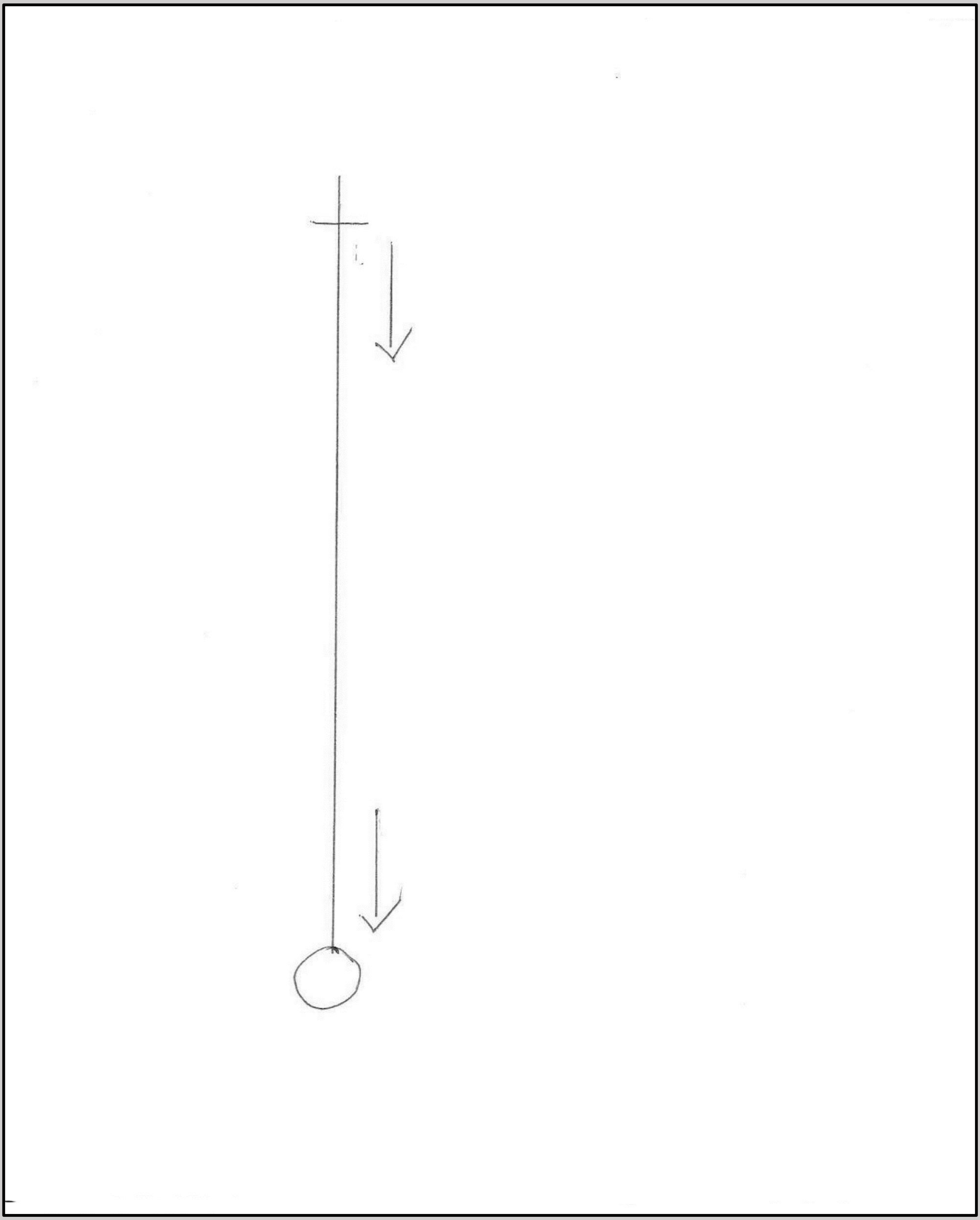

- OBE Associative

### *Subject 10*

Sequence: part/space

1 OBE + 5 NDE

- A5
- B6
- C5
- B7
- A9
- OBE Associative

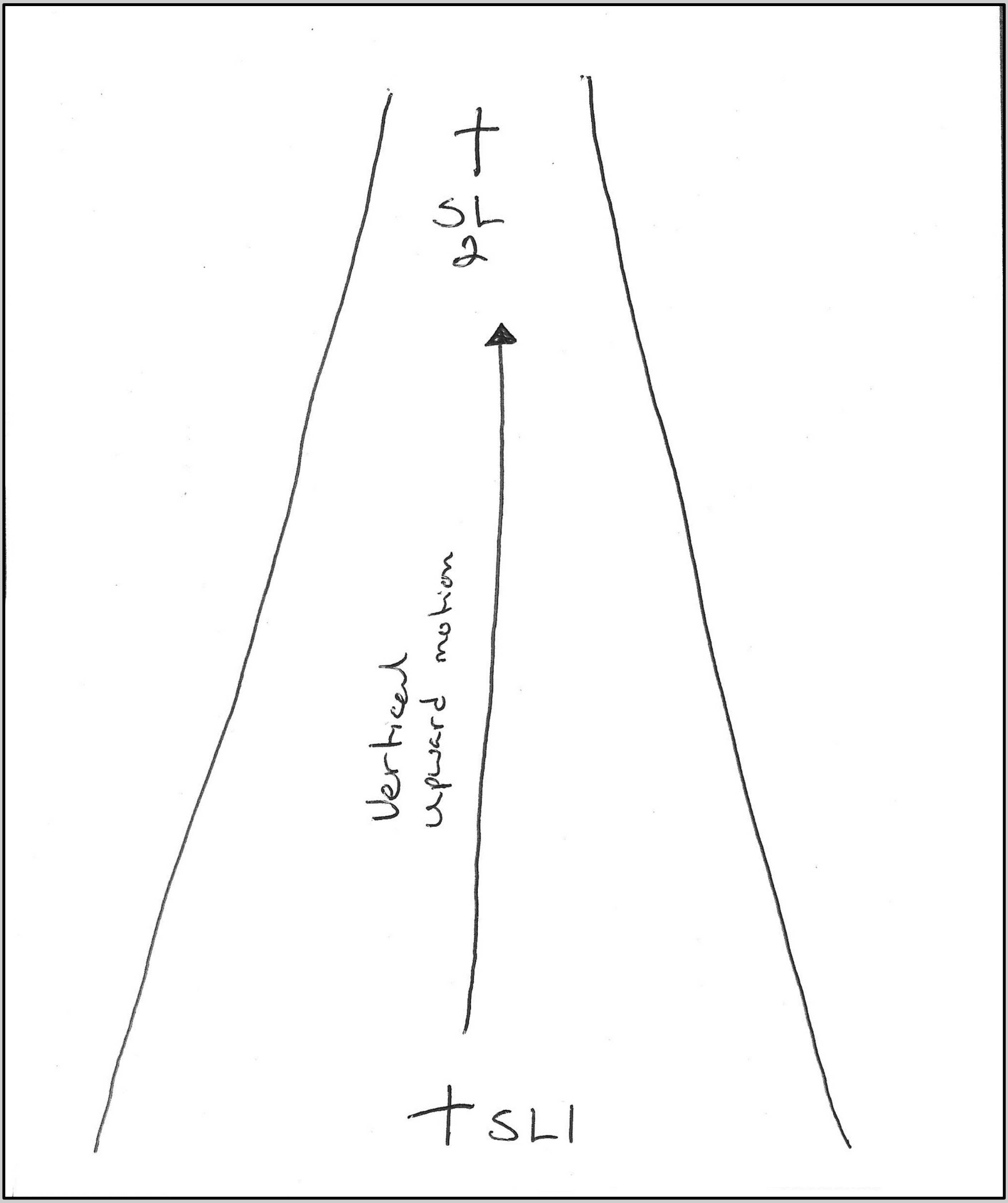


- A5

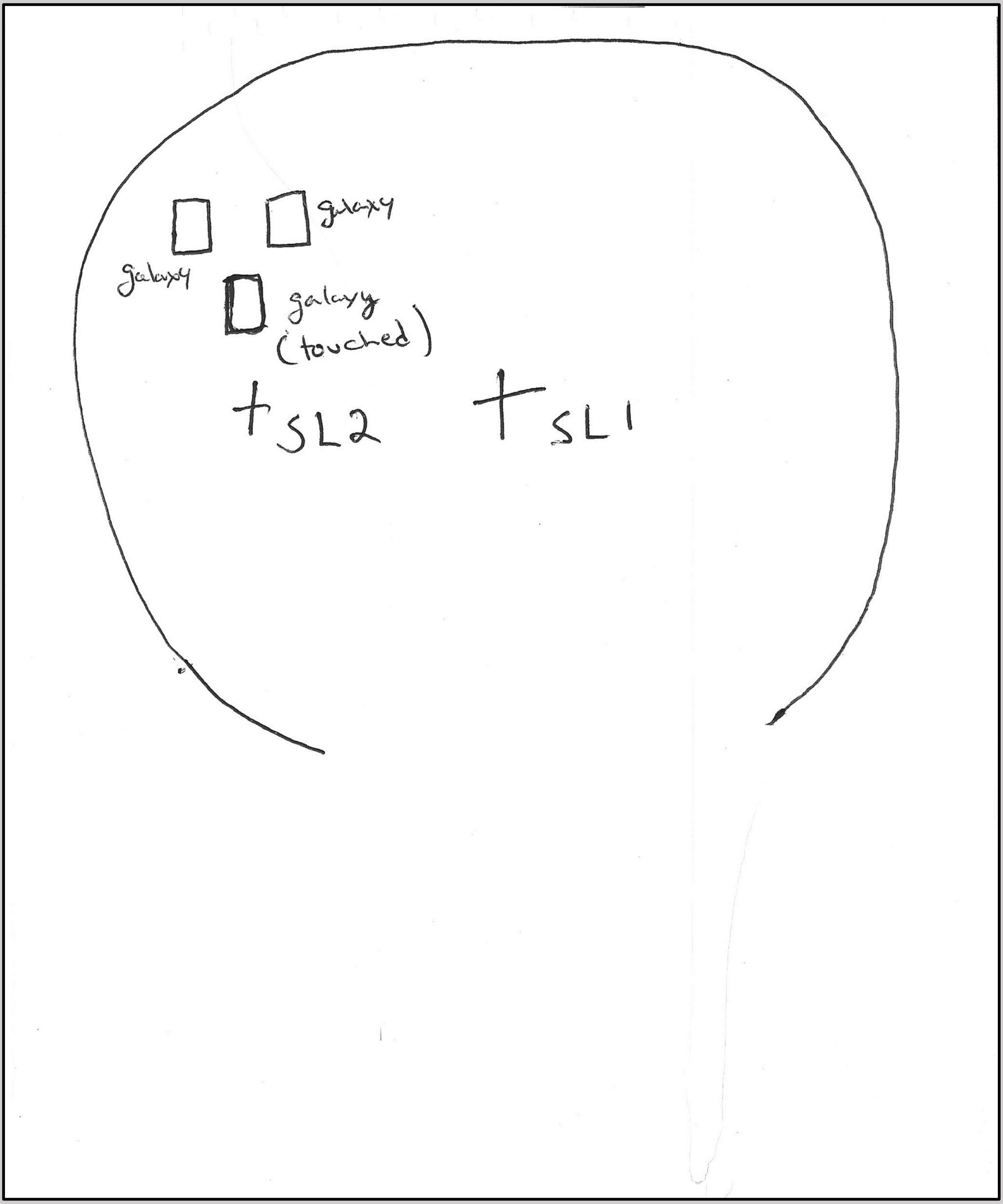


- B6

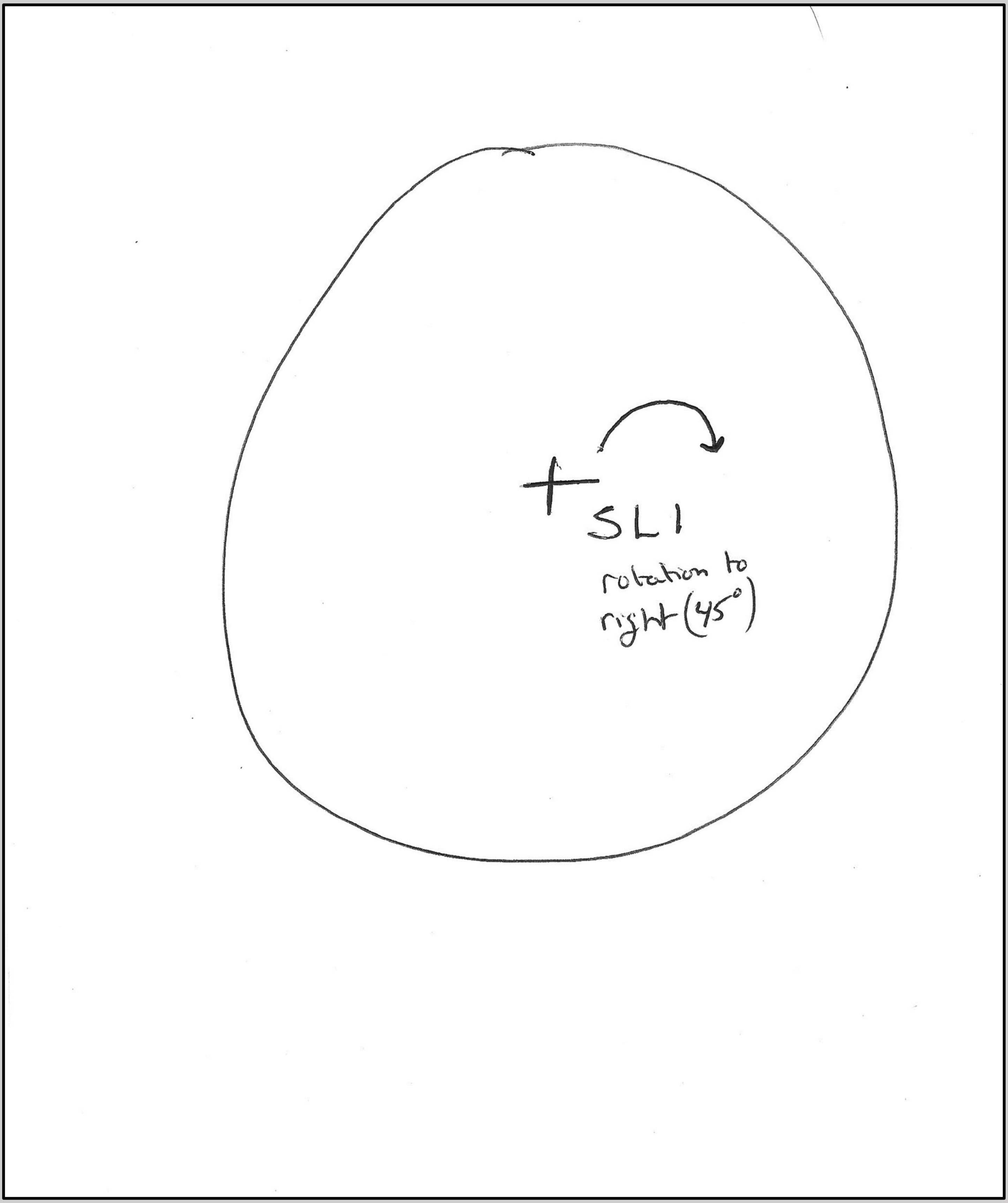


- C5

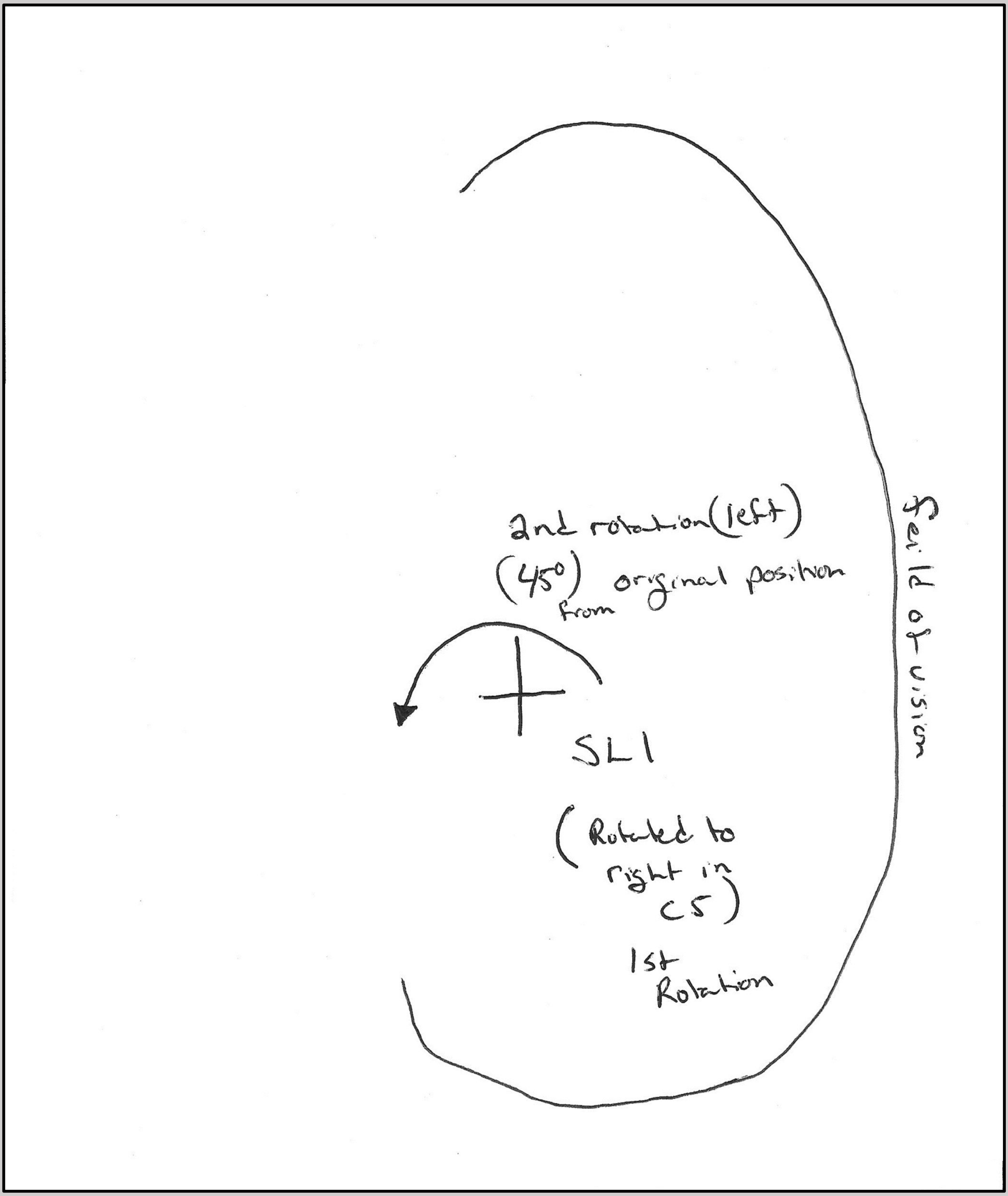

2nd rotation (left)
(45°) from original position
SL1
(Rotated to right in C5)
1st Rotation
feild of vision


- B7

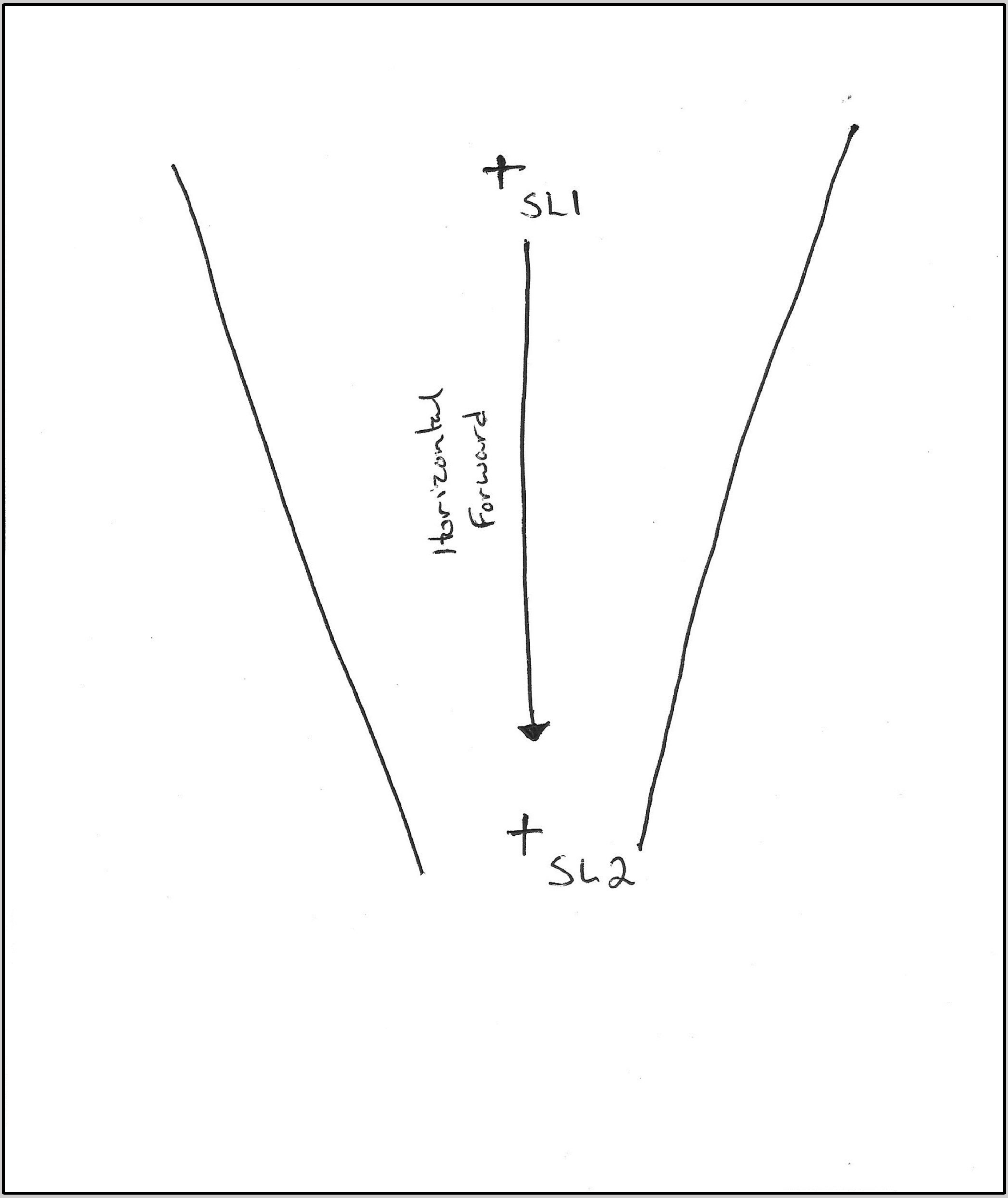


- A9

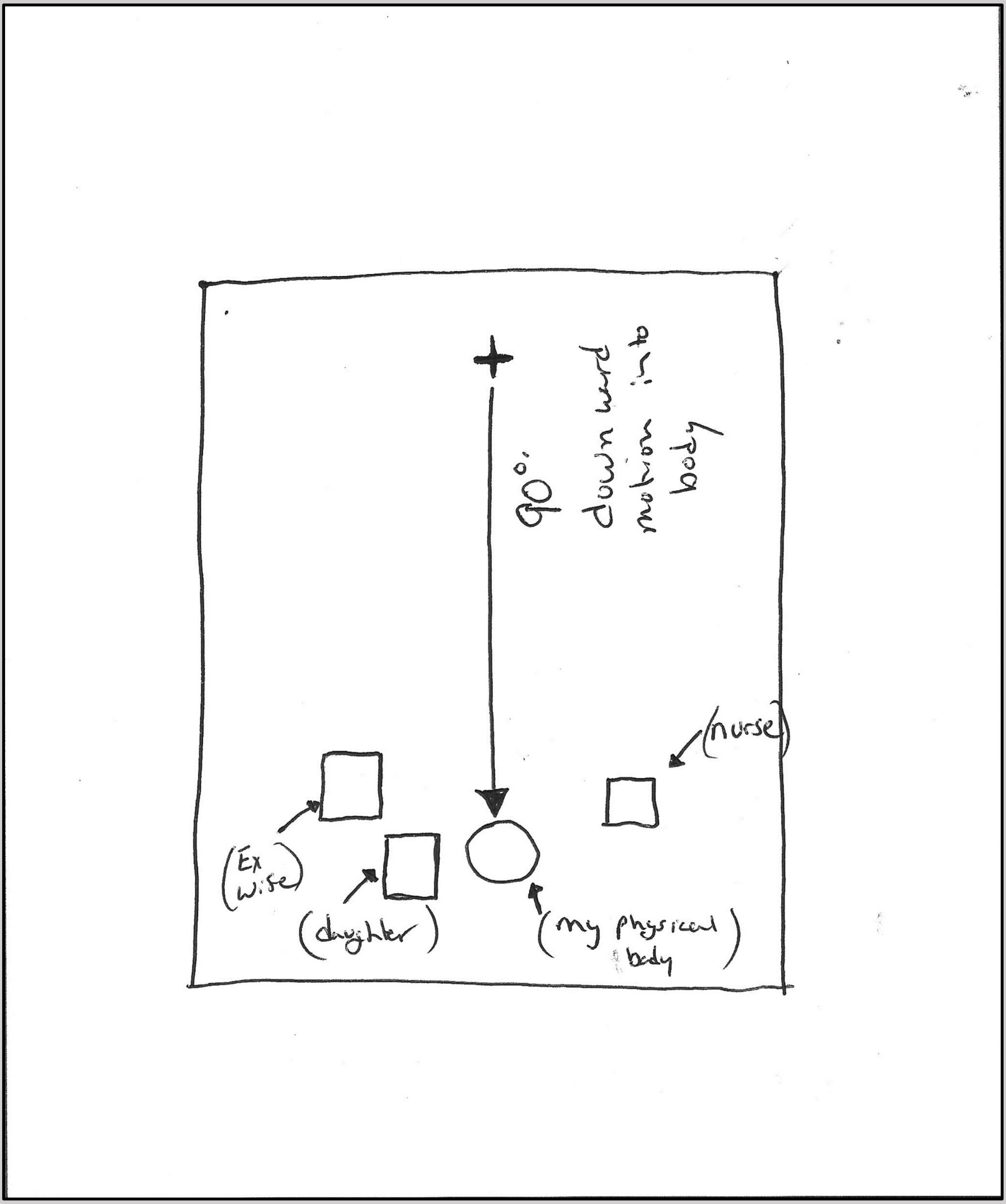


- OBE Associative

### *Subject 11*

Sequence: part/space

2 OBE + 8 NDE

- OBE Dissociative
- A5 (But in his experience summary according to the shape he drew it looks like A8 and not A5)
- C2
- C5
- B6
- C5
- B6
- C5
- B8
- OBE Associative
- OBE/NDE Sequence summary

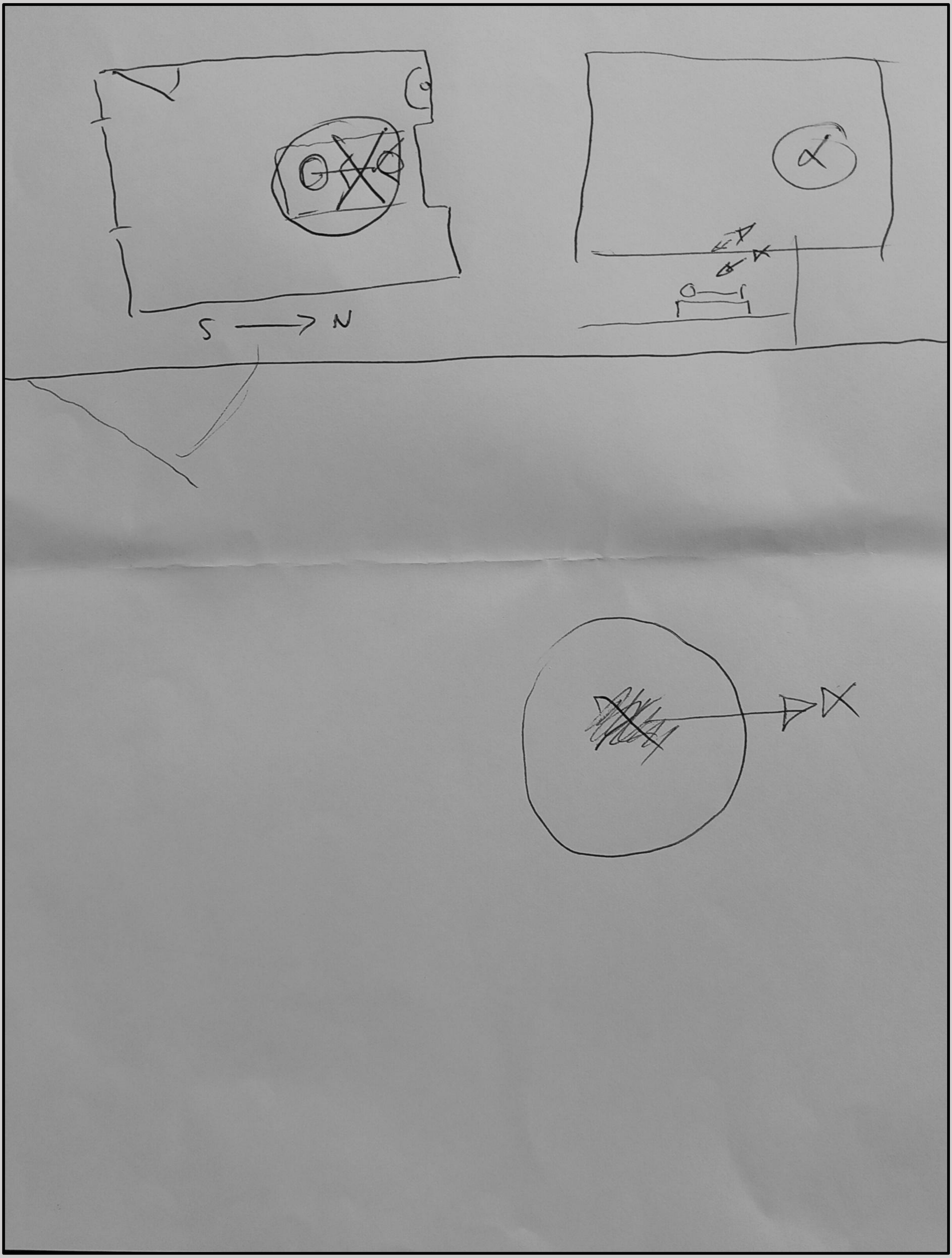


- OBE Dissociative

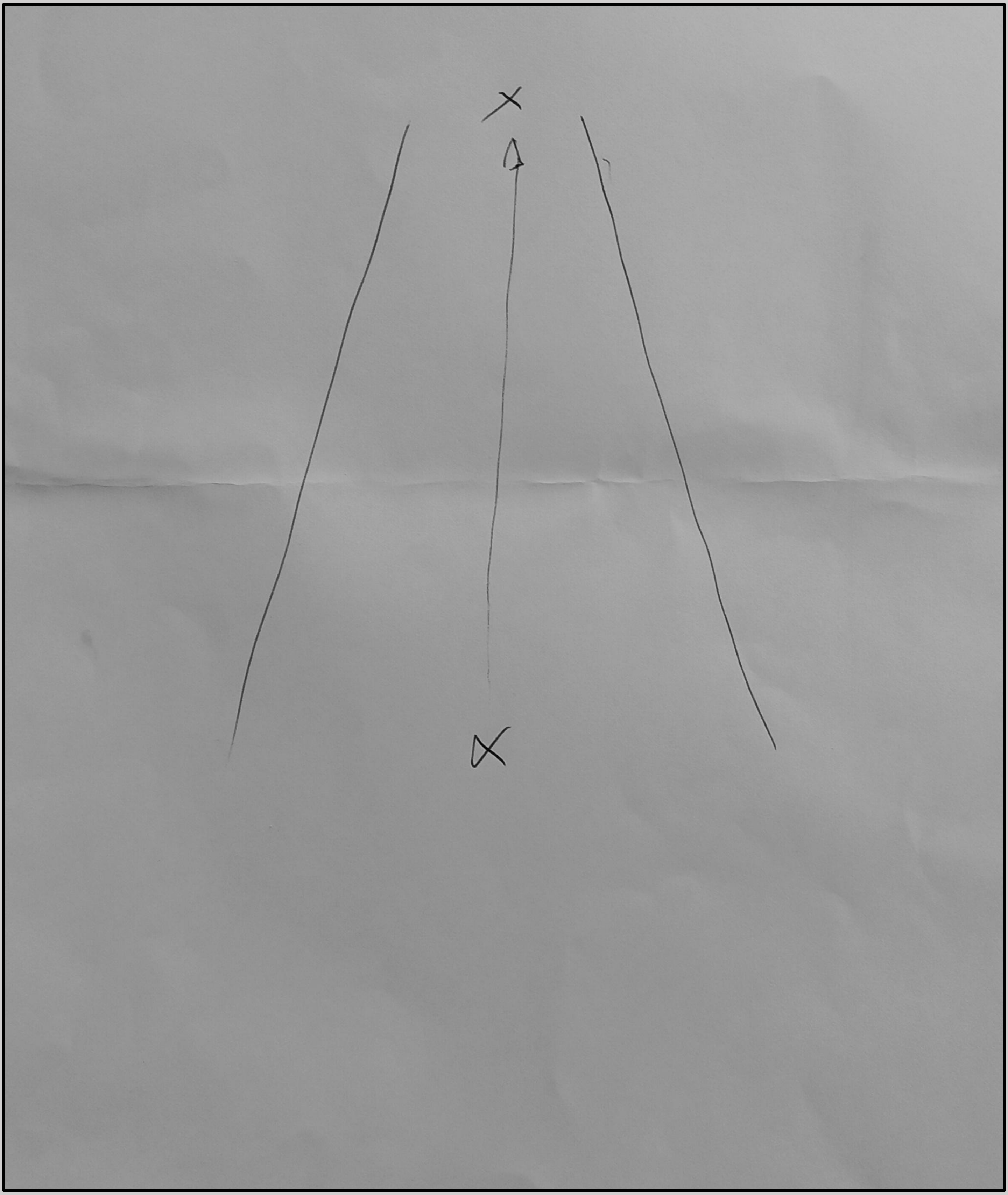

- A5

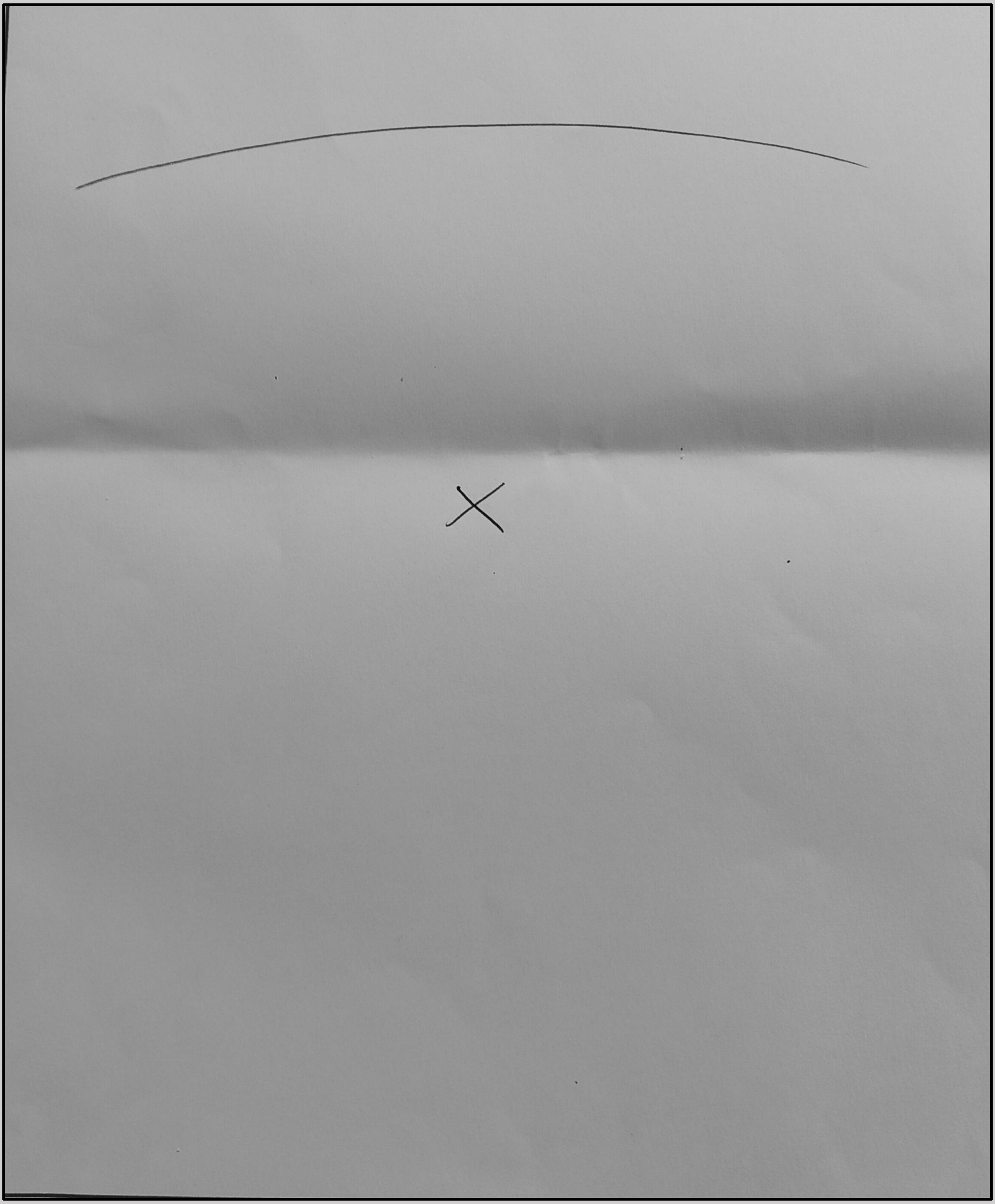

- C2

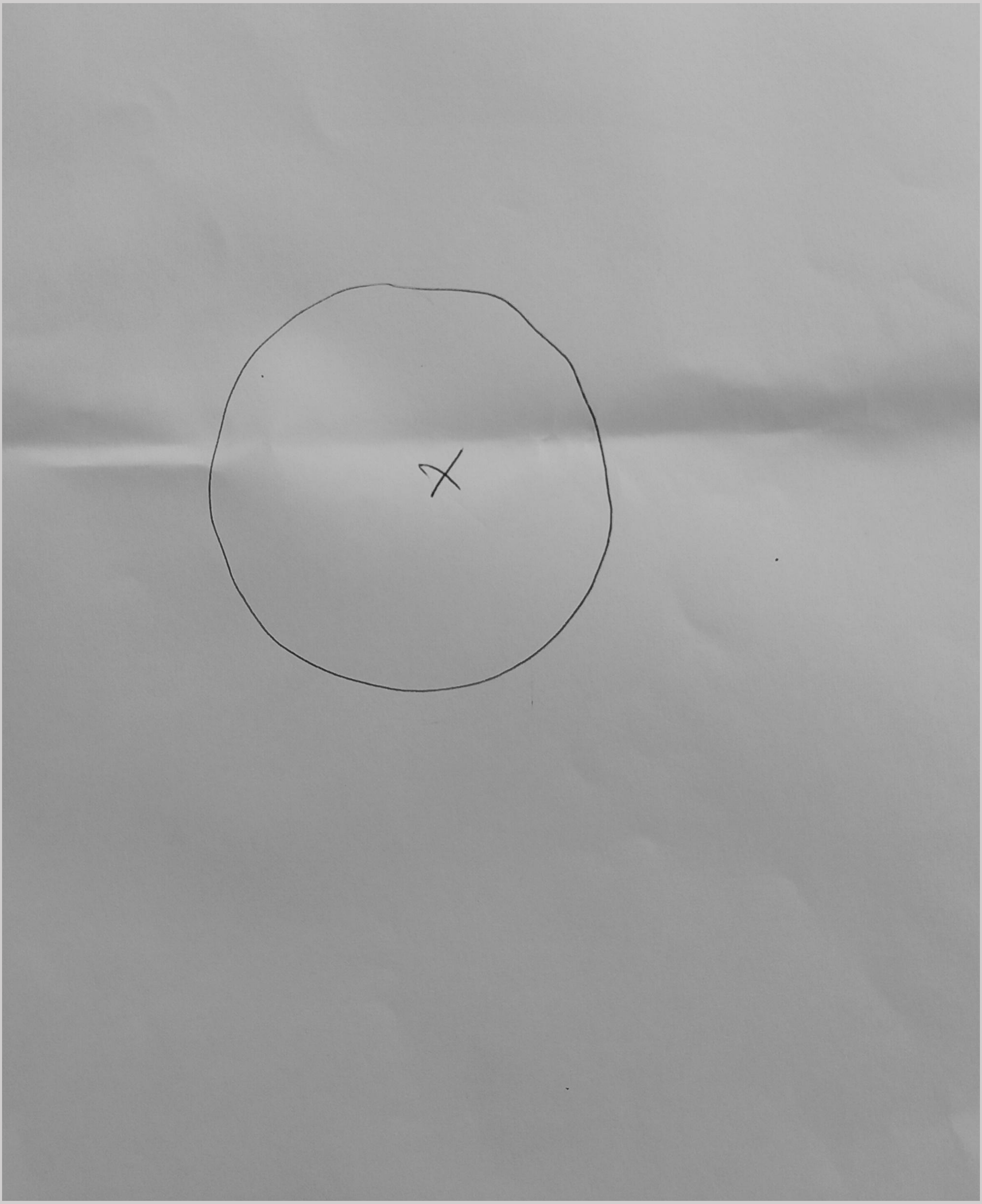

- C5

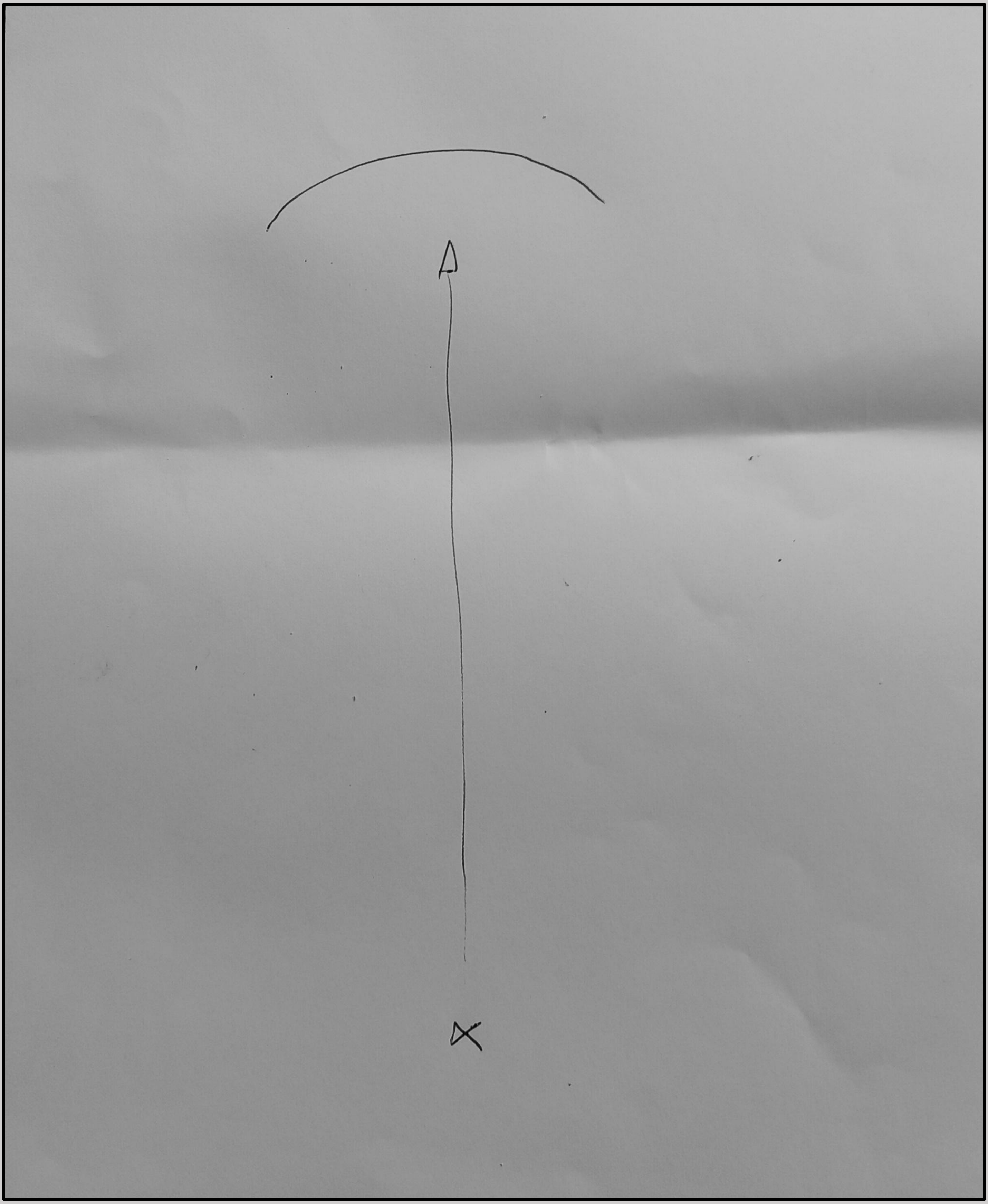

- B6

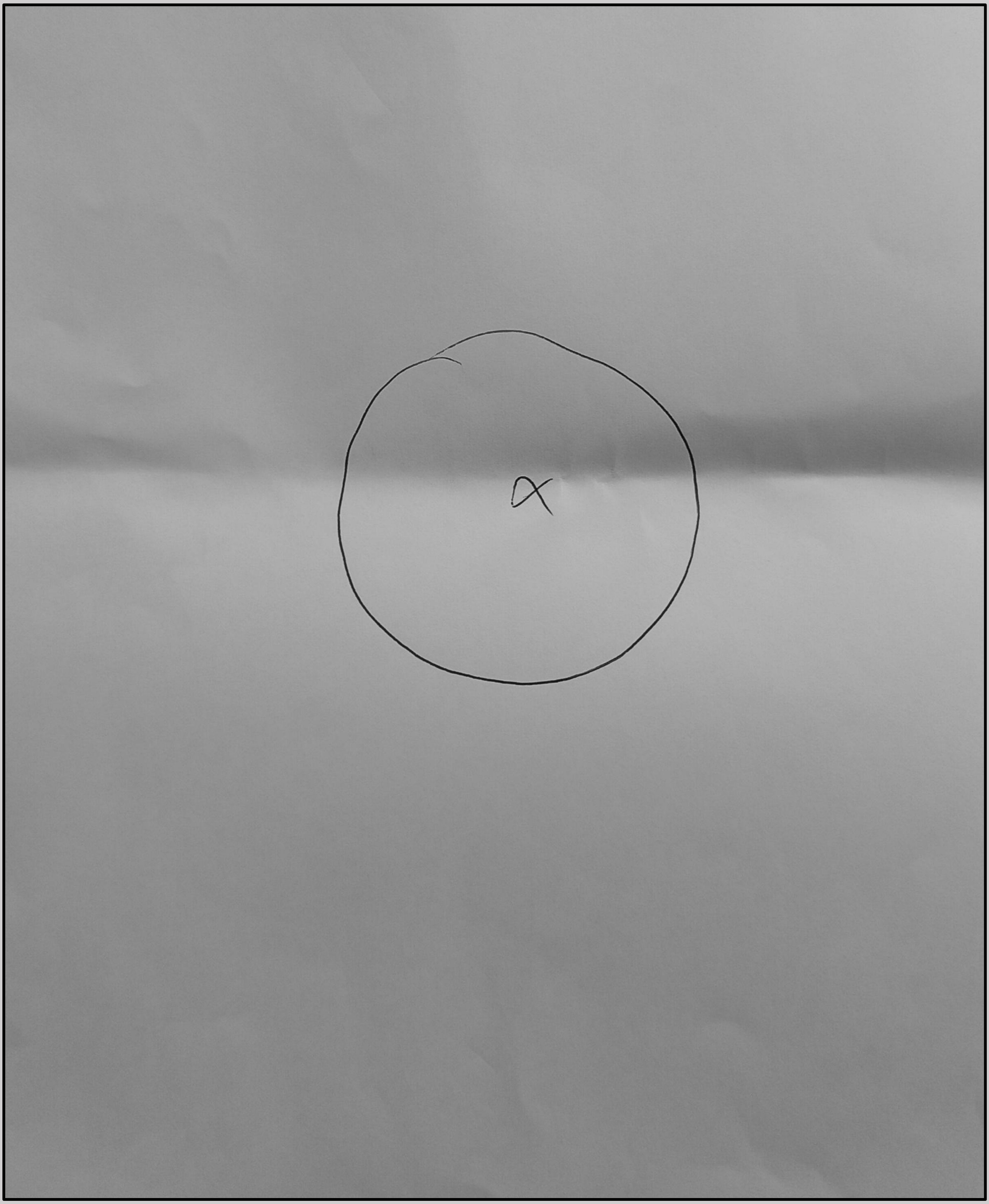

- C5

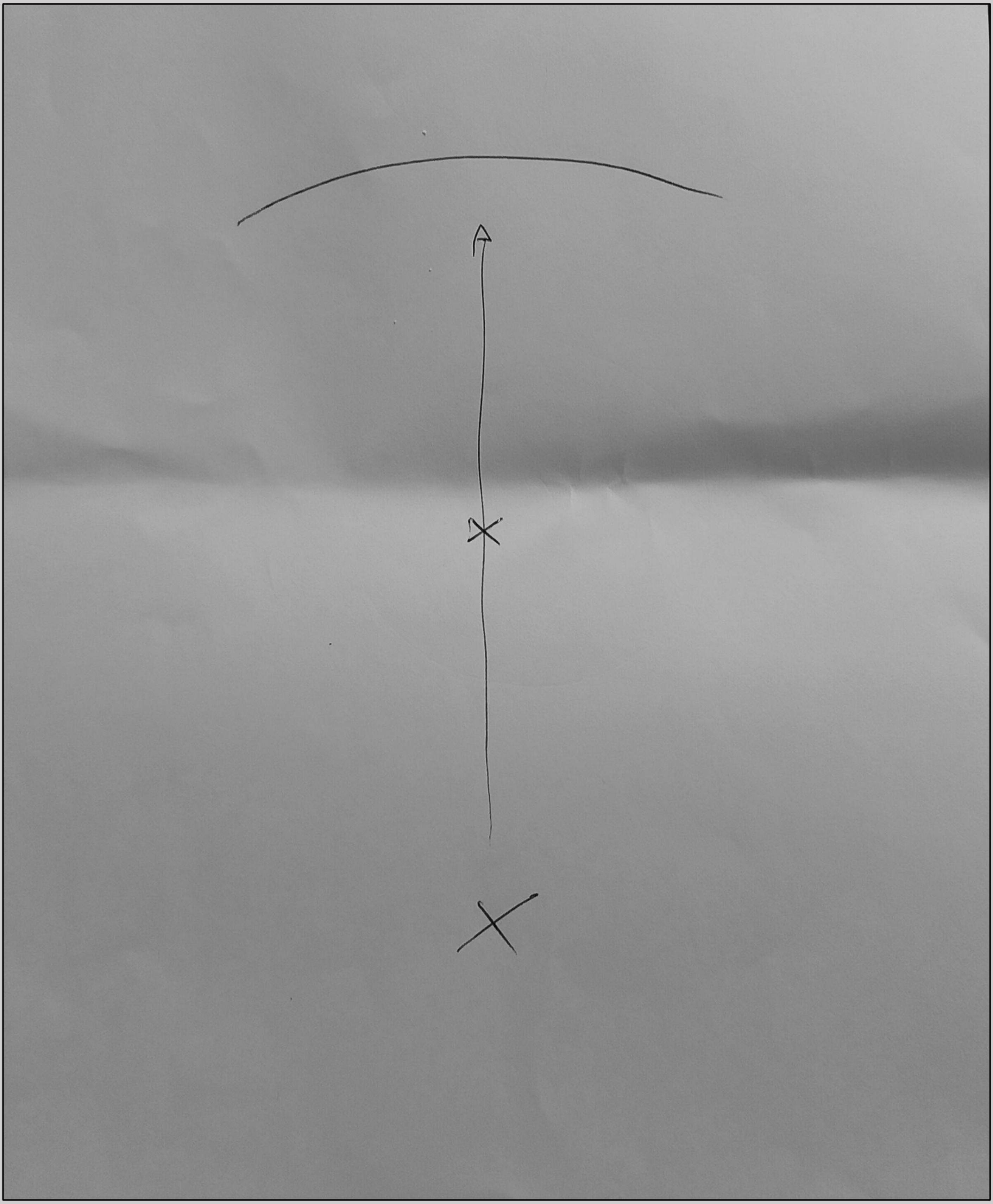

- B6

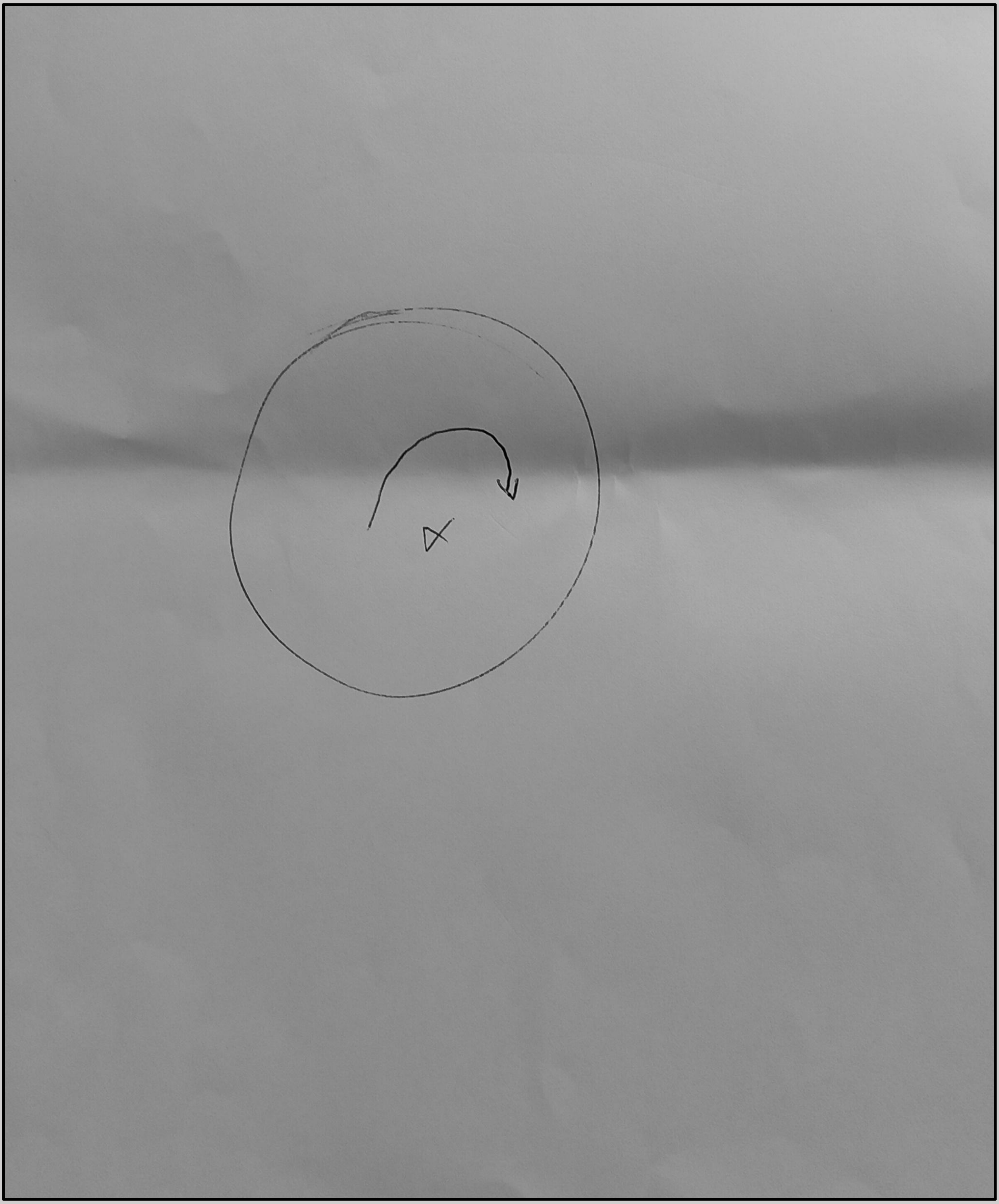



- C5

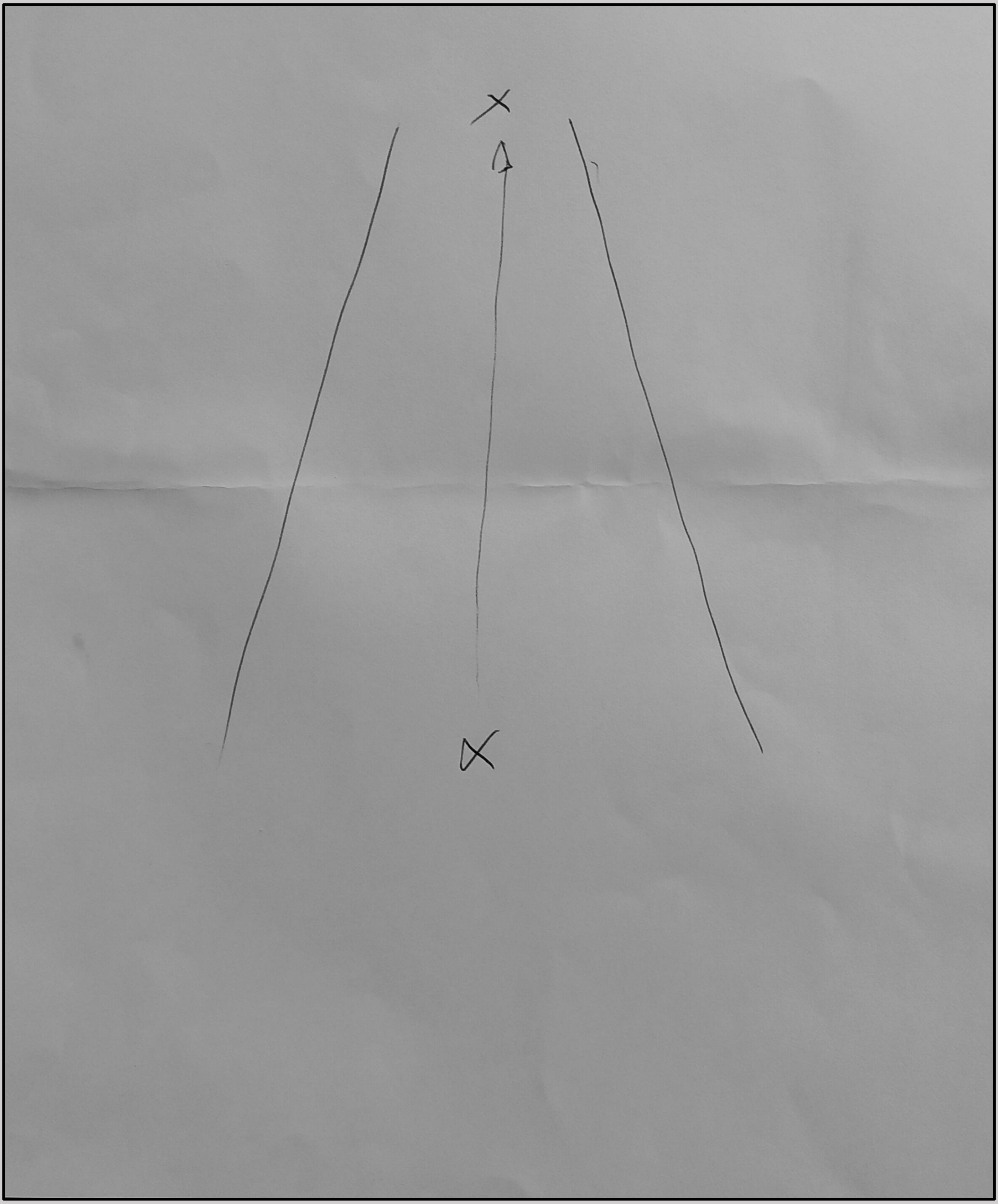

- B8

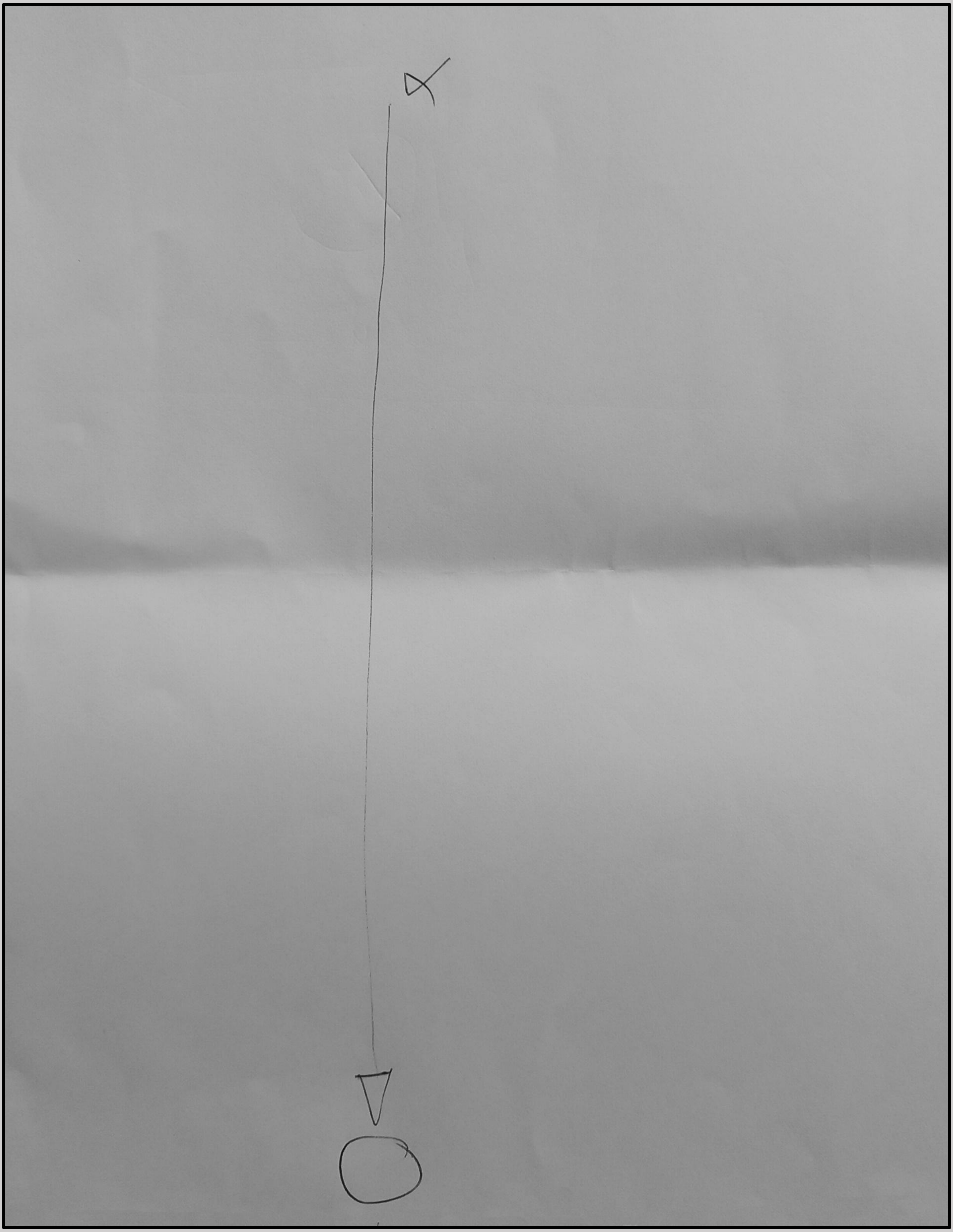

- OBE Associative

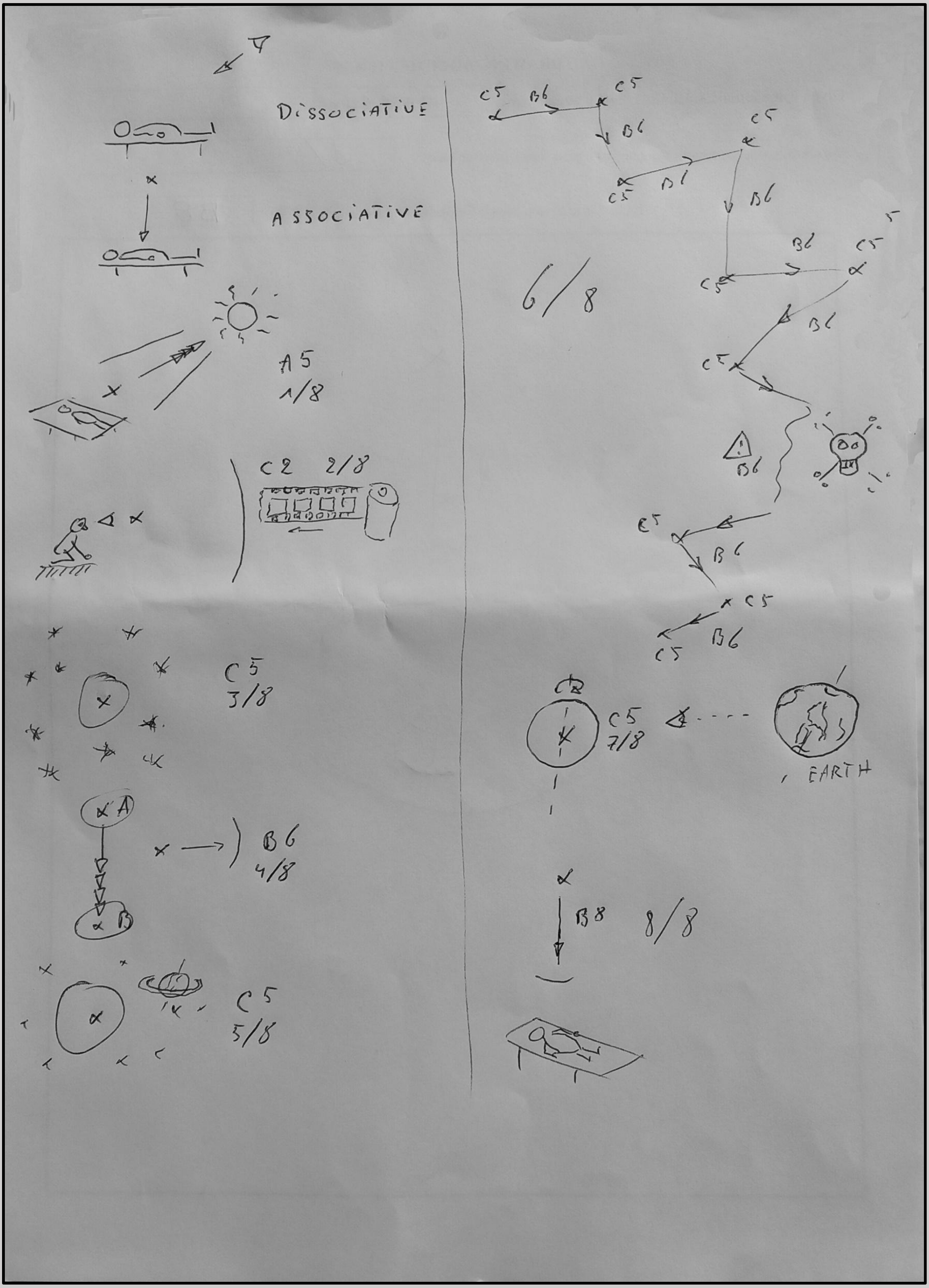


- OBE/NDE Sequence summary

### *Subject 12*

Sequence: part/space

1 OBE + 3 NDE

- A5
- B9
- C2
- OBE Associative

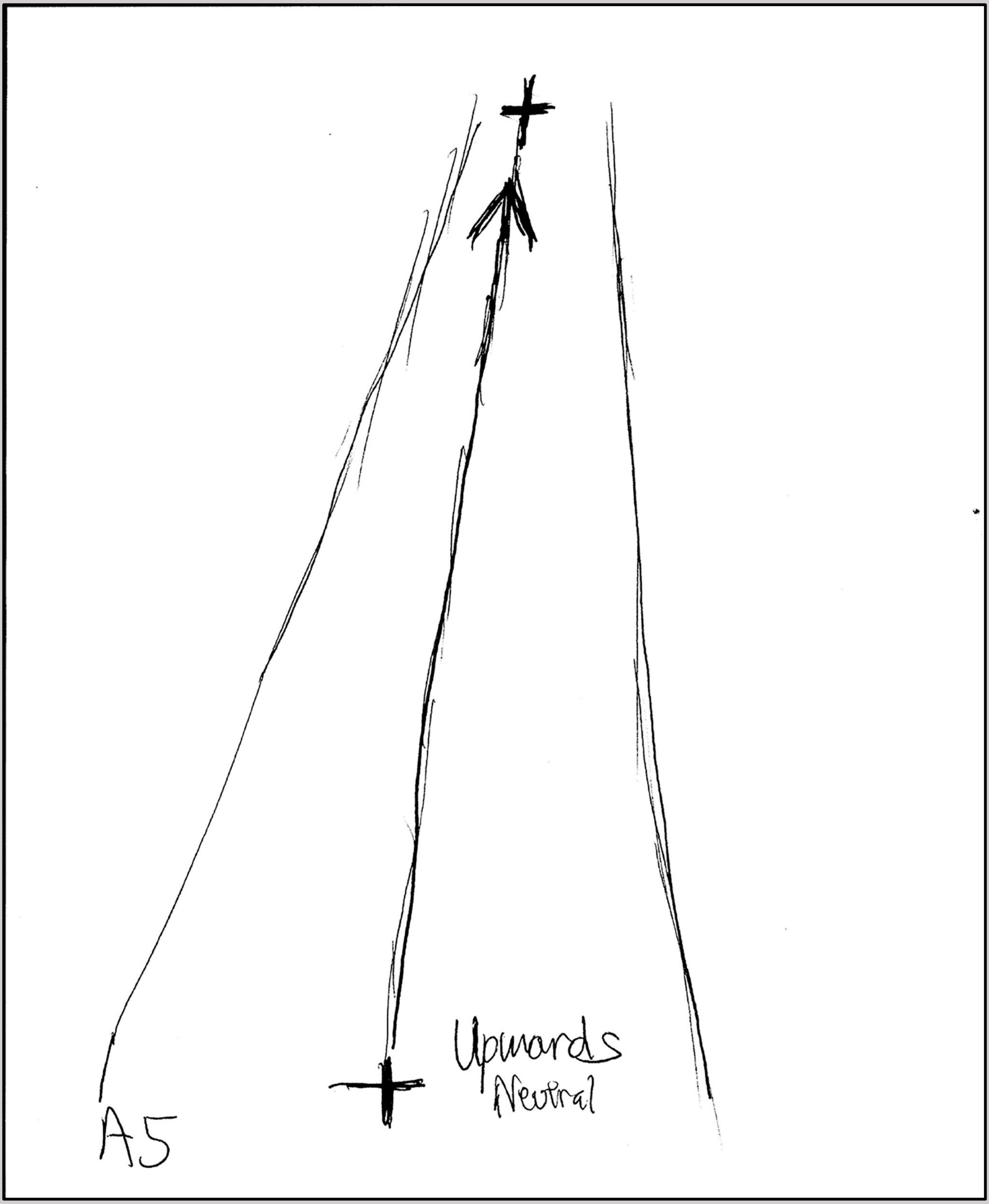


- A5

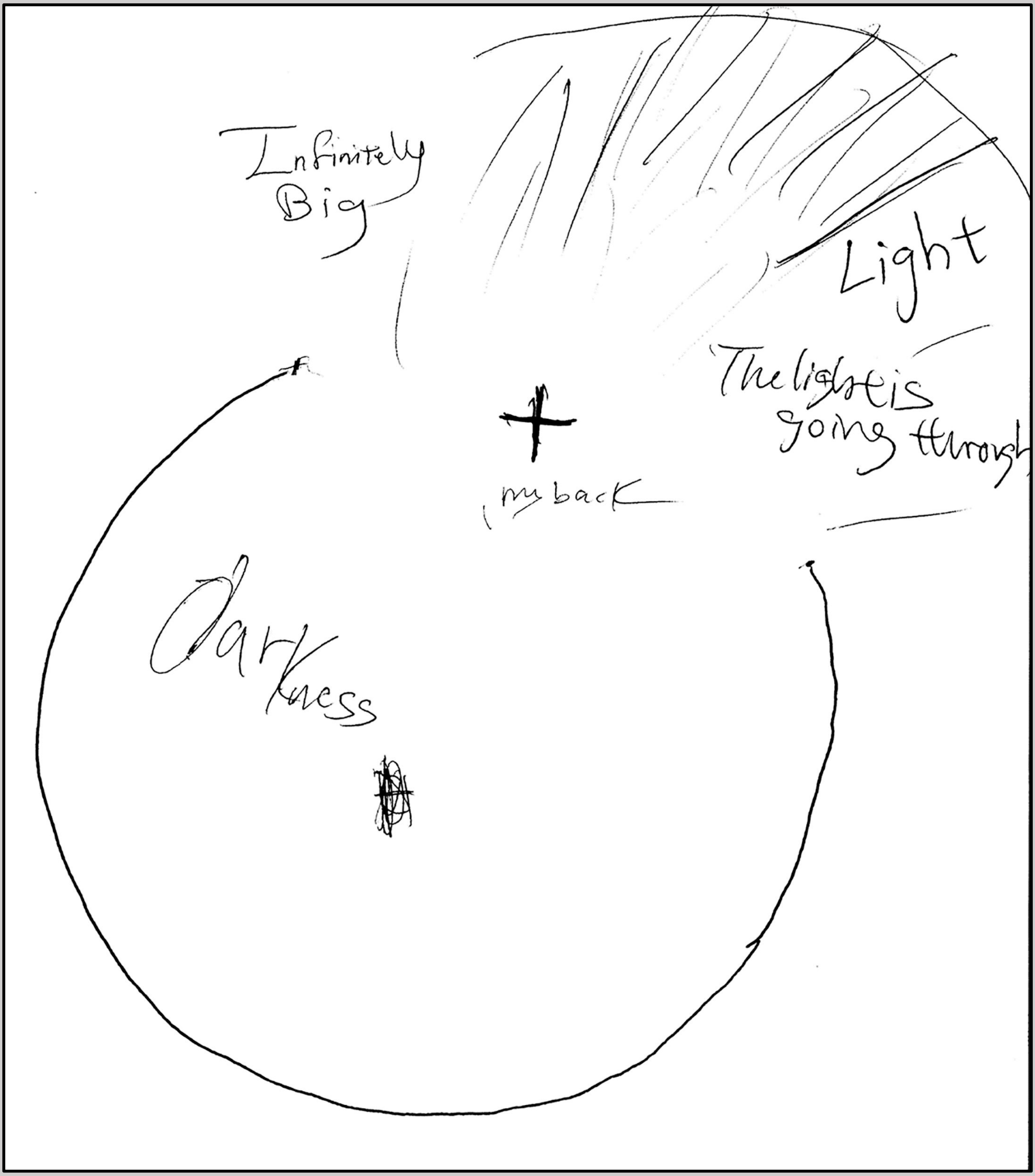

Infinitely Big
Light
The light is going through
my back
darkness


- B9

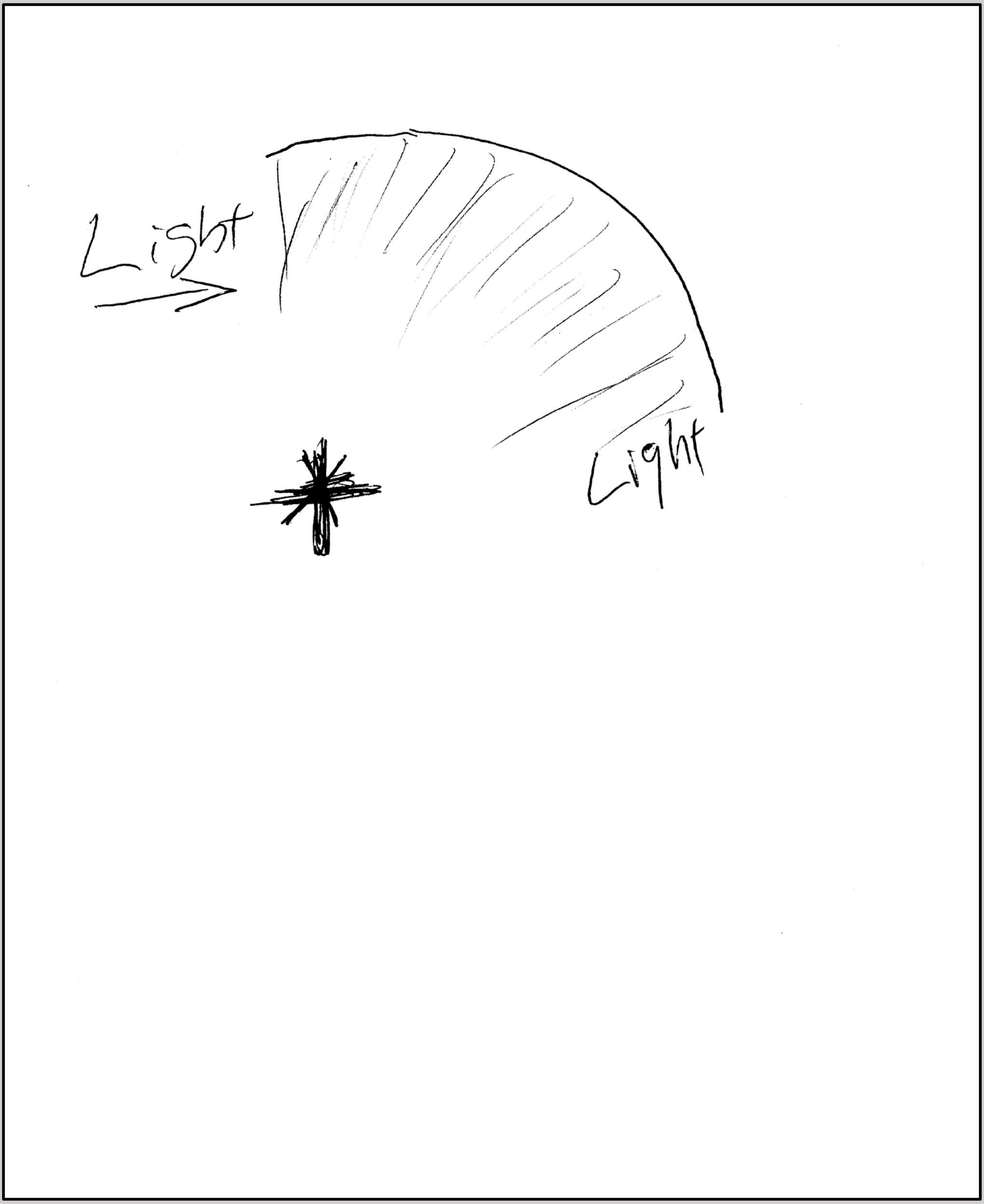


- C2

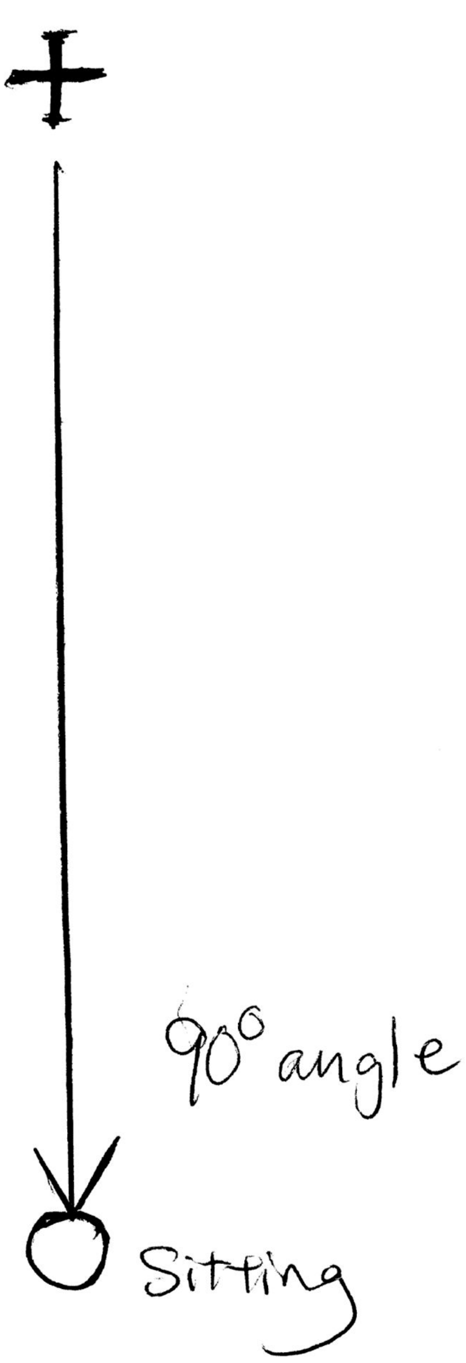


- OBE Associative

### *Subject 13*

Sequence: part/space

1 OBE + 2 NDE

- OBE Dissociative
  - A5
  - B6

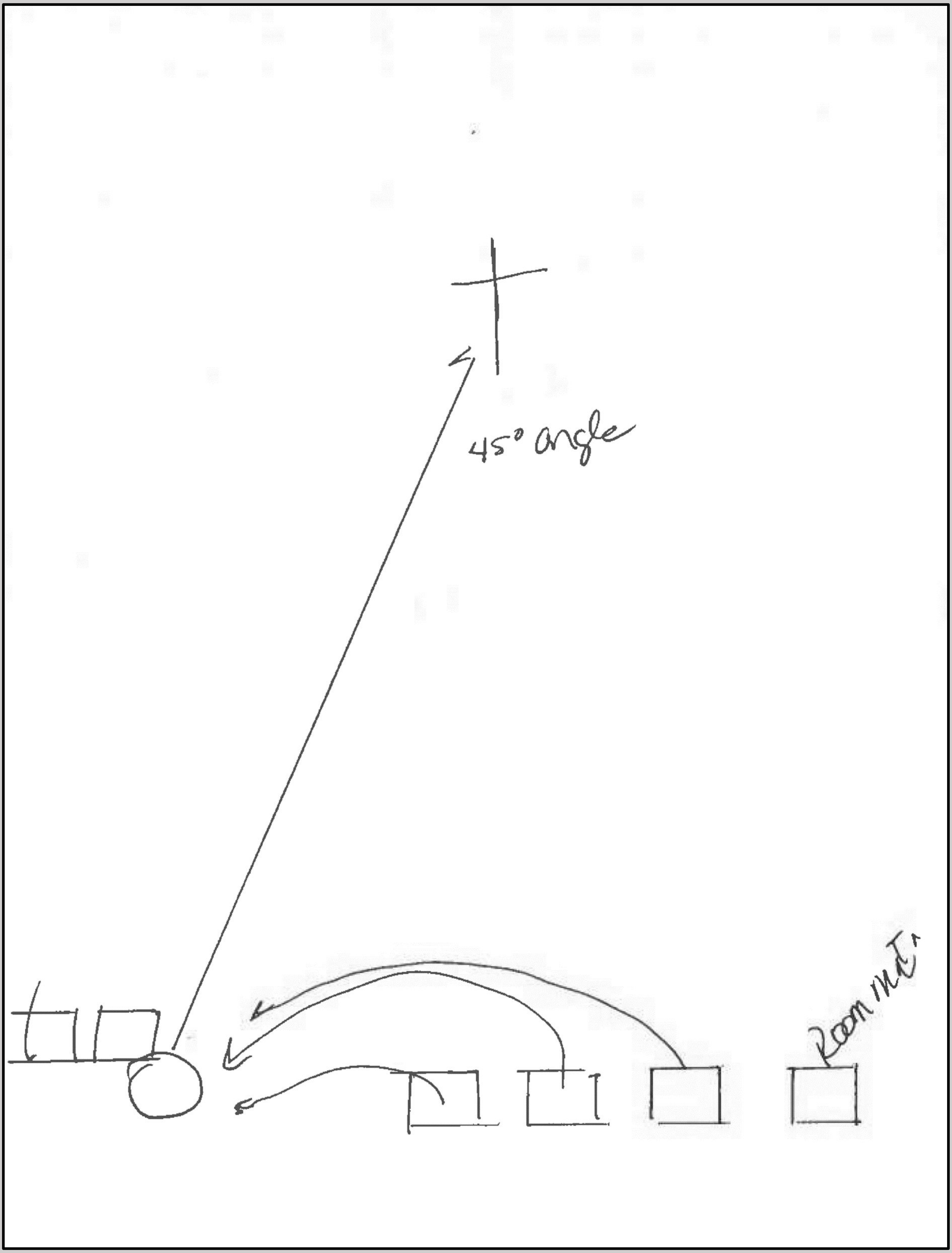


- OBE Dissociative

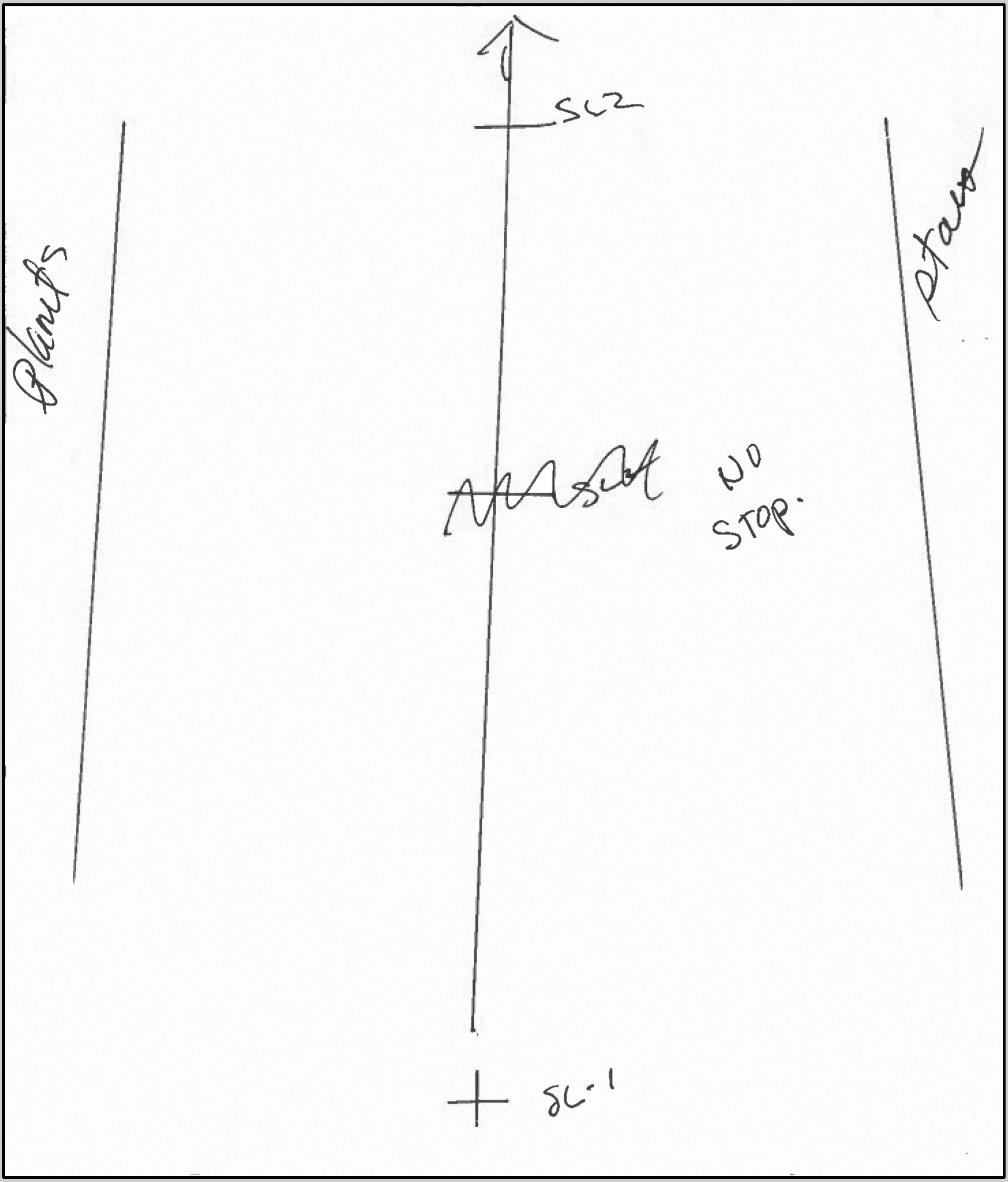


- A5

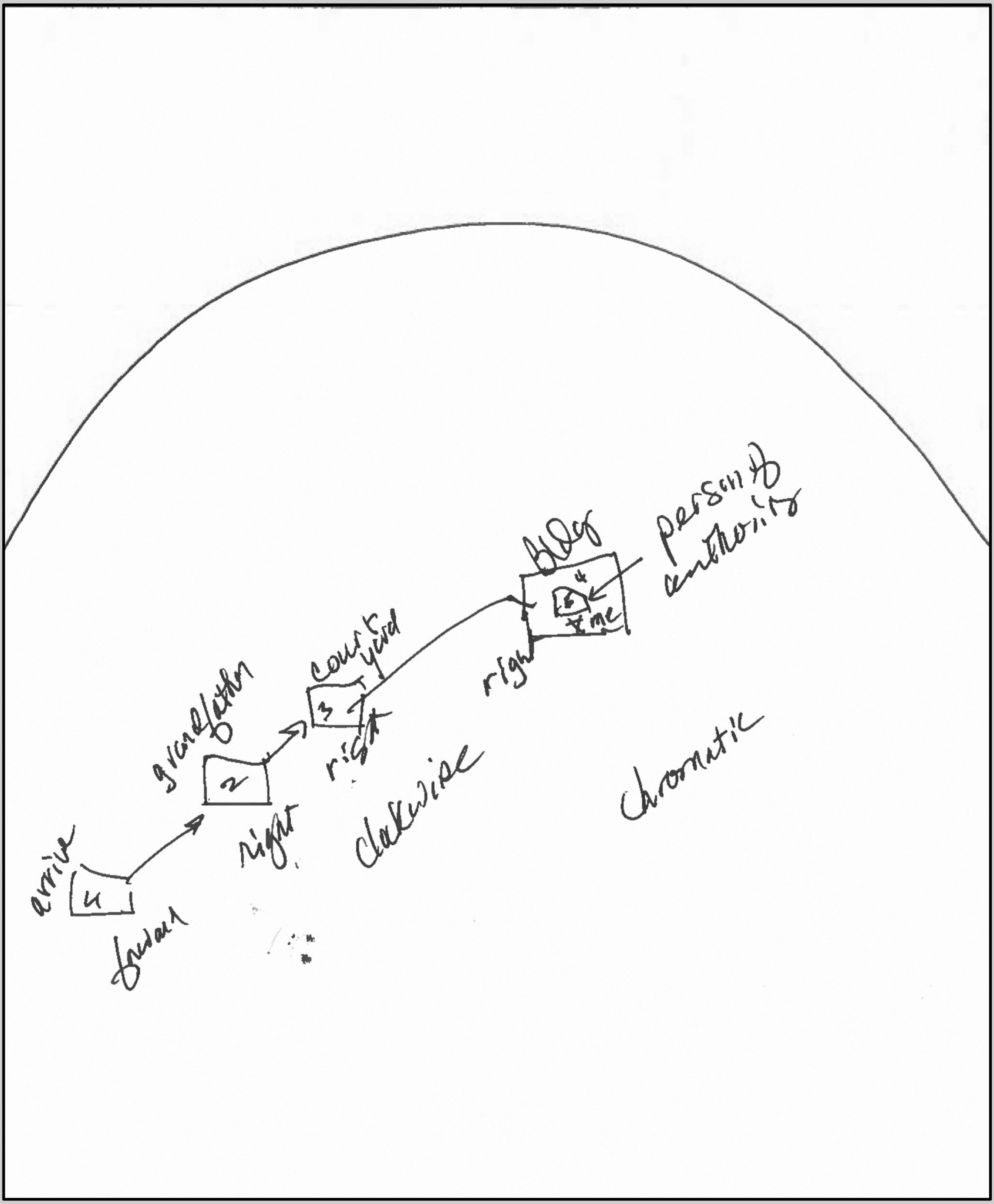

arrive
4
forward
grandfather
2
right
court yard
3
right
clockwise
bldg
4
5
x me
right
person of authority
chromatic


- B6

*Subject 14*

Sequence: part/space

2 OBE + 2 NDE

- OBE Dissociative
- A5
- C5
- OBE Associative

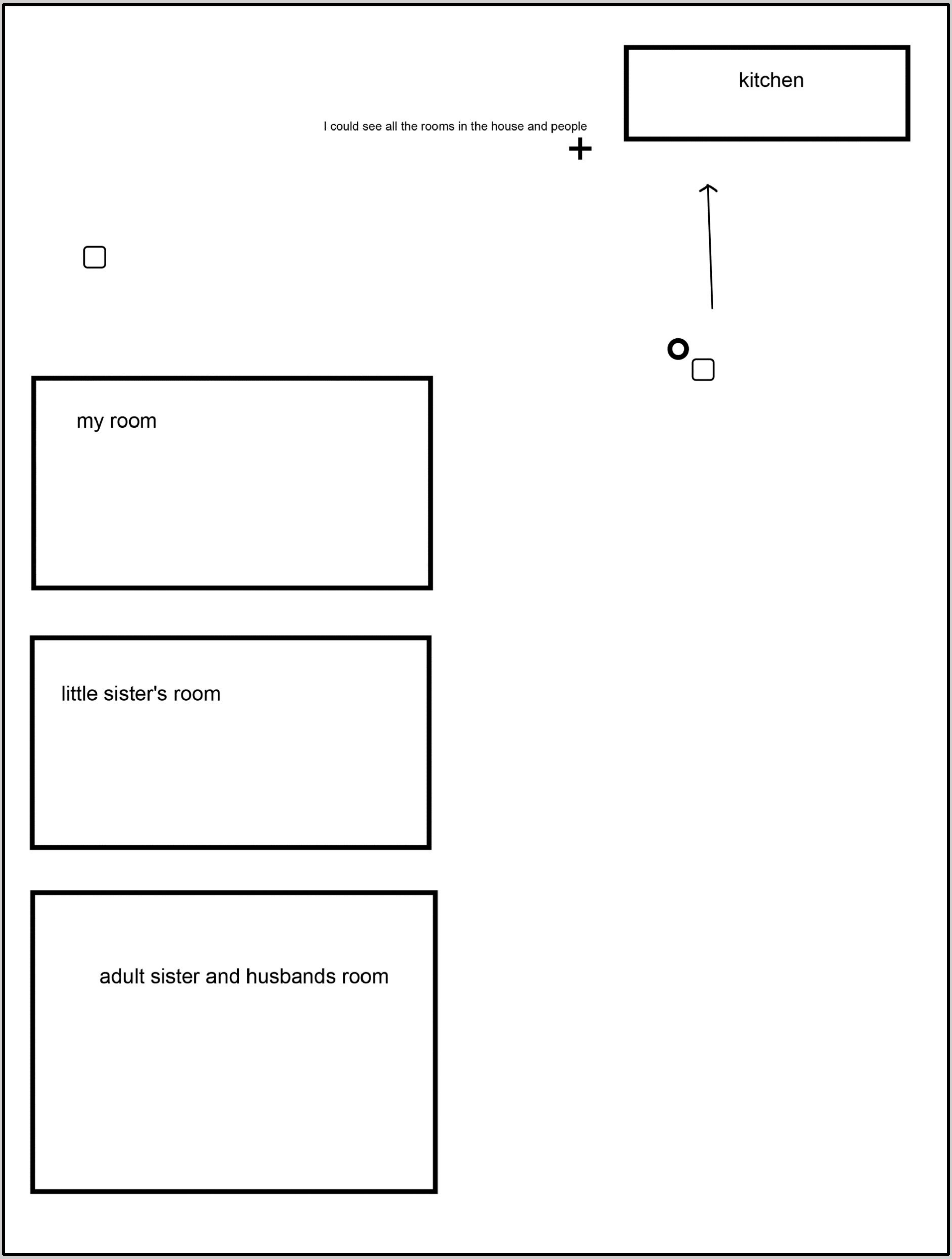


- OBE Dissociative

Horizontal Plane

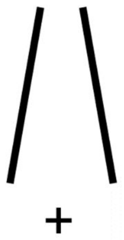

- A5

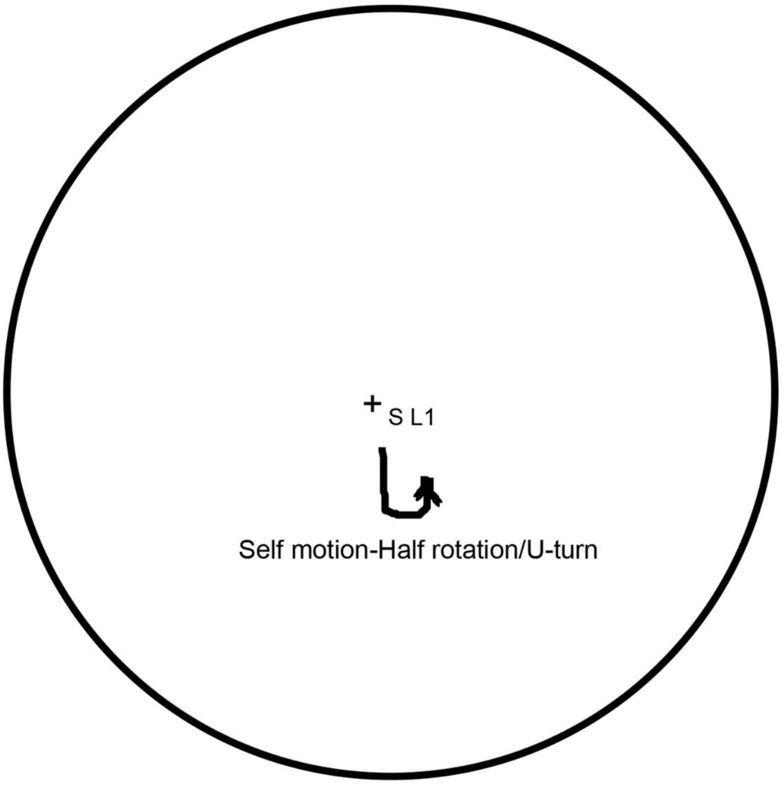


Within this sphere there were more that were vibrating and each got brighter and brighter towards me.
I could feel them, like ripples.

- C5

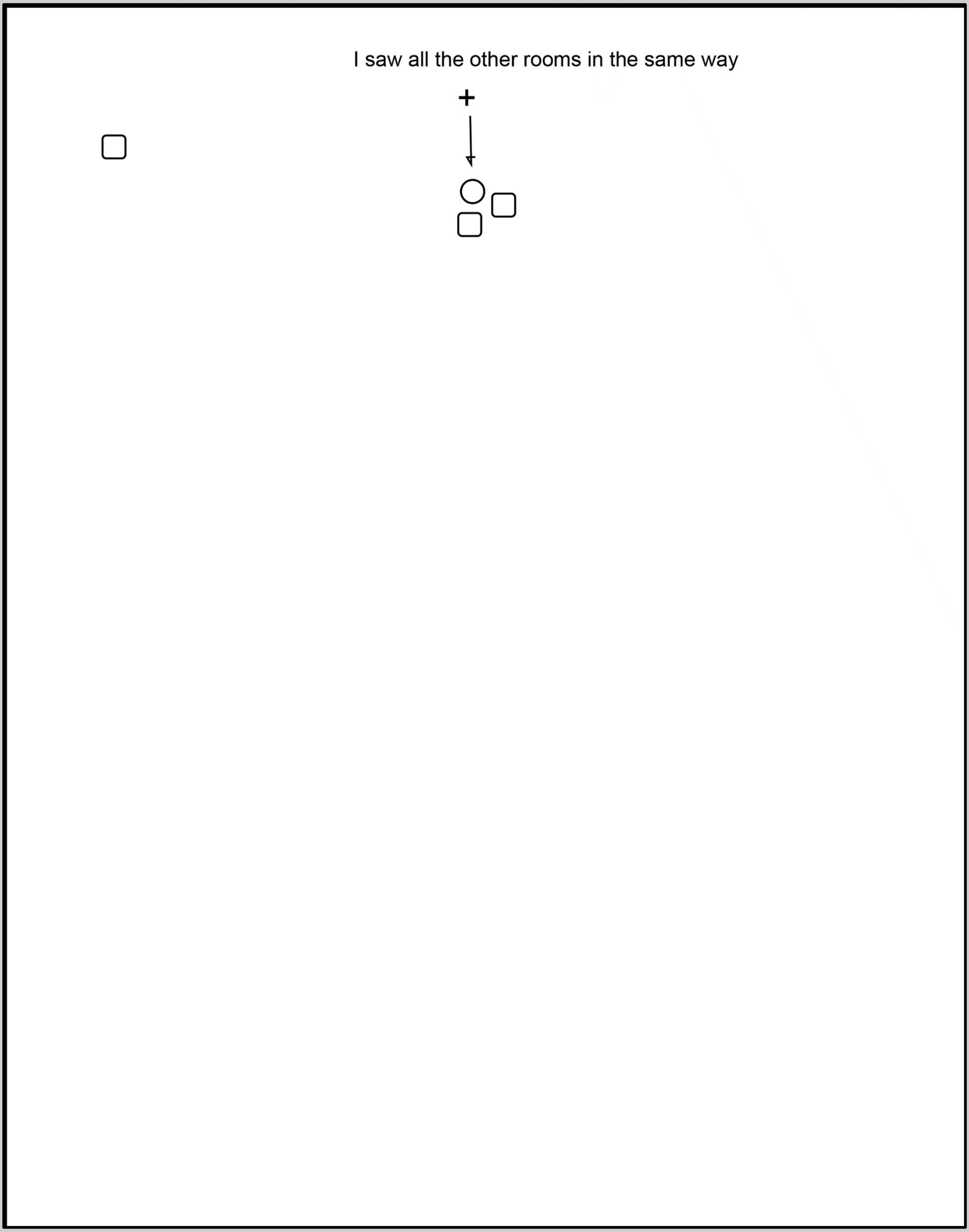


- OBE Associative

### *Subject 15*

Sequence: part/space

1 OBE + 2 NDE

- A5
- B6
- OBE Associative

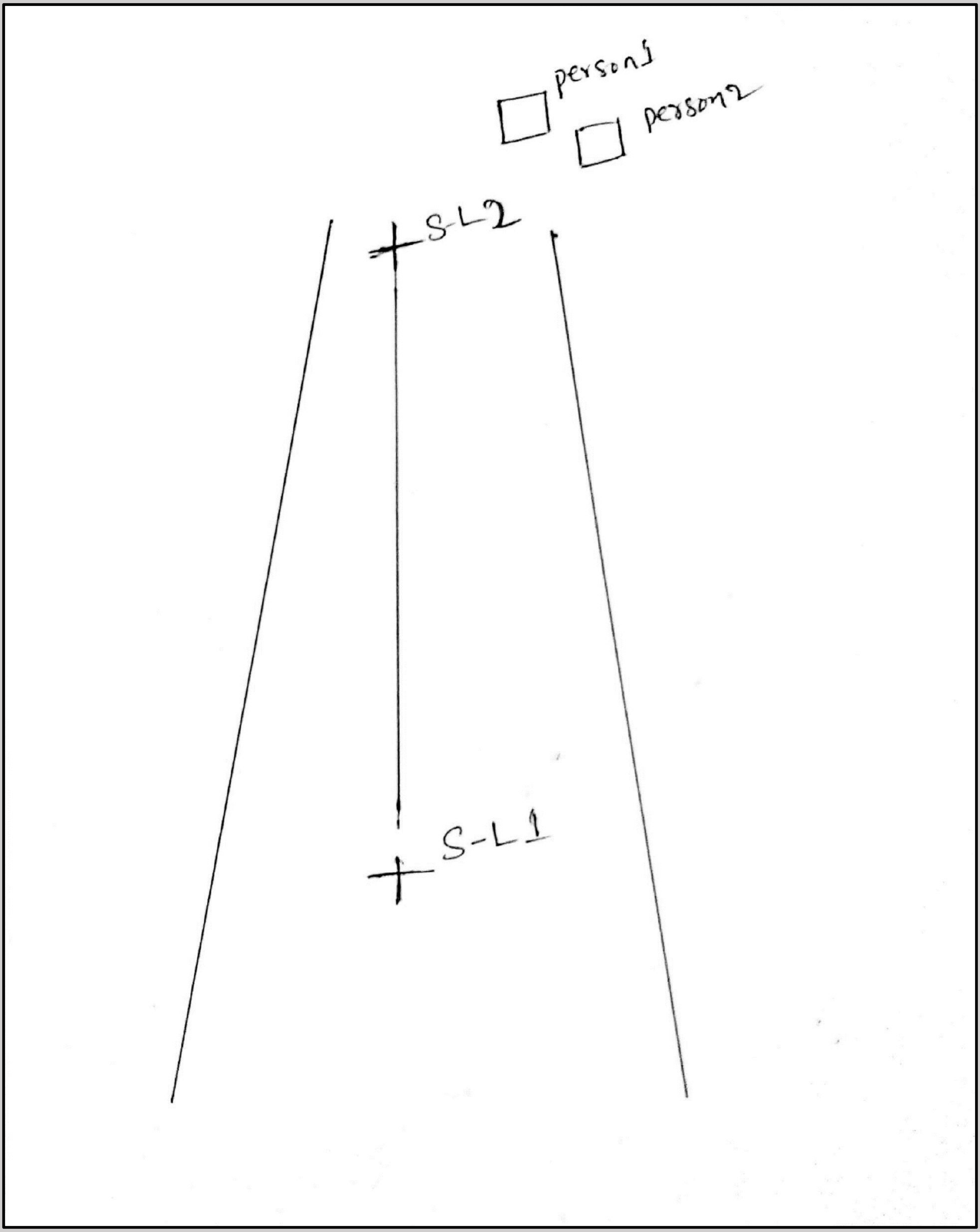



- A5

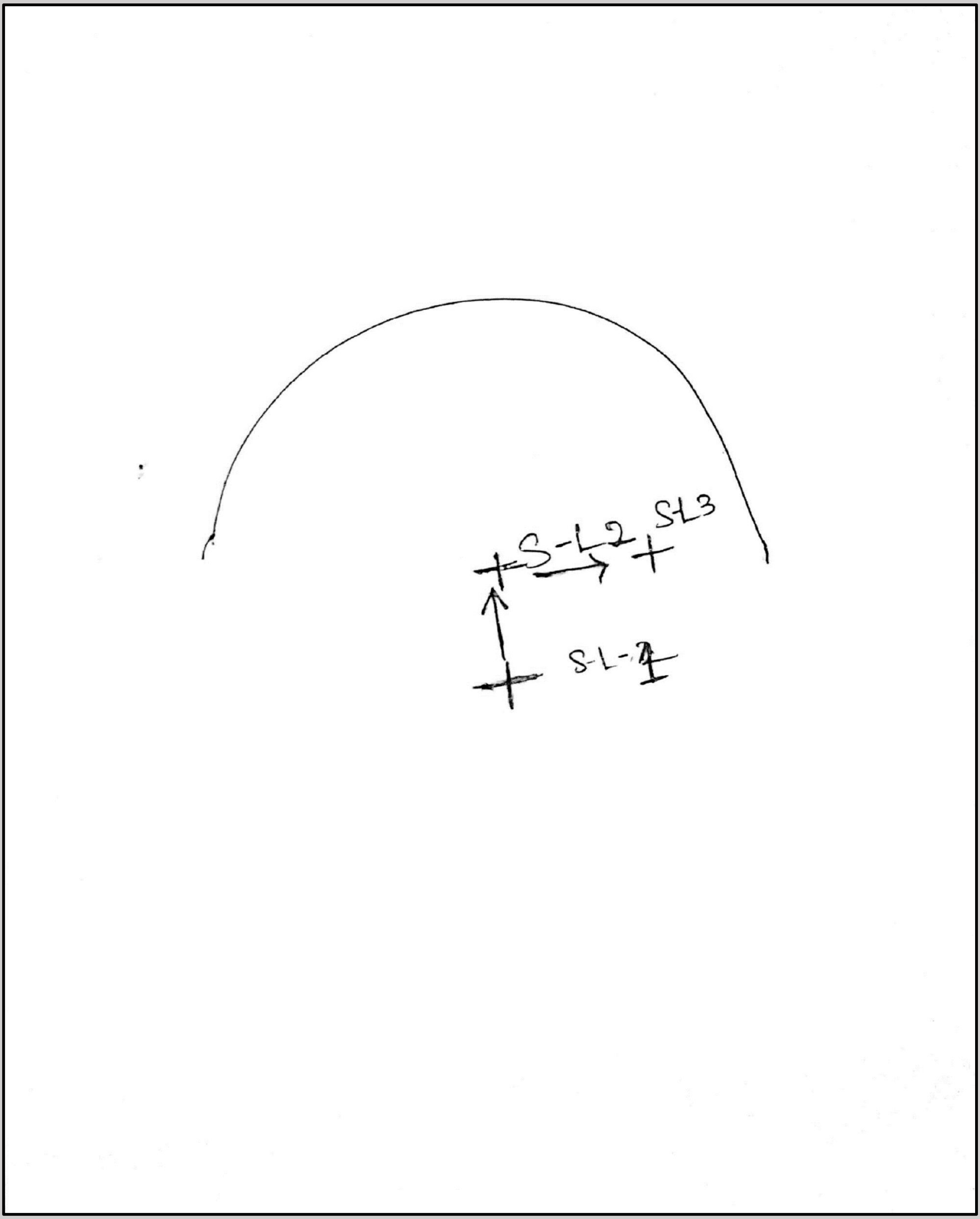


- B6

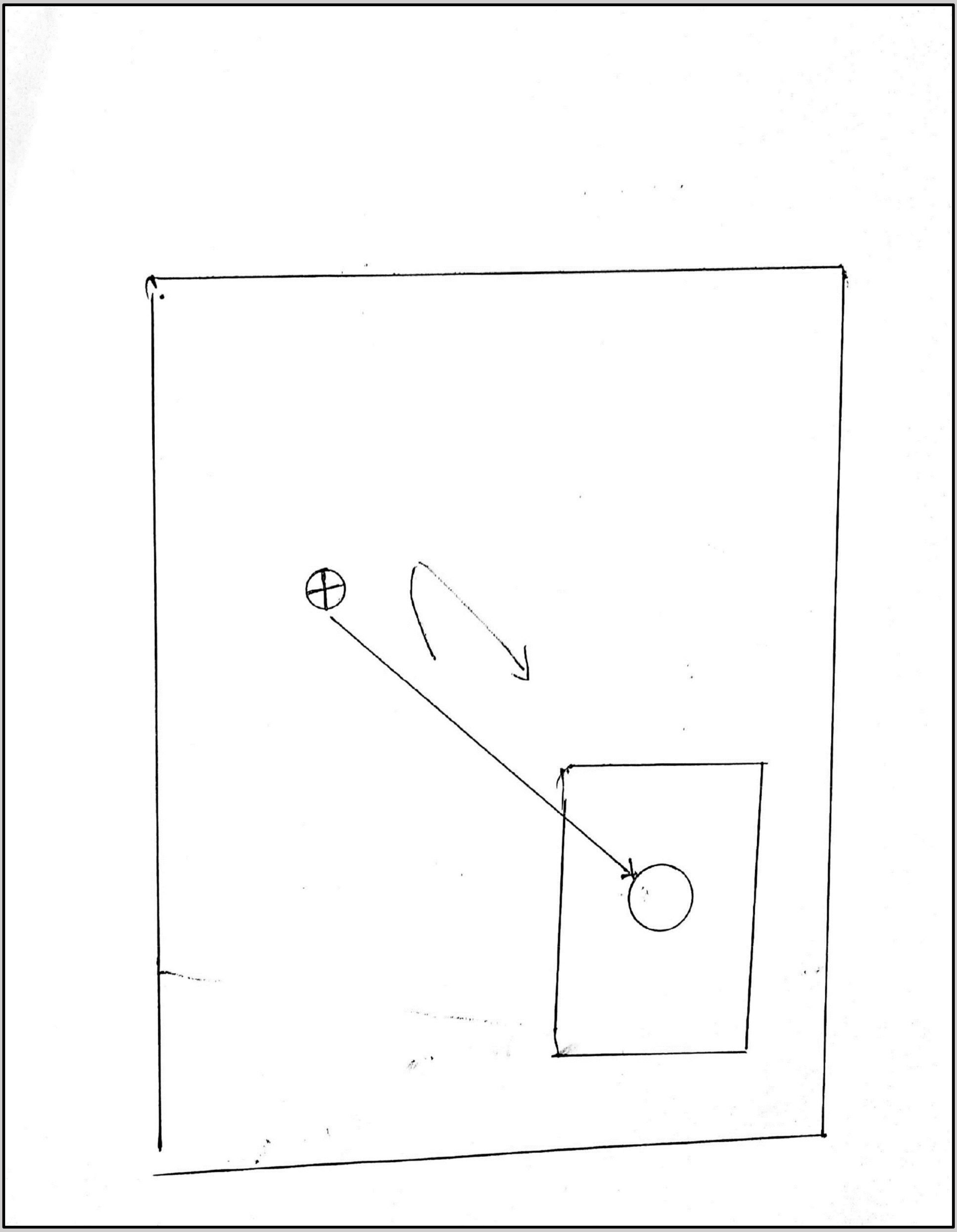

- OBE Associative

### *Subject 16*

Sequence: part/space

1 NDE

- A5, A6, A7, A8, A9, A10, A11, A12

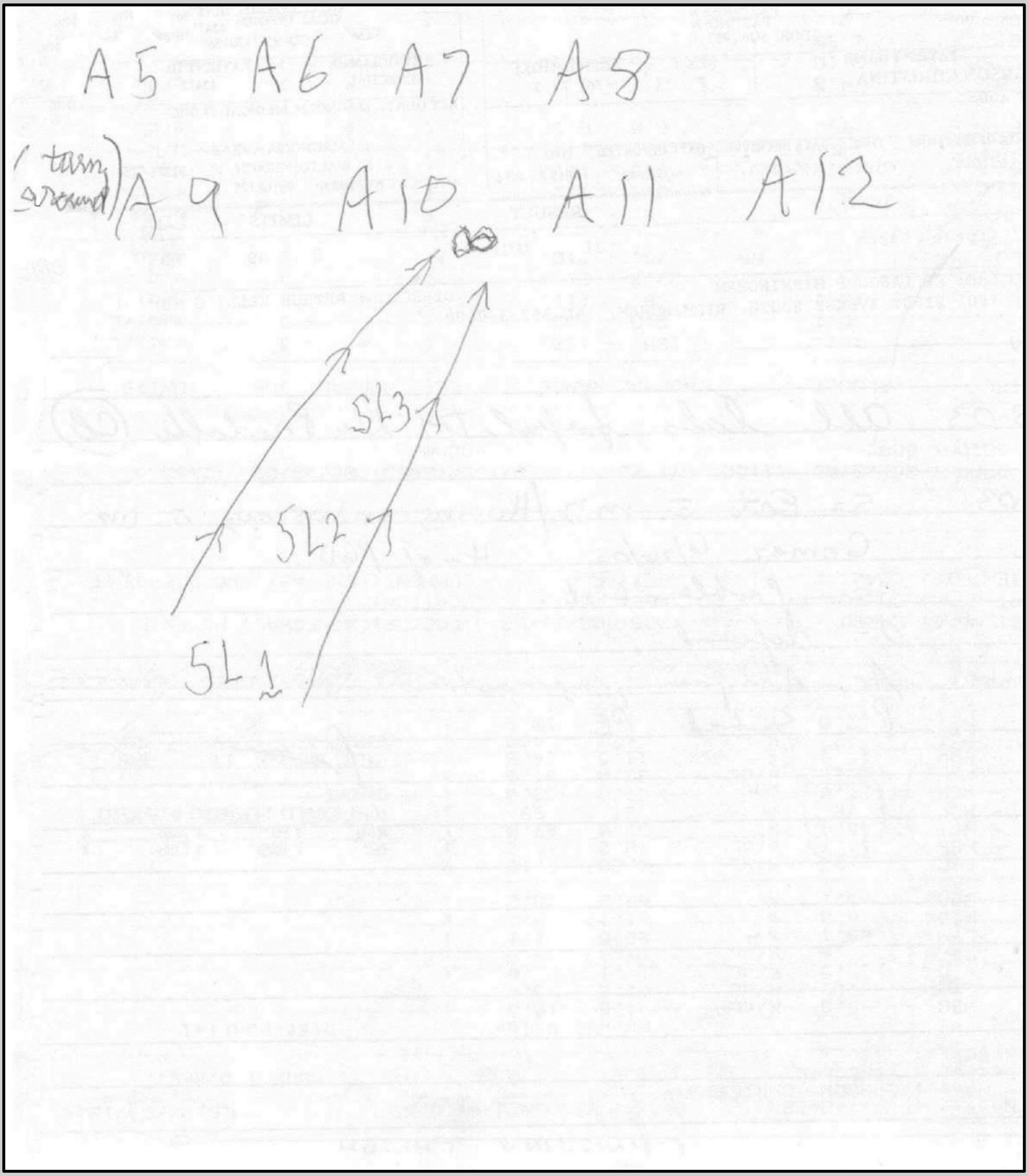


- A5-A 12

*Subject 17*

Sequence: part/space

1 OBE + 3 NDE

- OBE Dissociative
- A7
- B10
- C5

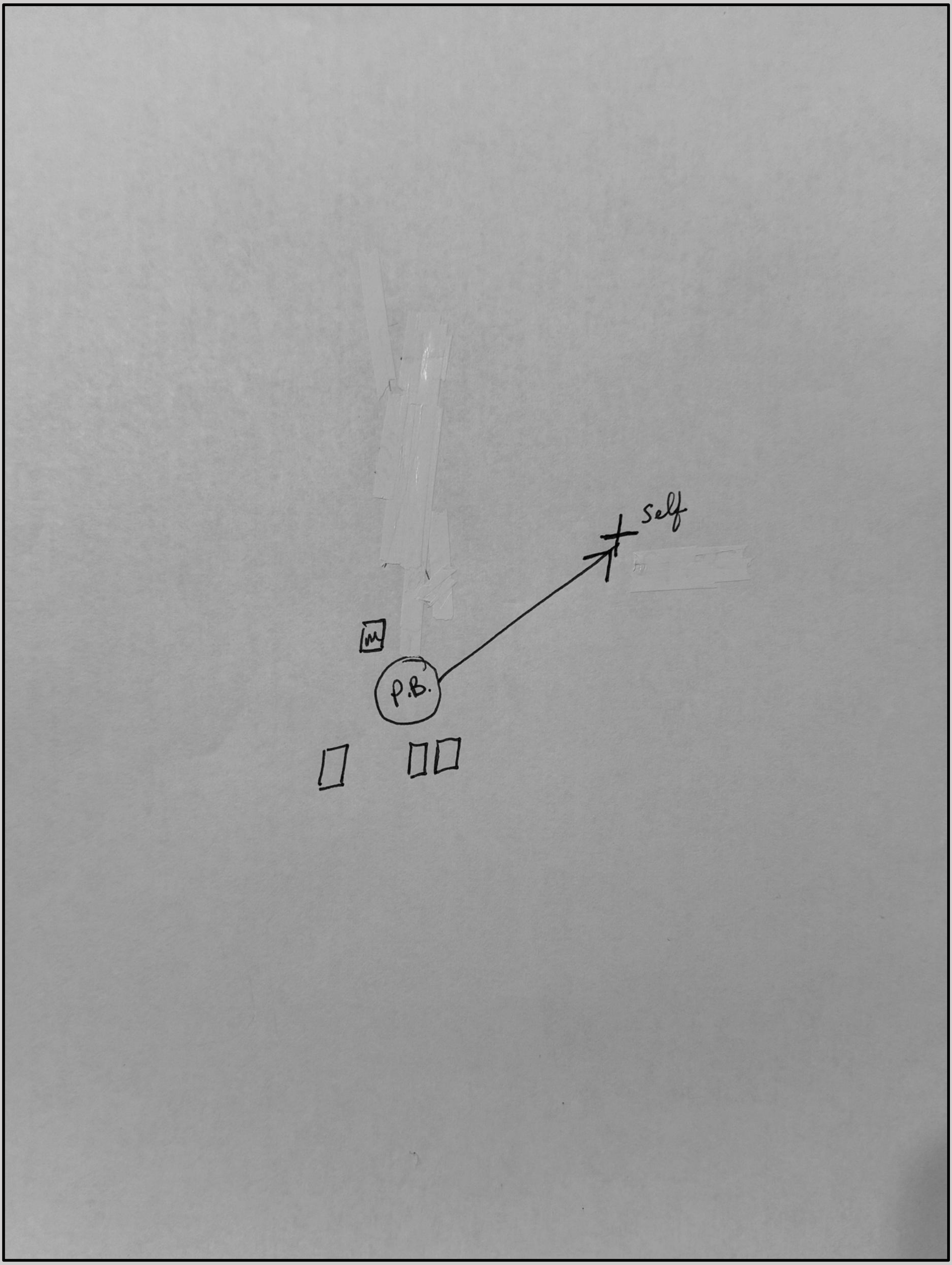


- OBE Dissociative

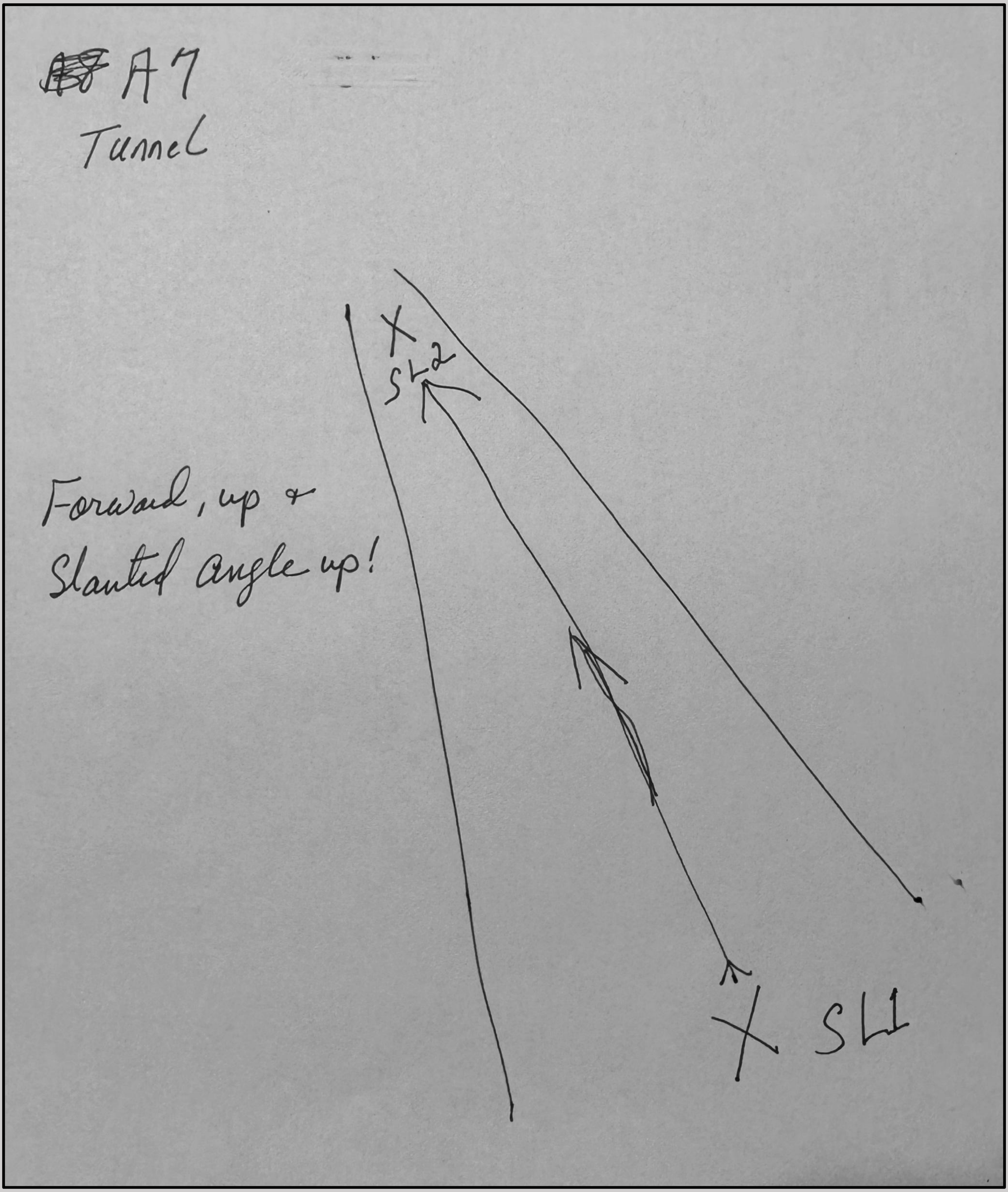


- A7

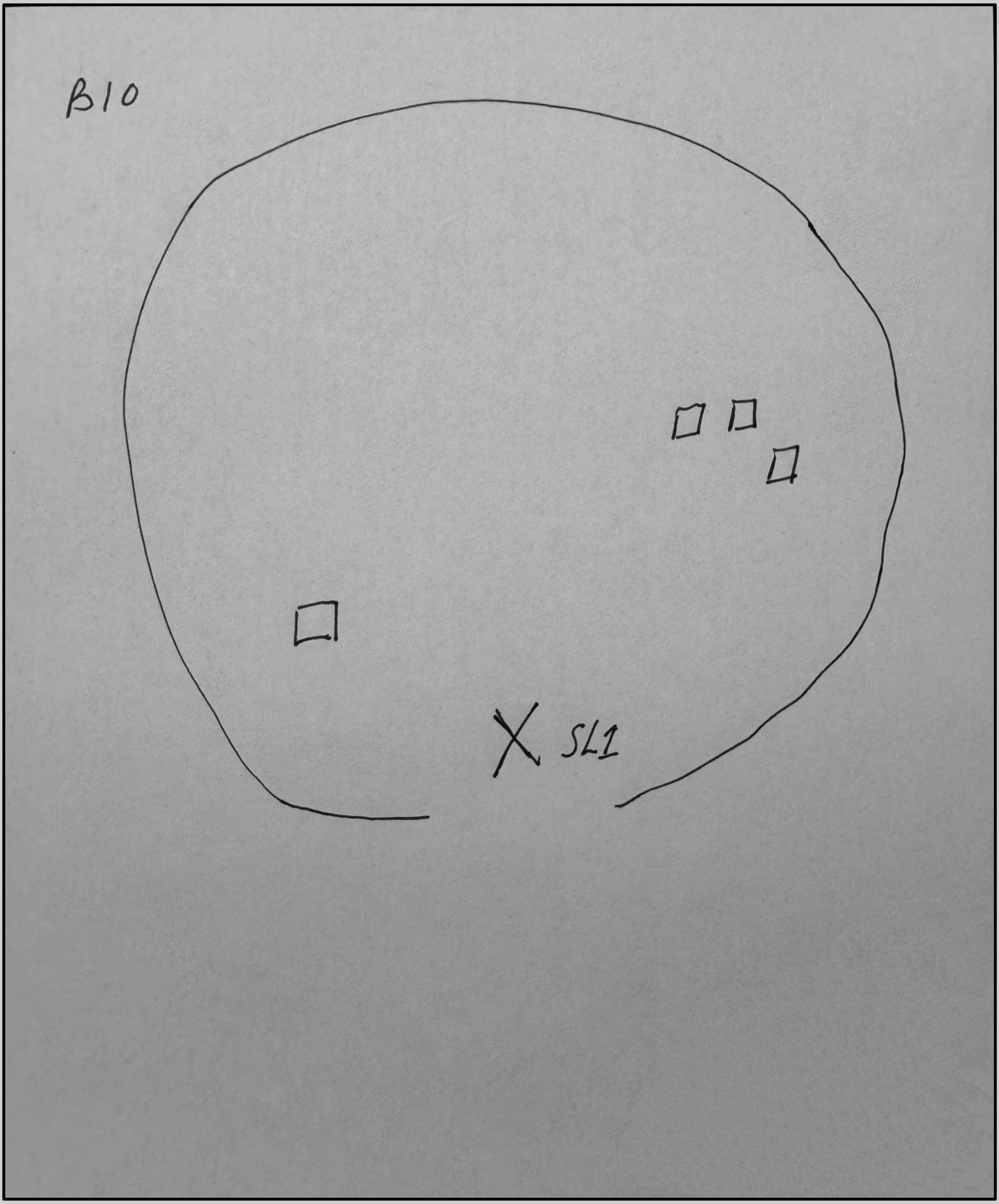


- B10

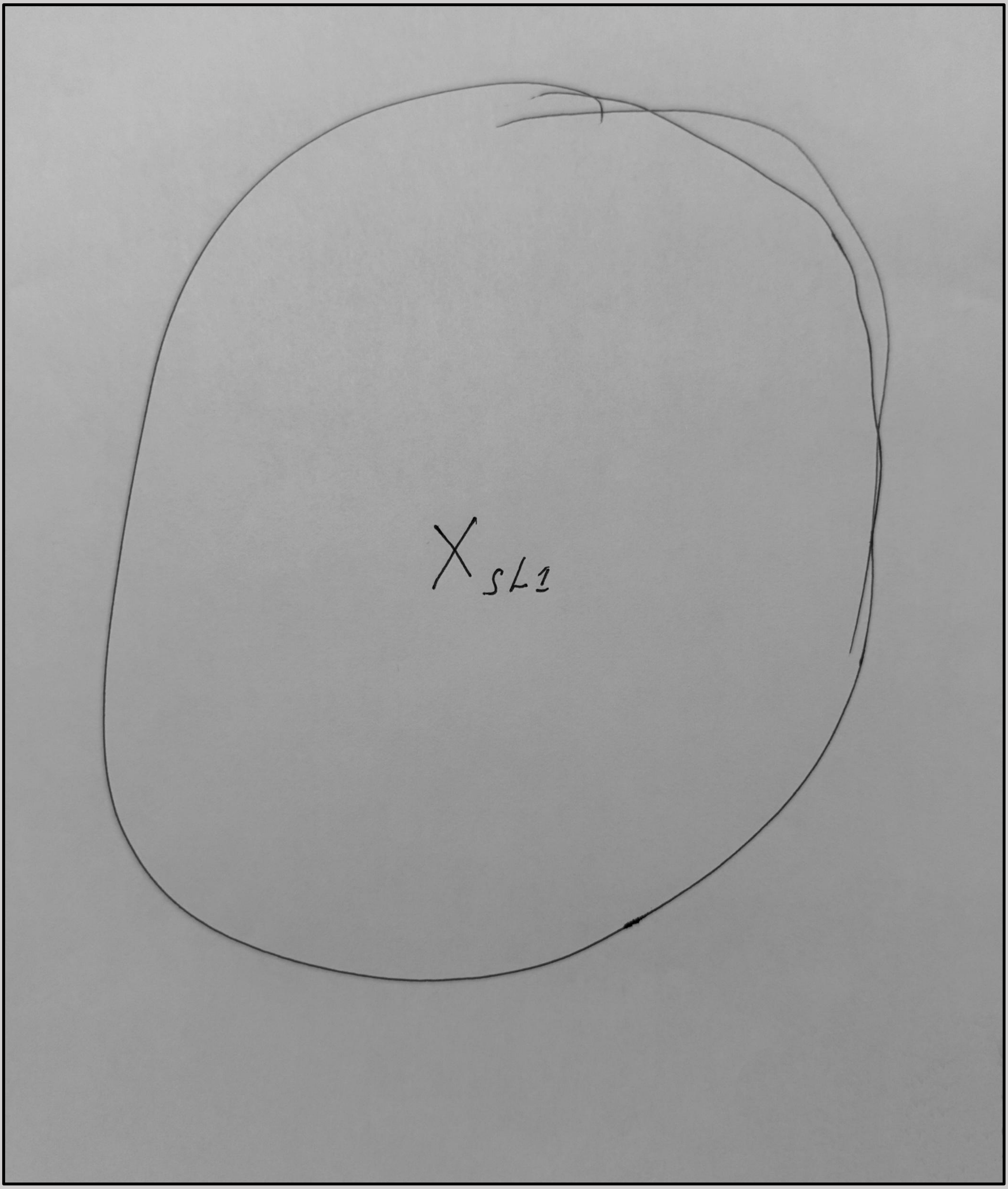


- C5

### *Subject 18*

Sequence: part/space

3 NDE

- A8
- B6
- C5

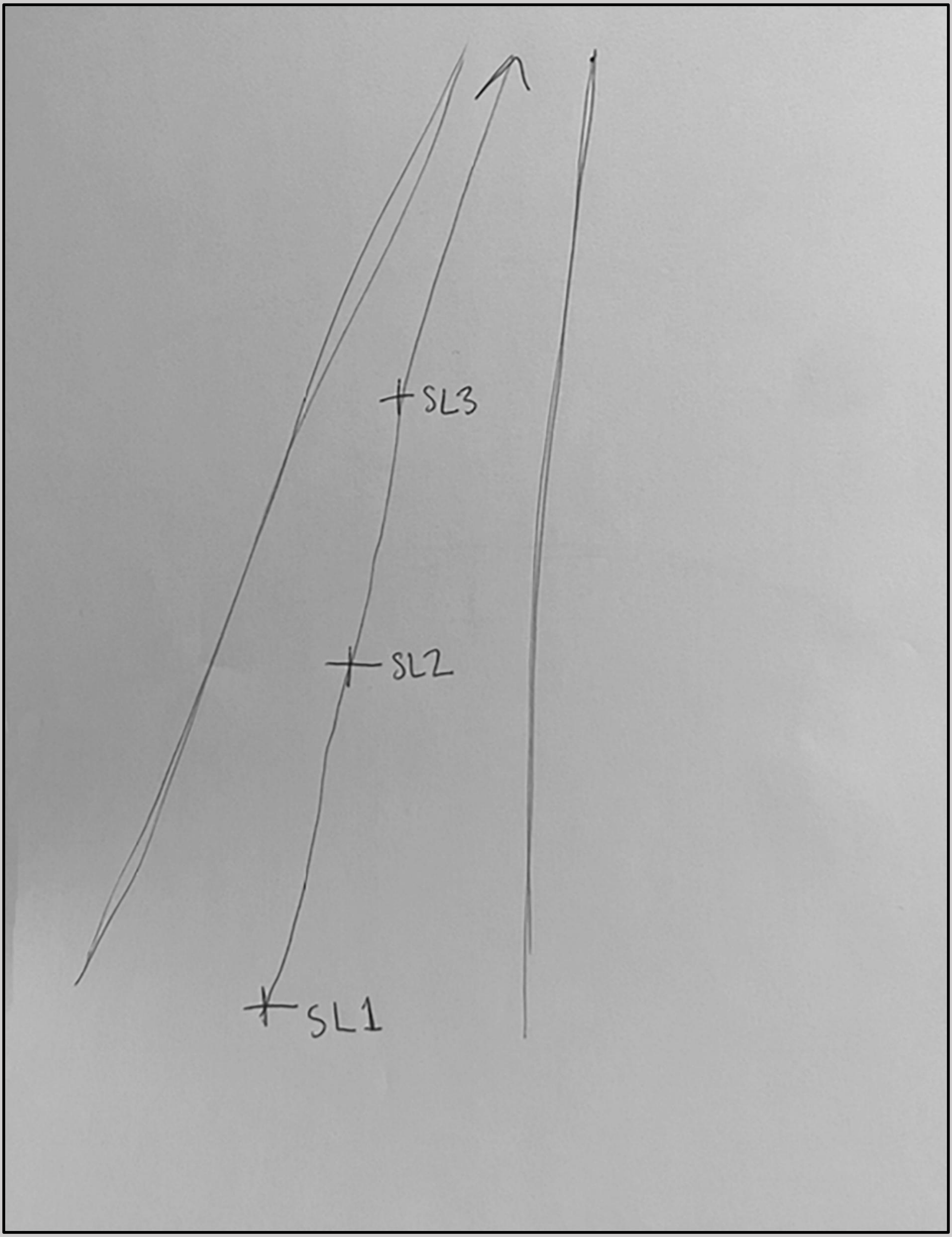


- A8

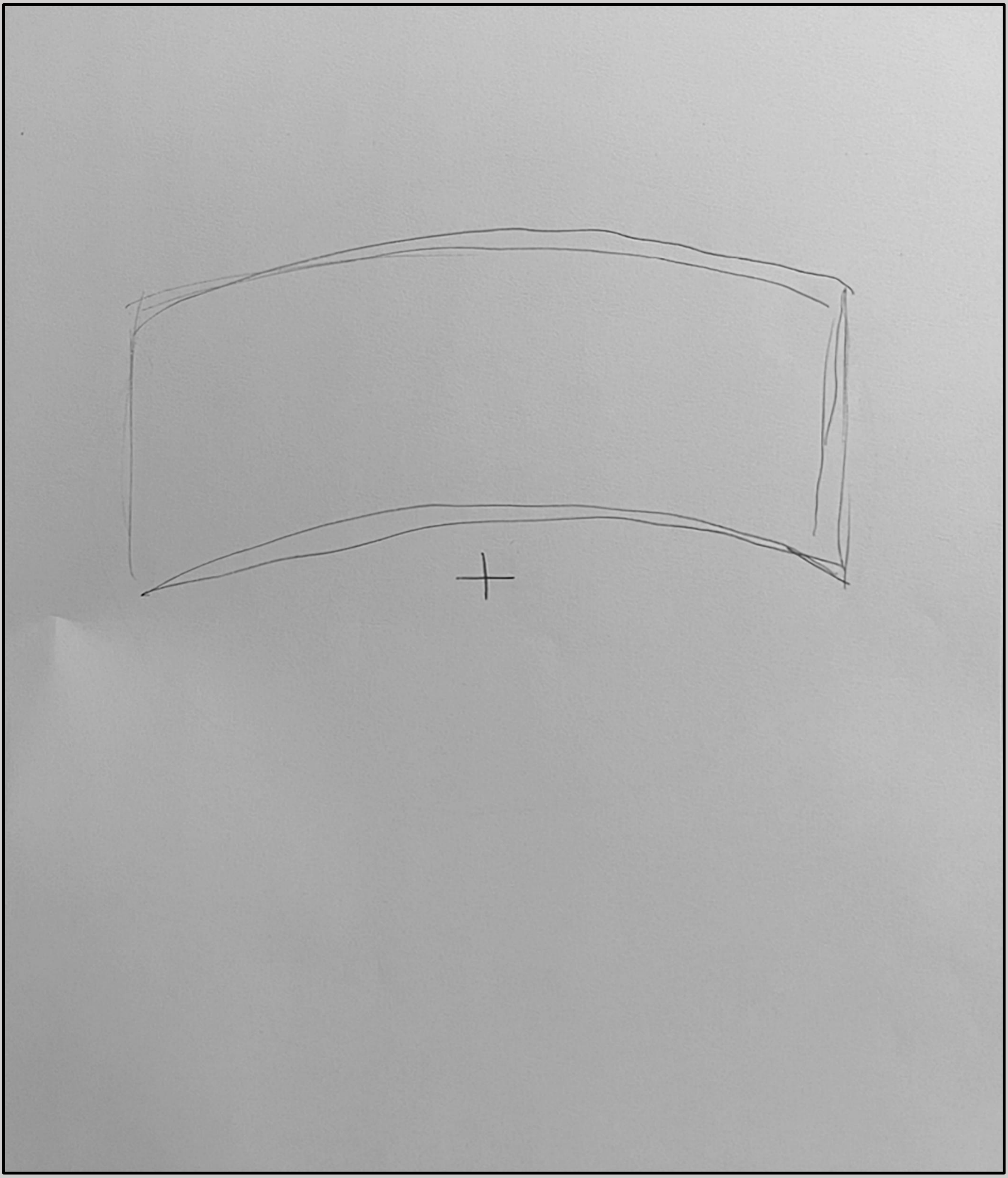

- B6

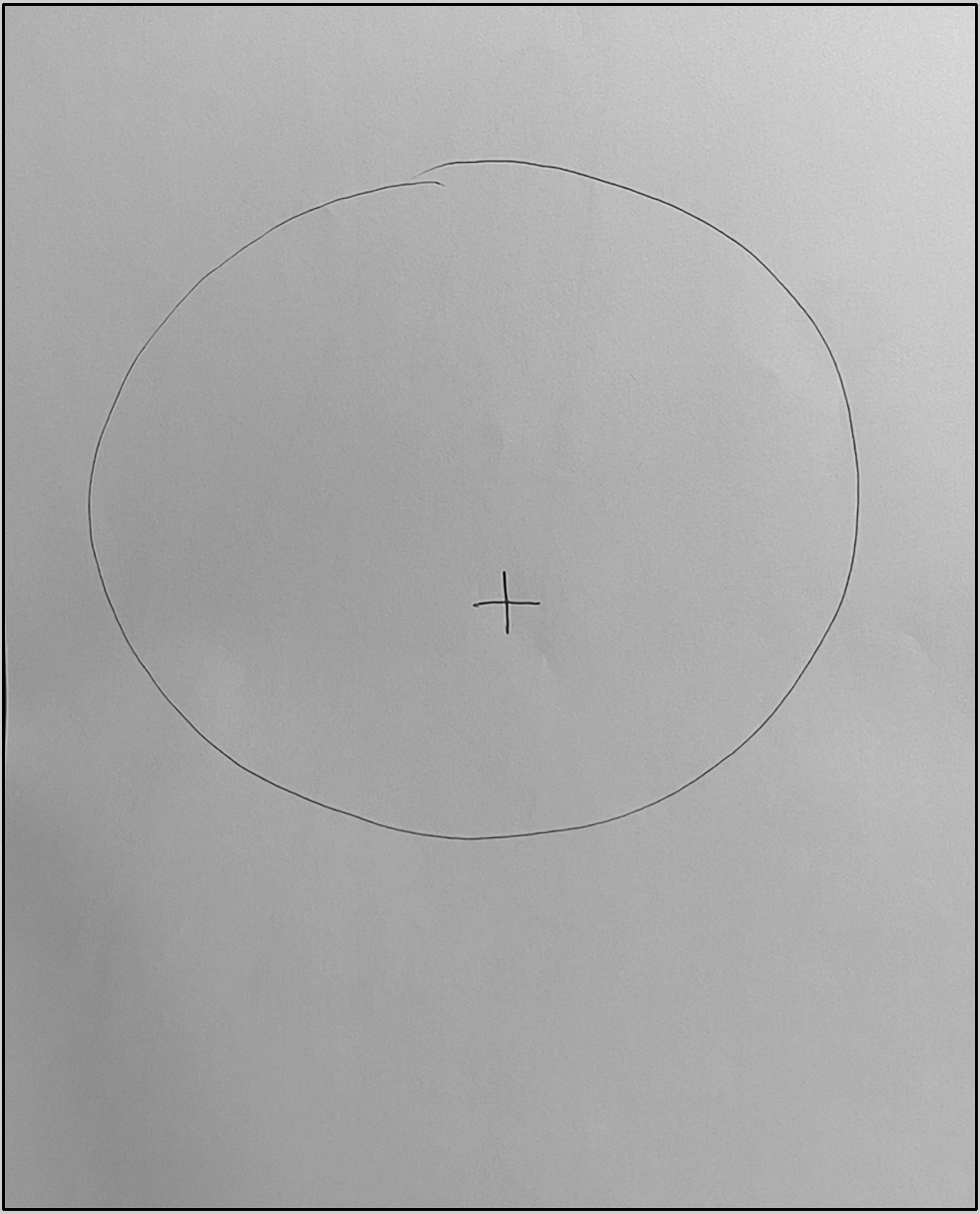

- C5

### *Subject 19*

Sequence: part/space

1 OBE + 1 NDE

- OBE Dissociative
- A8

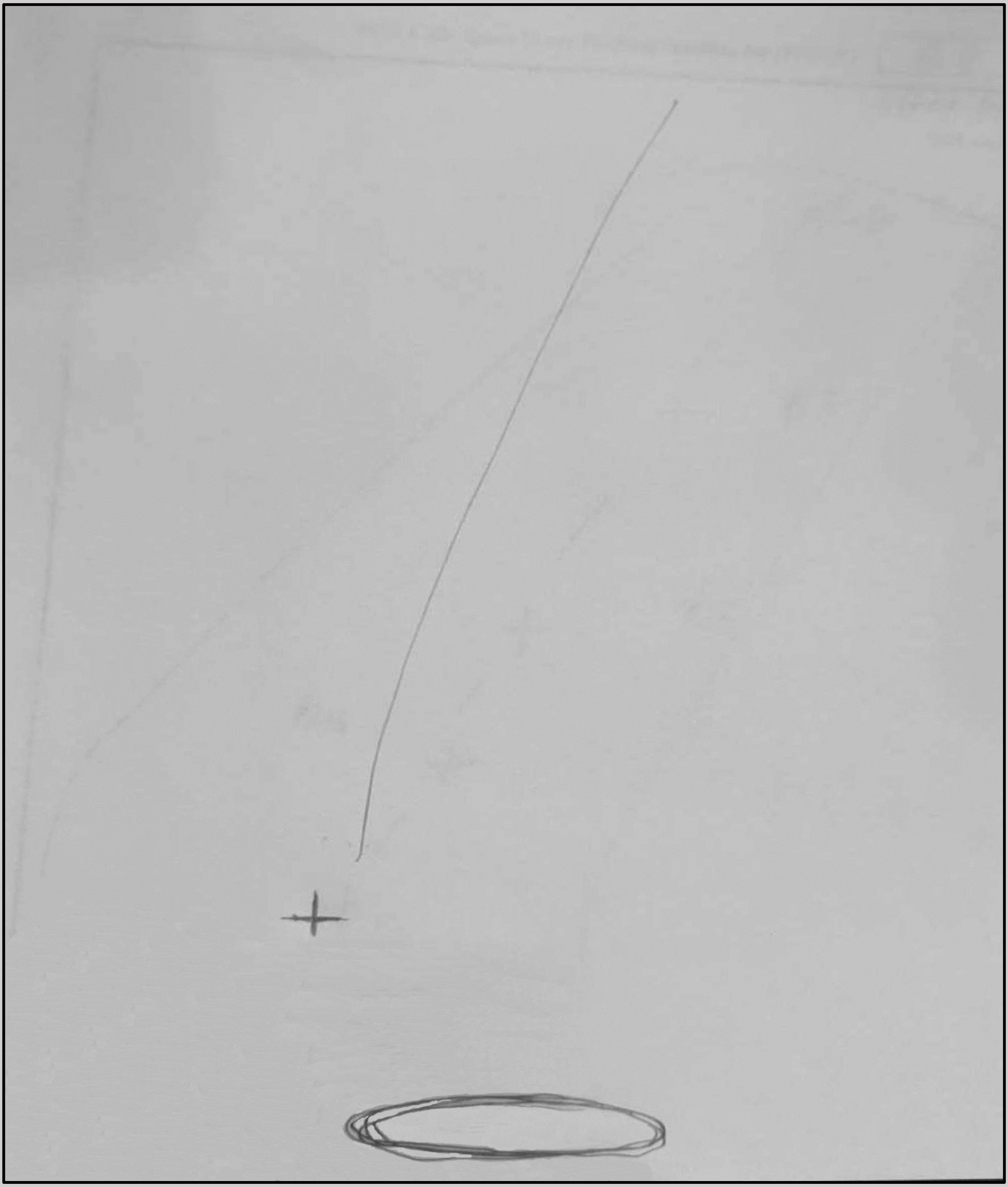

- OBE Dissociative

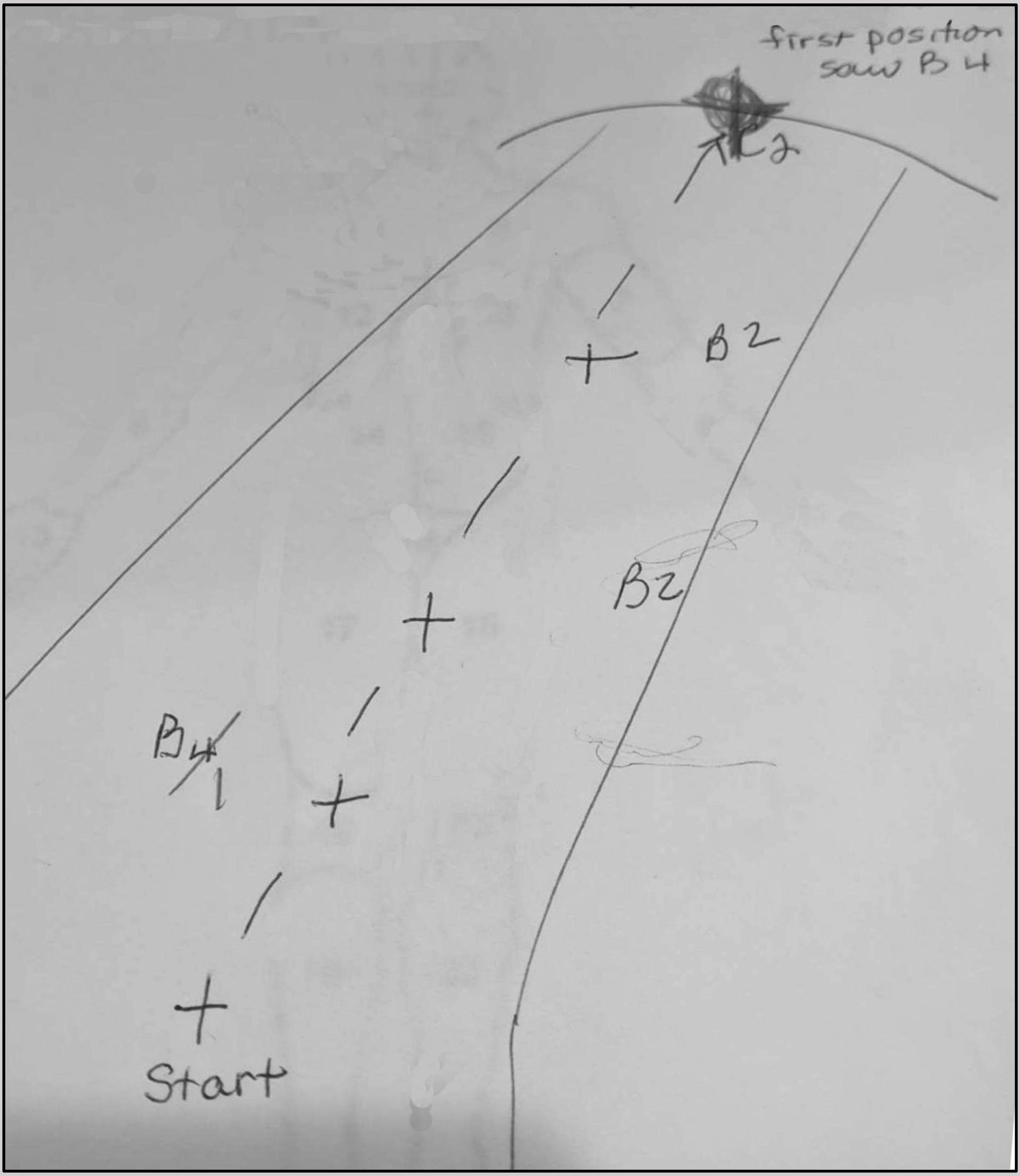


- A8

### *Subject 20*

Sequence: part/space

1 OBE + 4 NDE

- A9
- B6
- C2
- C5
- OBE Associative

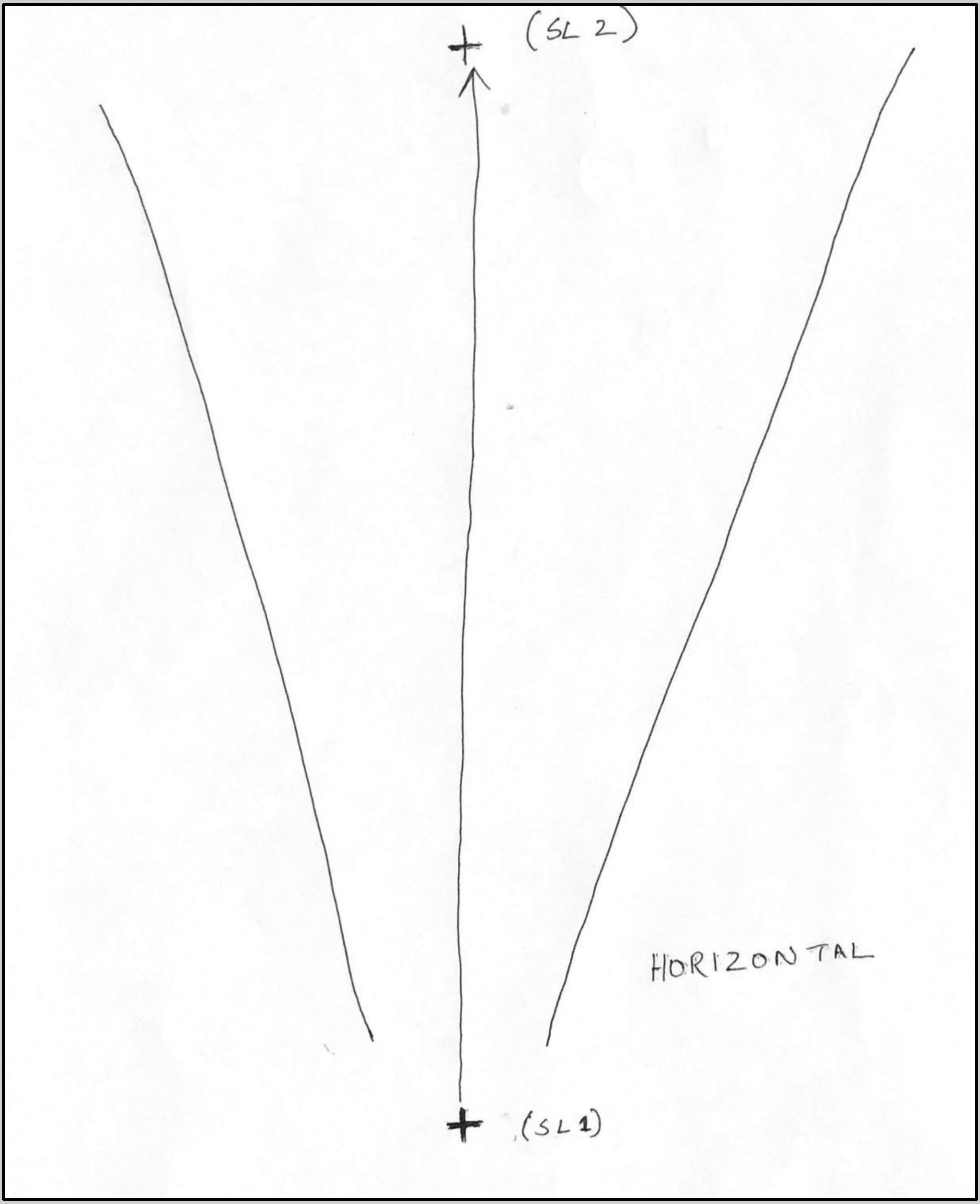


- A9

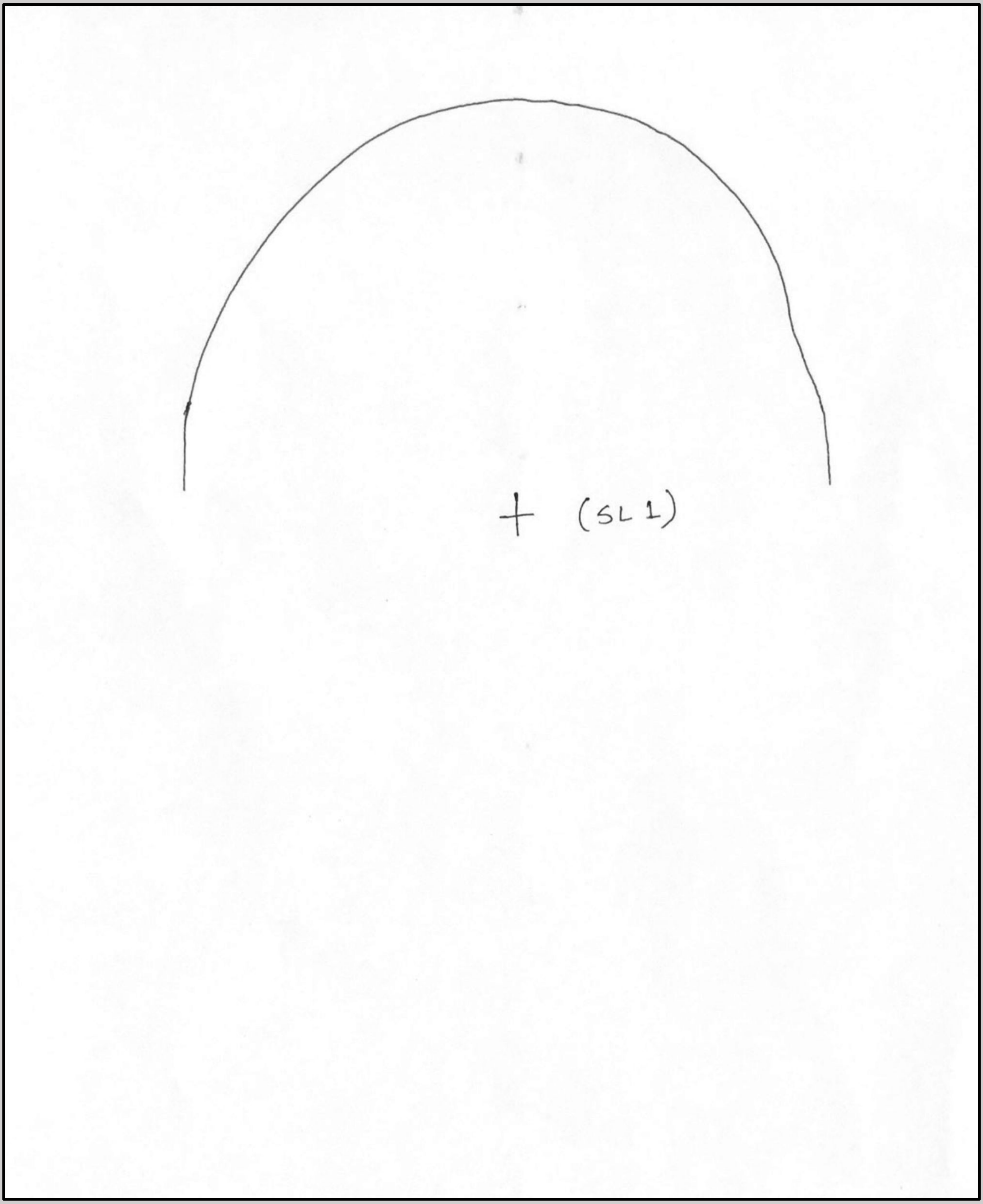


- B6

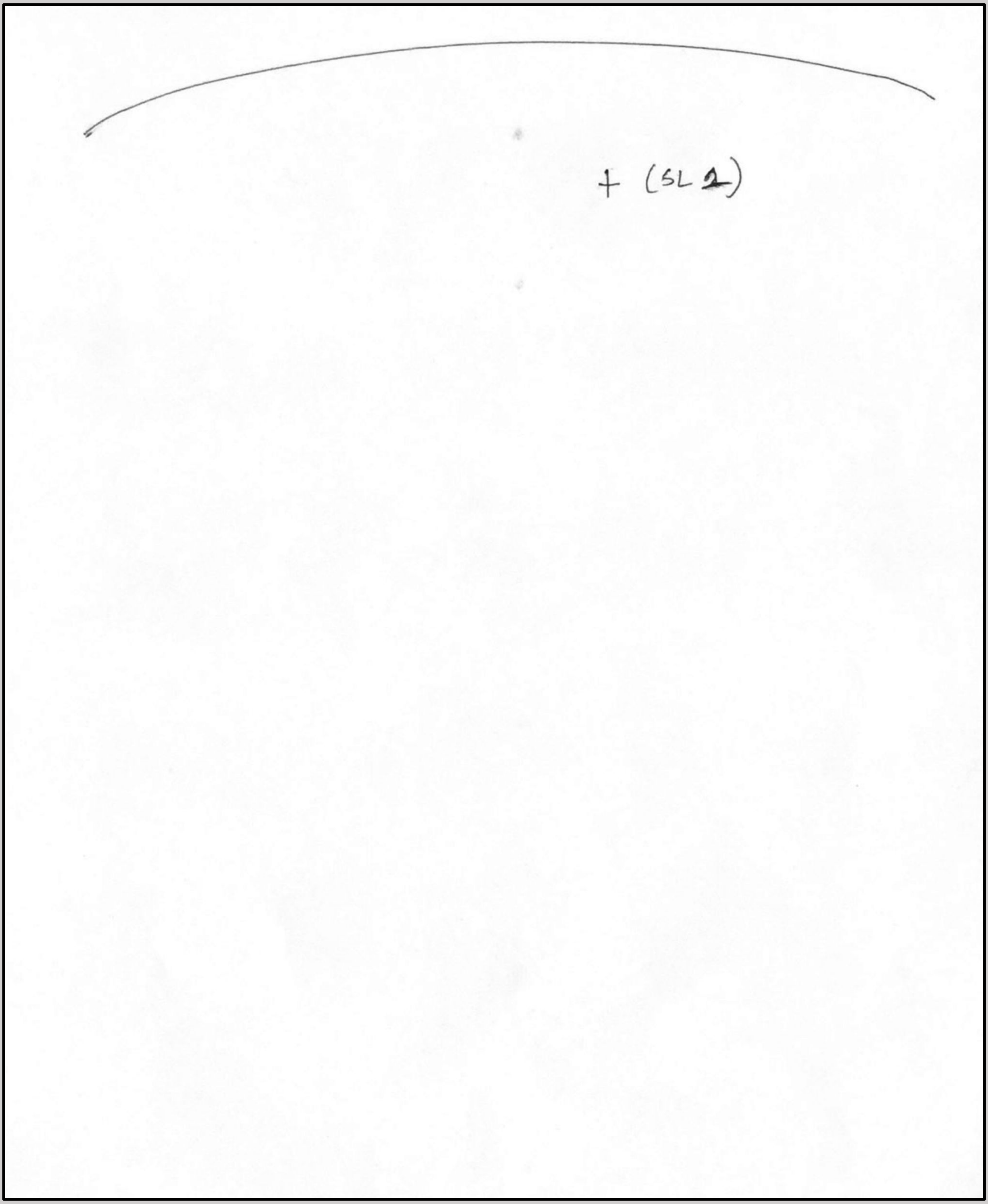


- C2

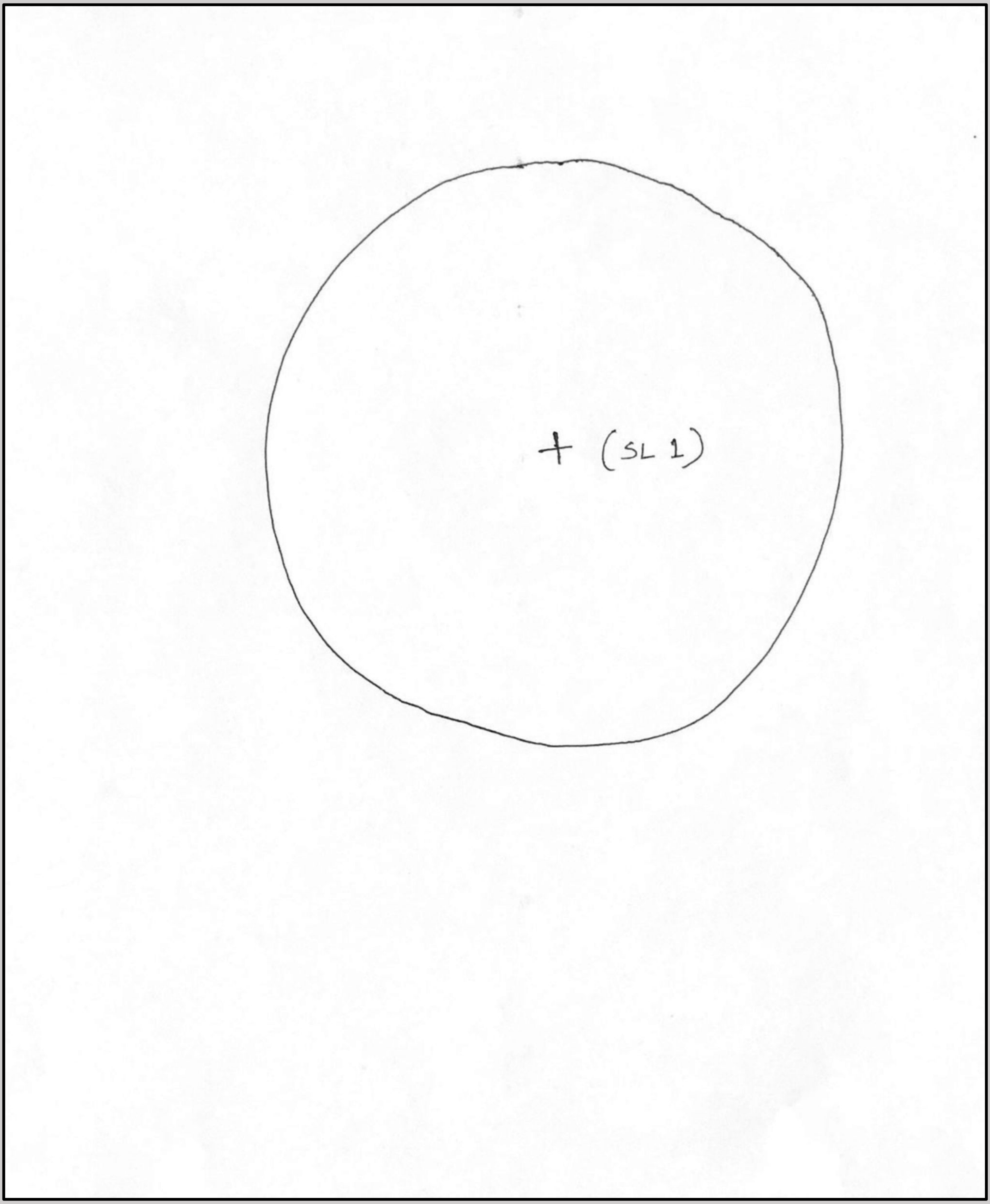


- C5

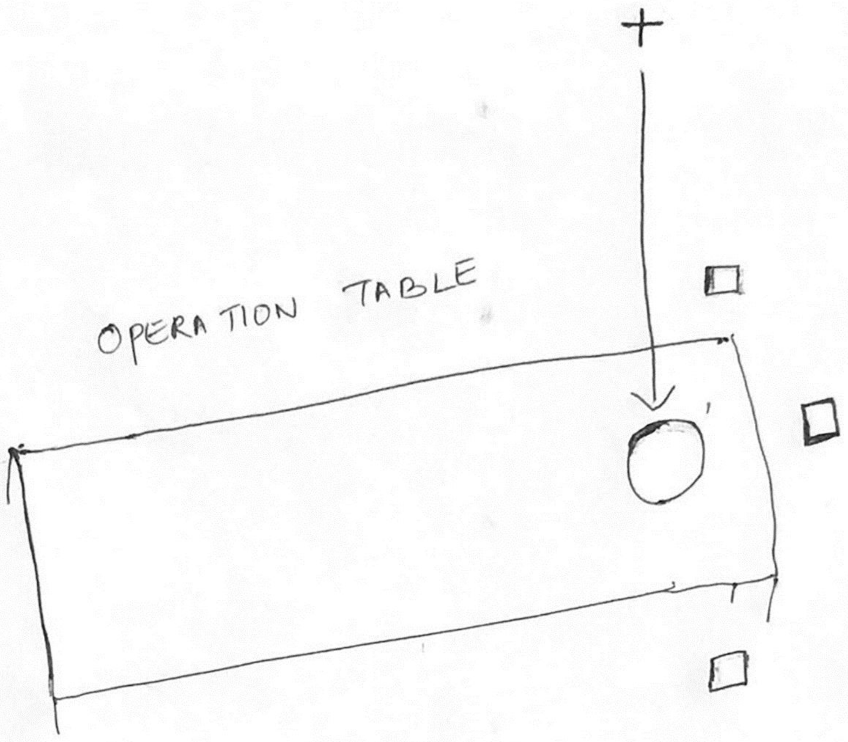


- OBE Associative

*Subject 21*

Sequence: part/space

1 OBE + 6 NDE

- A9
- C5
- B2
- C3
- C1
- C5
- OBE Associative

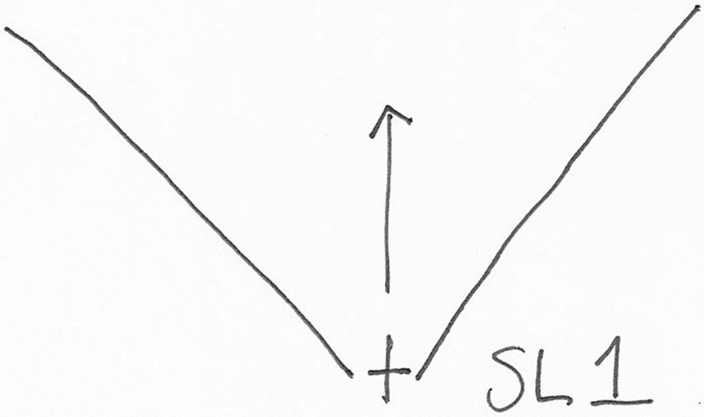


- Continuous motion

- Rising vertically @ 45° → Forward

- Like a plane taking off from a runway

• A9

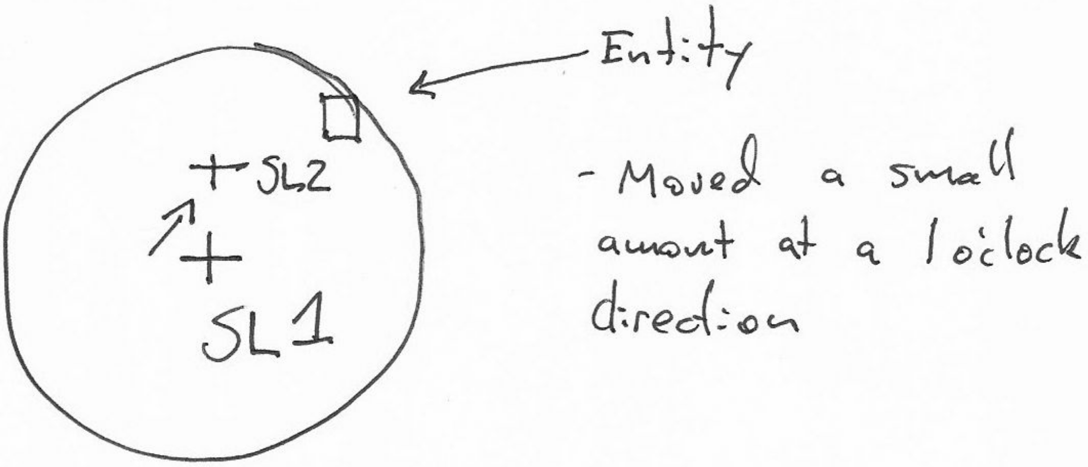


- C5

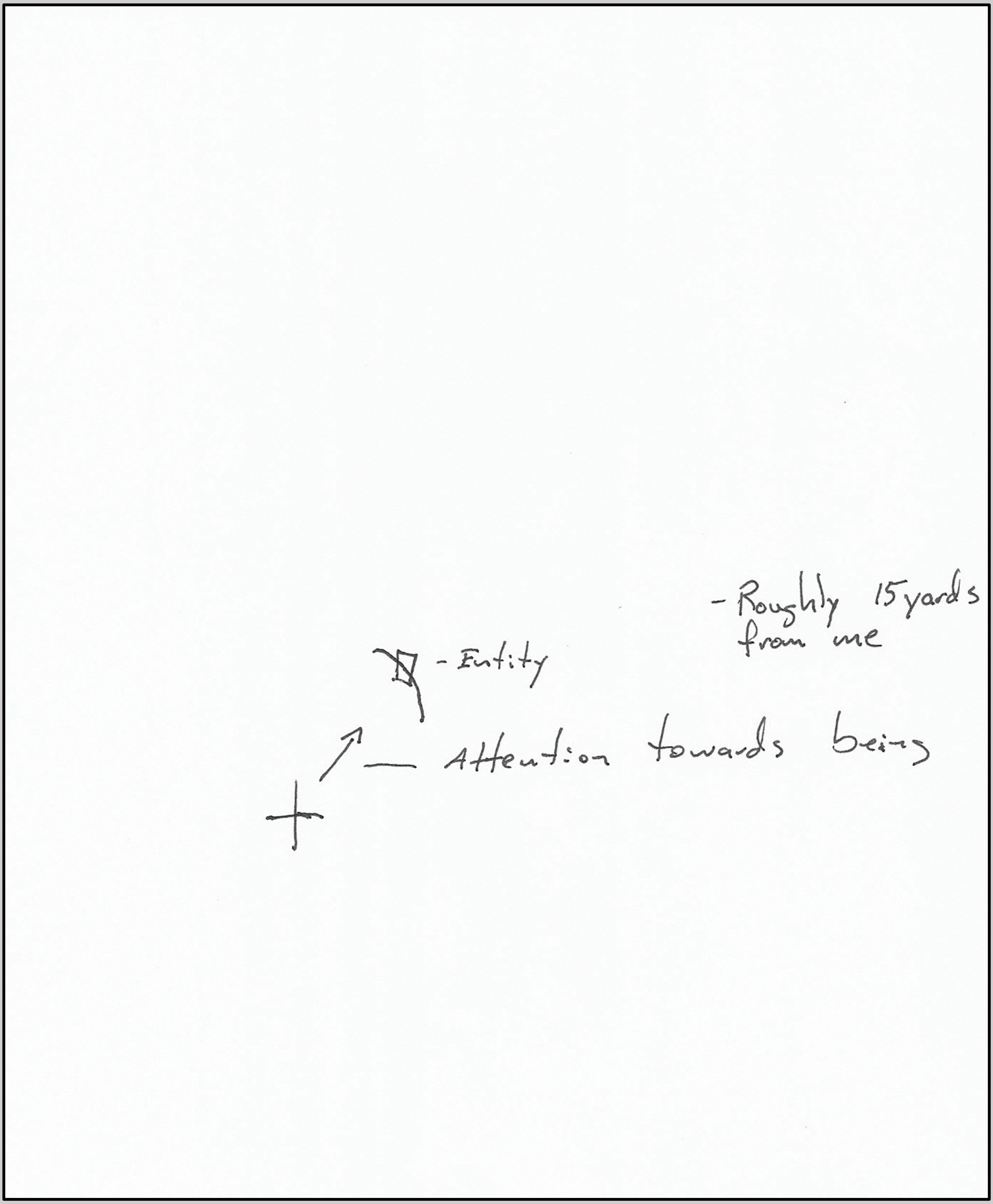


• B2

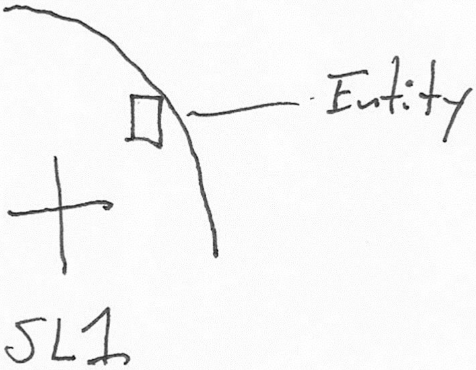


- C3

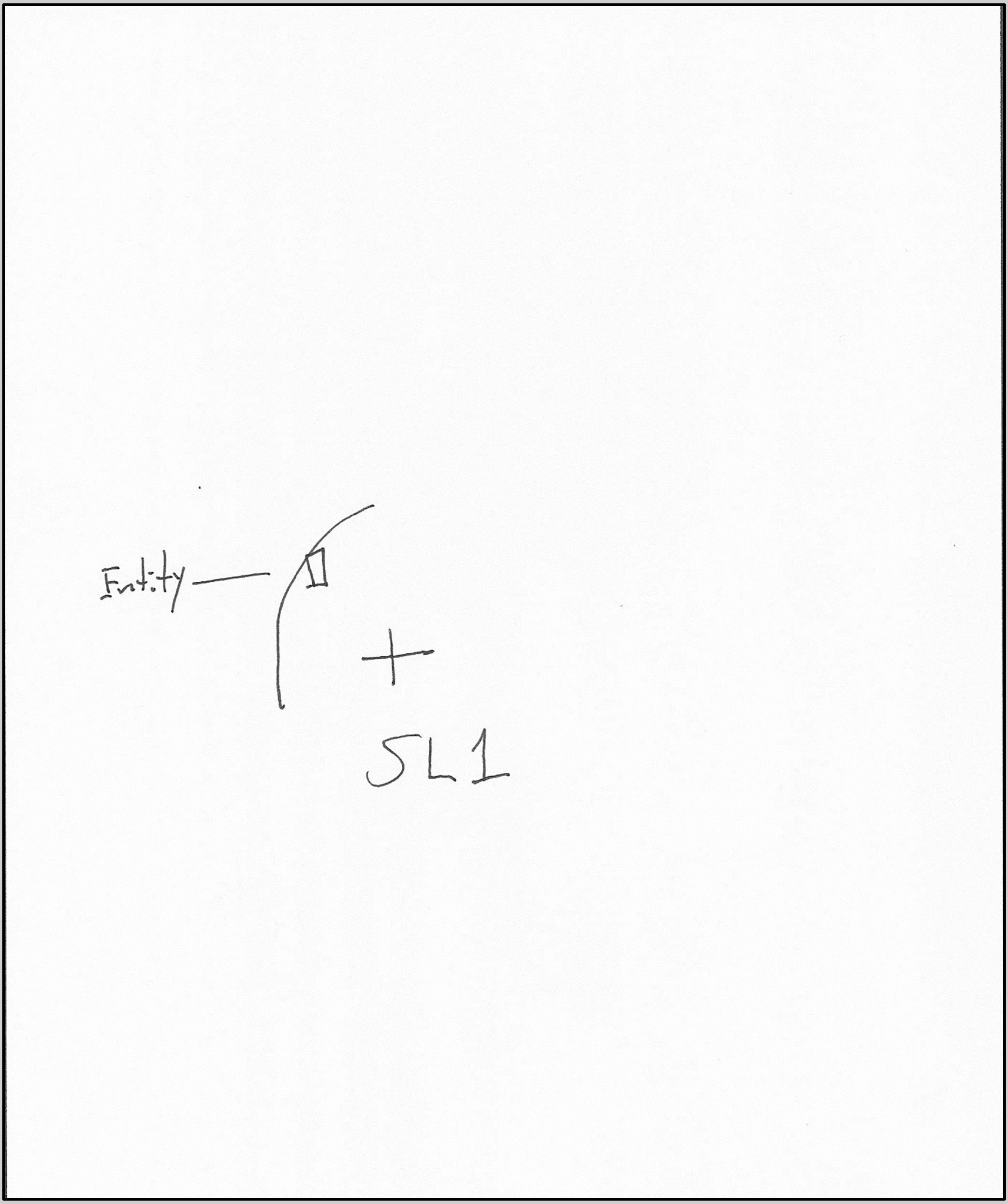


- C1

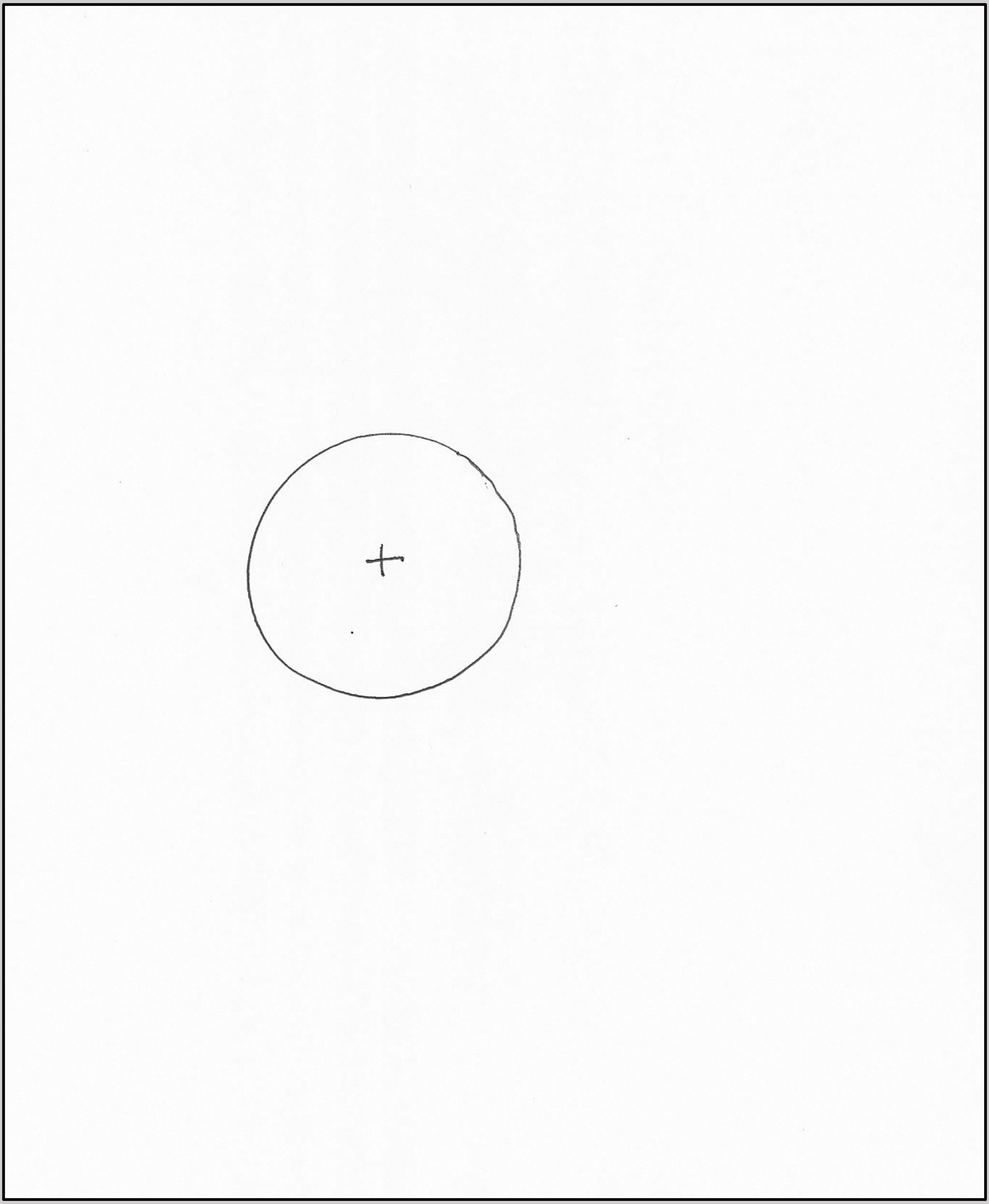

- C5

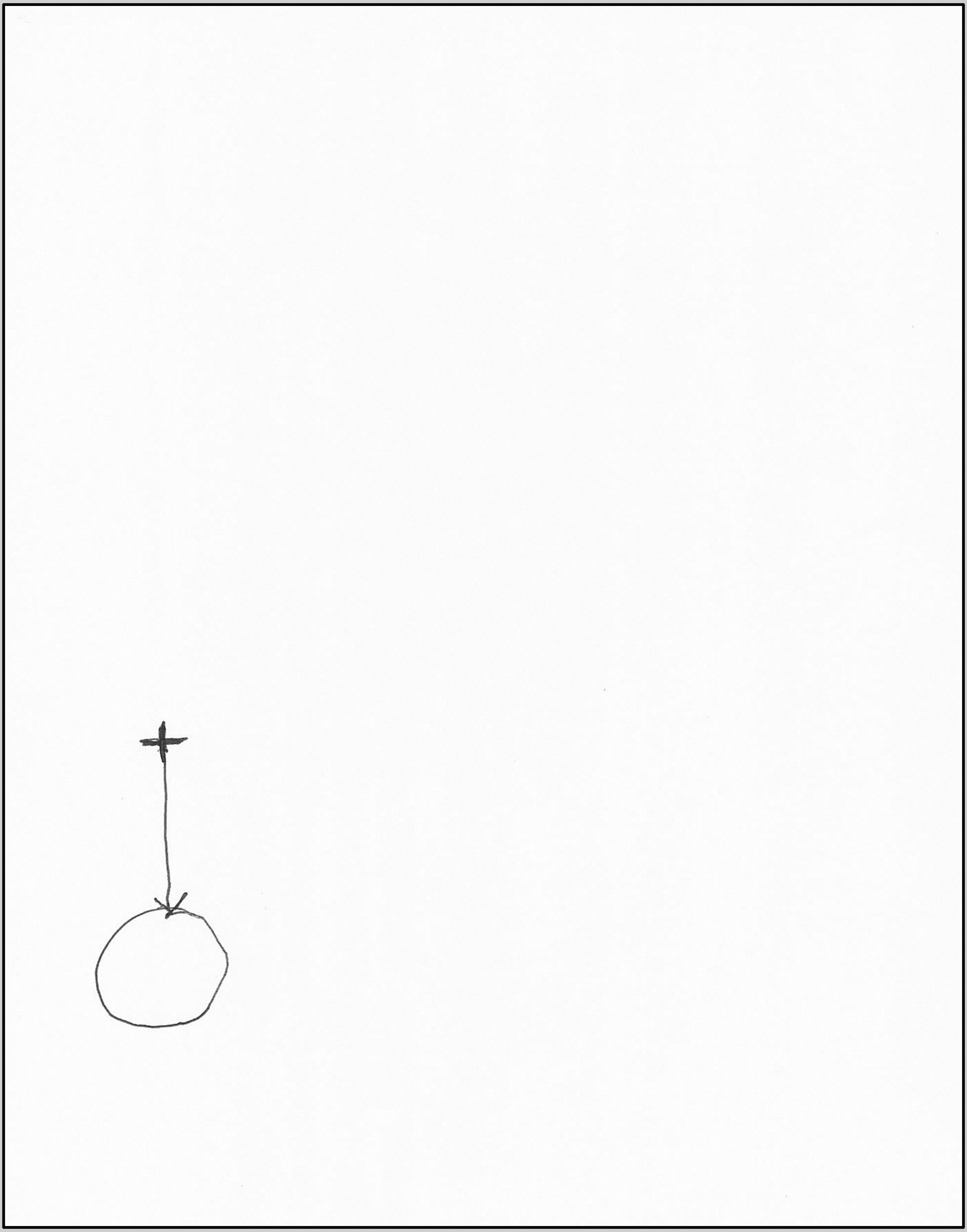

- OBE Associative

### *Subject 22*

Sequence: part/space

2 NDE

- A9
- C5

Calmness $^{10}$ / Well being $^{10}$ - (in self)

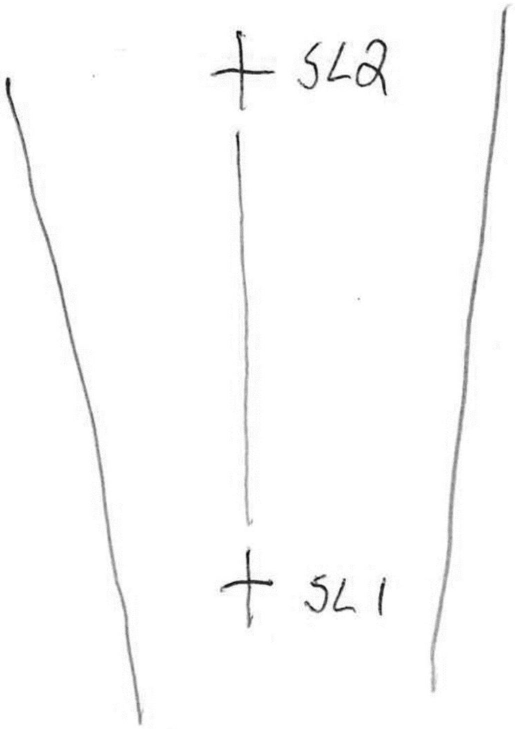


Moved through tunnel, started to lighten as I progressed, started black as night finished as gray early dawn

• A9

Calmness, 10(Self) Like a babe in it's mother's arms 10(Self)
Well being 10(Self)
Love 10(Self)
Secure 10(Self)

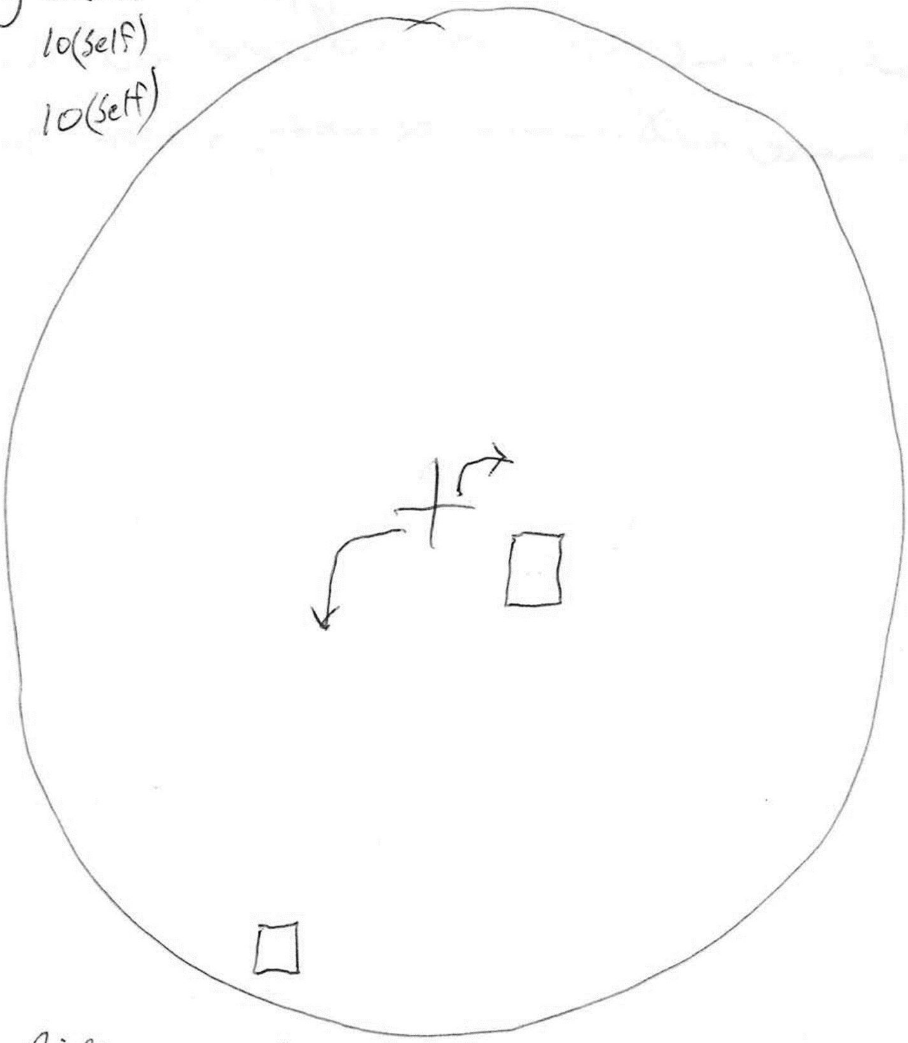

become light, Jesus at my right, bearded robed, there to show me the way out. At that time heard/felt motion/noise behind me, asked what it was, told that I was still loved and could return or move on

saw the sounds and colors

over

2 of 2

a guide appeared at my right shoulder, stated he was there to lead me to next experience (guide was Jesus/love), communicated without words, after seeing lights and sounds associated with my father I asked what they signified, informed that I was still loved and could return if I desired, next experience was awakening from coma

- C5

*Subject 23*

Sequence: part/space

3 NDE

- A9
- C5
- A8

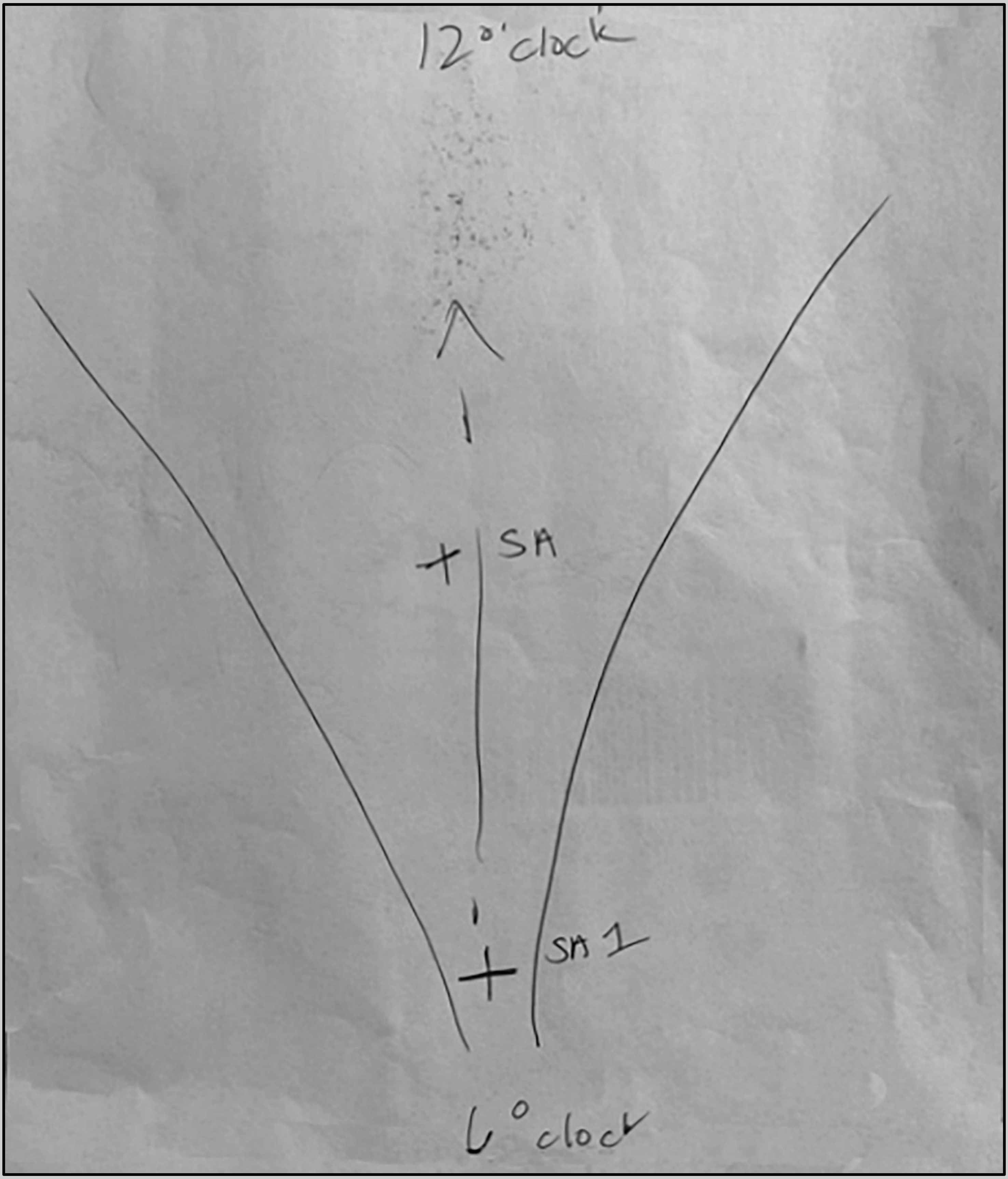


- A9

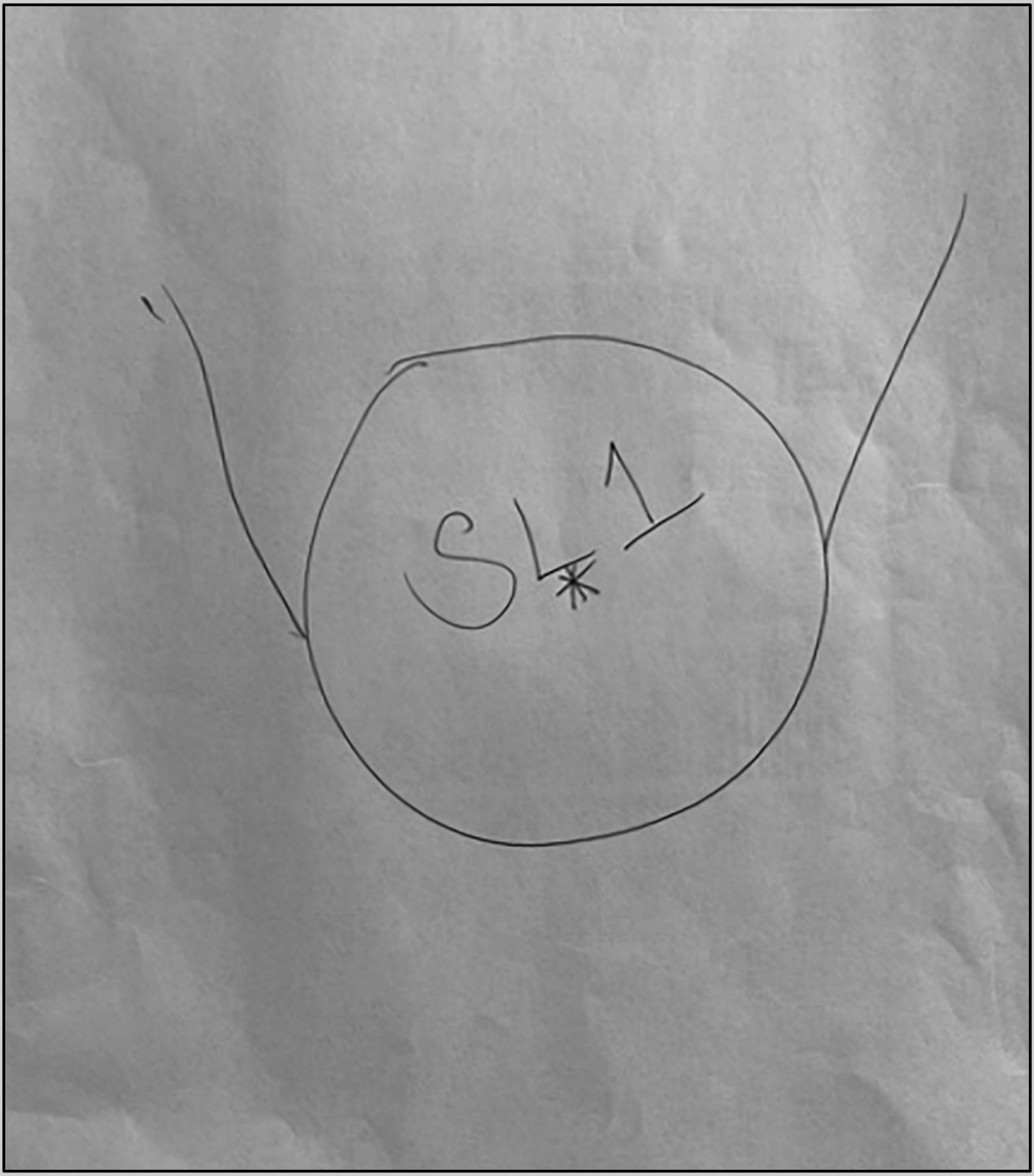


- C5

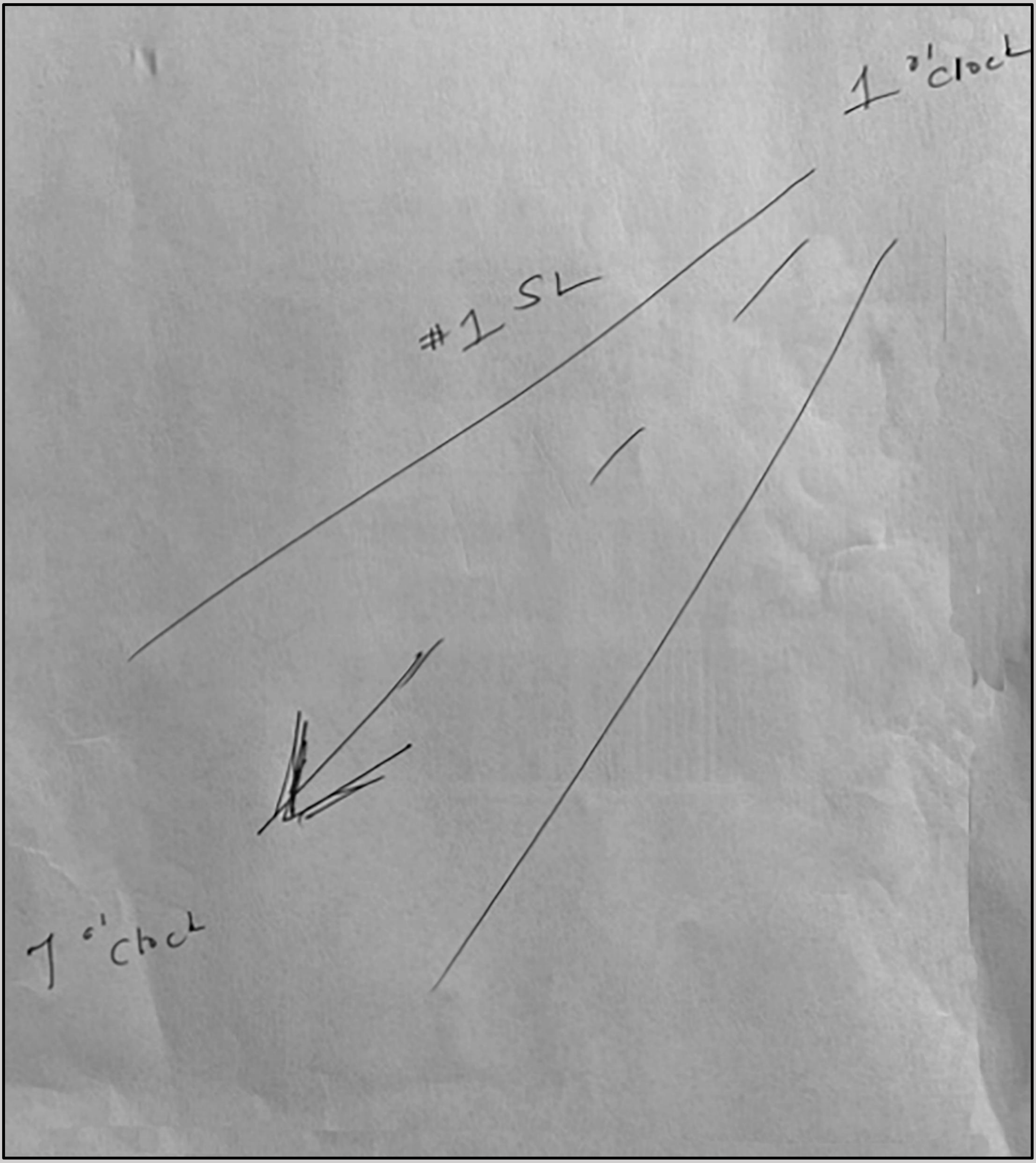


- A8

### *Subject 24*

Sequence: part/space

2 OBE + 1 NDE

- OBE Dissociative
- B1
- OBE Associative

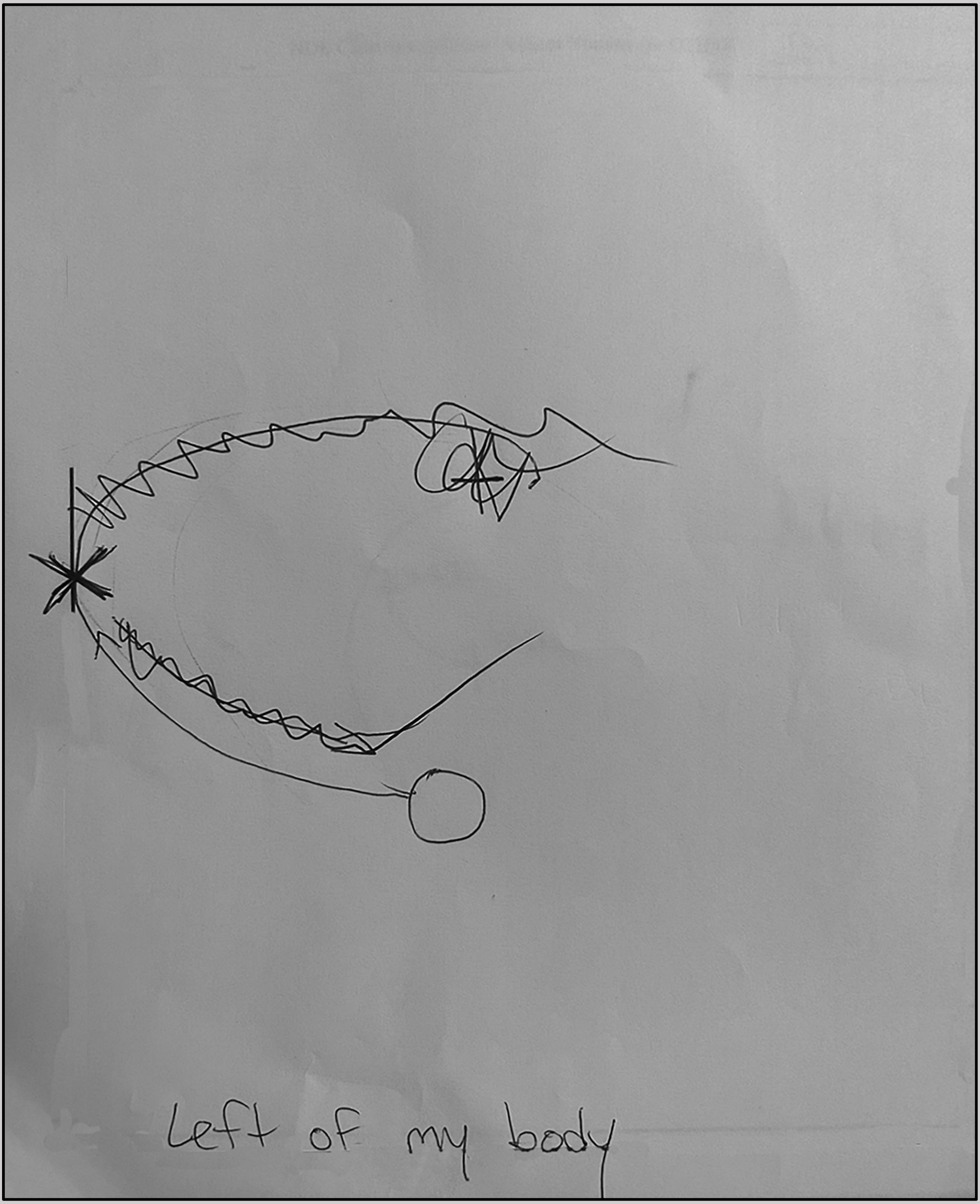


- OBE Dissociative

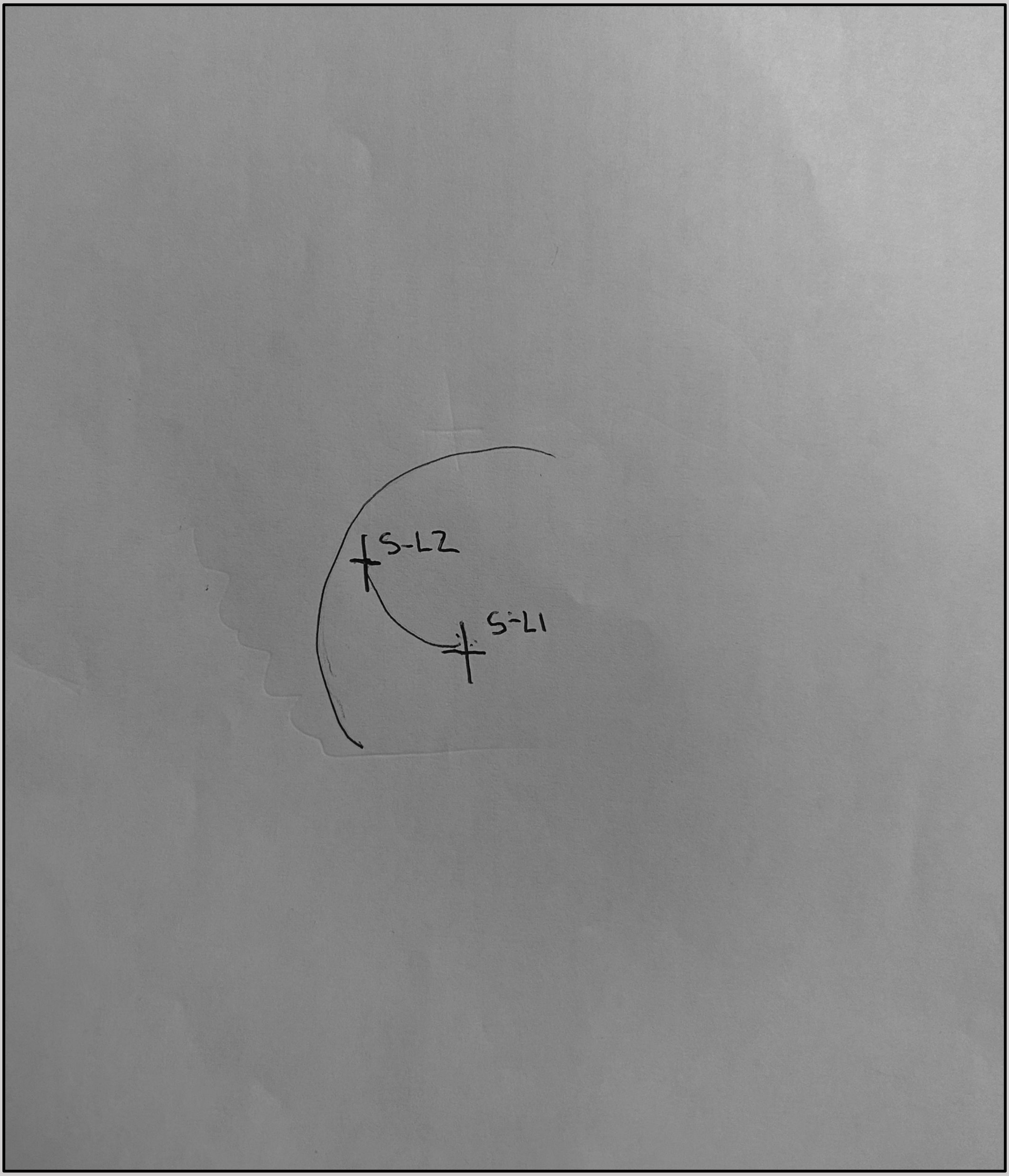


- B1

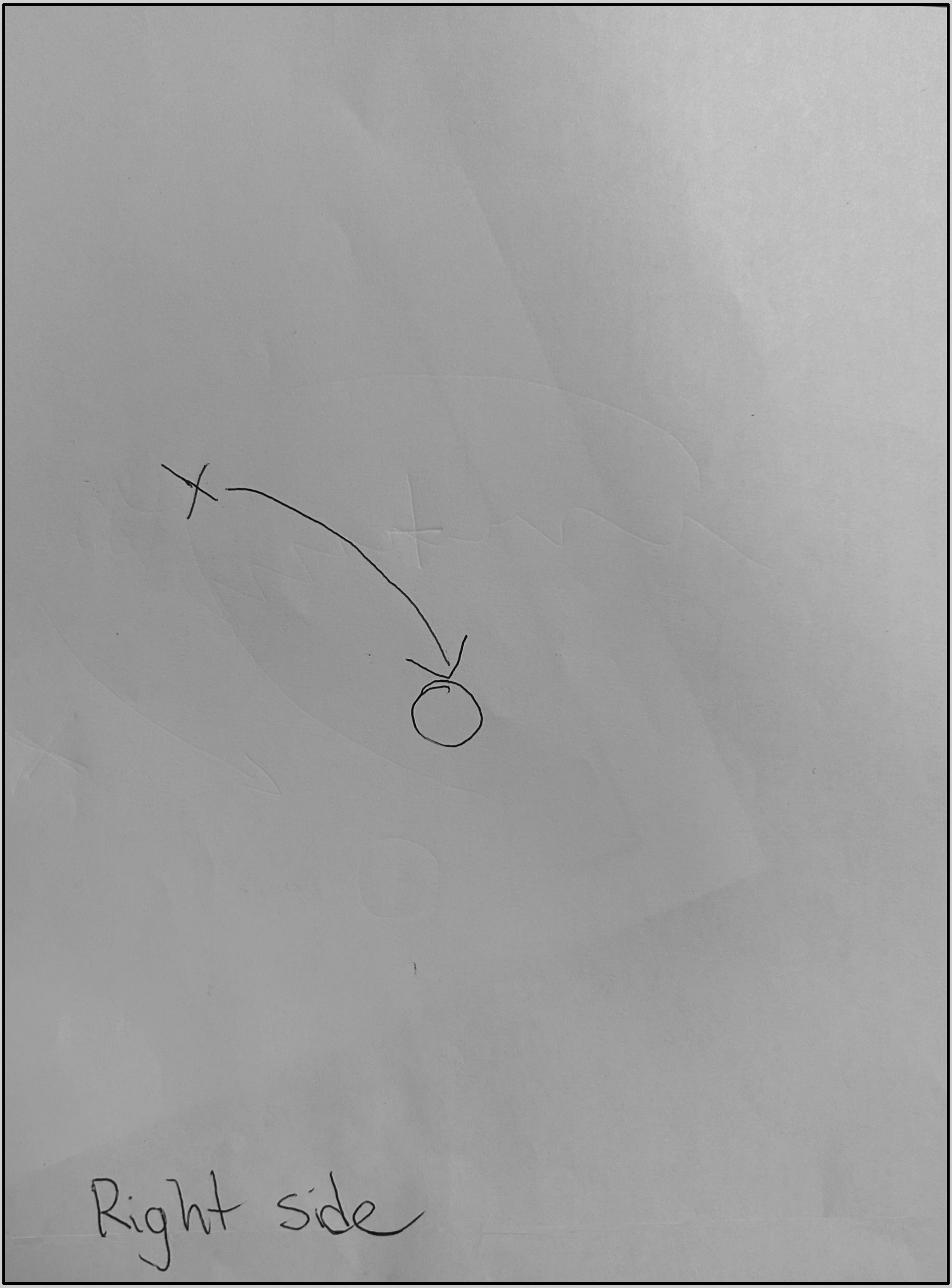


- OBE Associative

*Subject 25*

Sequence: part/space

4 NDE

- B12
- C5
- B10
- A9

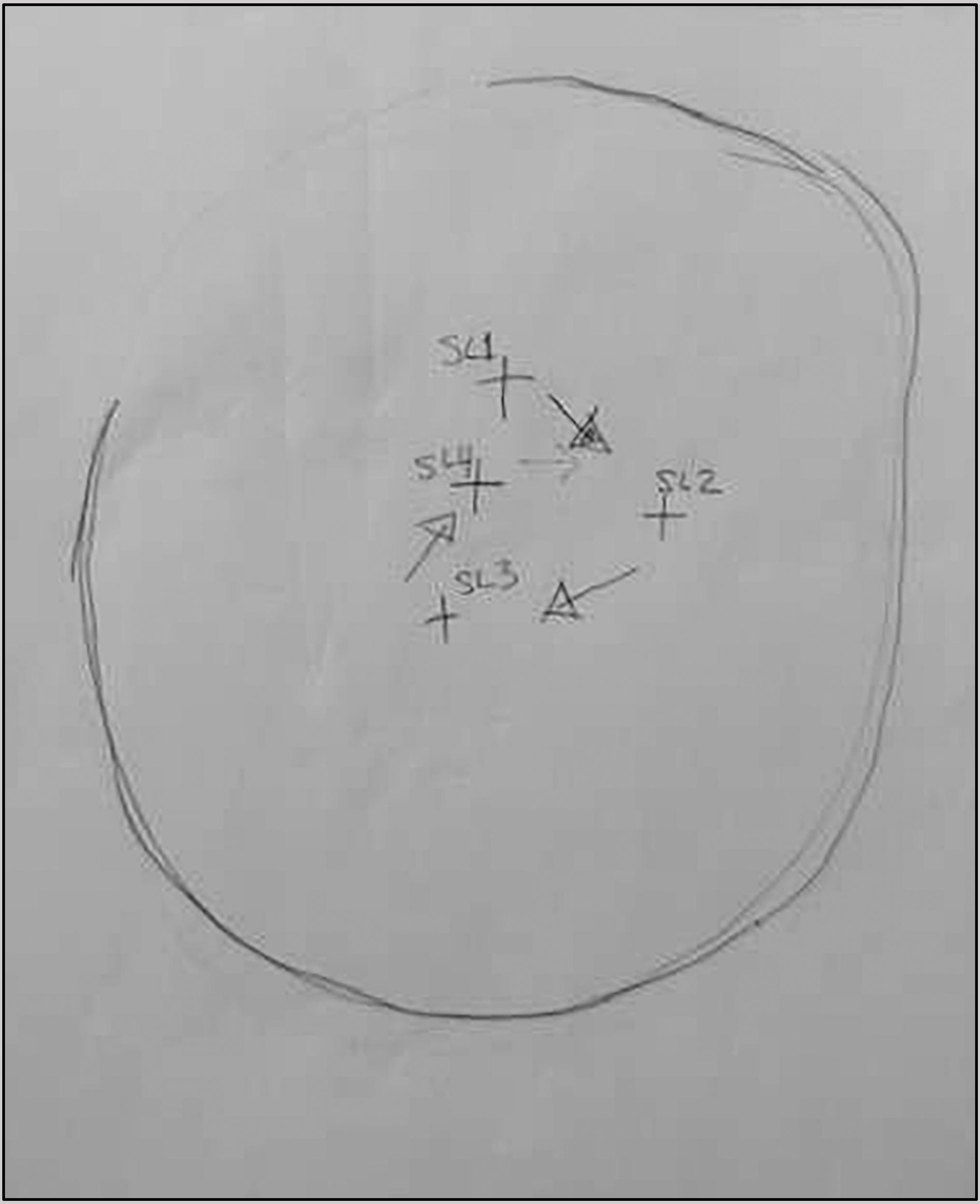


- B12

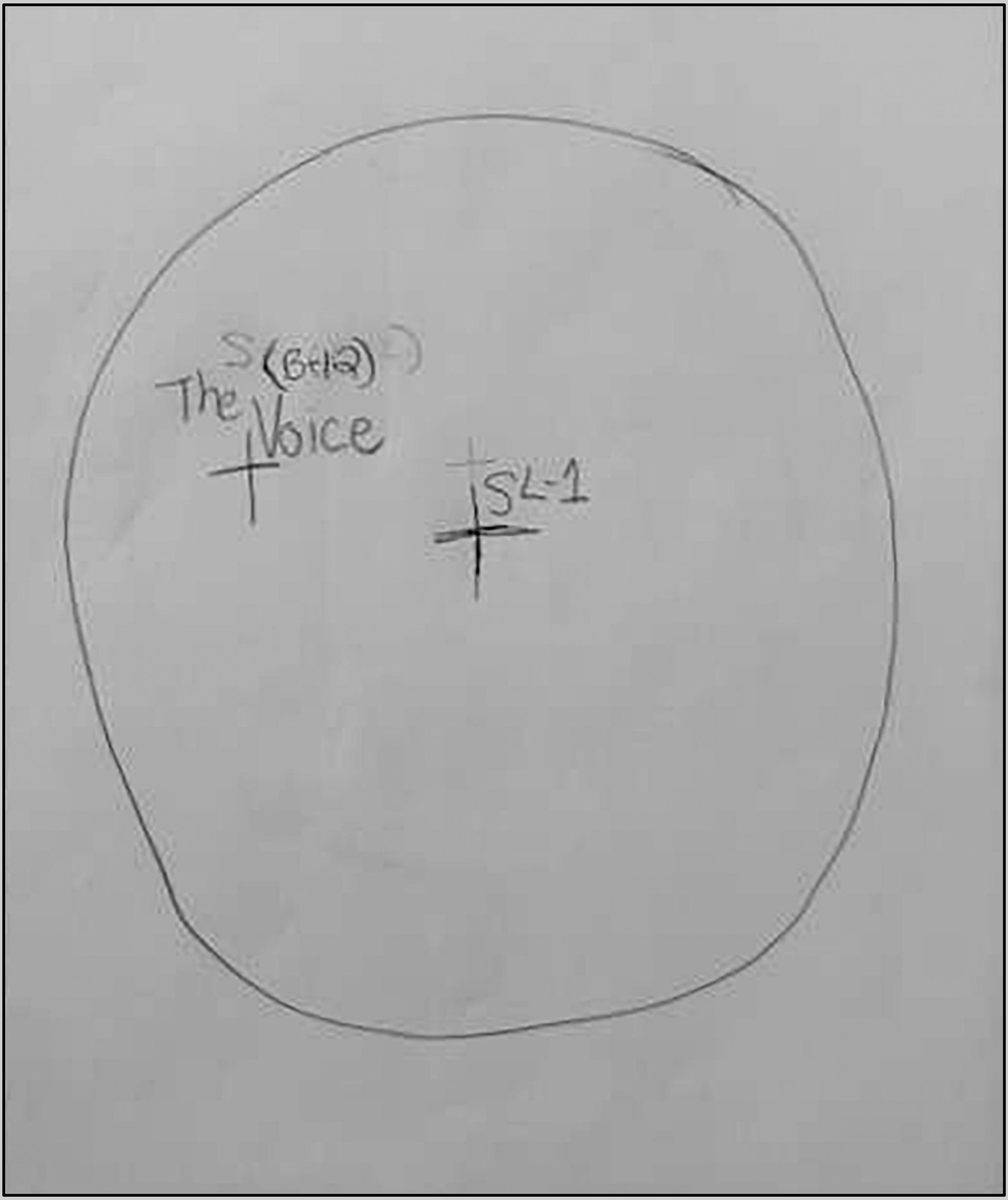


- C5

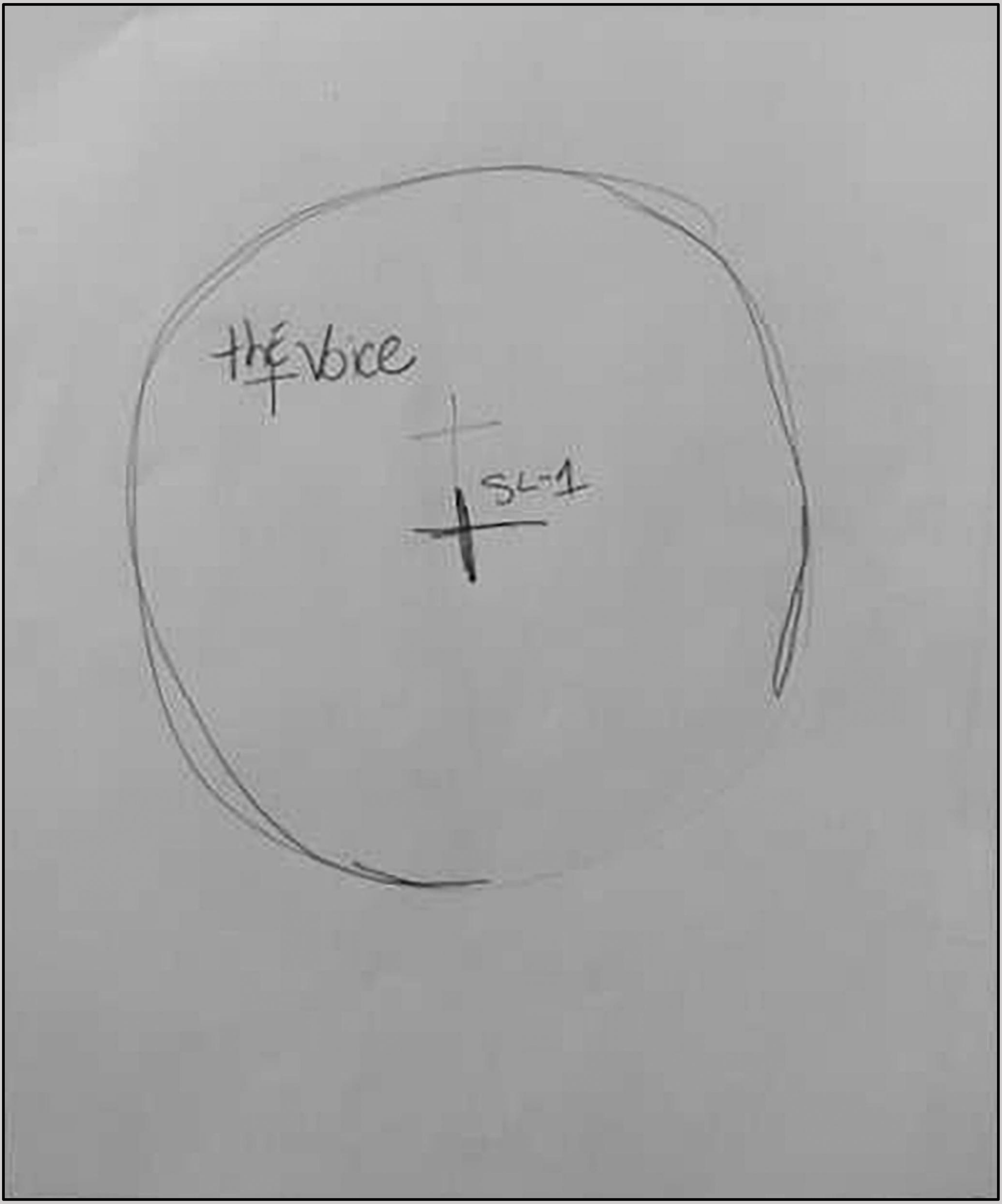


- B10

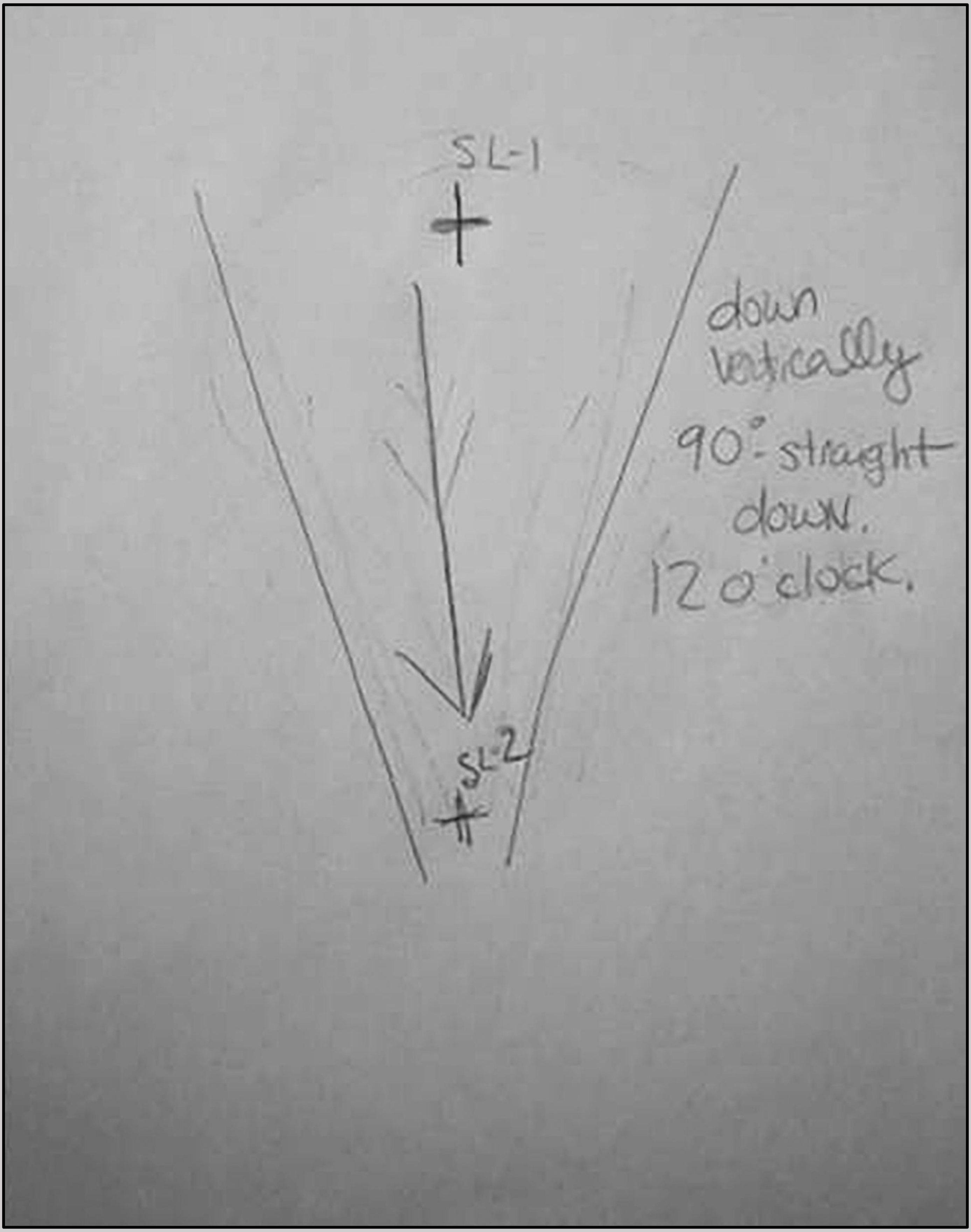


- A9

### *Subject 26*

Sequence: part/space

1 NDE

- B4

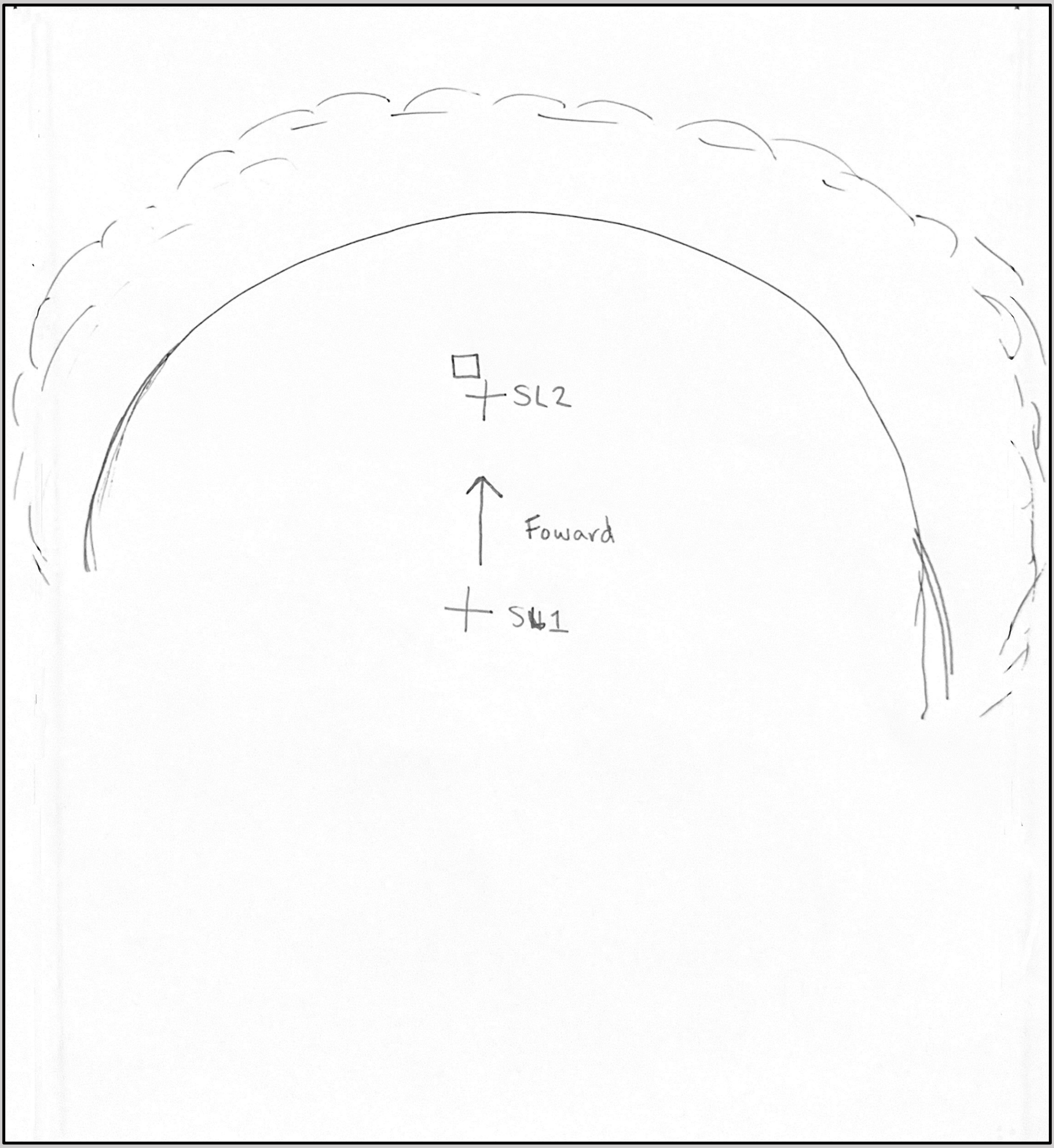


• B4

### *Subject 27*

Sequence: part/space

1 NDE

- B6

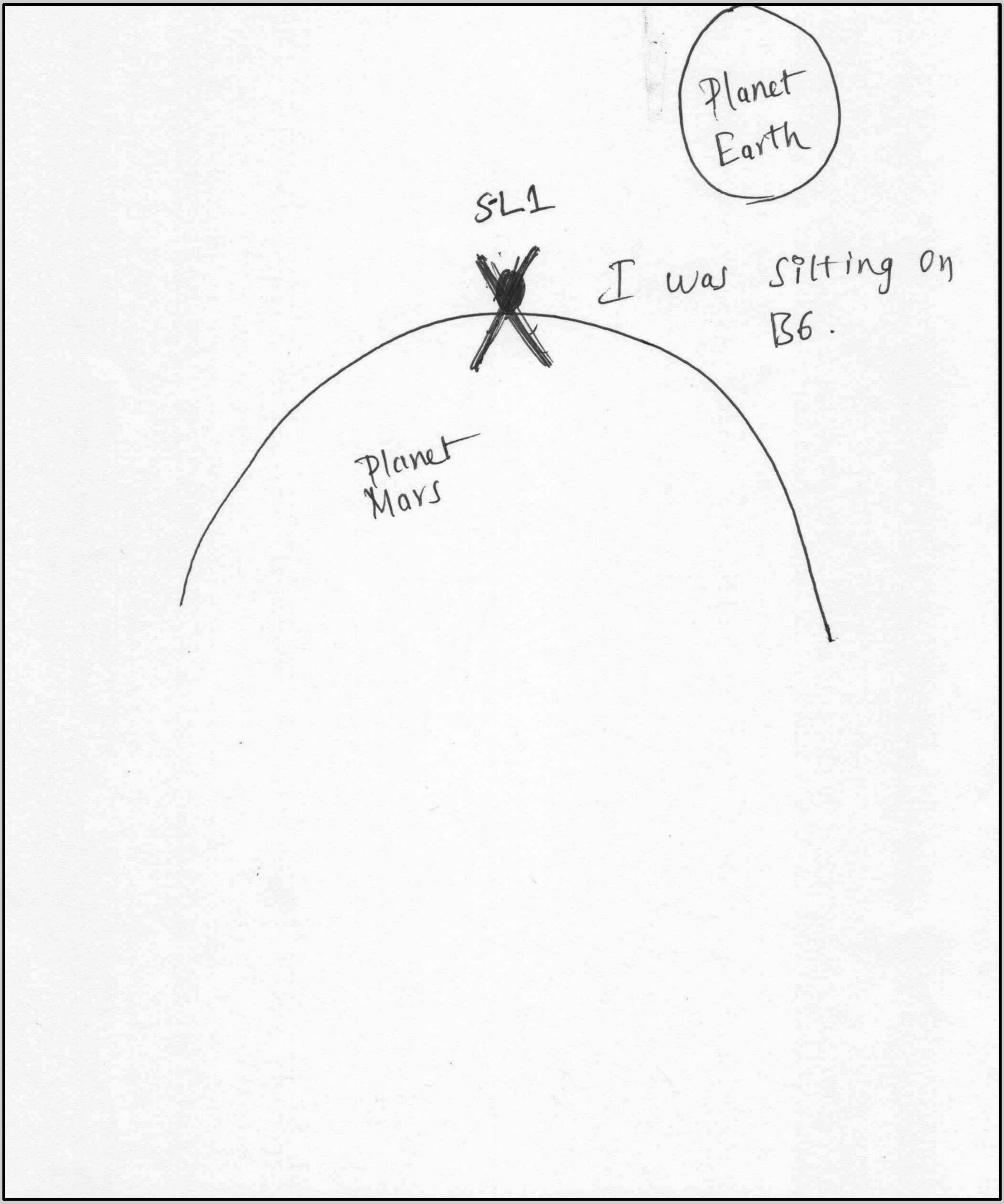


- B6

*Subject 28*

Sequence: part/space

3 NDE

- B6
- C2
- B11

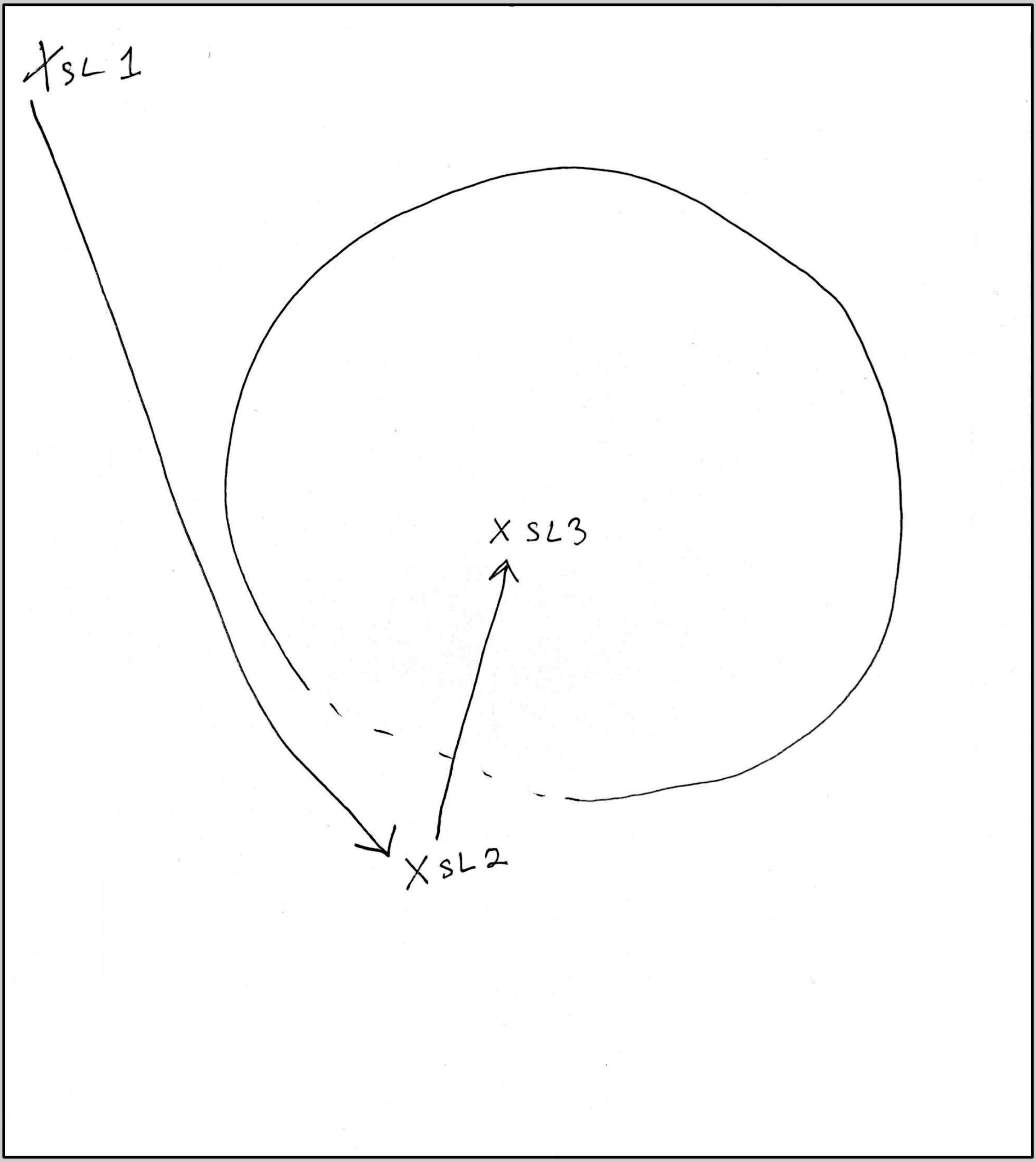


- B6

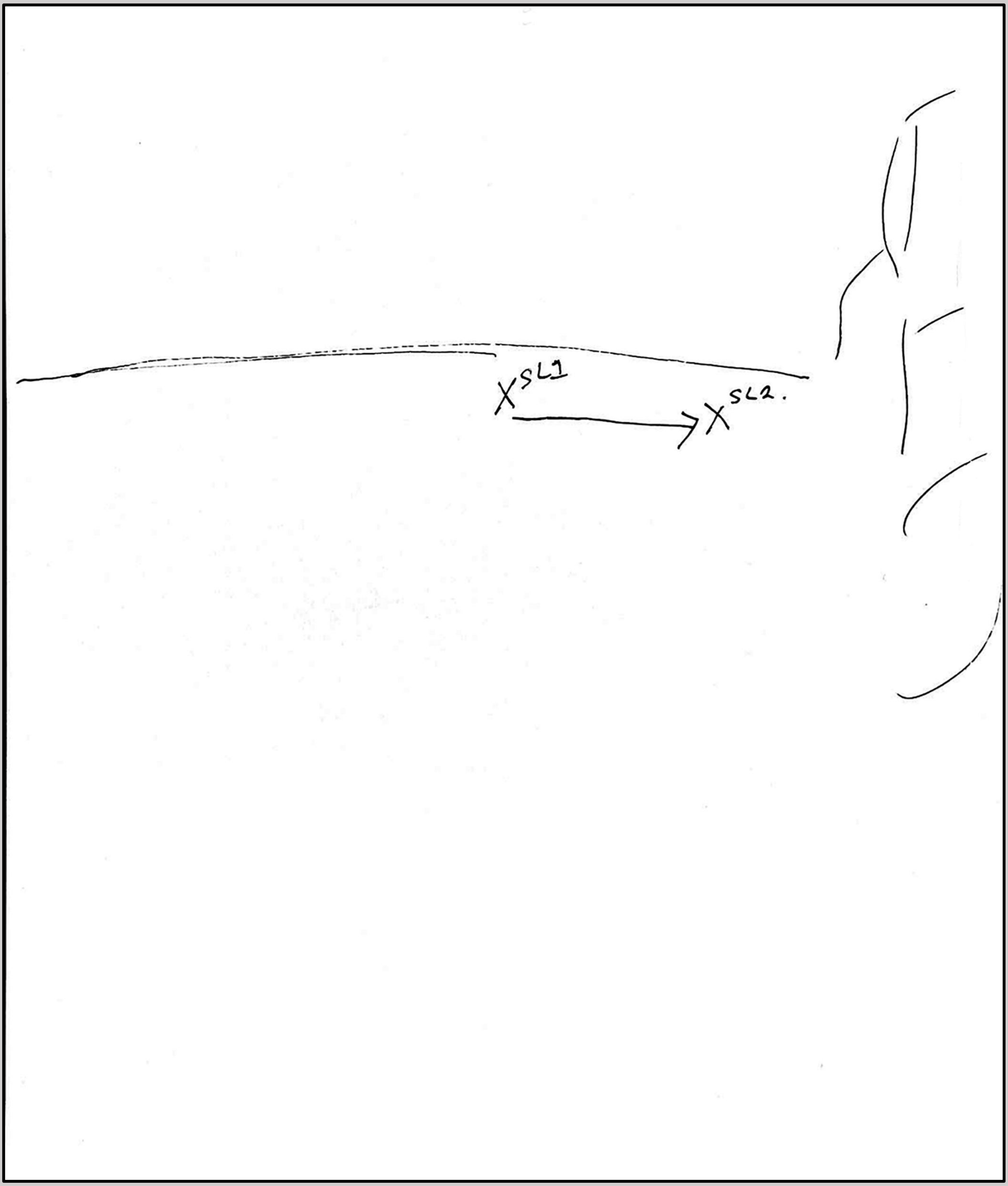


- C2

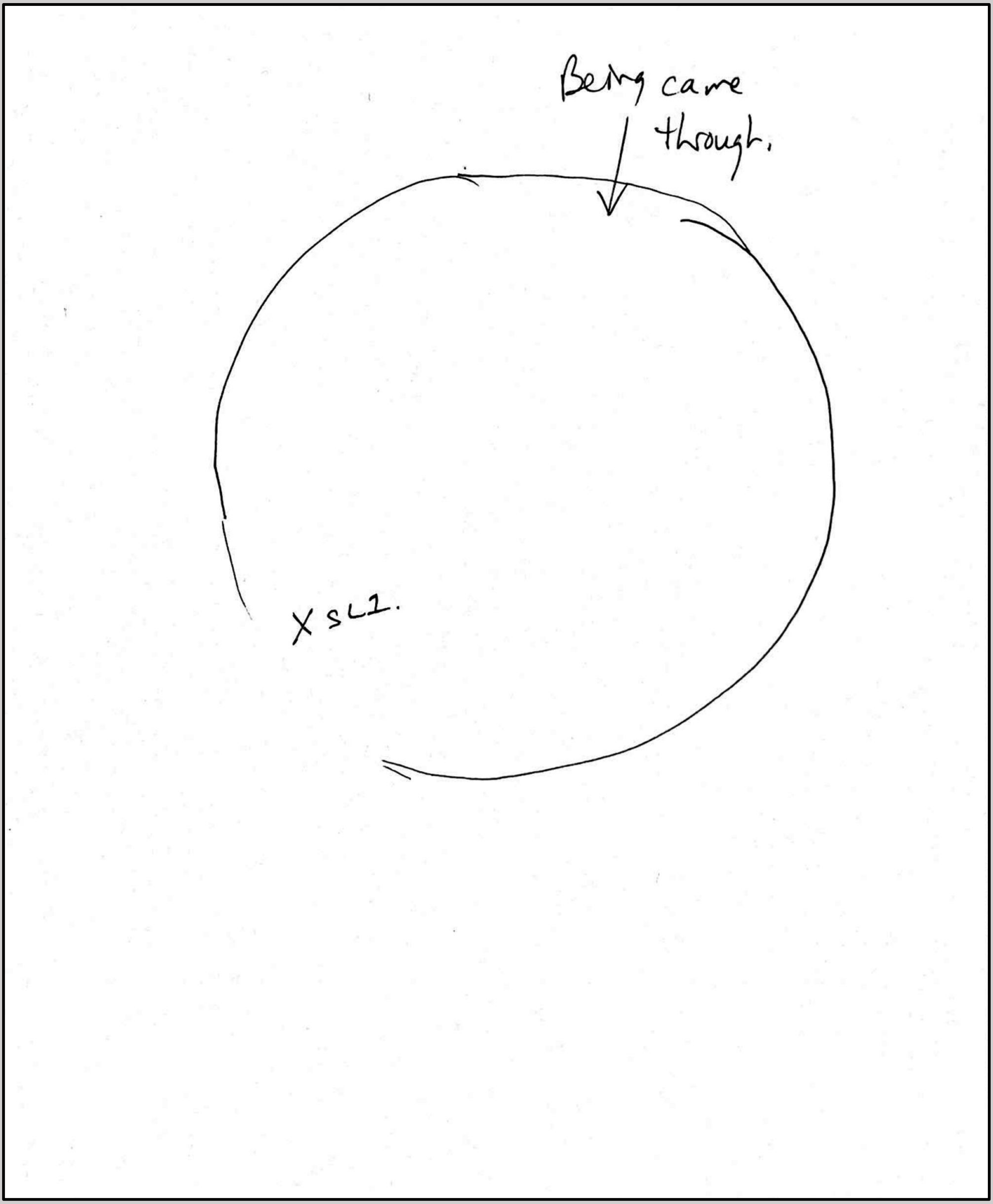


- B11

### *Subject 29*

Sequence: part/space

2 OBE + 3 NDE

- OBE Dissociative
- B9
- B11
- B12
- OBE Associative

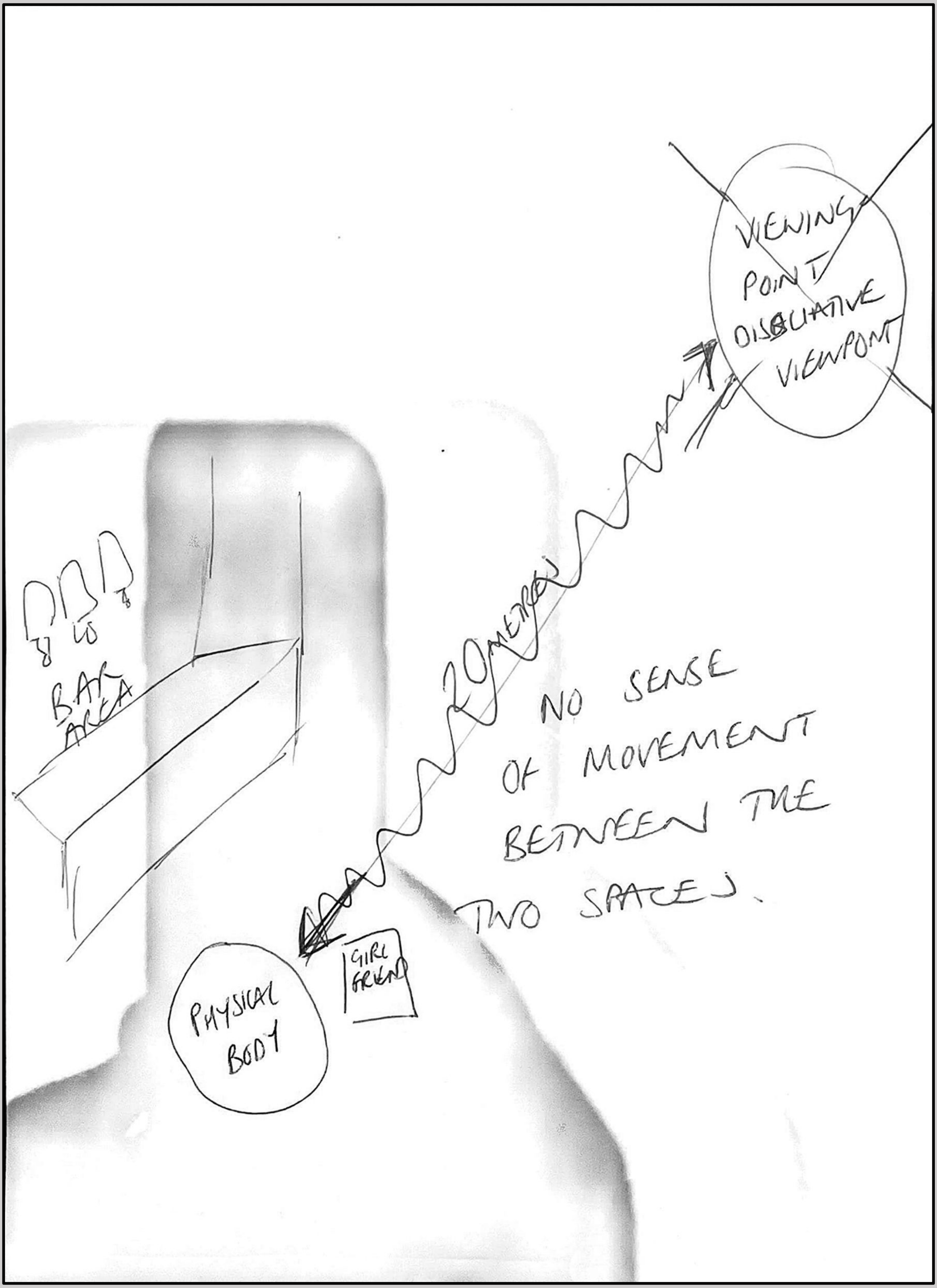


- OBE Dissociative

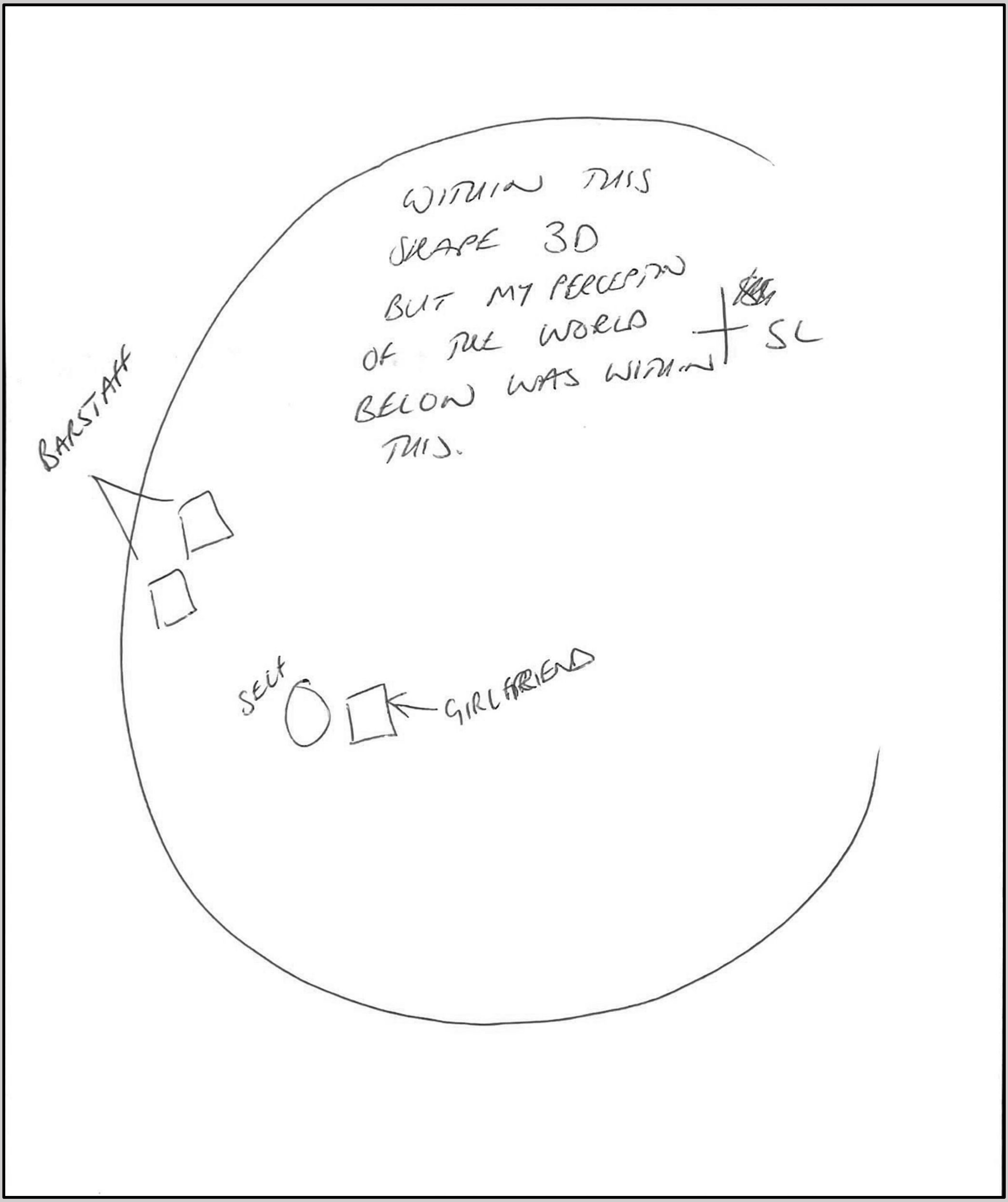

WITHIN THIS
SHAPE 3D
BUT MY PERCEPTION
OF THE WORLD
BELOW WAS WITHIN
THIS.
SL
BARSTAFF
SELF
GIRLFRIEND


• B9

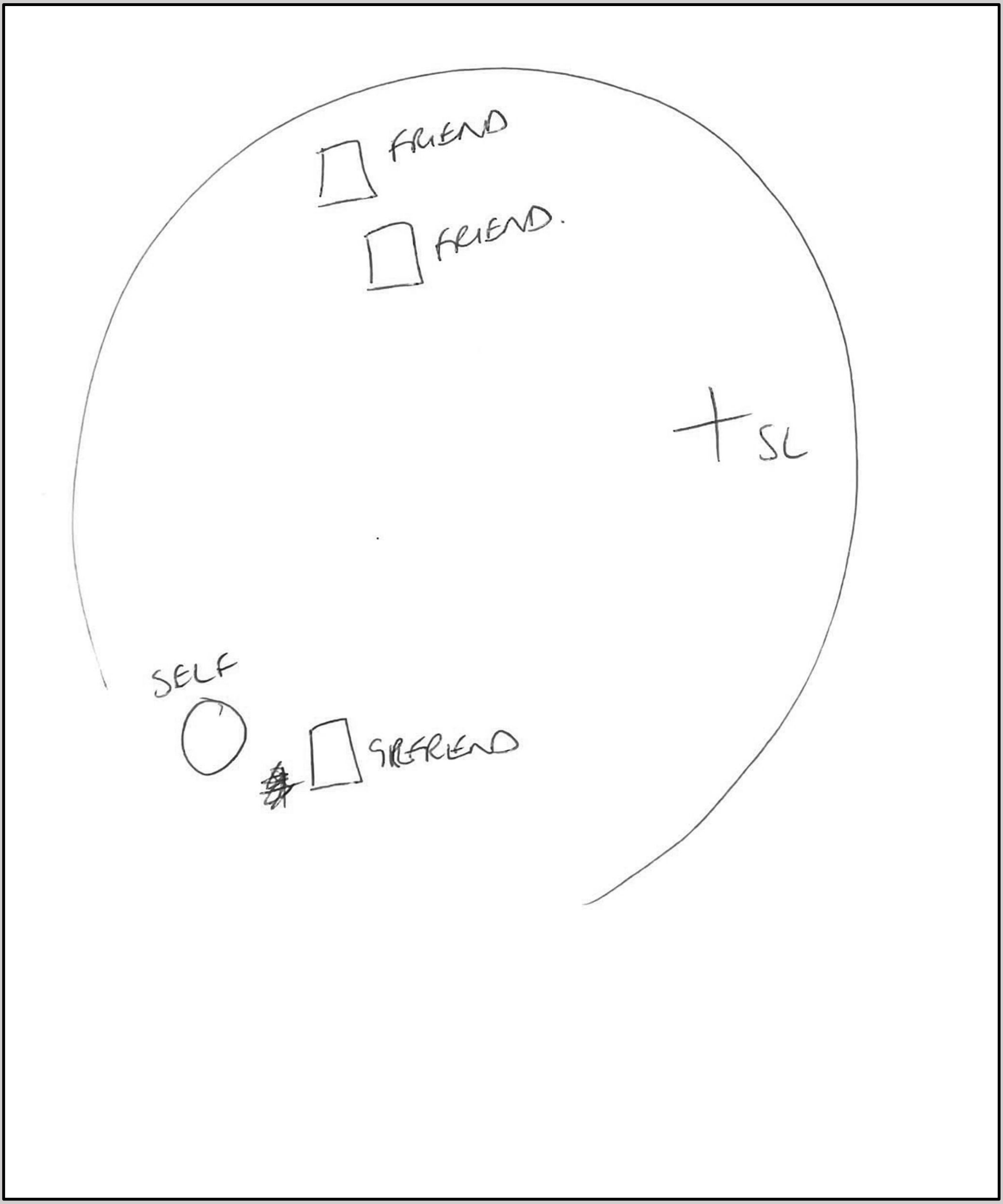


• B11

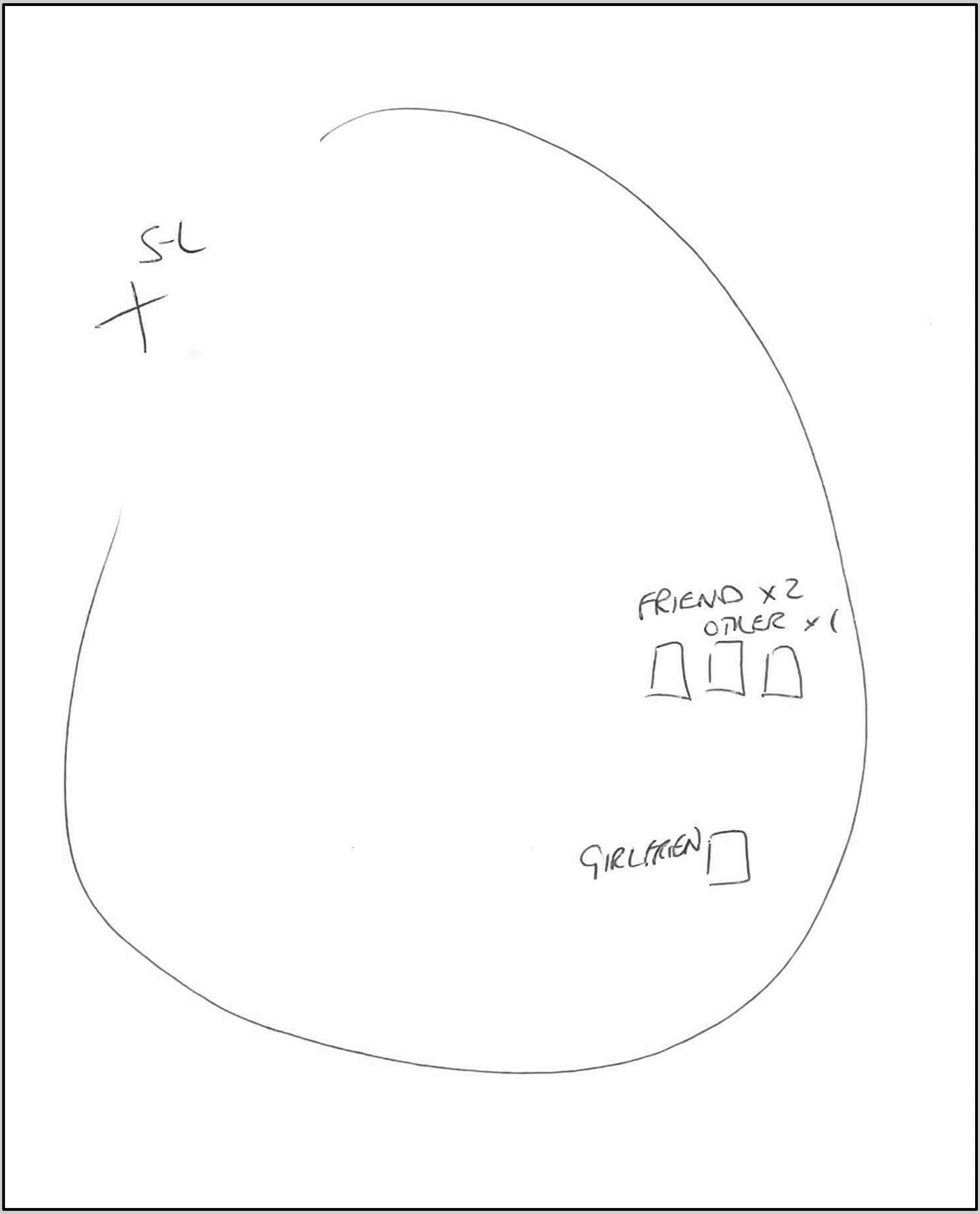


- B12

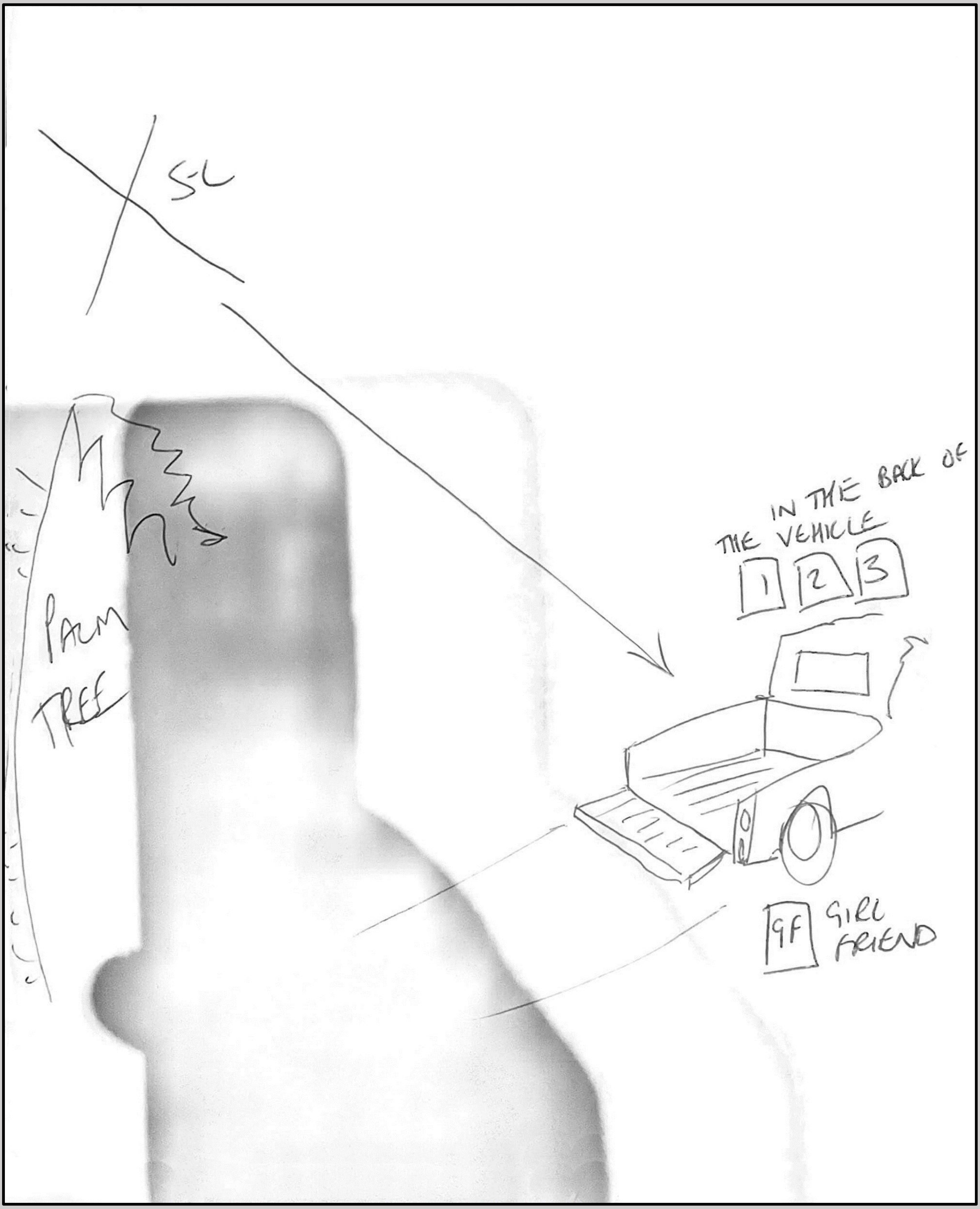


- OBE Associative

*Subject 30*

Sequence: part/space

2 OBE + 1 NDE

- OBE Dissociative
- C2
- OBE Associative

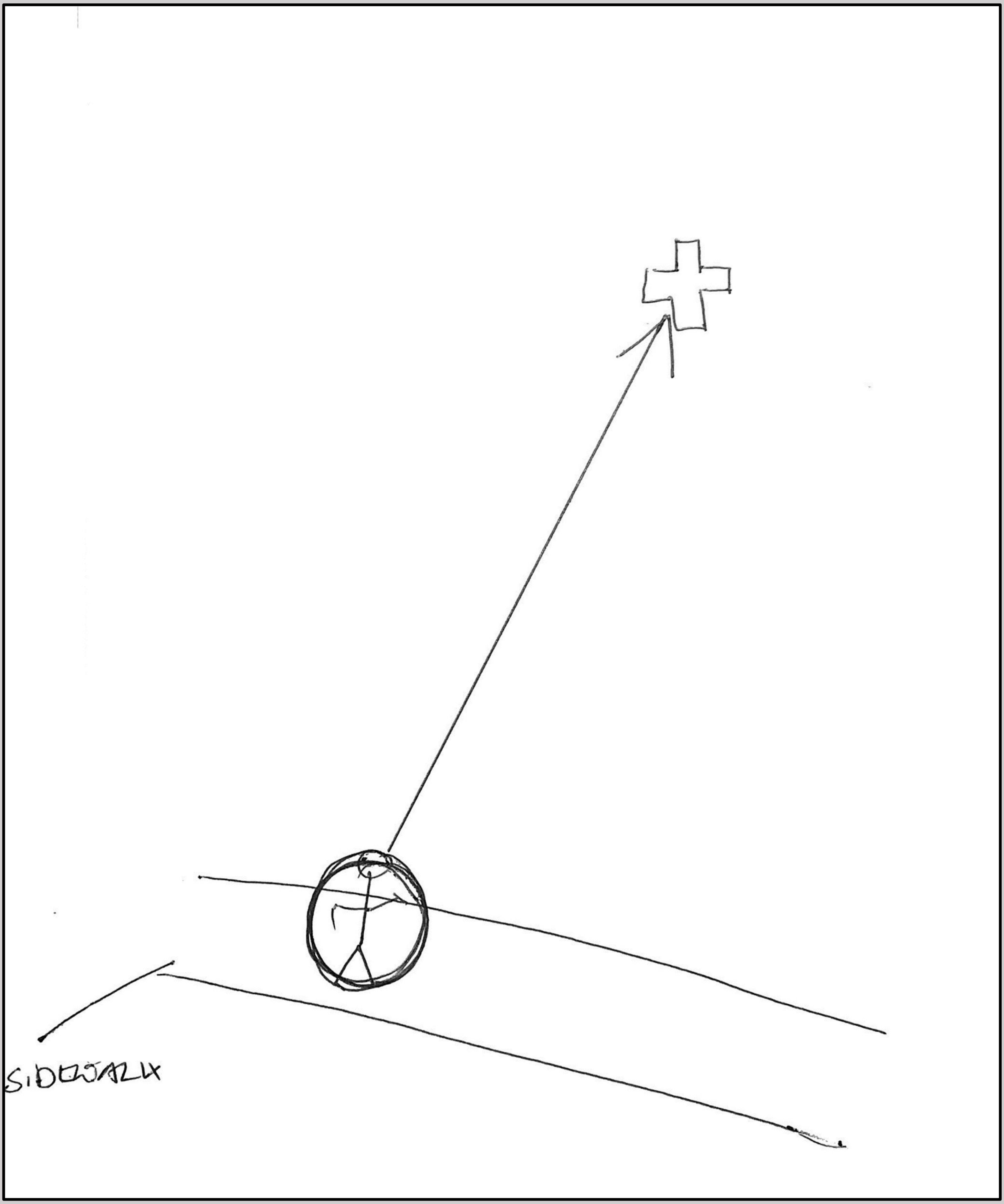


- OBE Dissociative

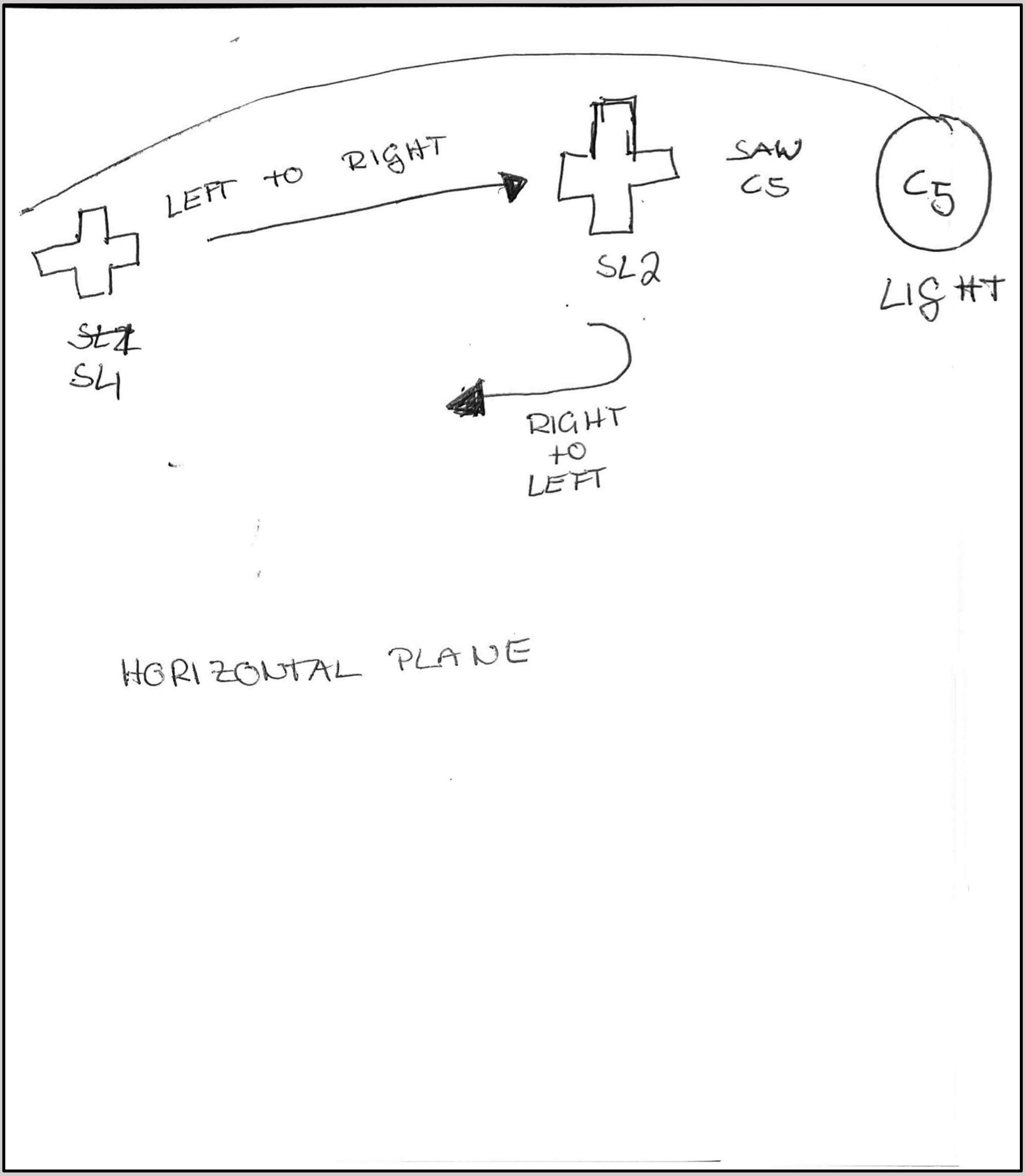

LEFT TO RIGHT
SAW C5
C5
SL2
LIGHT
~~SL1~~
SL1
RIGHT TO LEFT
HORIZONTAL PLANE


- C2

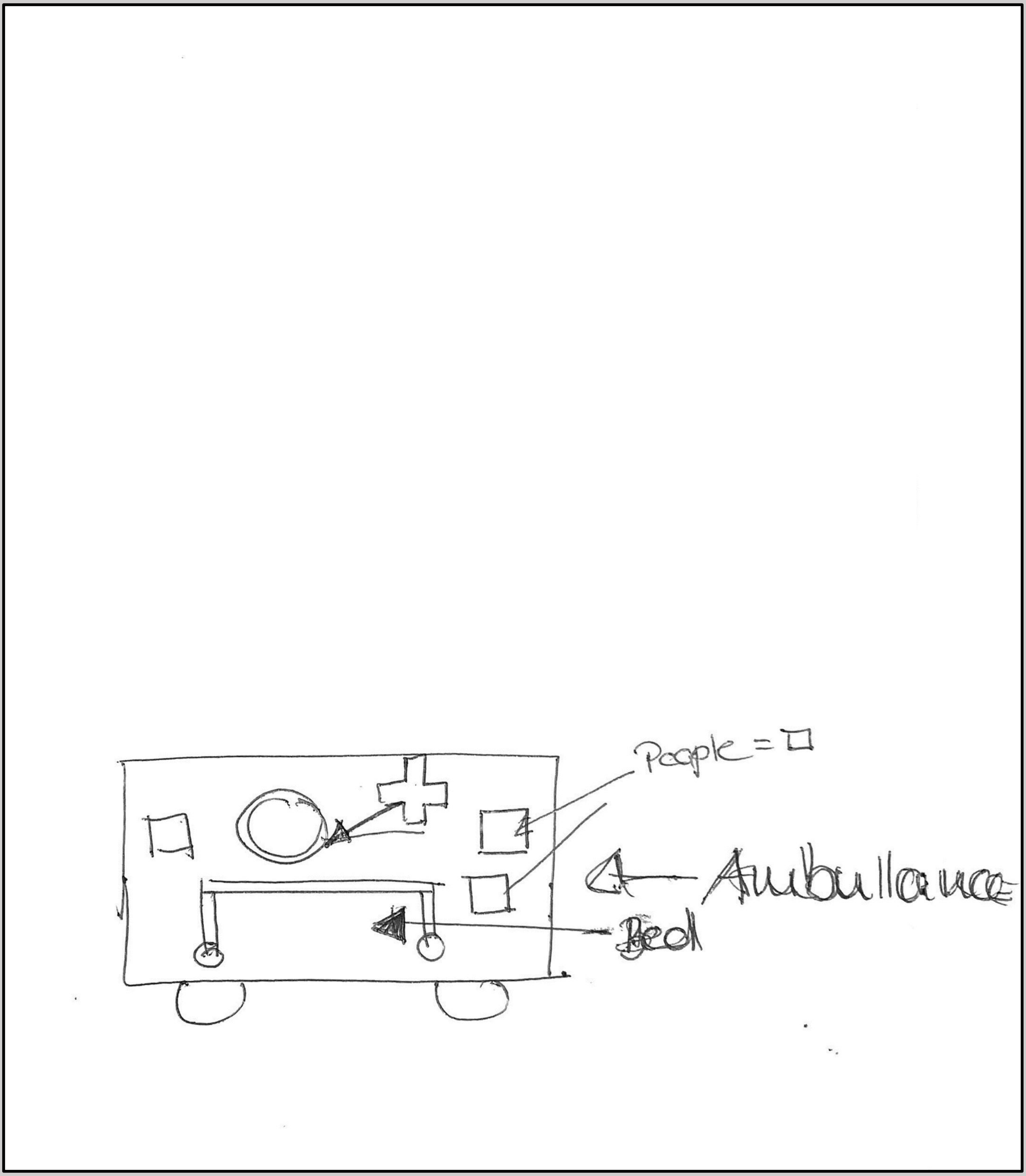


- OBE Associative

### *Subject 31*

Sequence: part/space

1 NDE

- C2

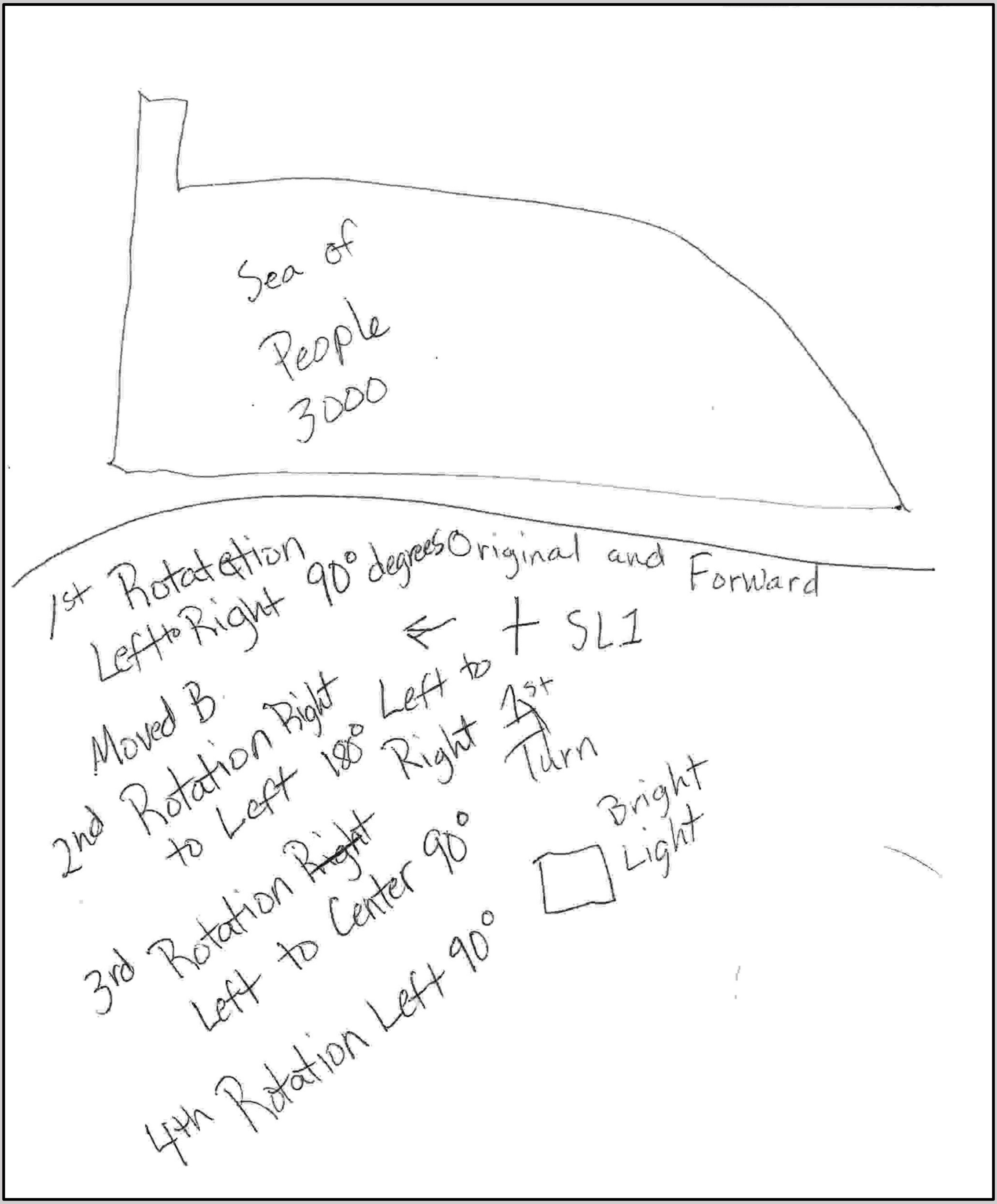

Sea of People 3000
1st Rotation Left to Right 90° degrees
Original and Forward
← + SL1
Moved B
2nd Rotation Right to Left 180°
Left to Right 1st Turn
3rd Rotation ~~Right~~ Left to Center 90°
Bright Light
4th Rotation Left 90°


• C2

### *Subject 32*

Sequence: part/space

2 NDE

- C2
- A9

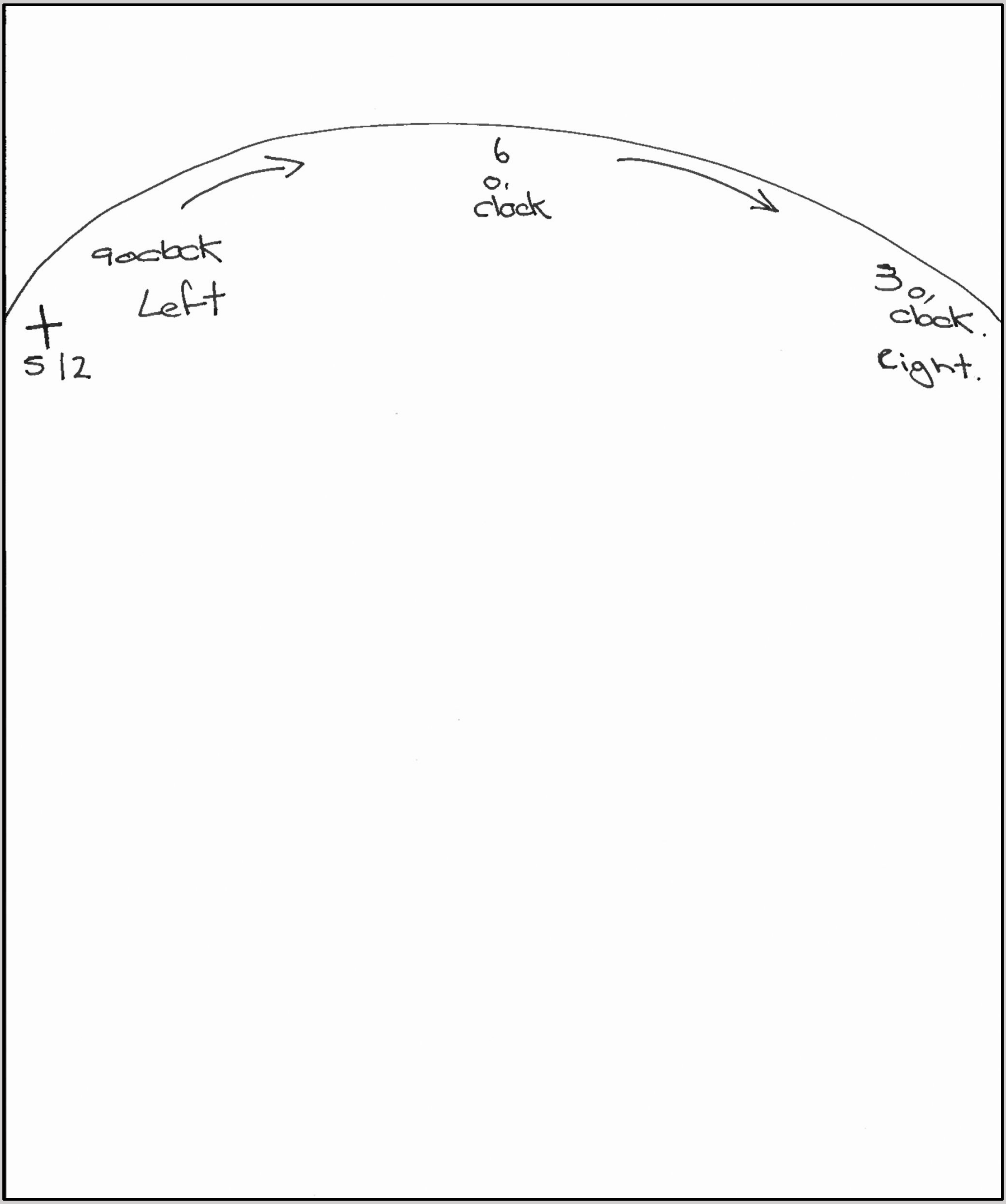


- C2

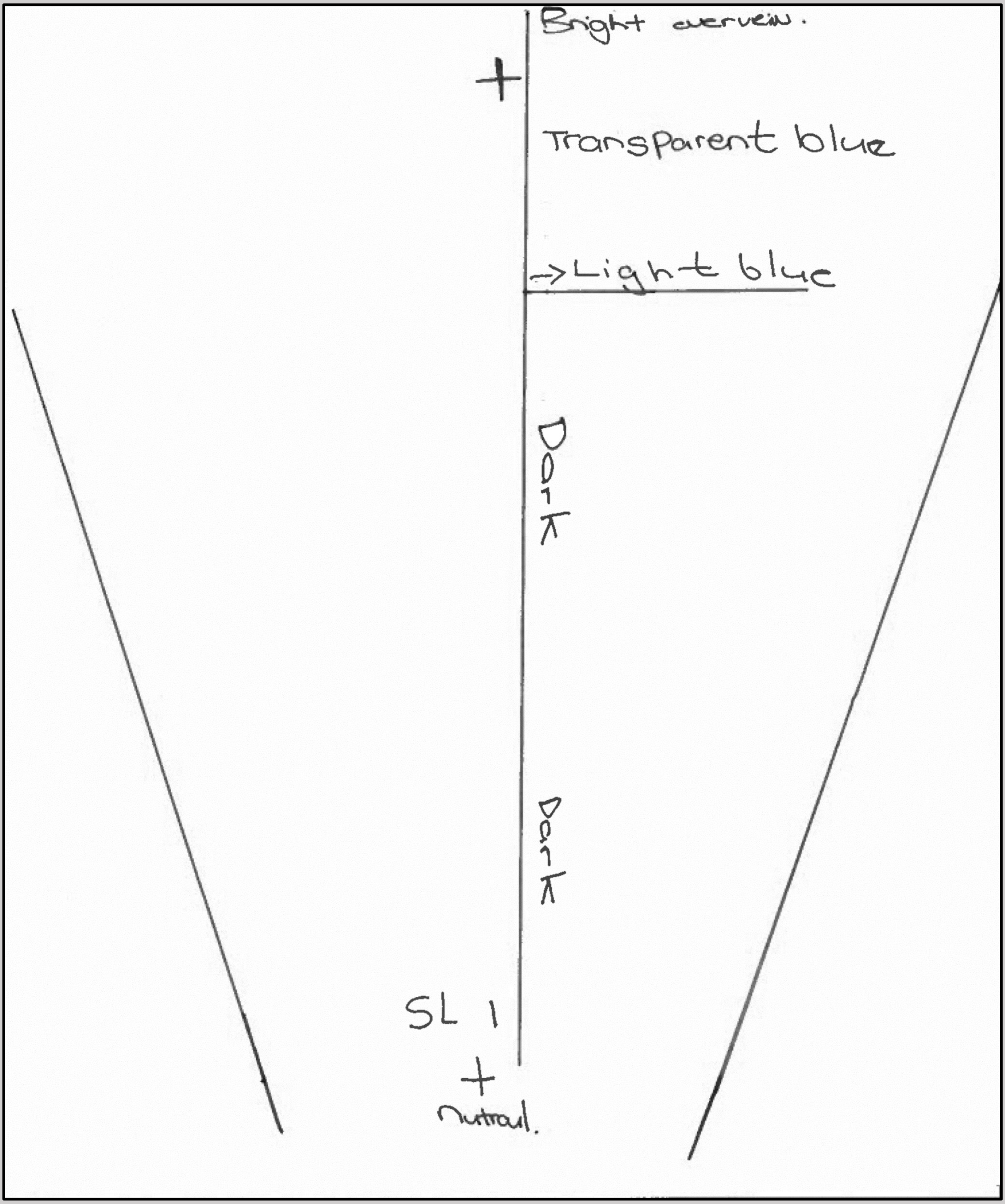

Bright overvein.
+
Transparent blue
→ Light blue
Dark
Dark
SL 1
+
Nutral.


• A9

### *Subject 33*

Sequence: part/space

2 OBE + 1 NDE

- OBE Dissociative
- C2
- OBE Associative

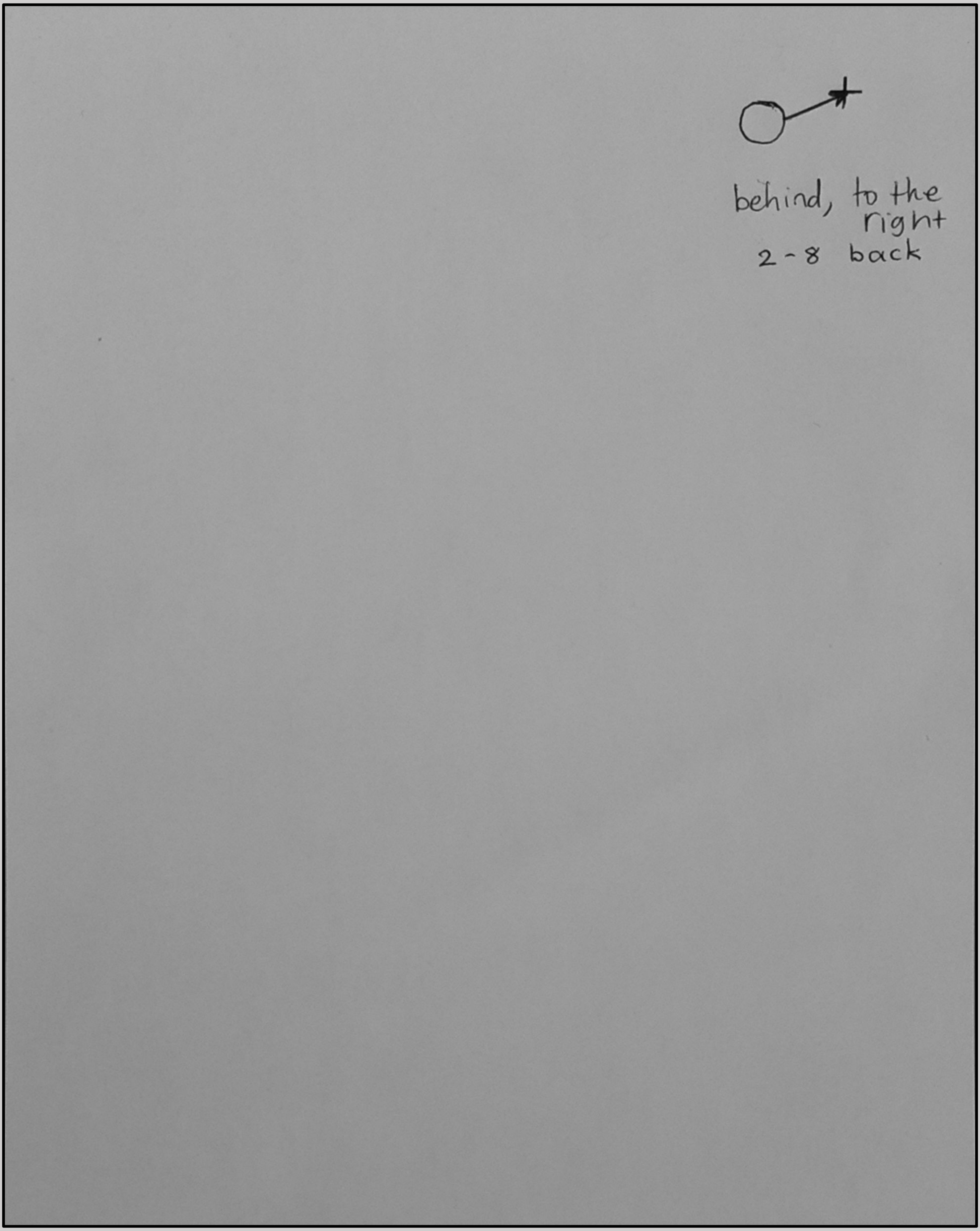


- OBE Dissociative

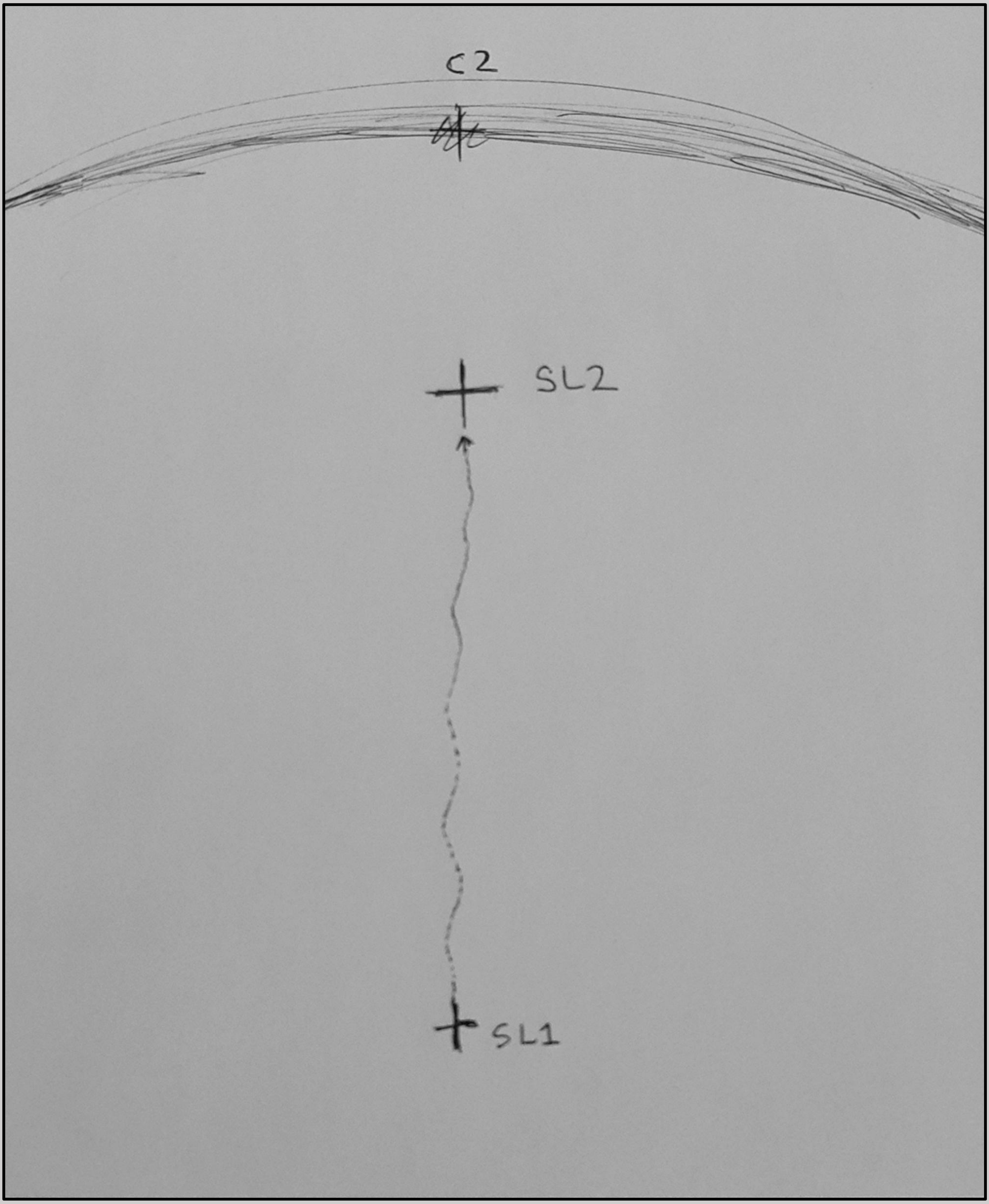


- C2

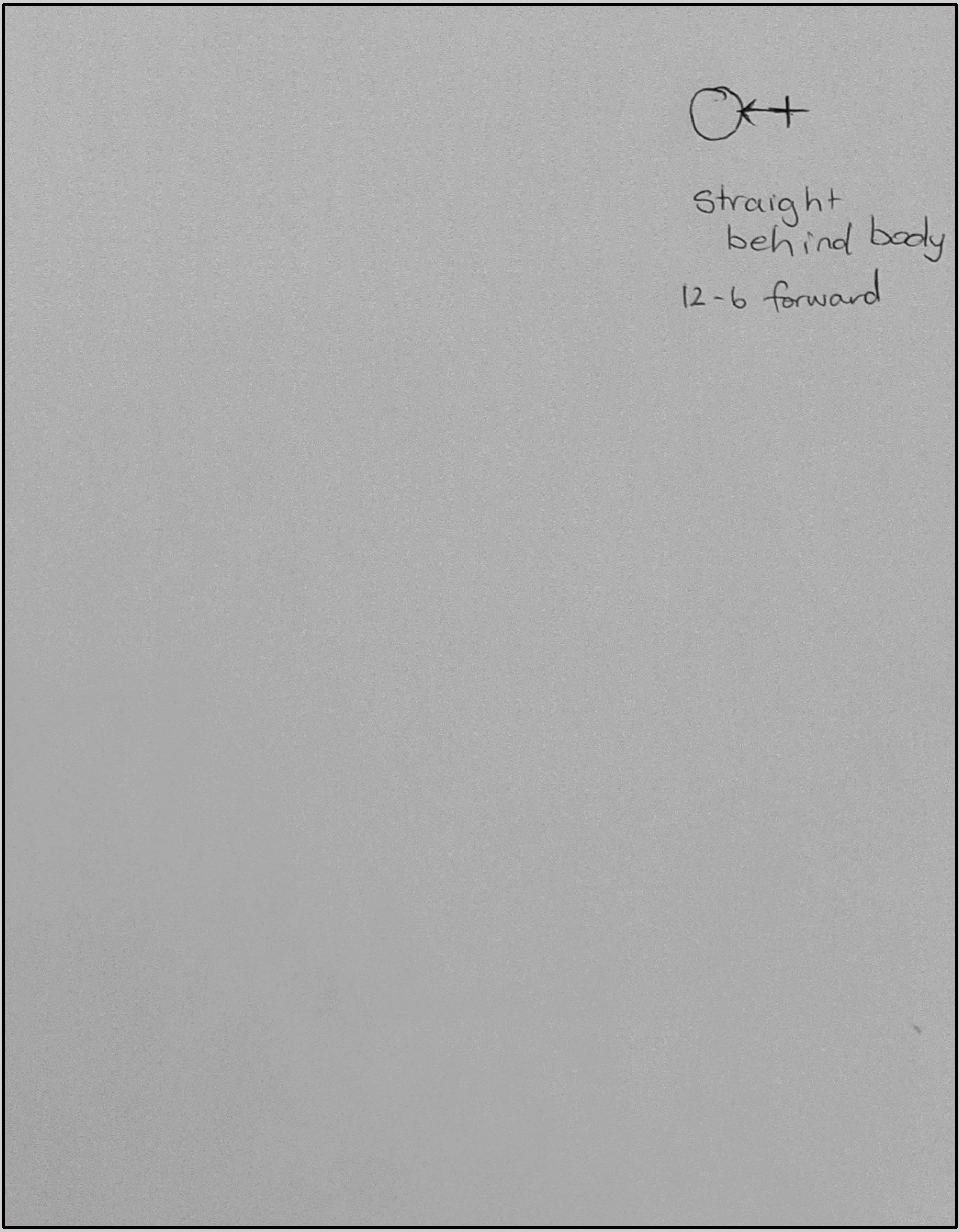


- OBE Associative

### *Subject 34*

Sequence: part/space

2 OBE + 1 NDE

OBE Dissociative

- C2
- OBE Associative

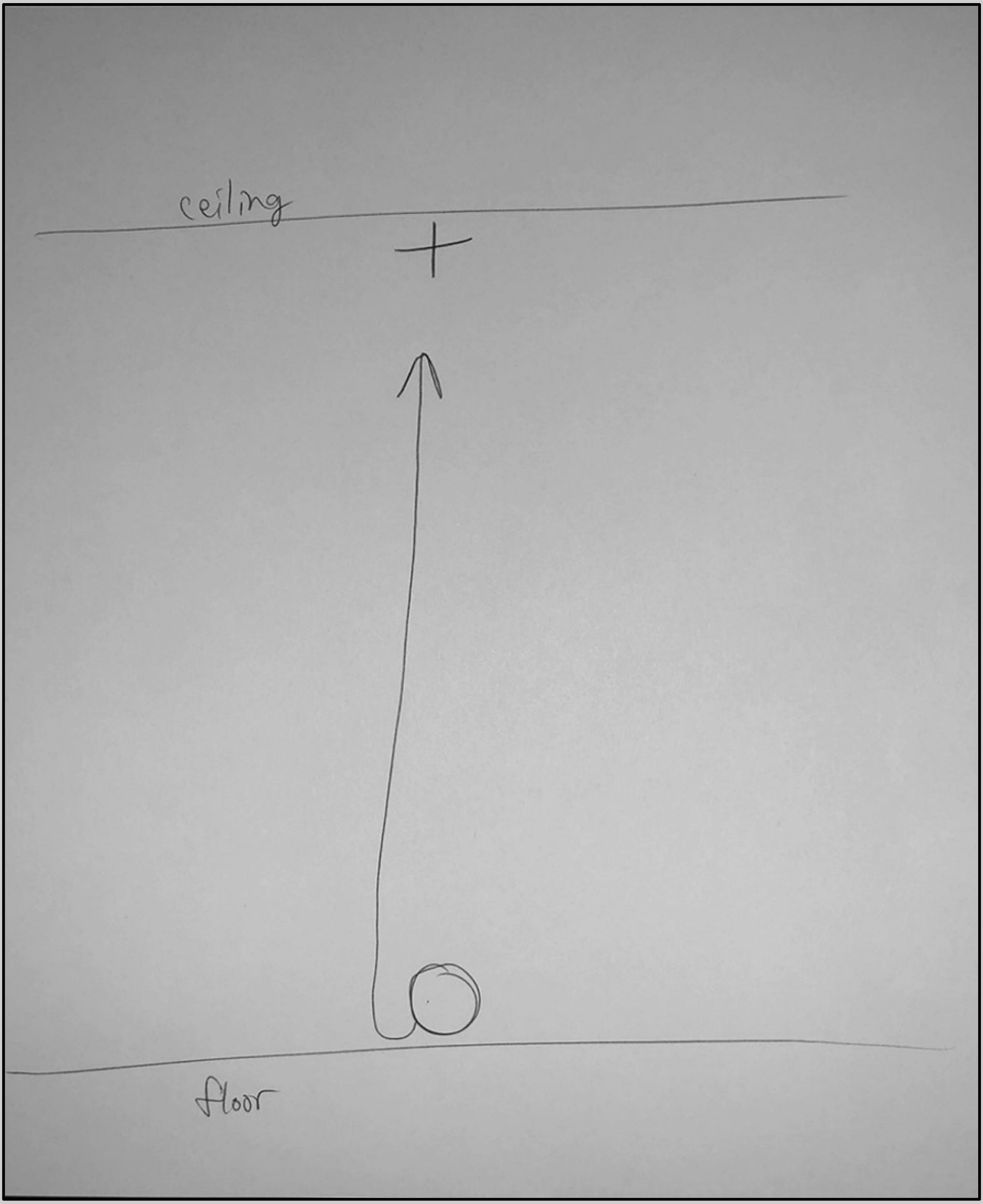


- OBE Dissociative

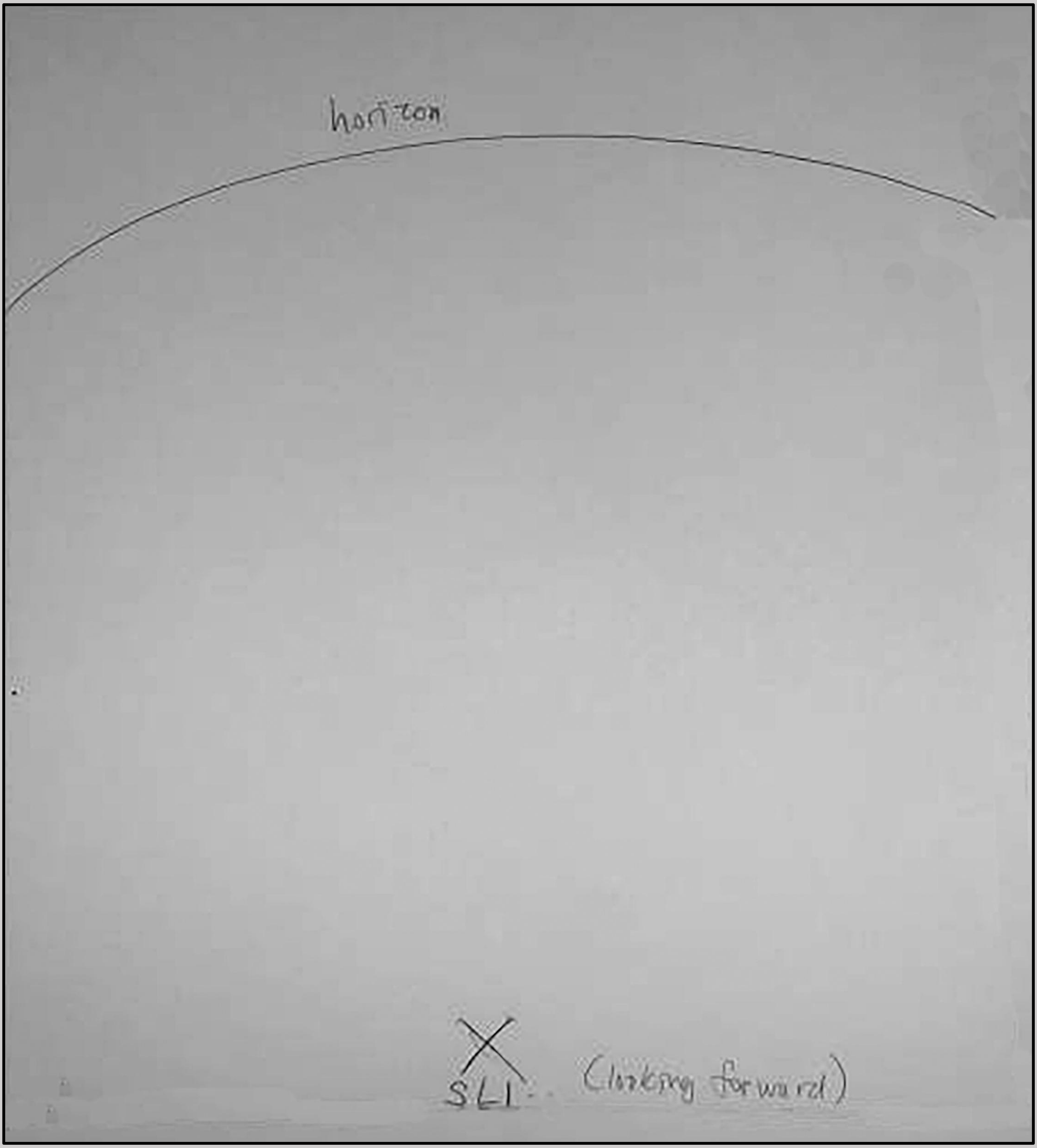


- C2

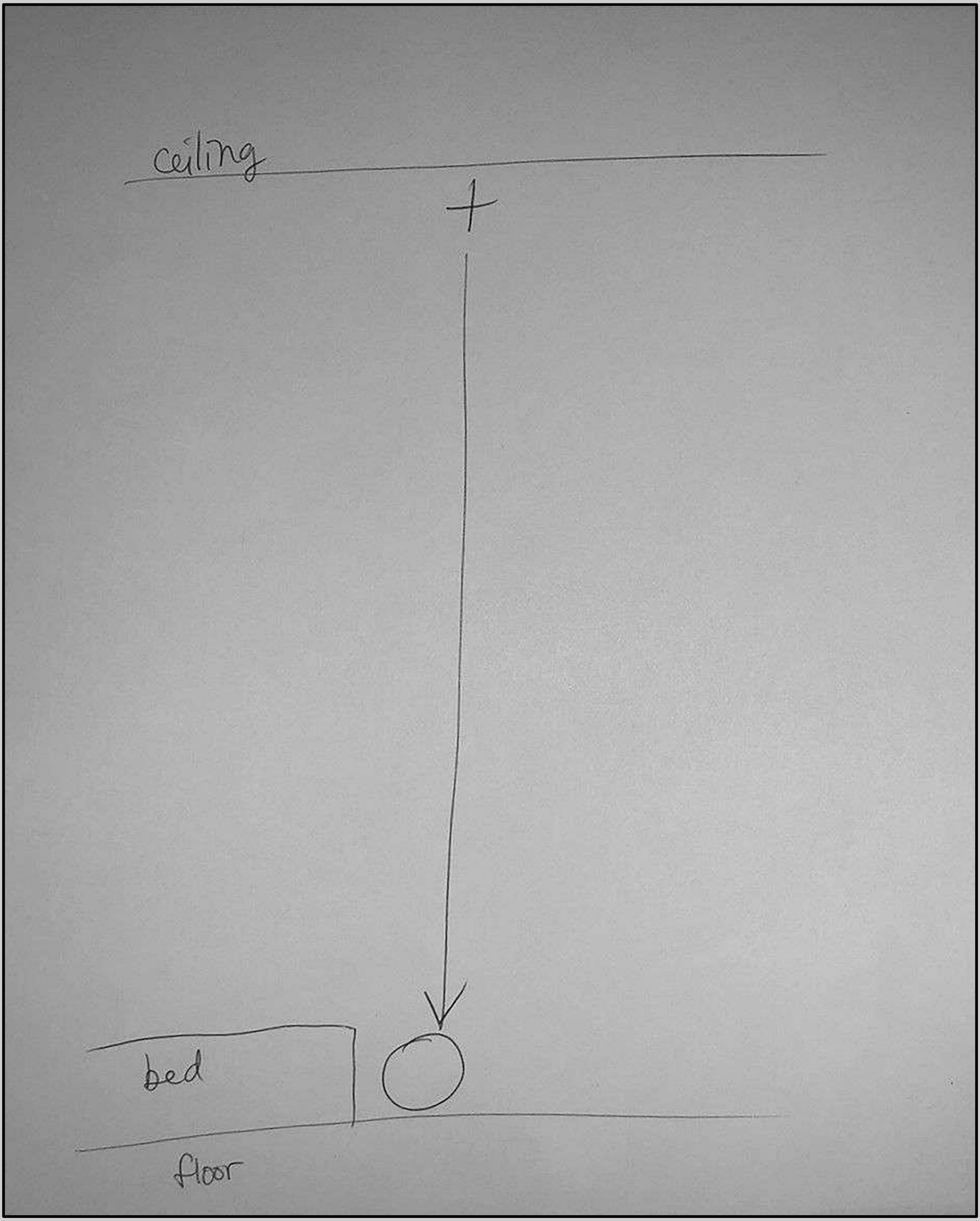


- OBE Associative

### *Subject 35*

Sequence: part/space

1 NDE

- C2

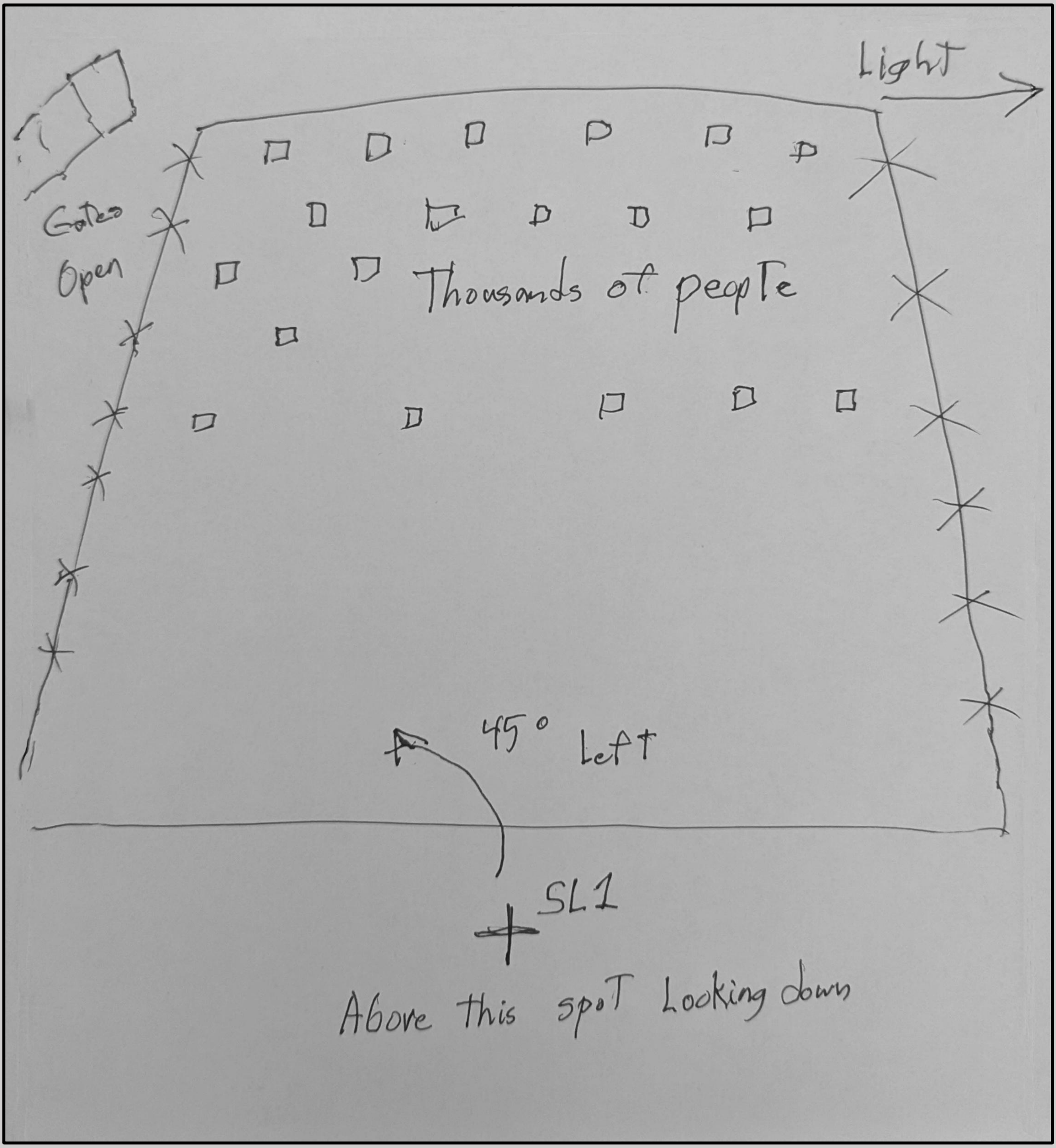


Light
Gates Open
Thousands of people
45° Left
SL1
Above this spot Looking down


- C2

*Subject 36*

Sequence: part/space

1 NDE

- C2

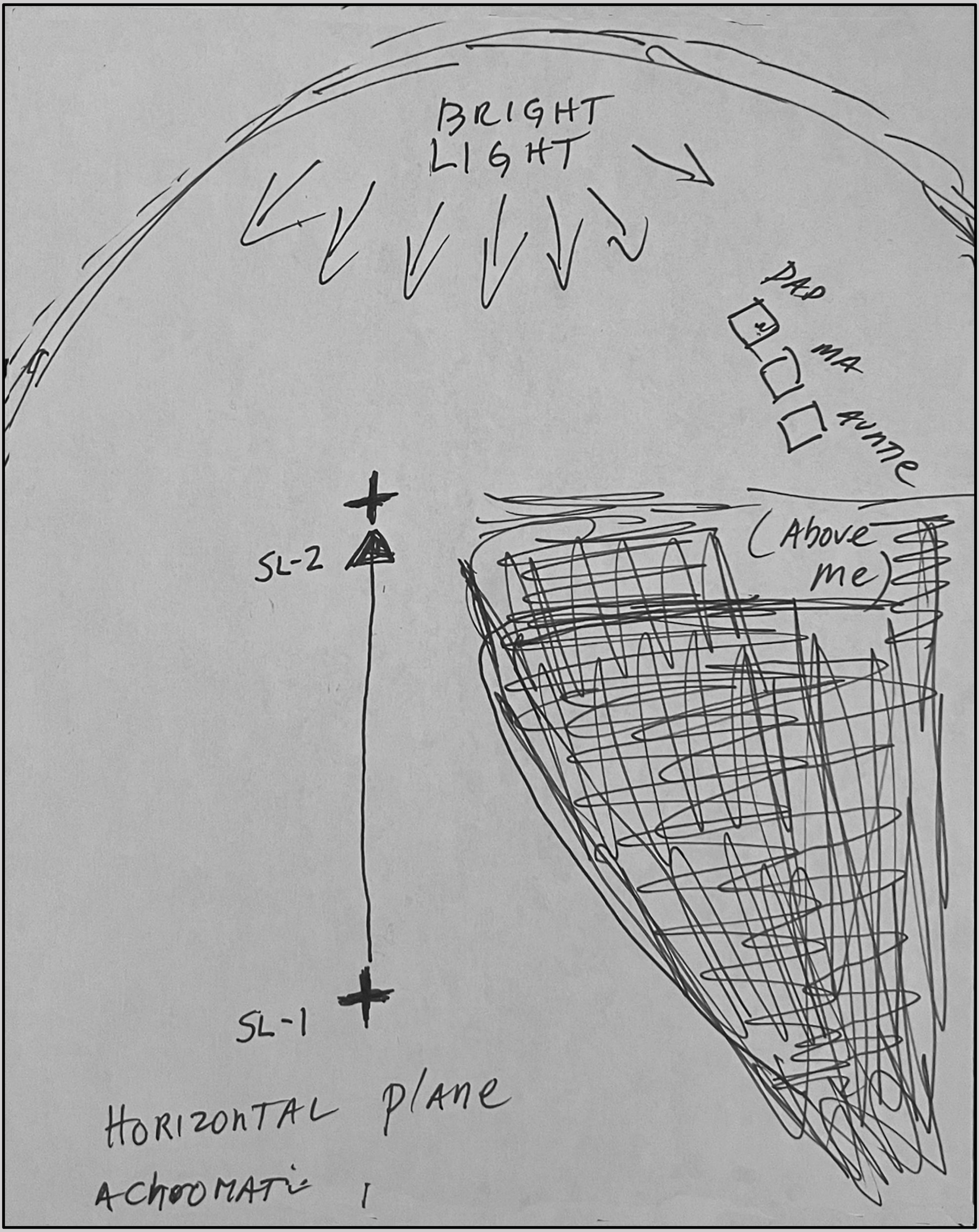

BRIGHT LIGHT
DAD
MA
AUNTIE
(Above me)
SL-2
SL-1
HORIZONTAL plane
AChROMATic 1


- C2

### *Subject 37*

Sequence: part/space

1 OBE + 1 NDE

- OBE Dissociative
- C3

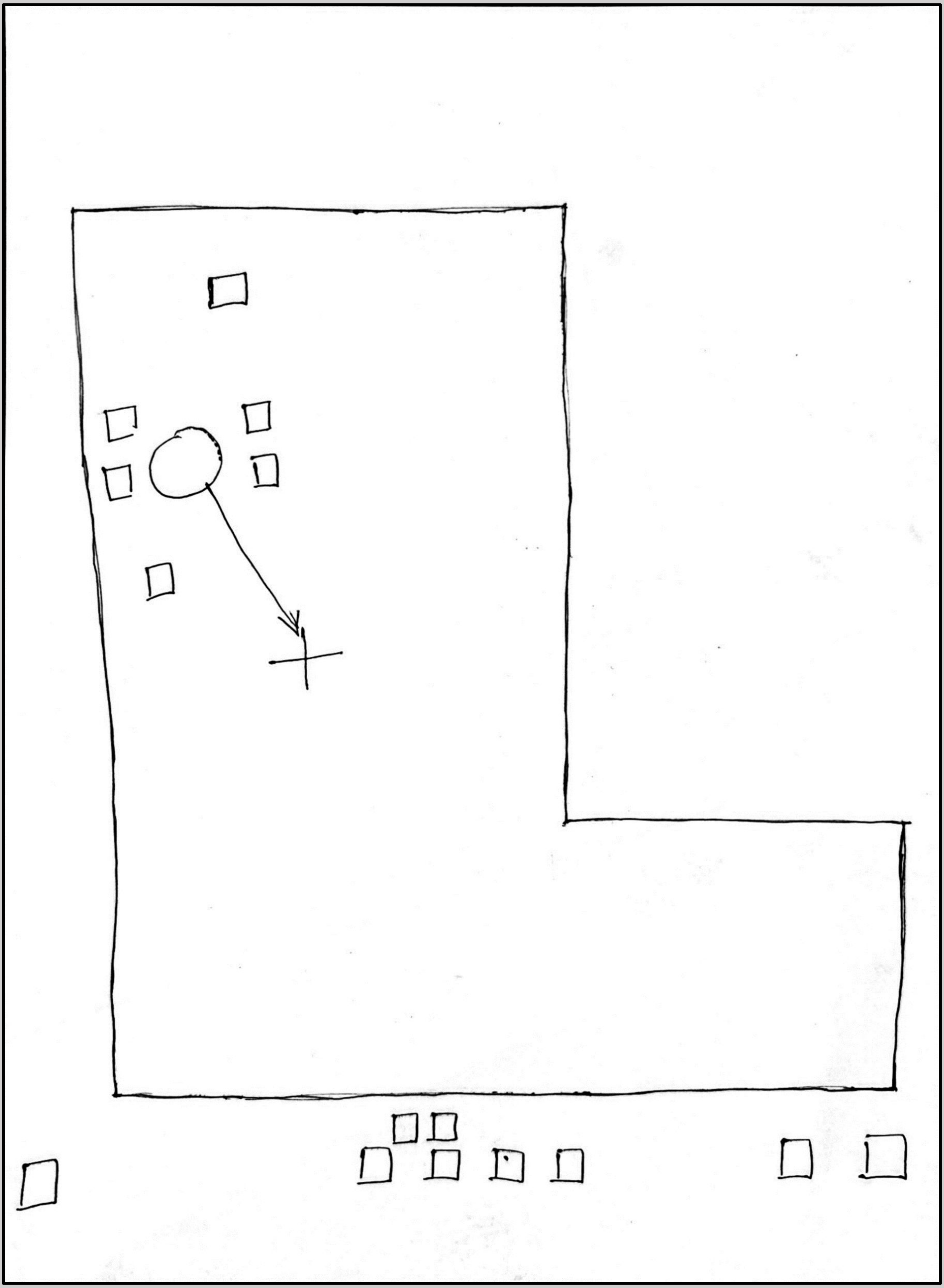

- OBE Dissociative

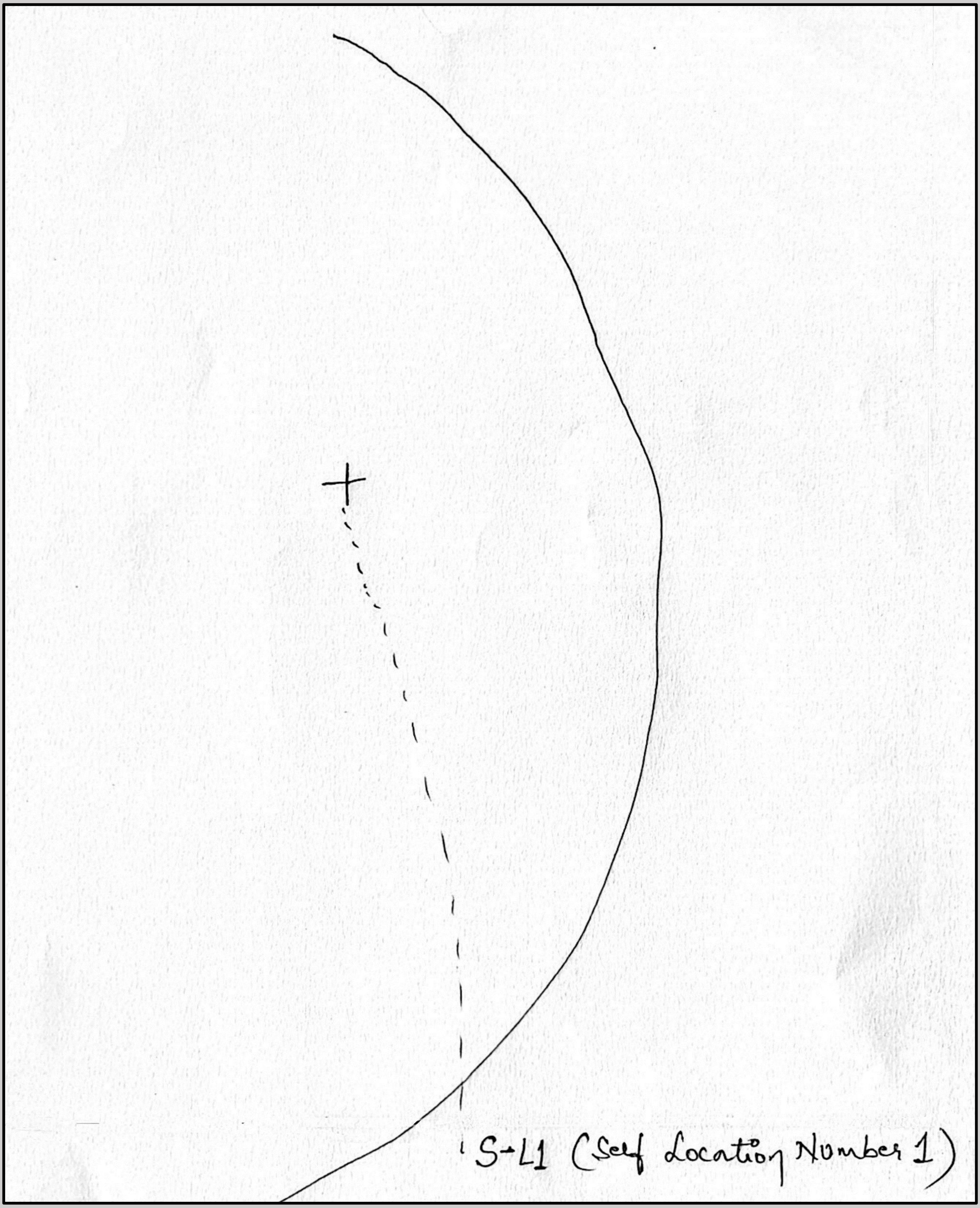


- C3

### *Subject 38*

Sequence: part/space

1 NDE

- C4

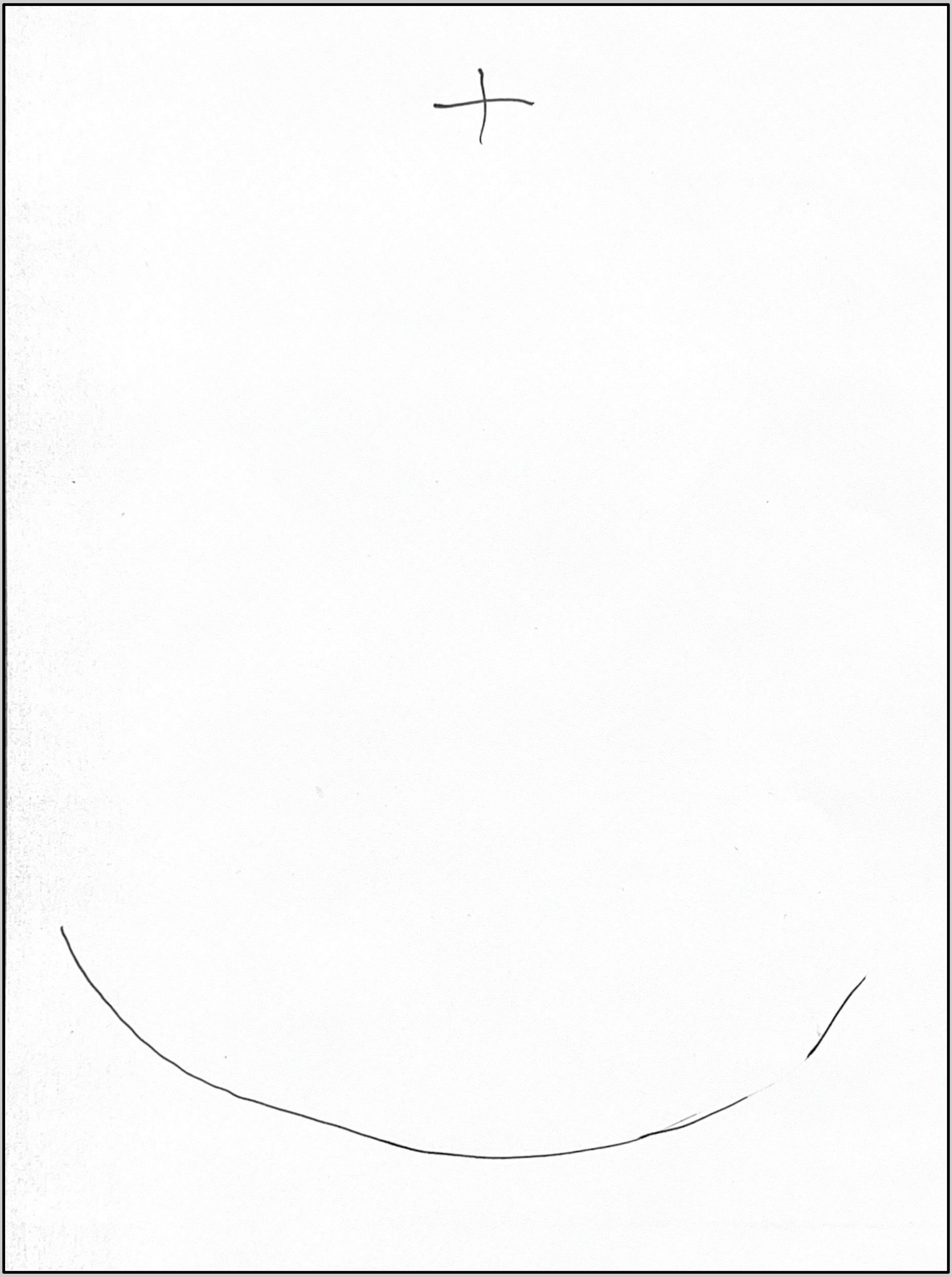

• C4

### *Subject 39*

Sequence: part/space

2 OBE + 1 NDE

- OBE Dissociative
- C5
- OBE Associative

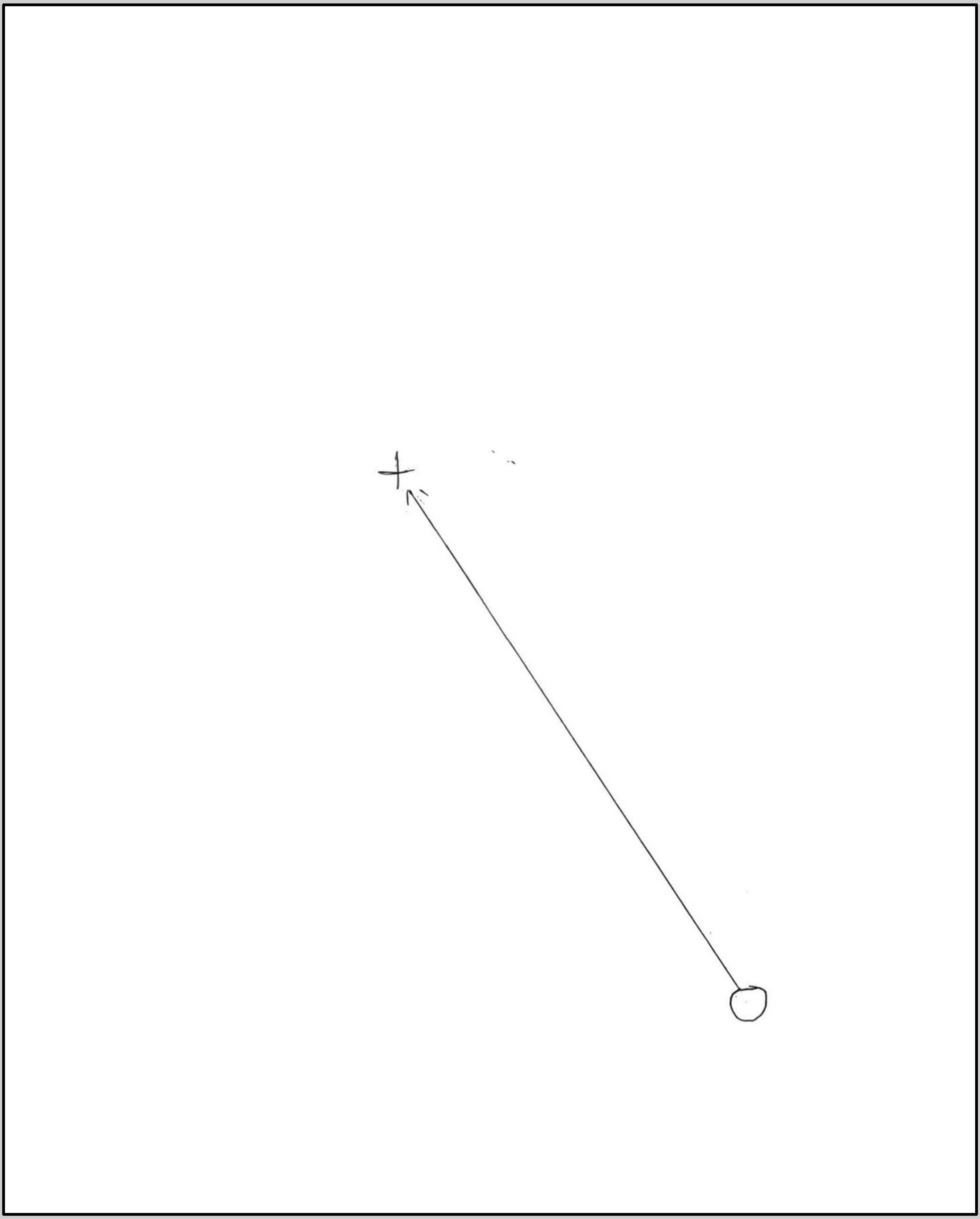

- OBE Dissociative

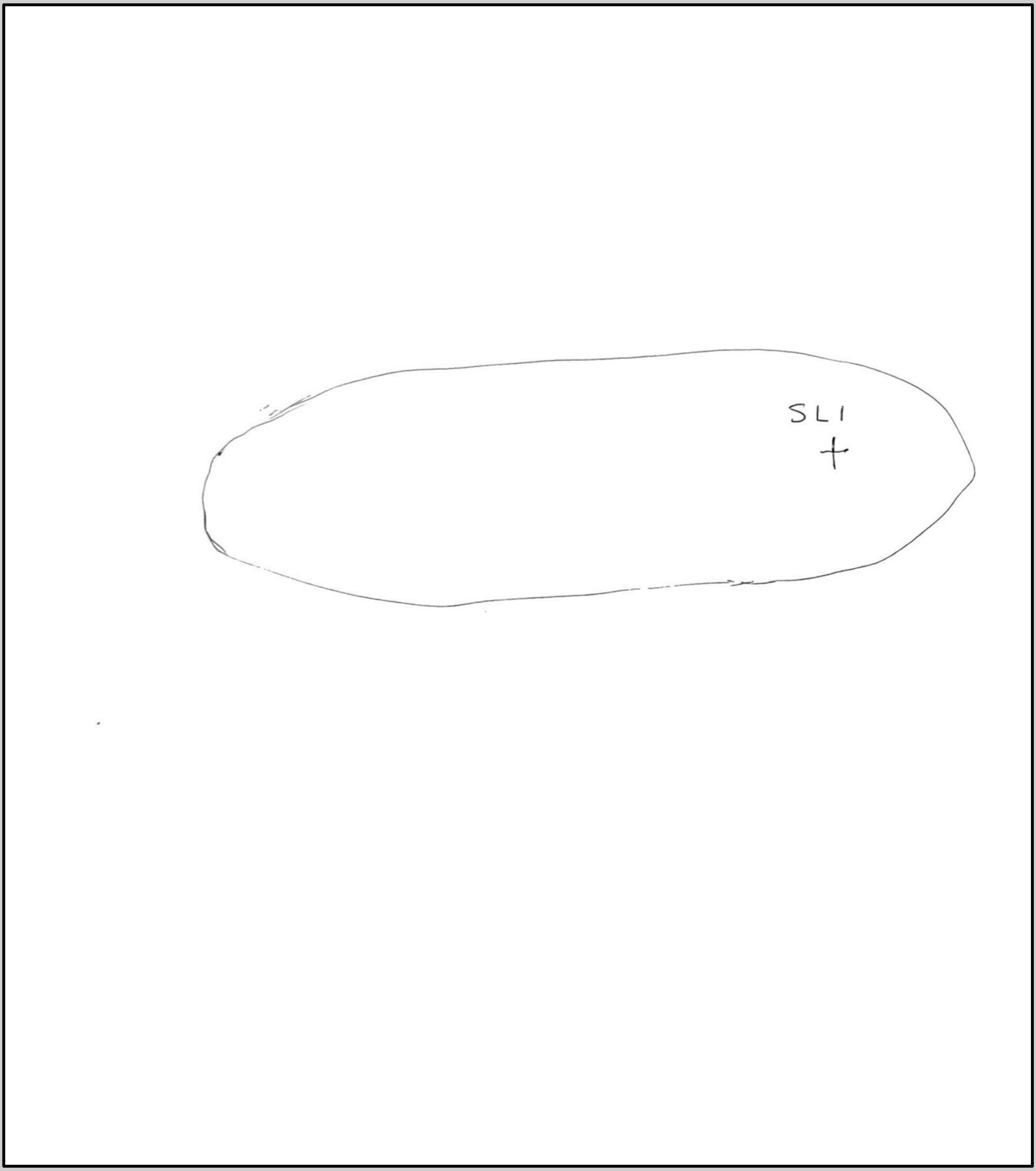


- C5

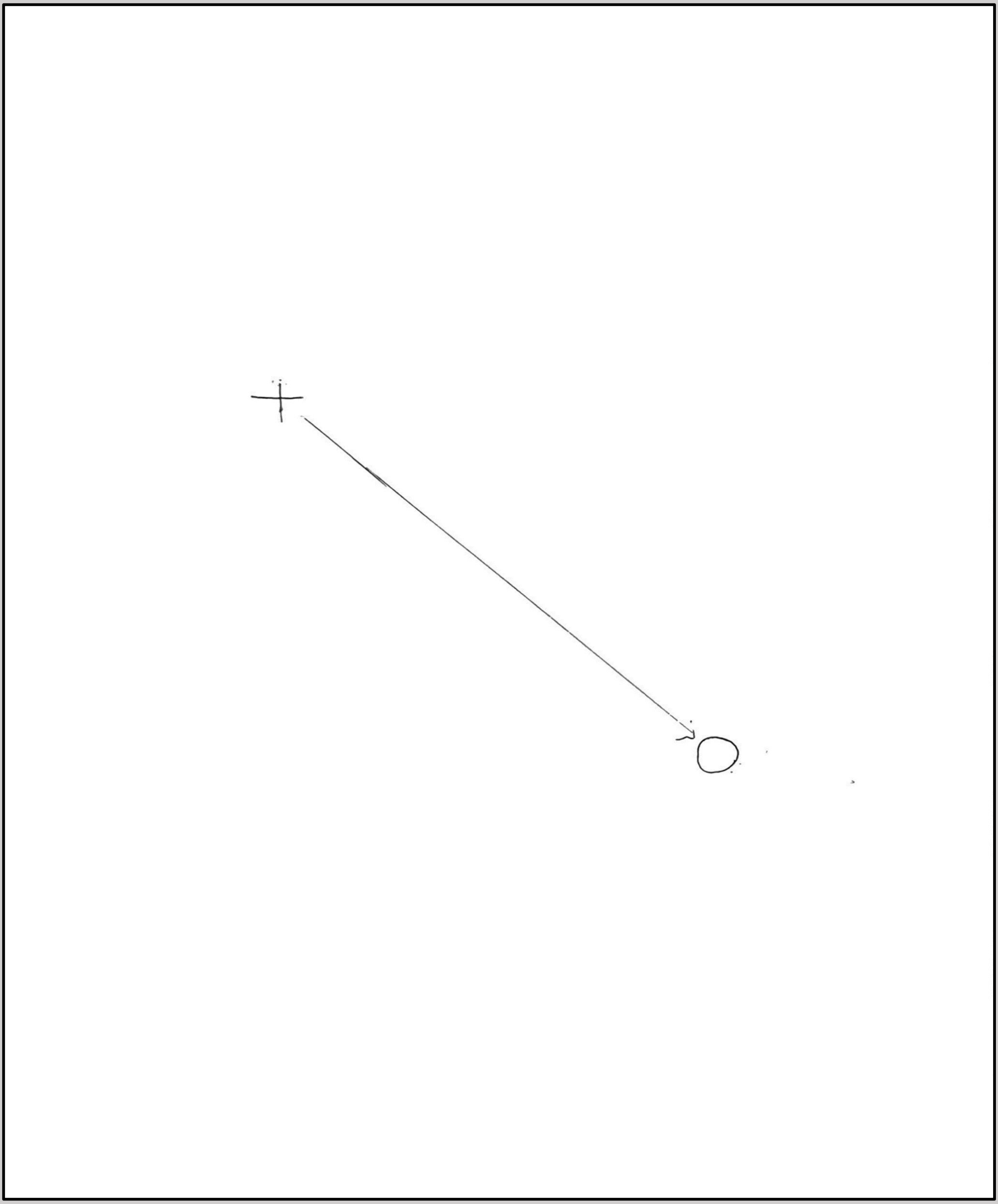

- OBE Associative

### *Subject 40*

Sequence: part/space

1 OBE + 1 NDE

- C5
- OBE Associative

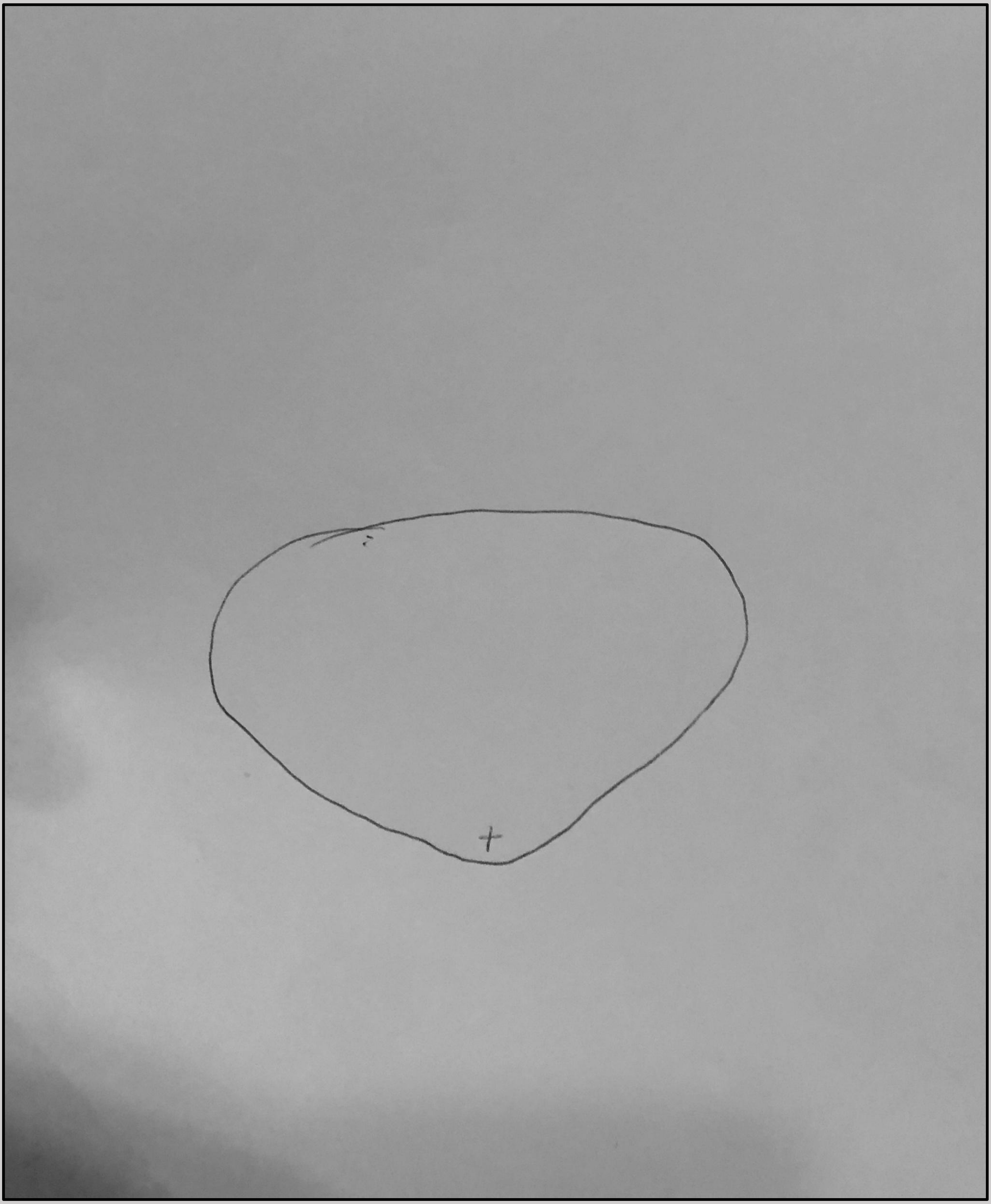

- C5

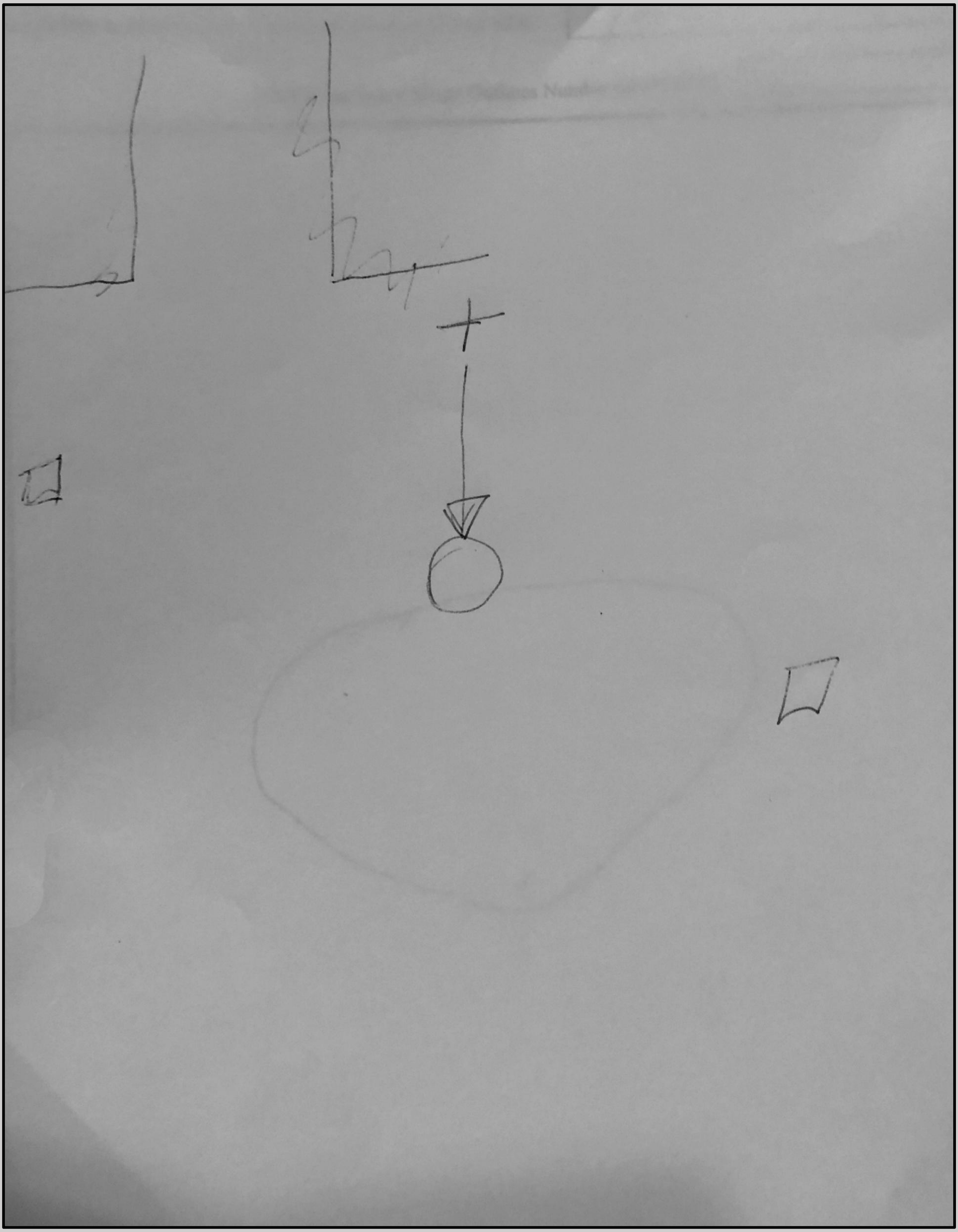

- OBE Associative

### *Subject 41*

Sequence: part/space

1 OBE + 2 NDE

- OBE Dissociative
- C5
- C2

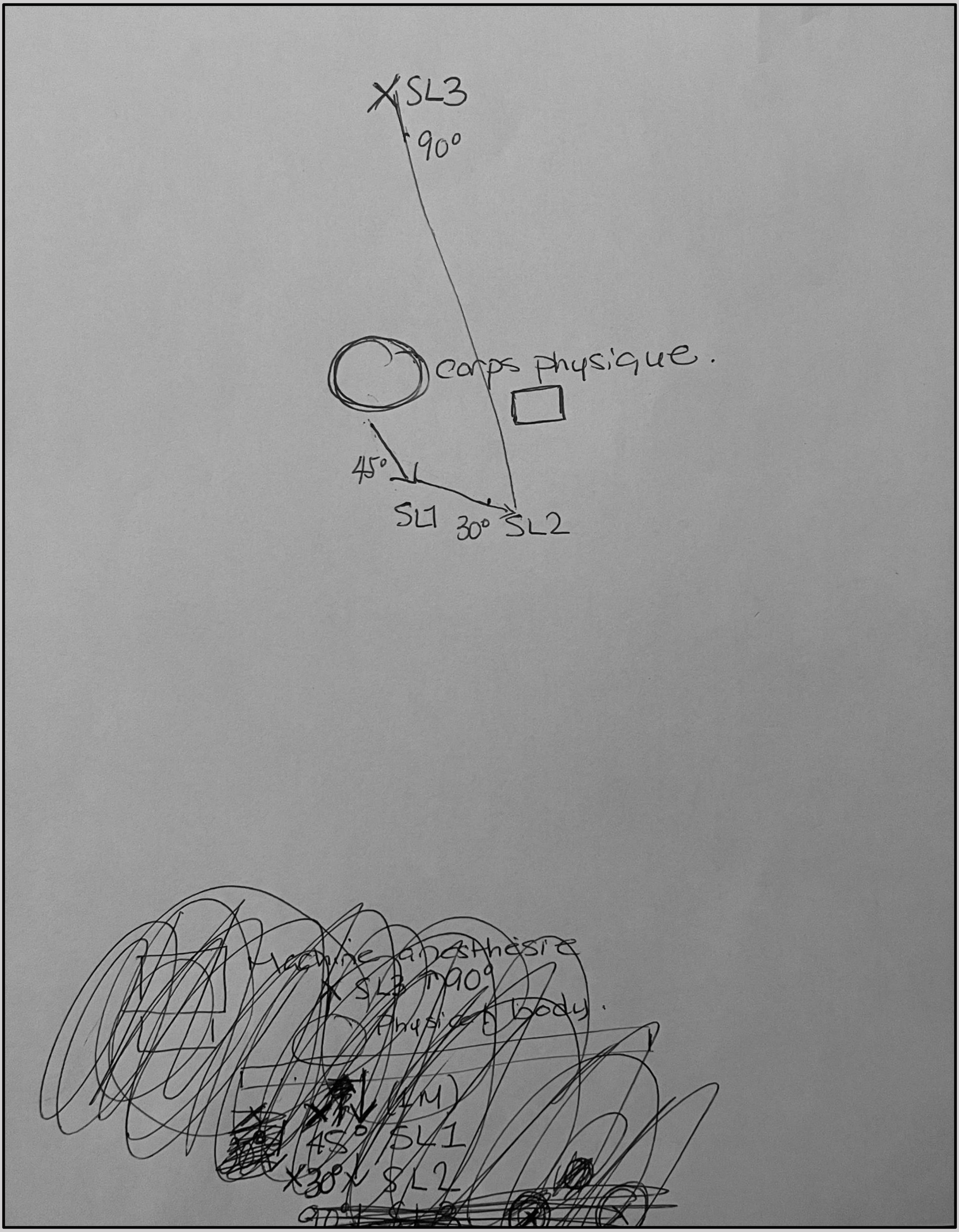


- OBE Dissociative

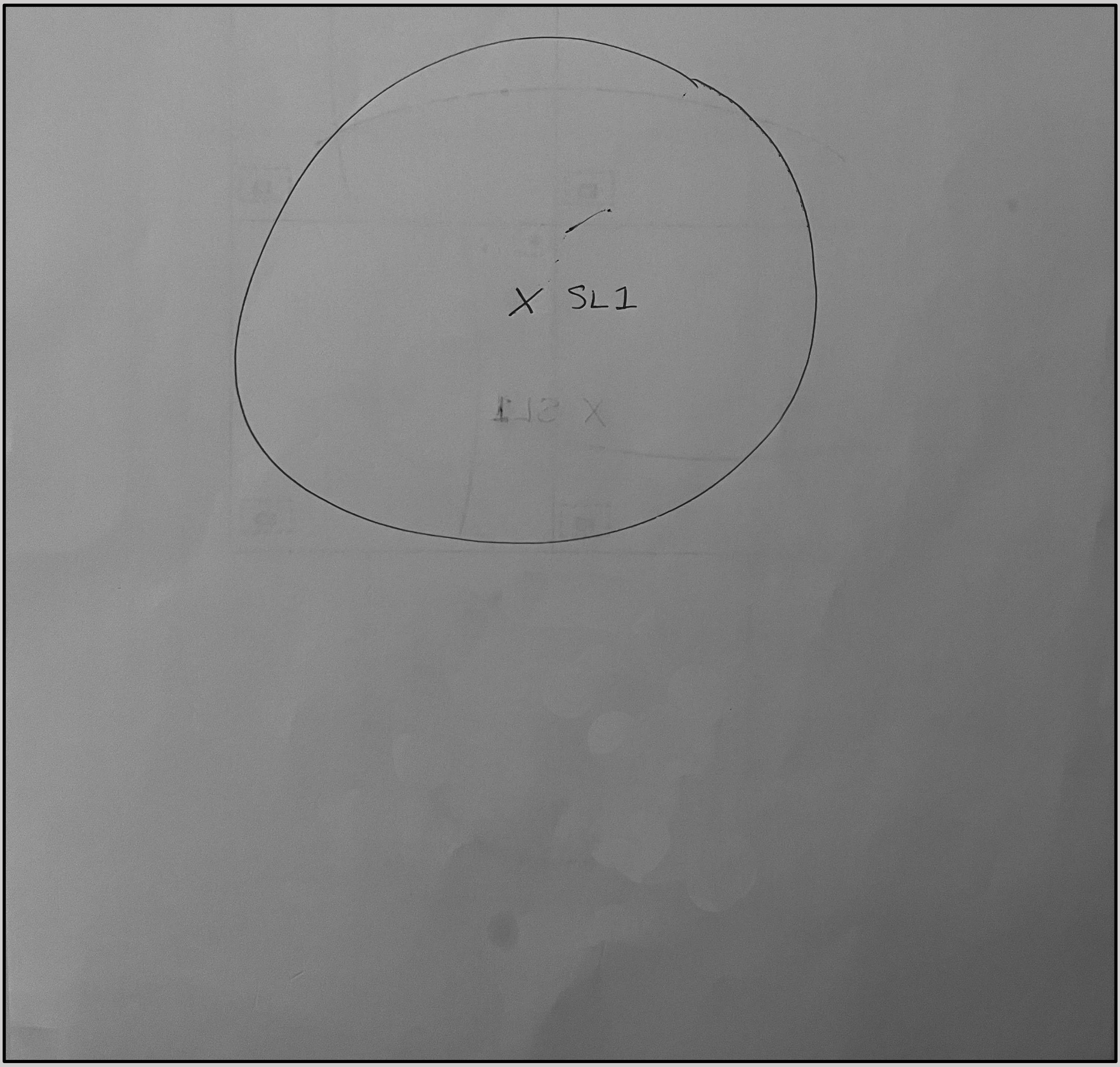


- C5

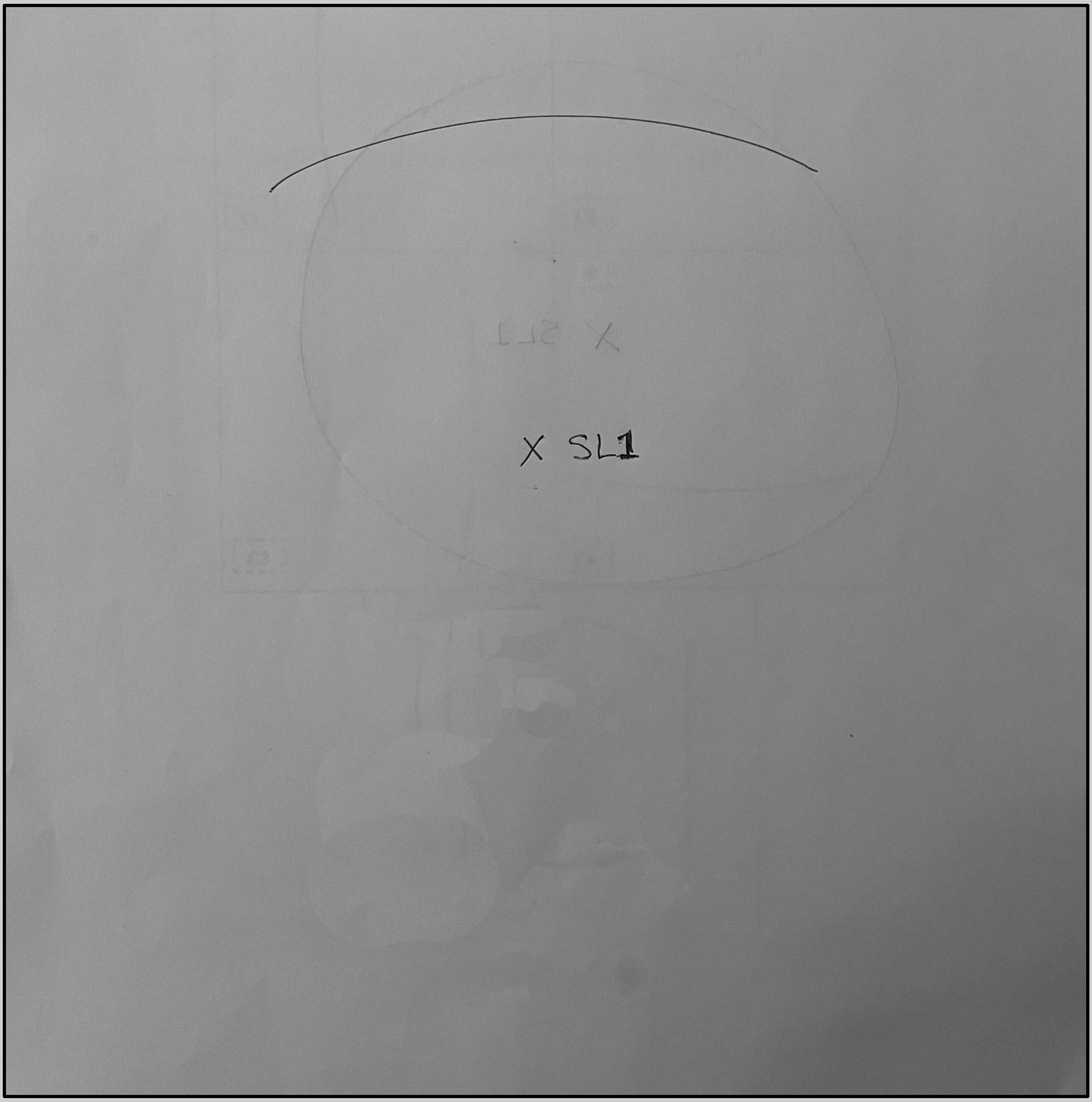


- C2

*Subject 42*

Sequence: part/space

2 OBE + 3 NDE

- OBE Dissociative
- C5
- A7
- C2
- OBE Associative

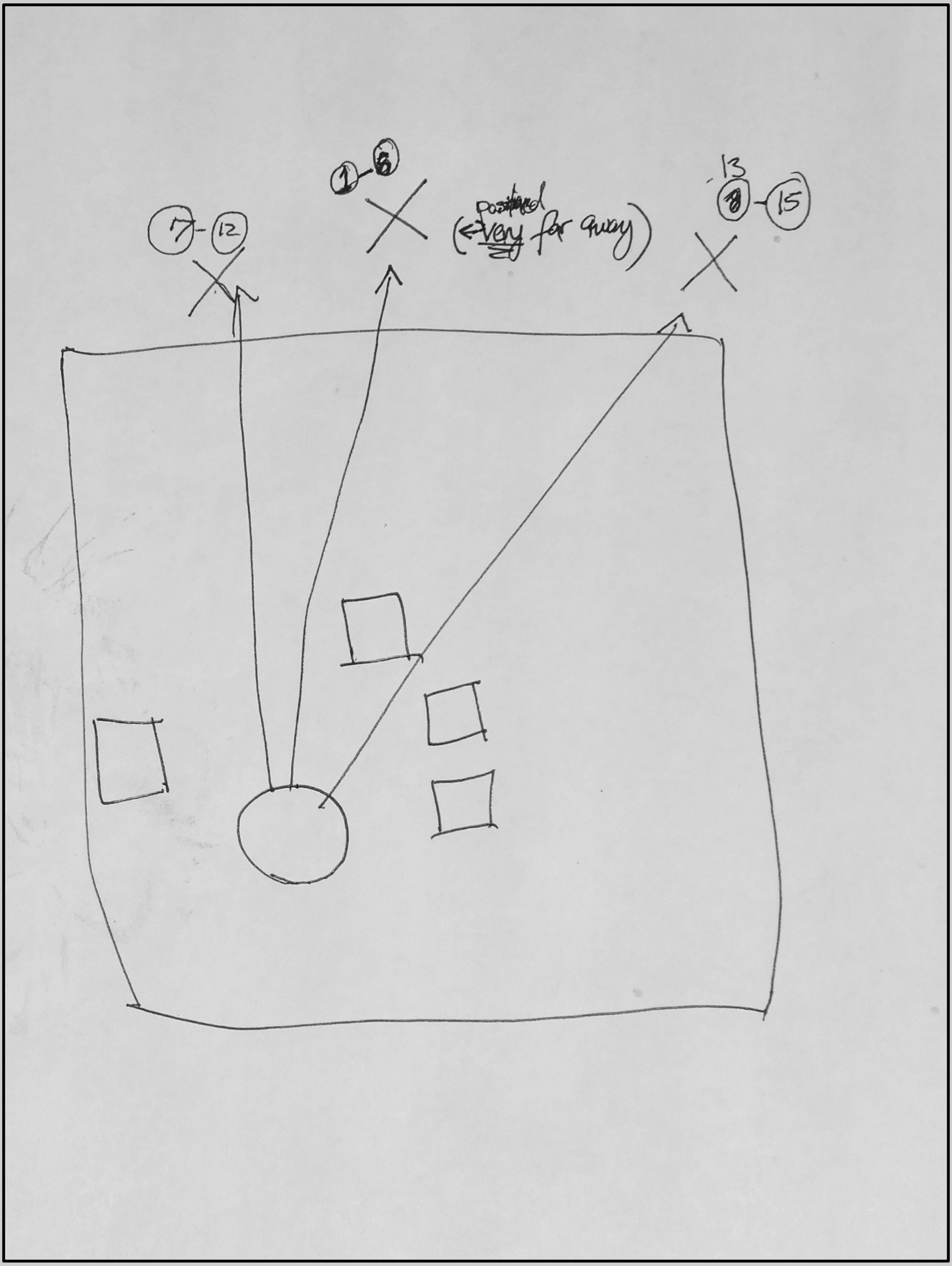


- OBE Dissociative

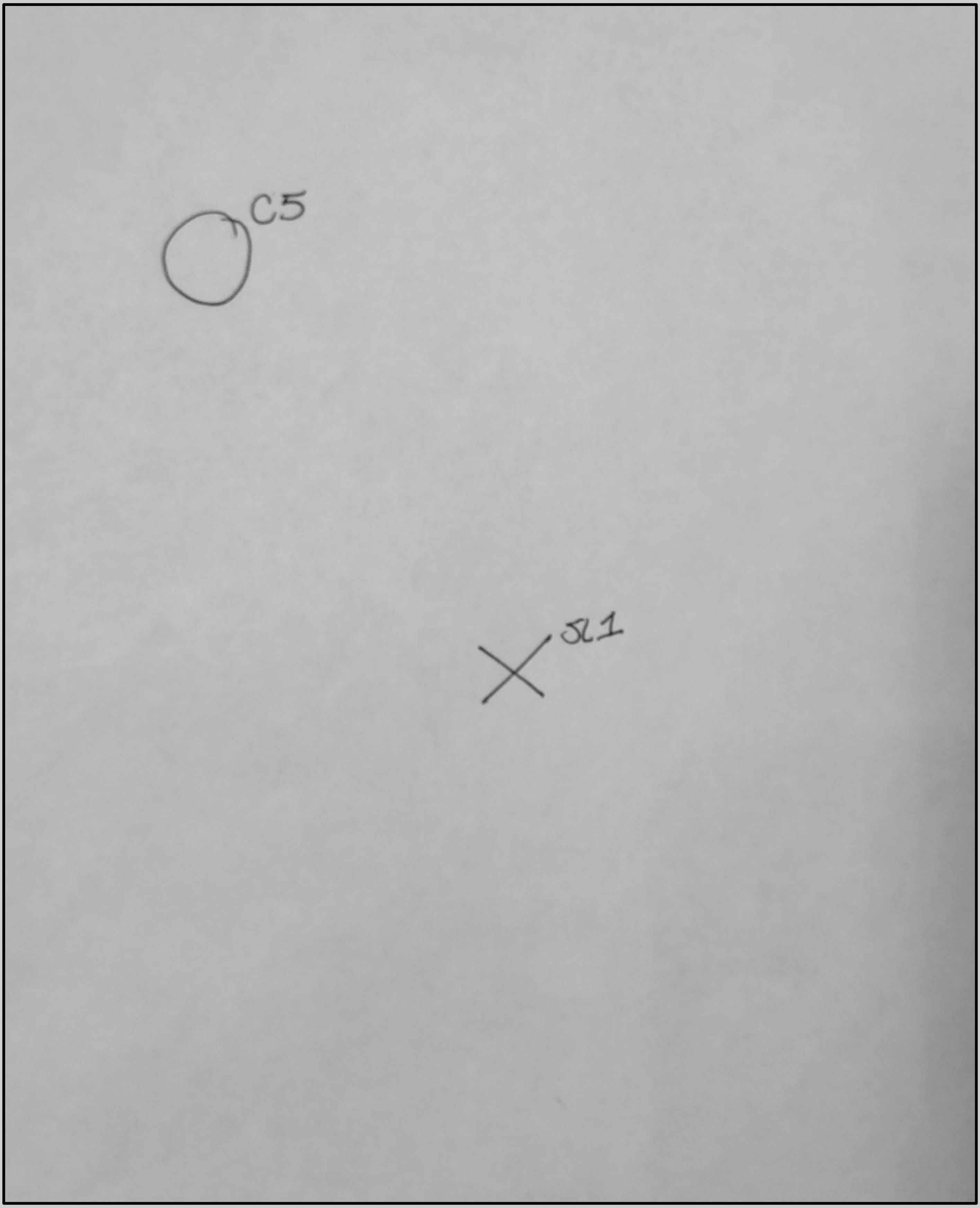


- C5

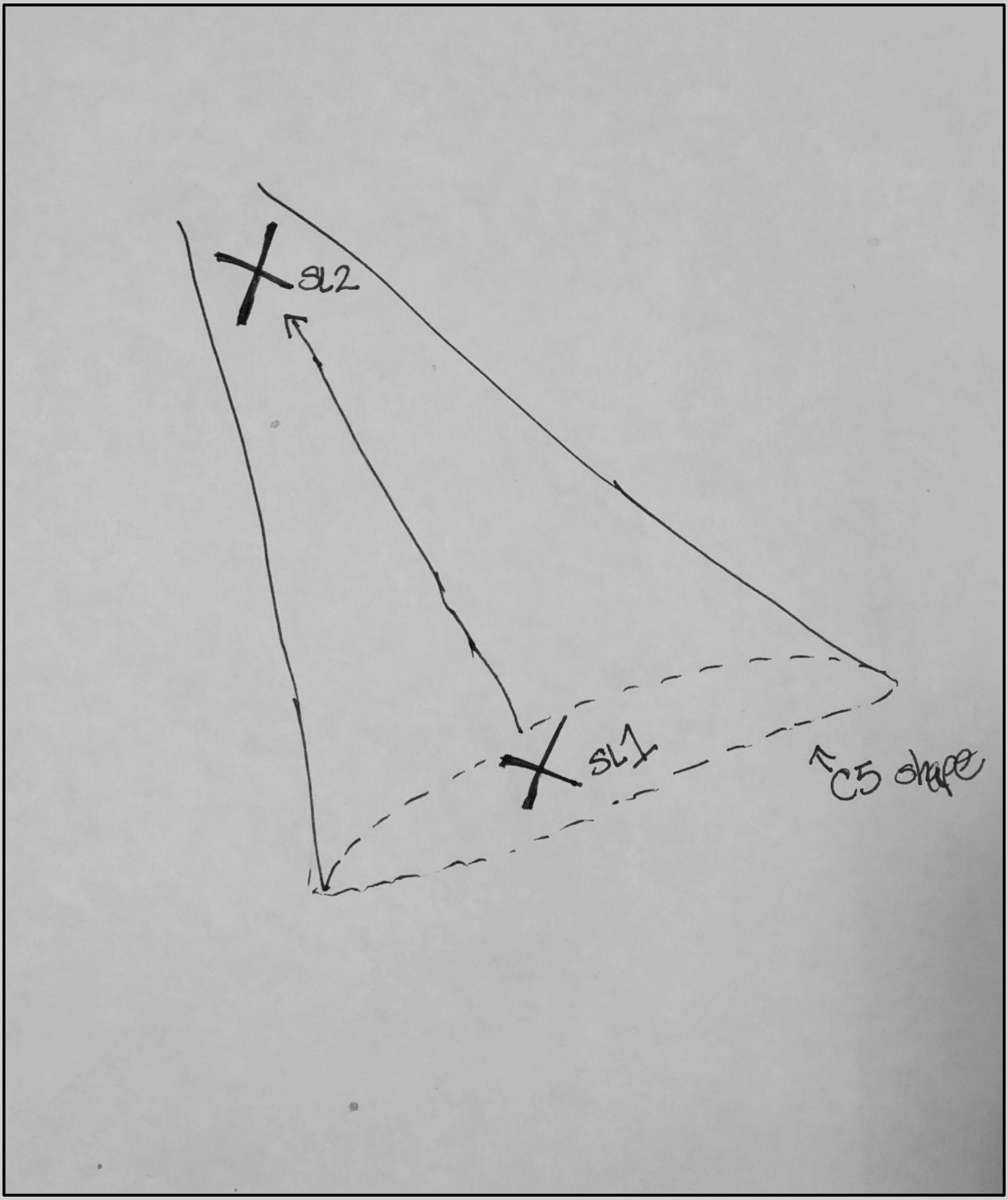


- A7

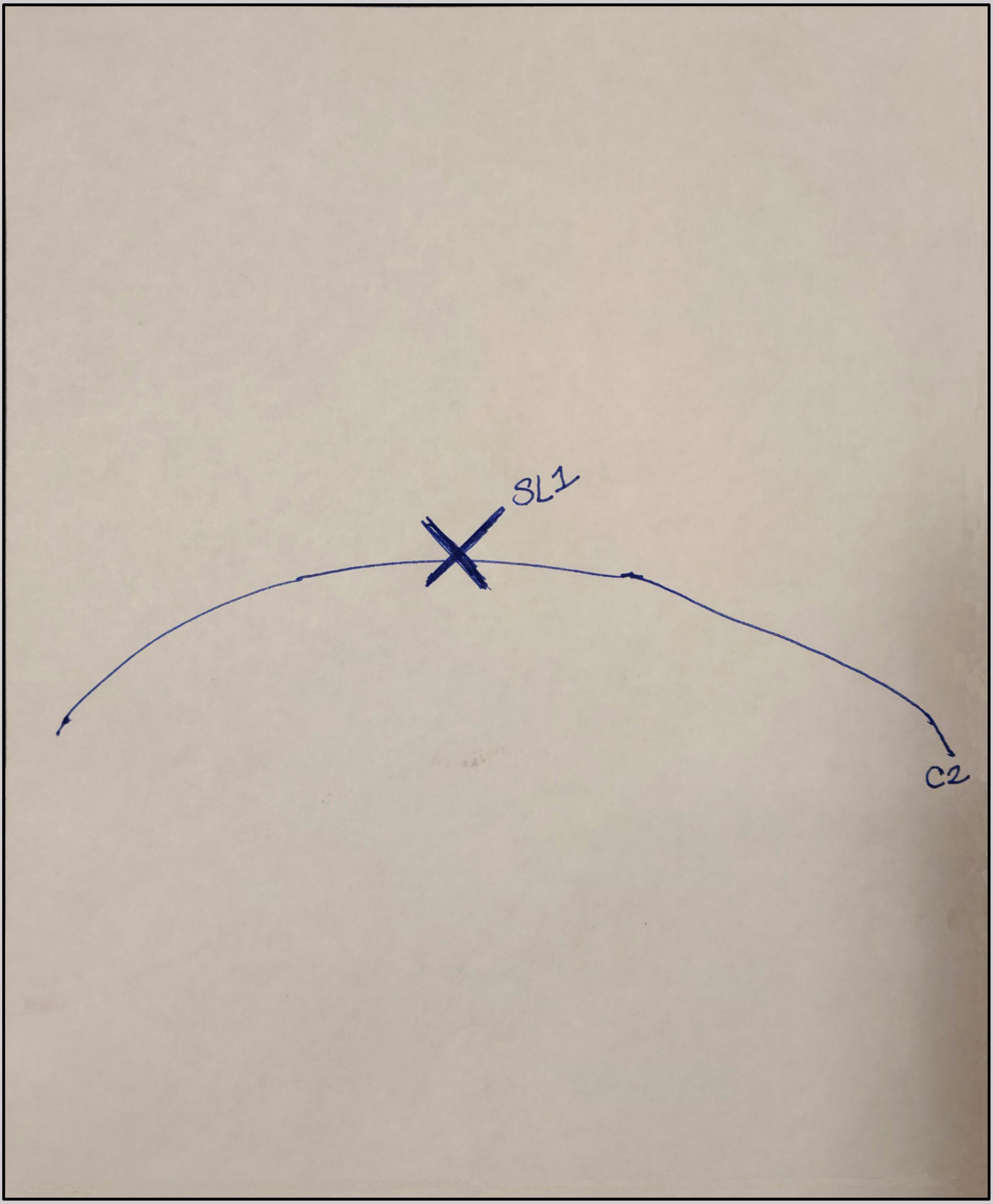


- C2

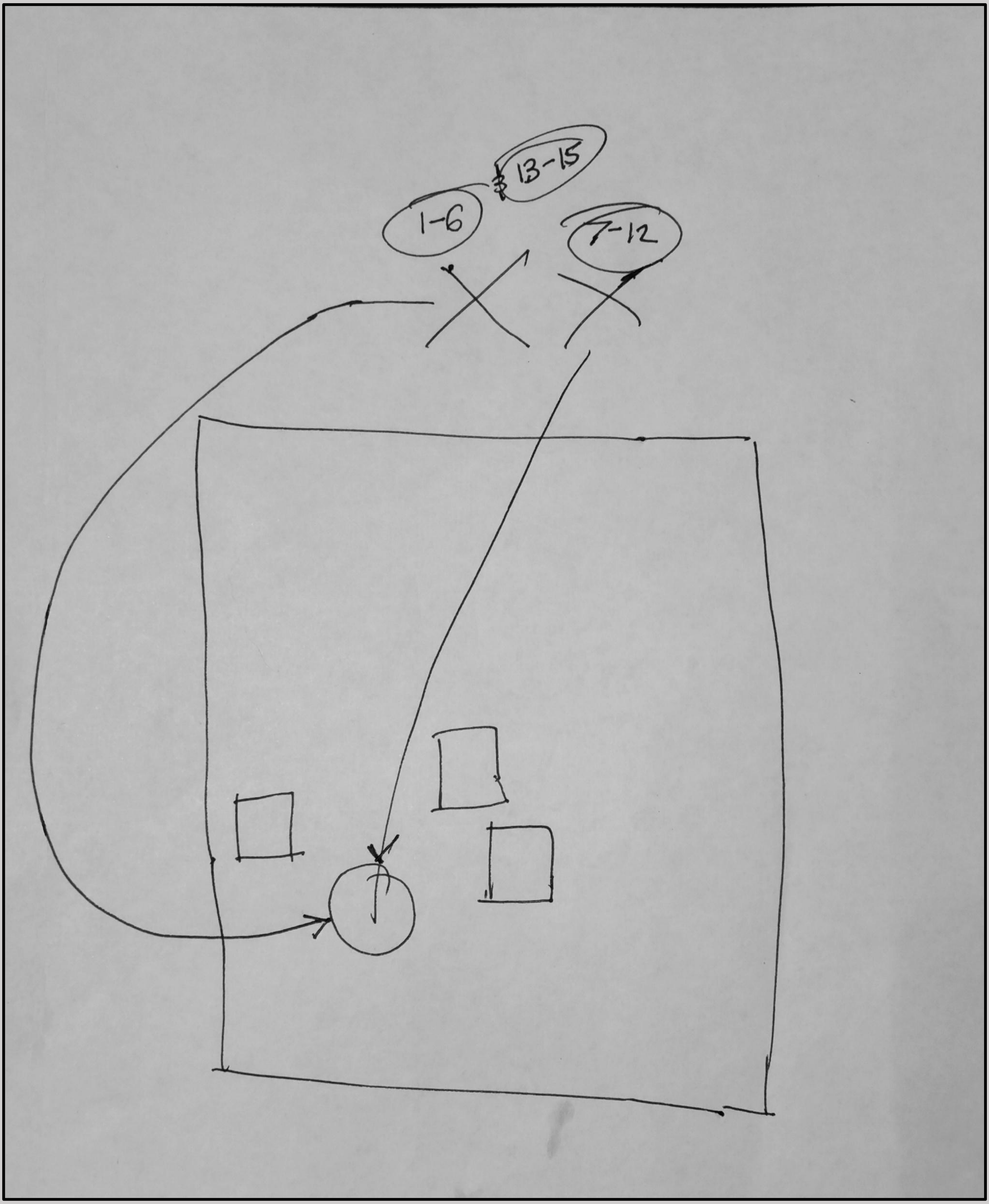


- OBE Associative

*Subject 43*

Sequence: part/space

2 NDE

- C5
- C5

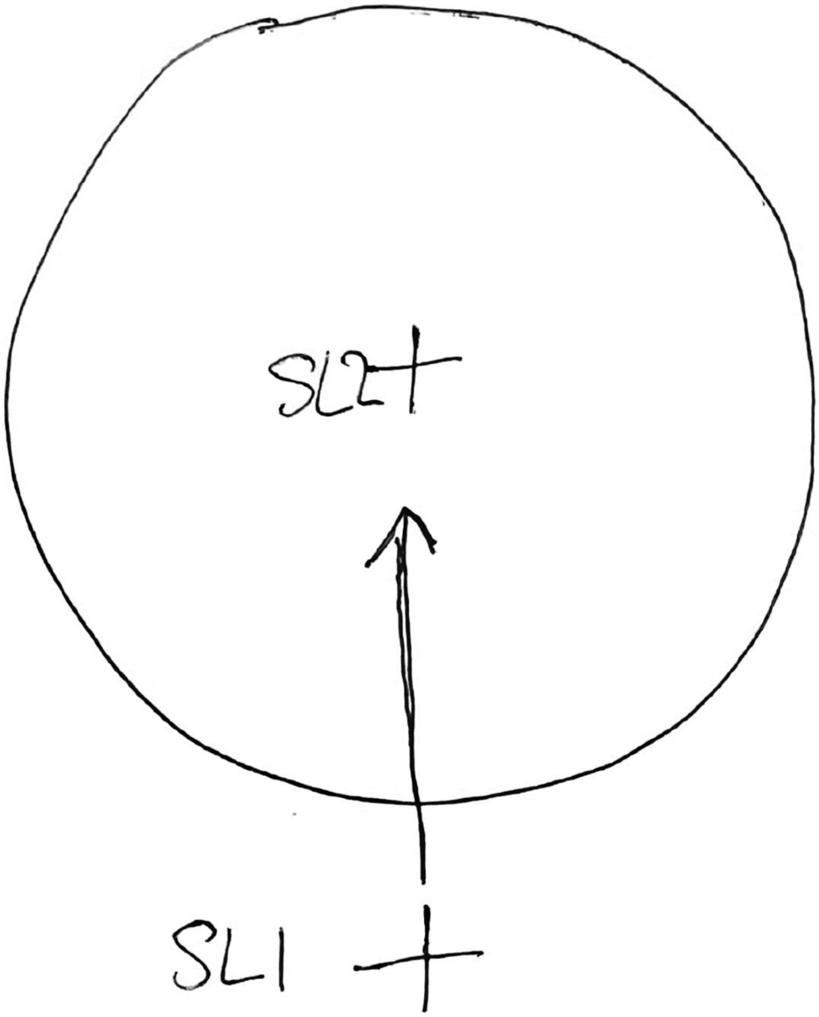


• C5

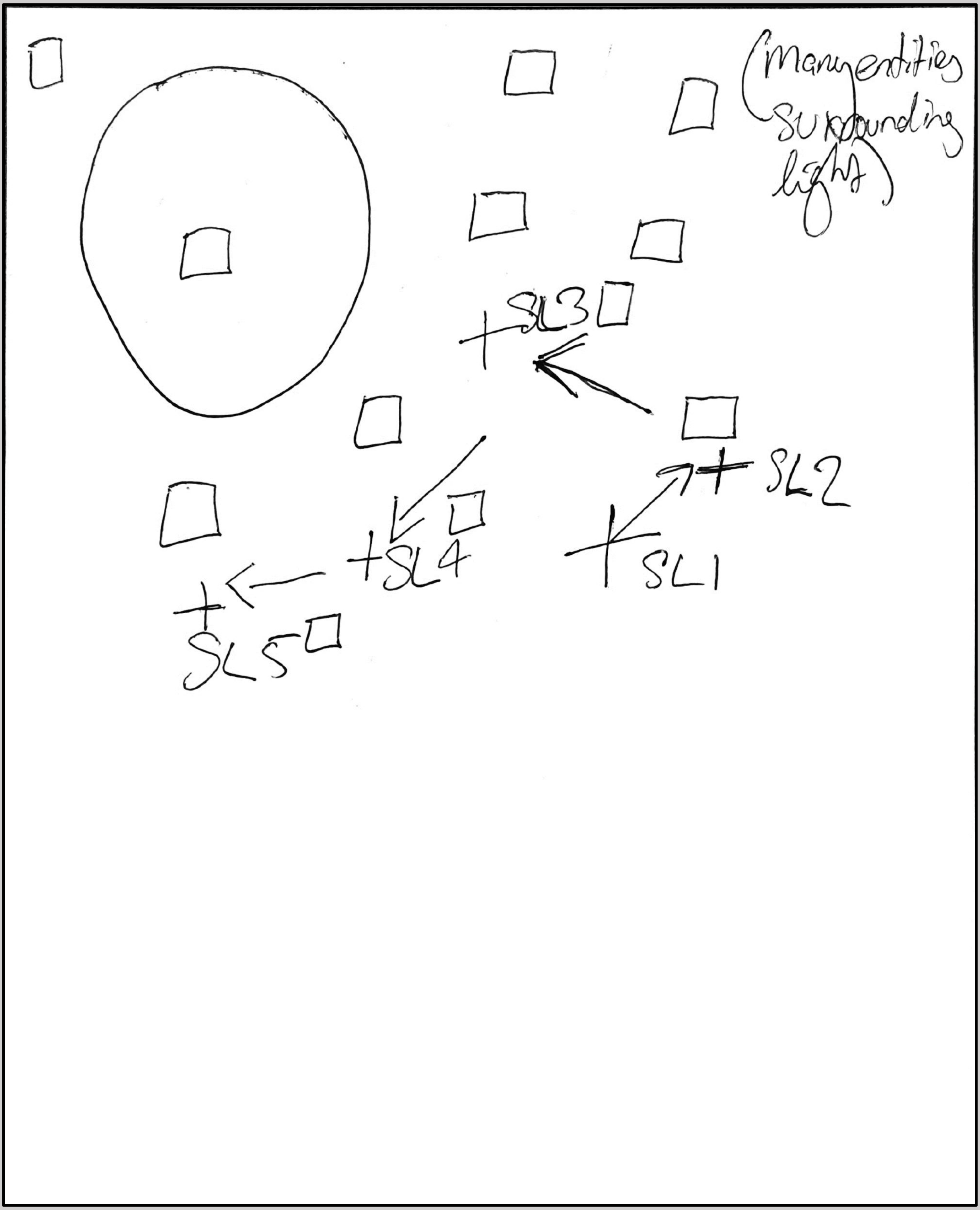


- C5

### *Subject 44*

Sequence: part/space

2 OBE + 1 NDE

- OBE Dissociative
- C5
- OBE Associative

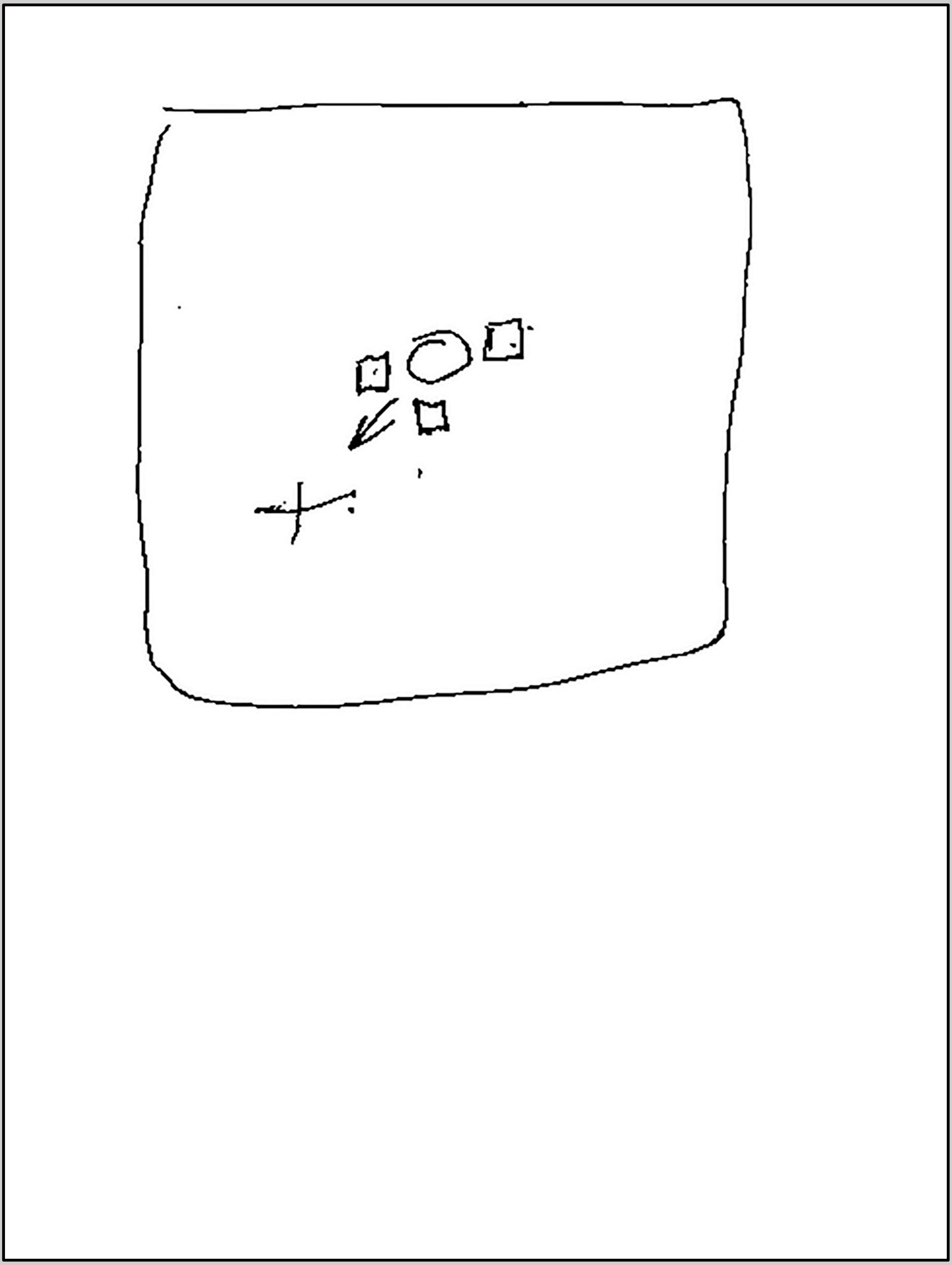

- OBE Dissociative

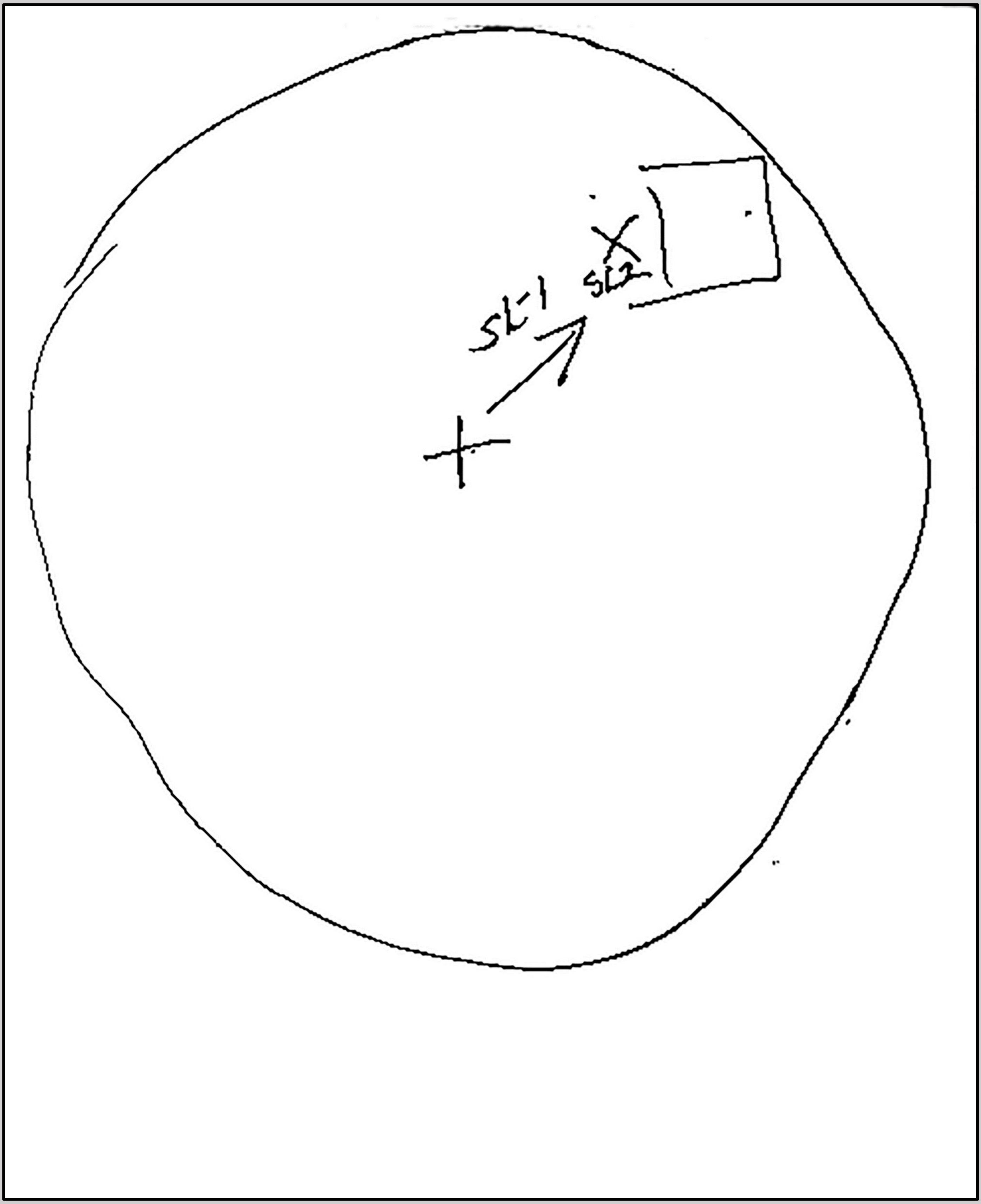


- C5

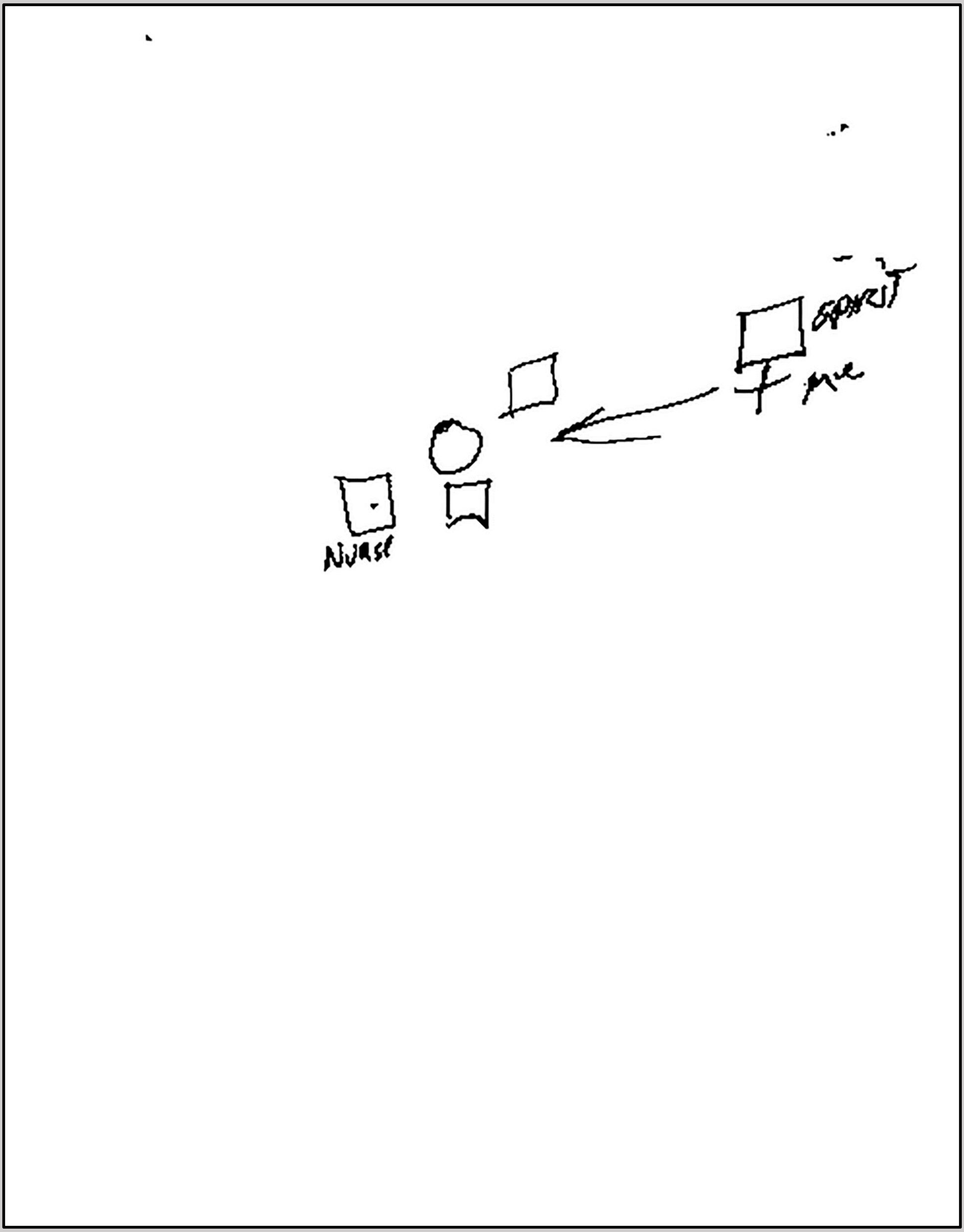


- OBE Associative

*Subject 45*

Sequence: part/space

1 NDE

- C5

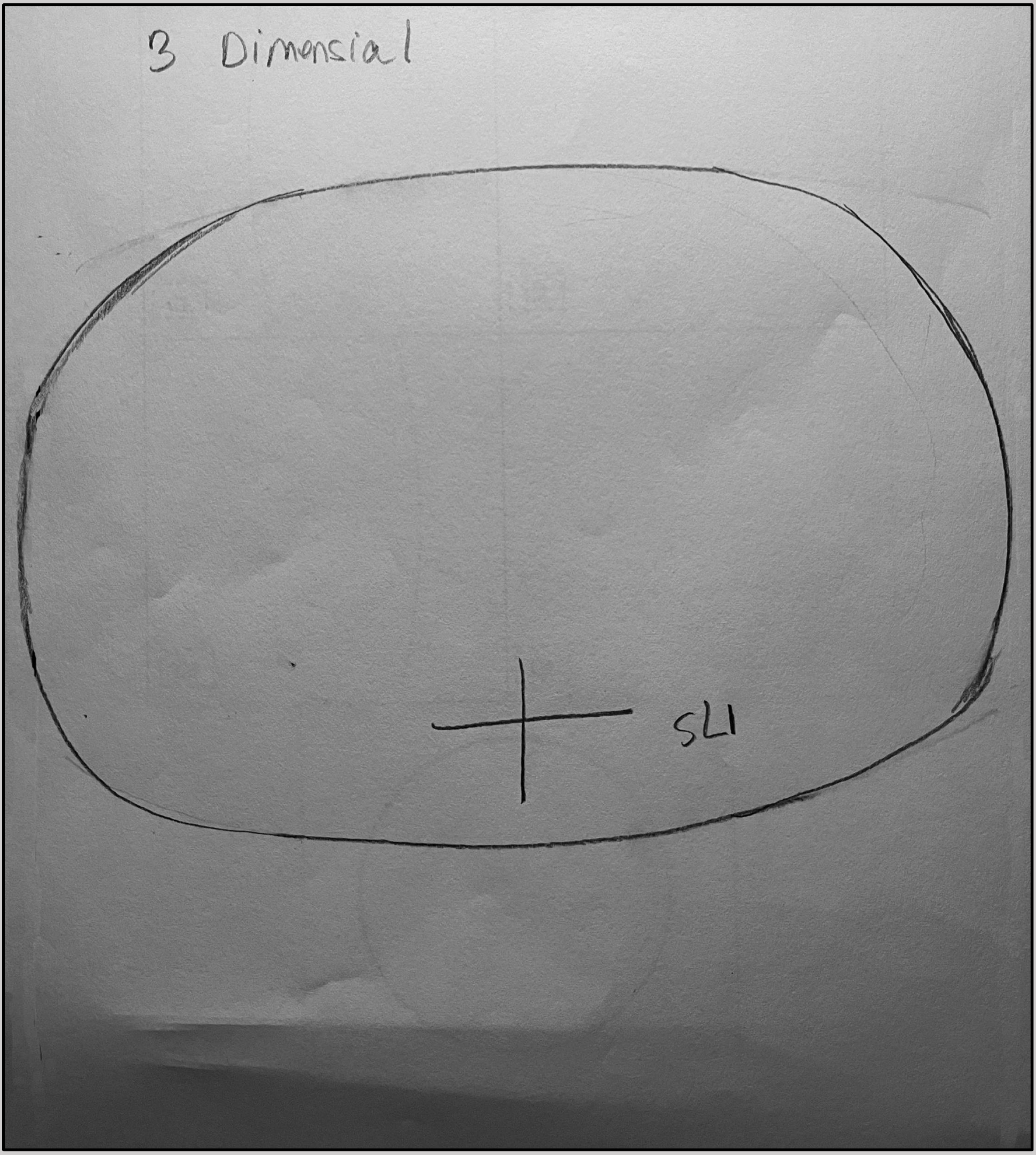


- C5

*Subject 46*

Sequence: part/space

1 OBE + 2 NDE

- C5
- C5
- OBE Associative

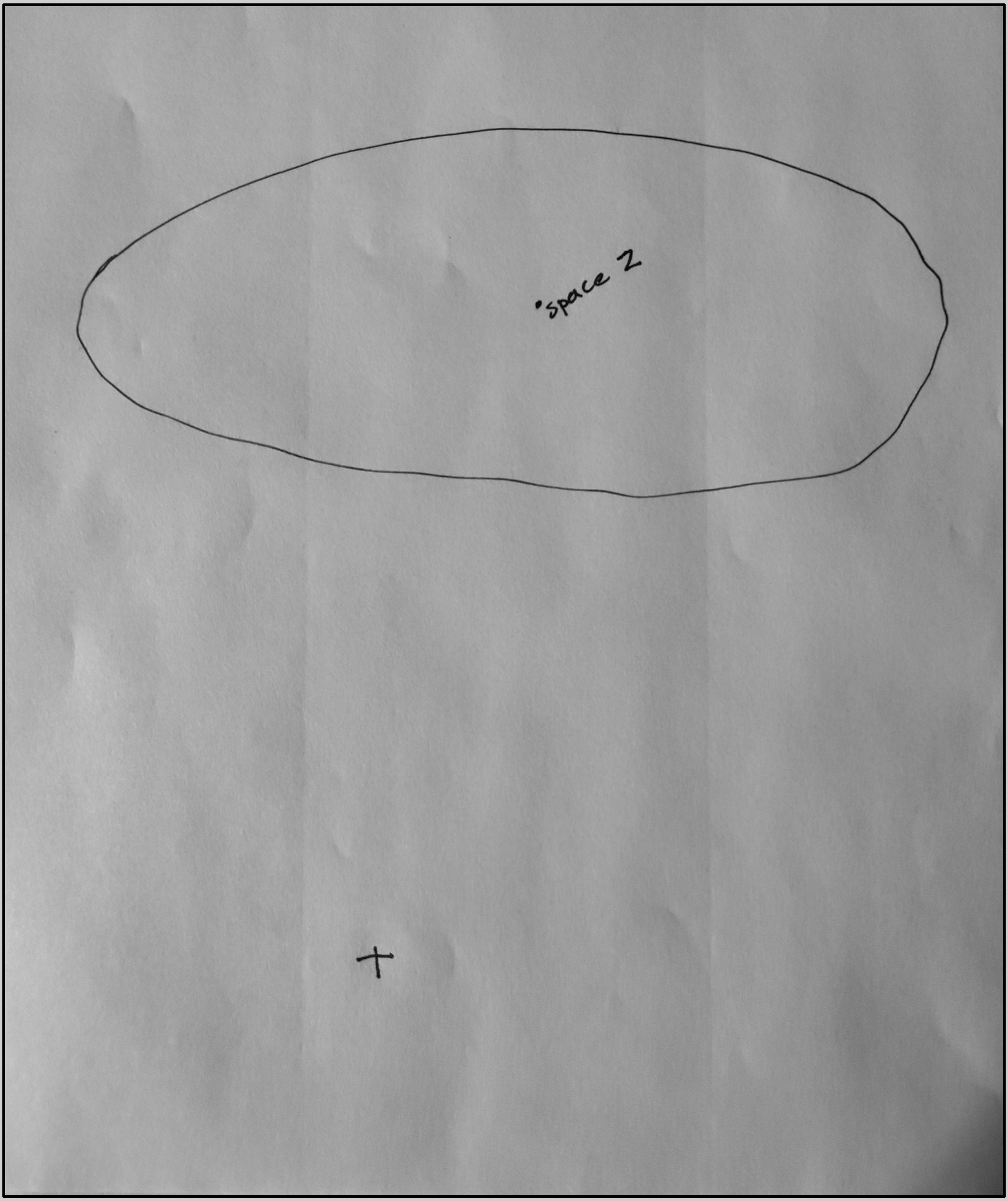


- C5

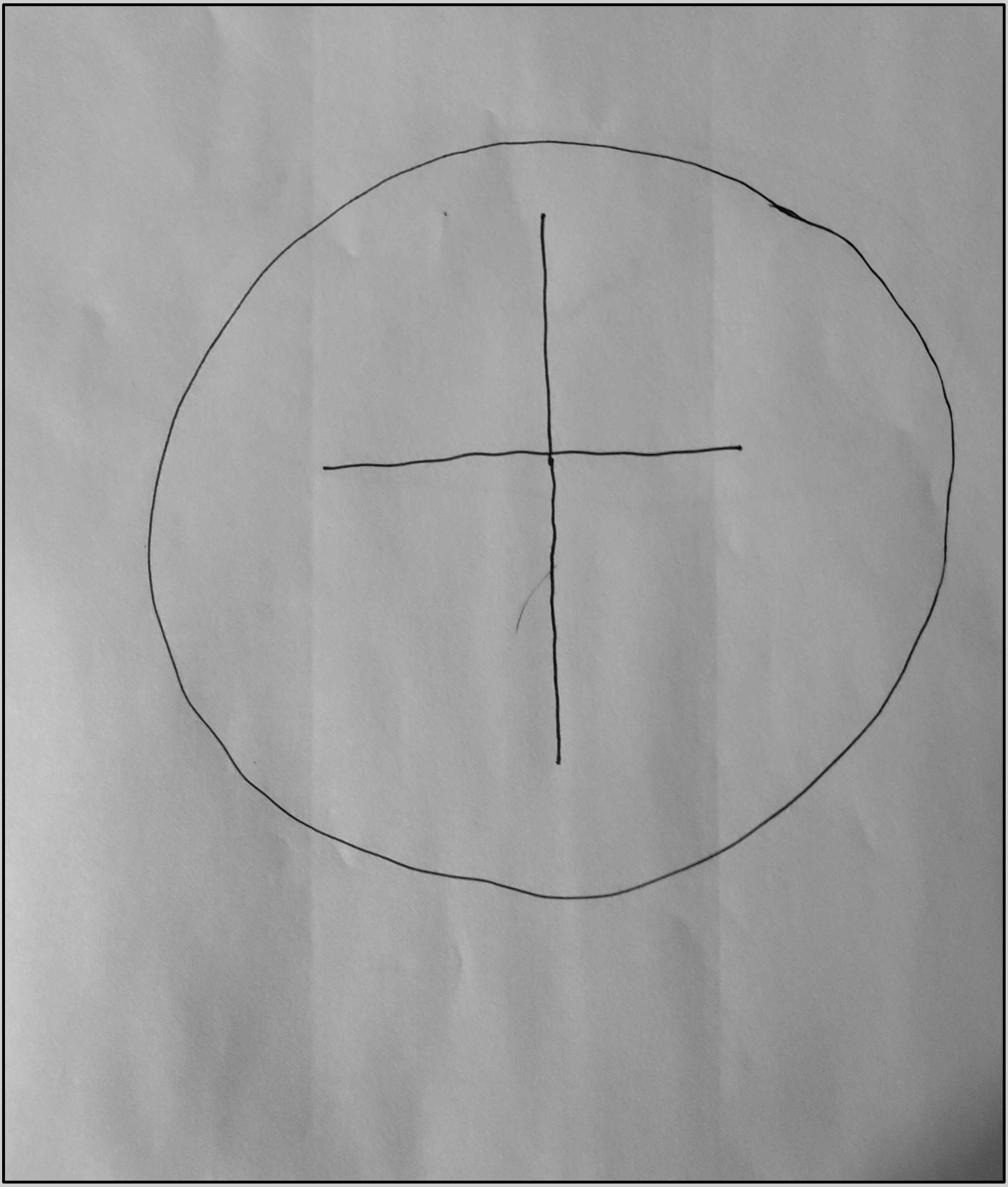

• C5

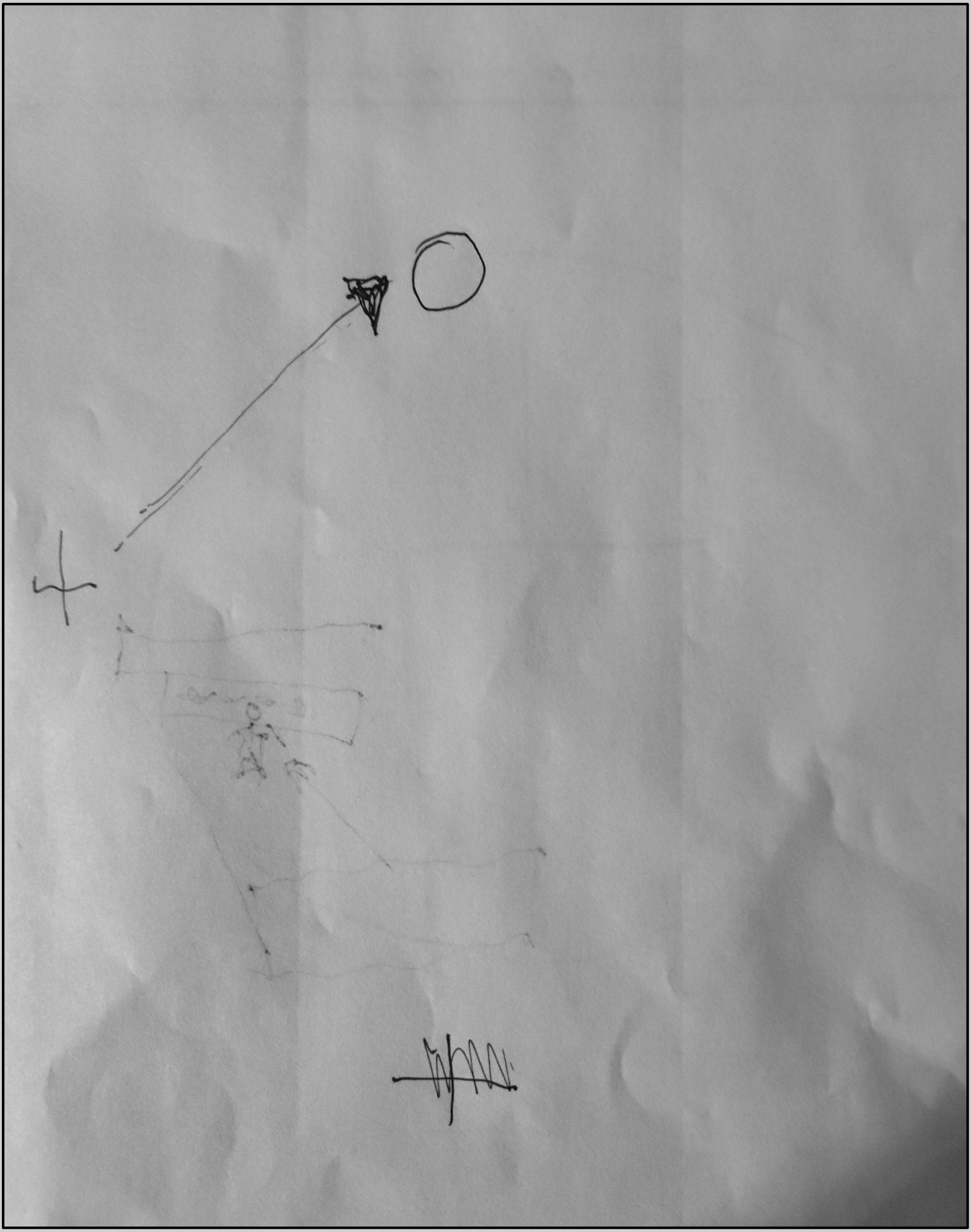

- OBE Associative

### *Subject 47*

Sequence: part/space

1 OBE + 5 NDE

- OBE Dissociative
- C5
- B9
- B10
- B11
- B12

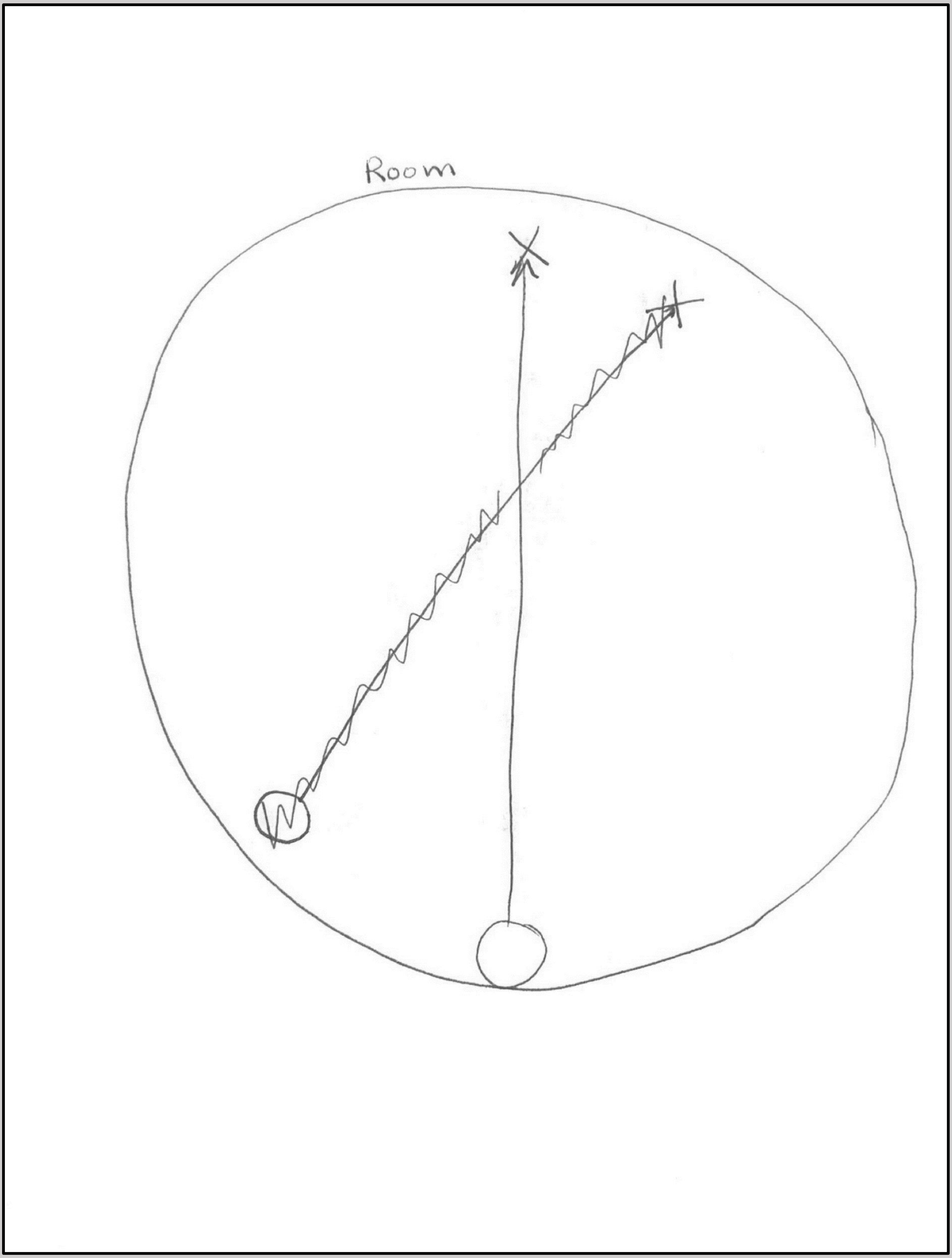


- OBE Dissociative

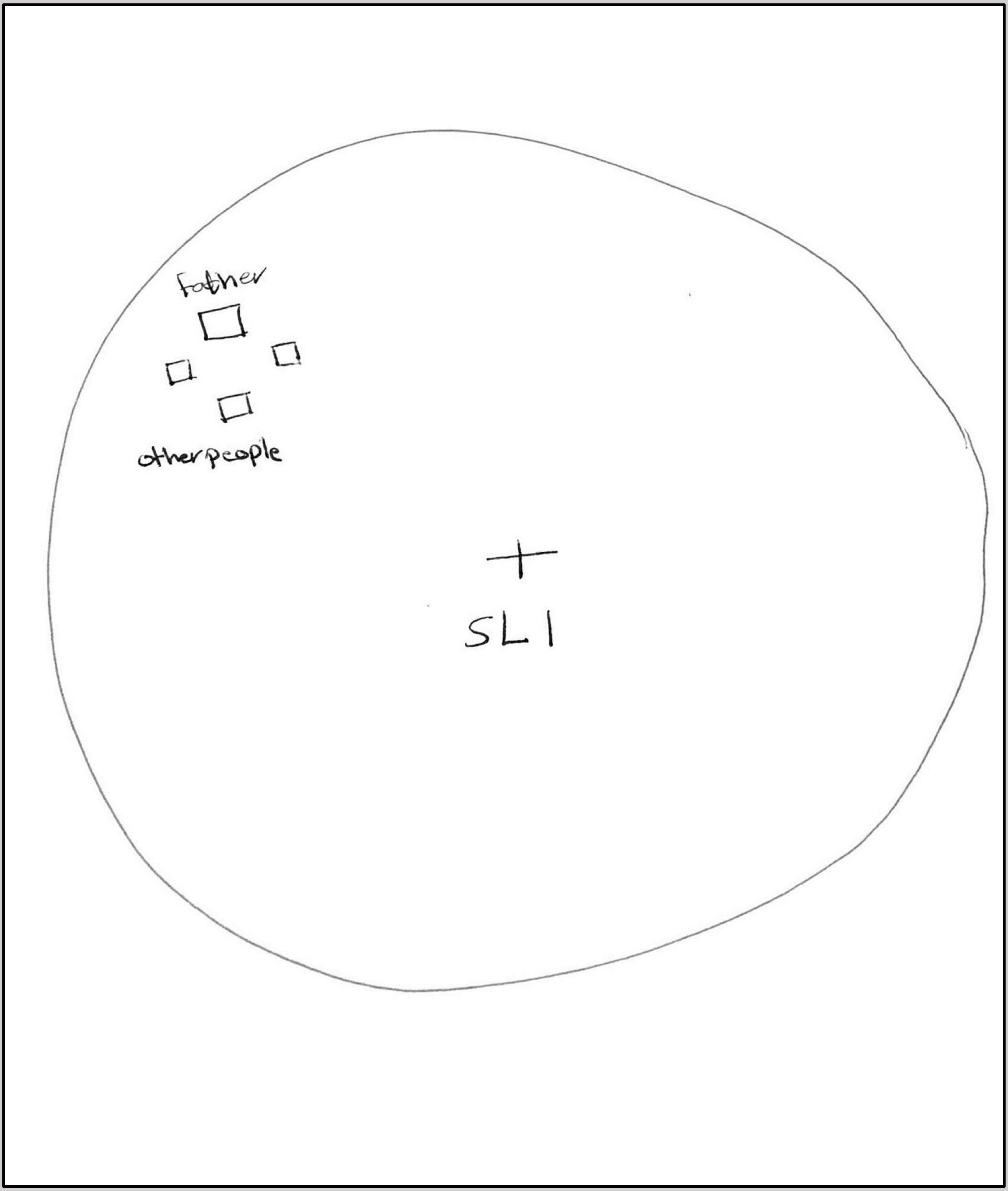


- C5

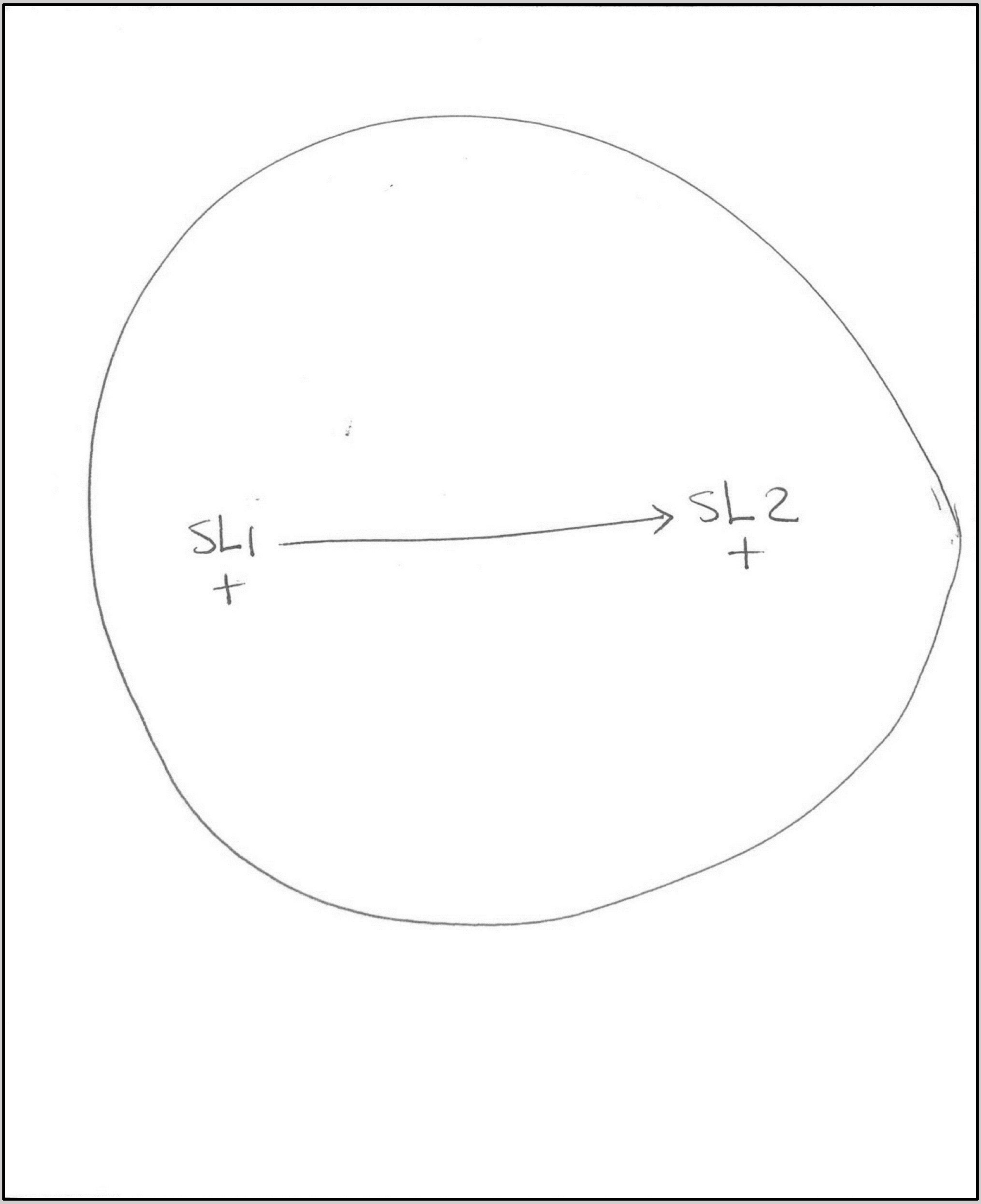


• B9

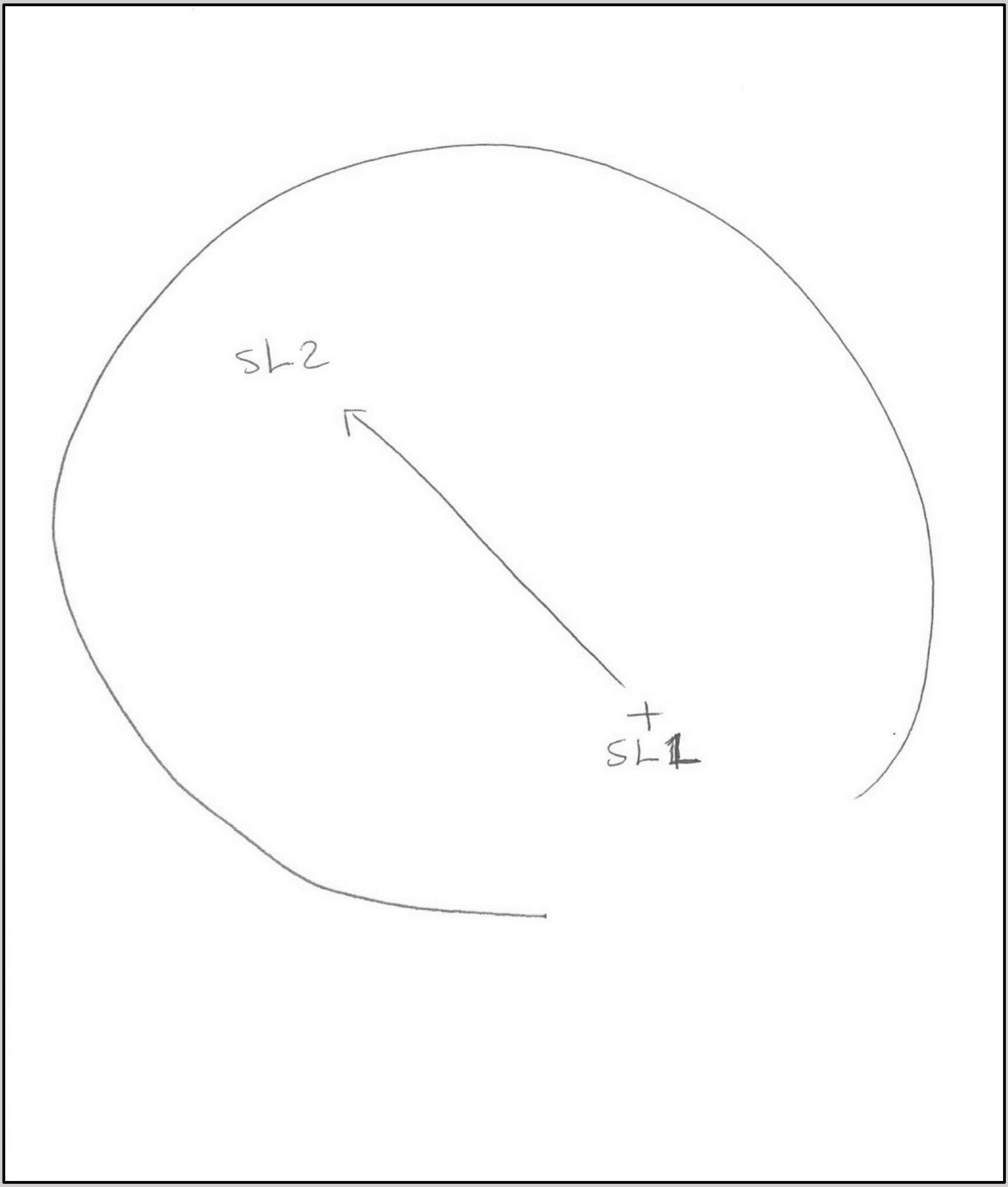


- B10

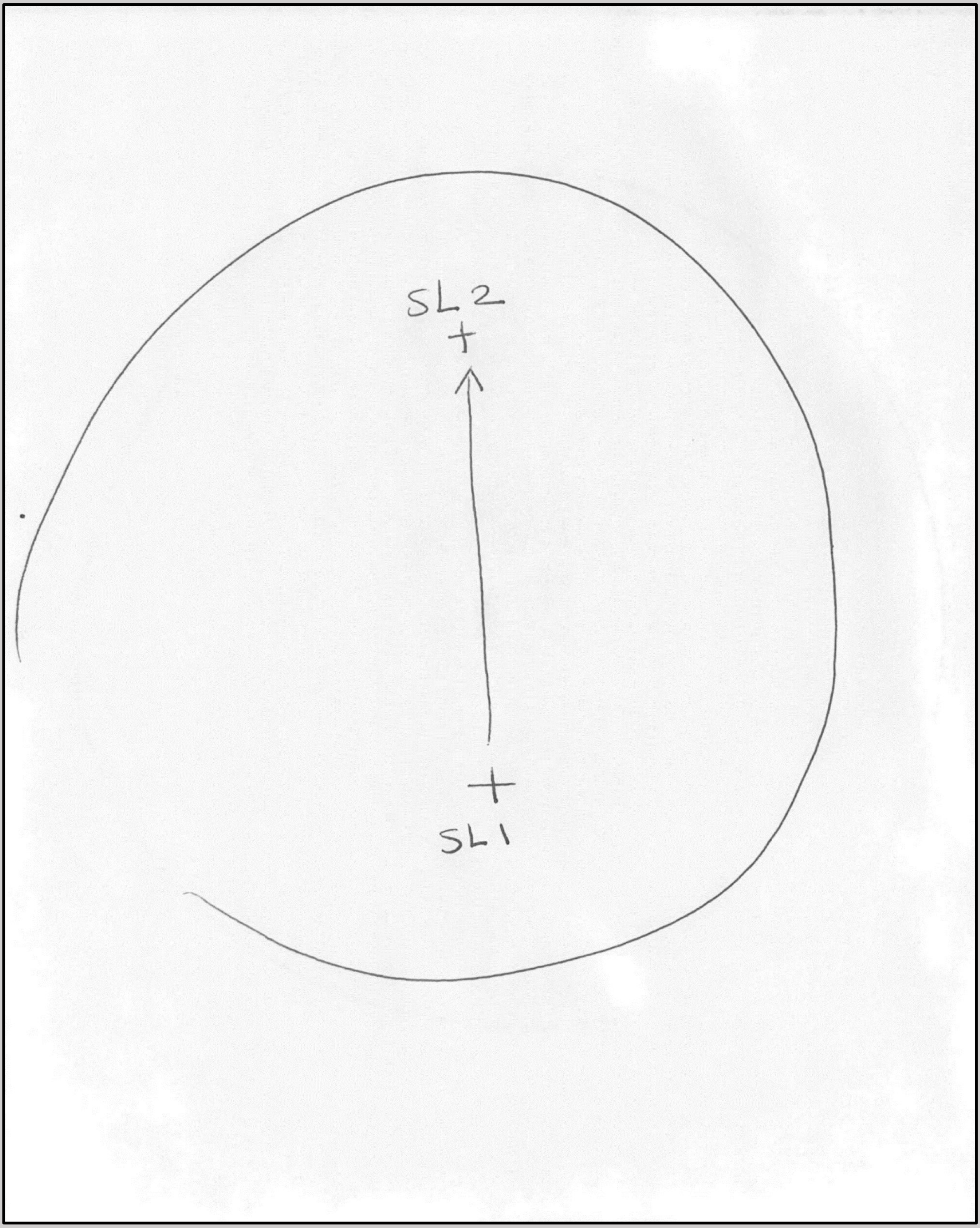


- B11

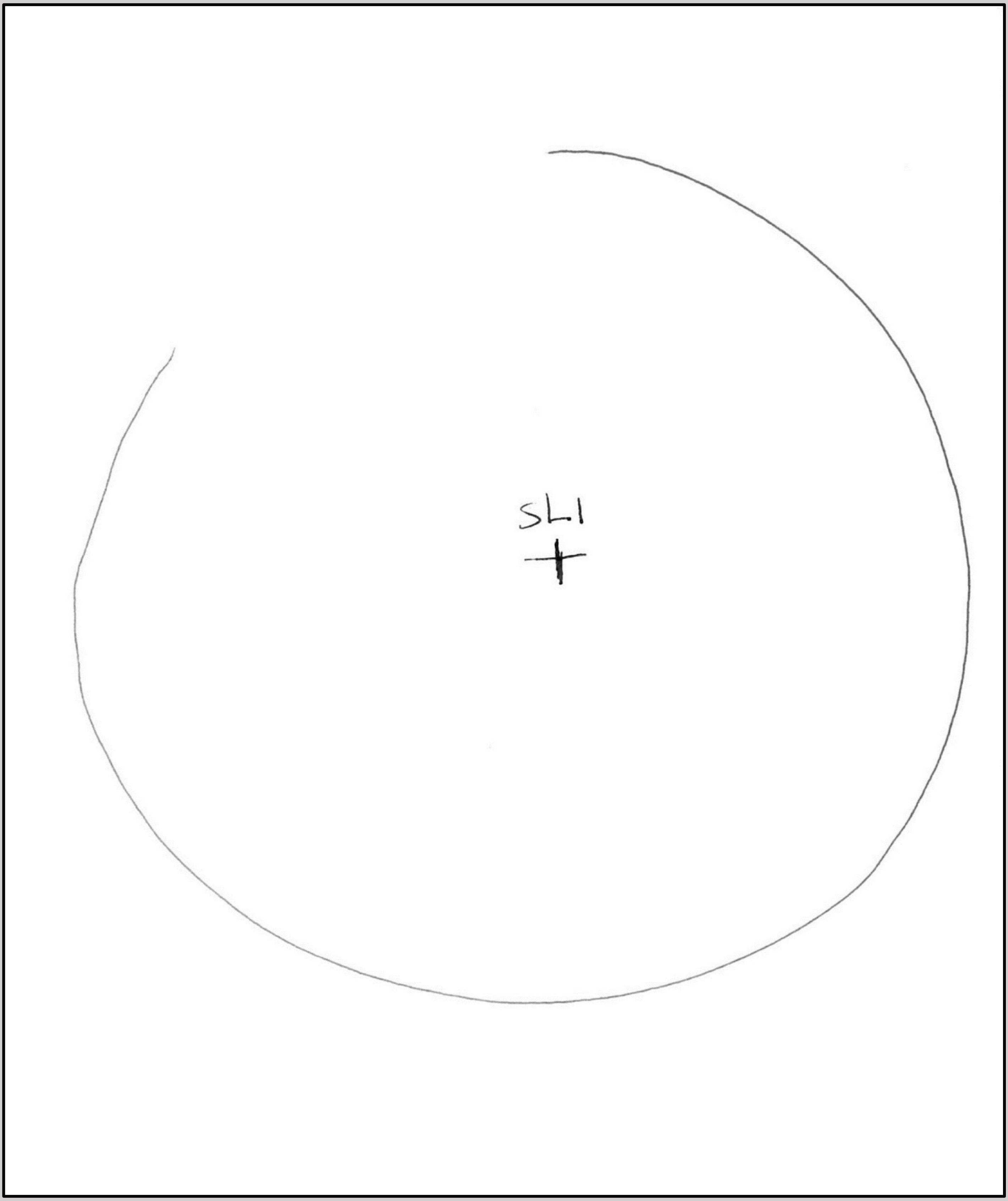


- B12

### *Subject 48*

Sequence: part/space

1 NDE

- C5

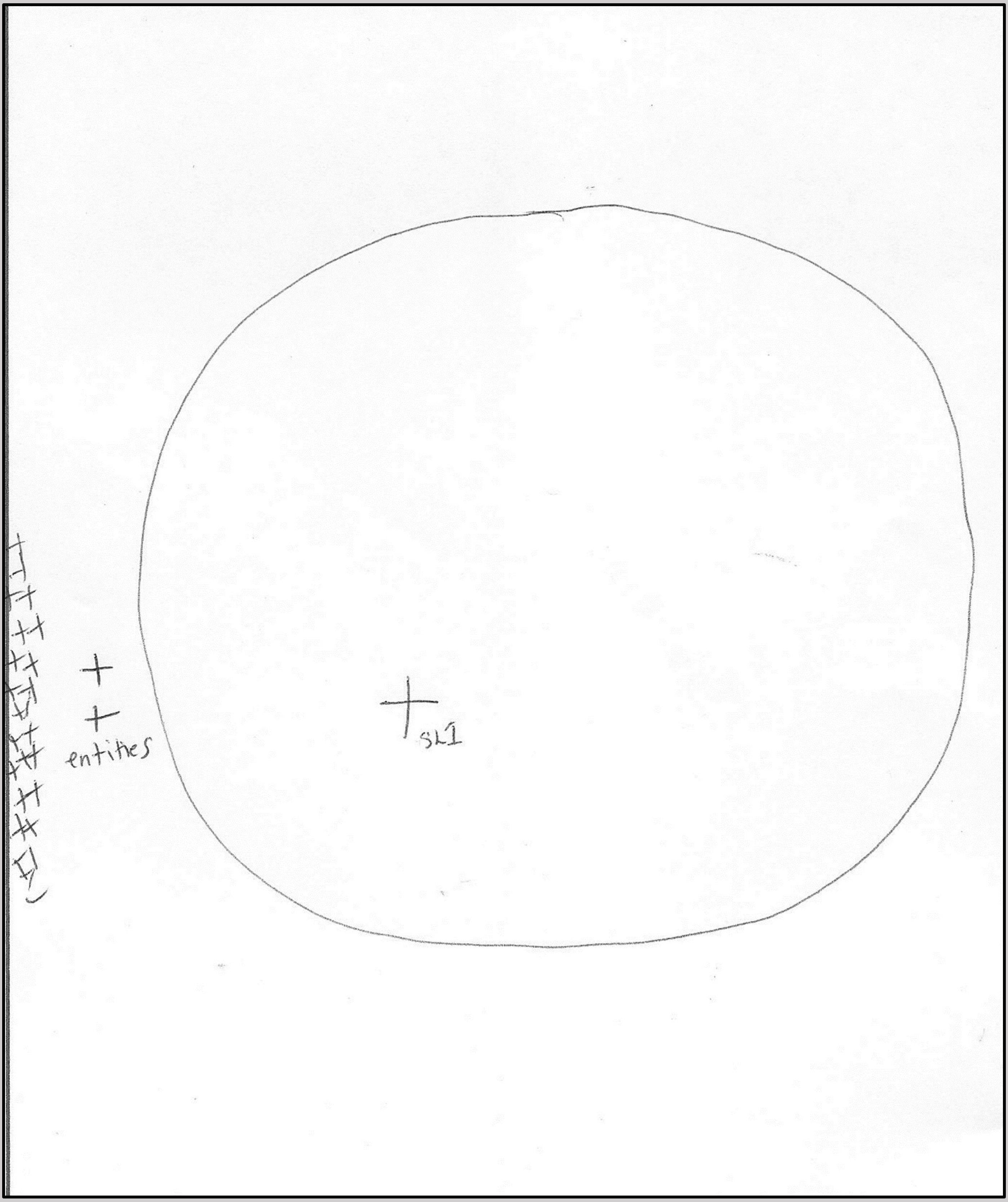


• C5

### *Subject 49*

Sequence: part/space

1 OBE

- OBE Associative

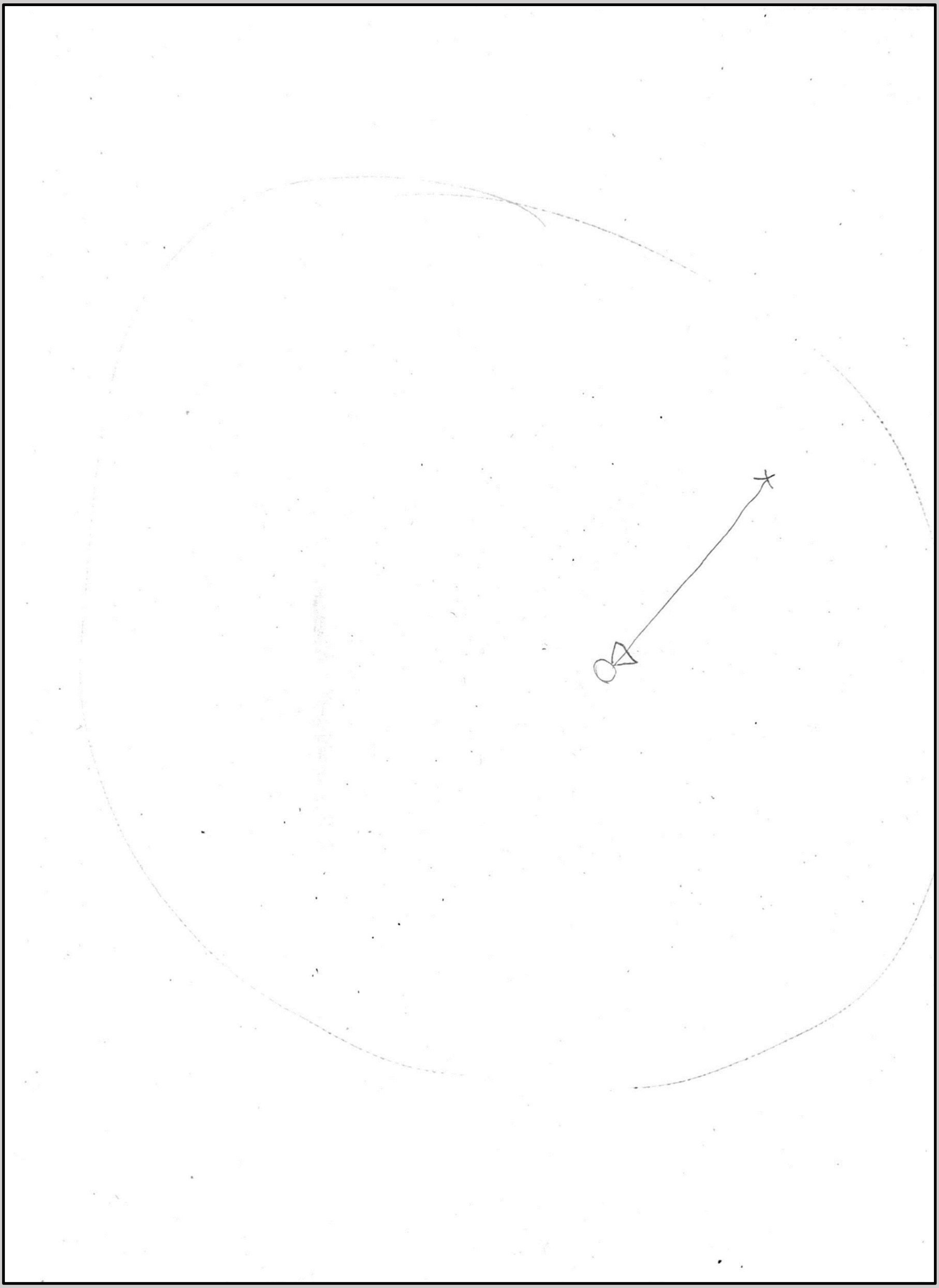

- OBE Associative

### *Subject 50*

Sequence: part/space

1 OBE + 2 NDE

- OBE Dissociative
- Other space (freely hand-drawn)
- Other space (freely hand-drawn)

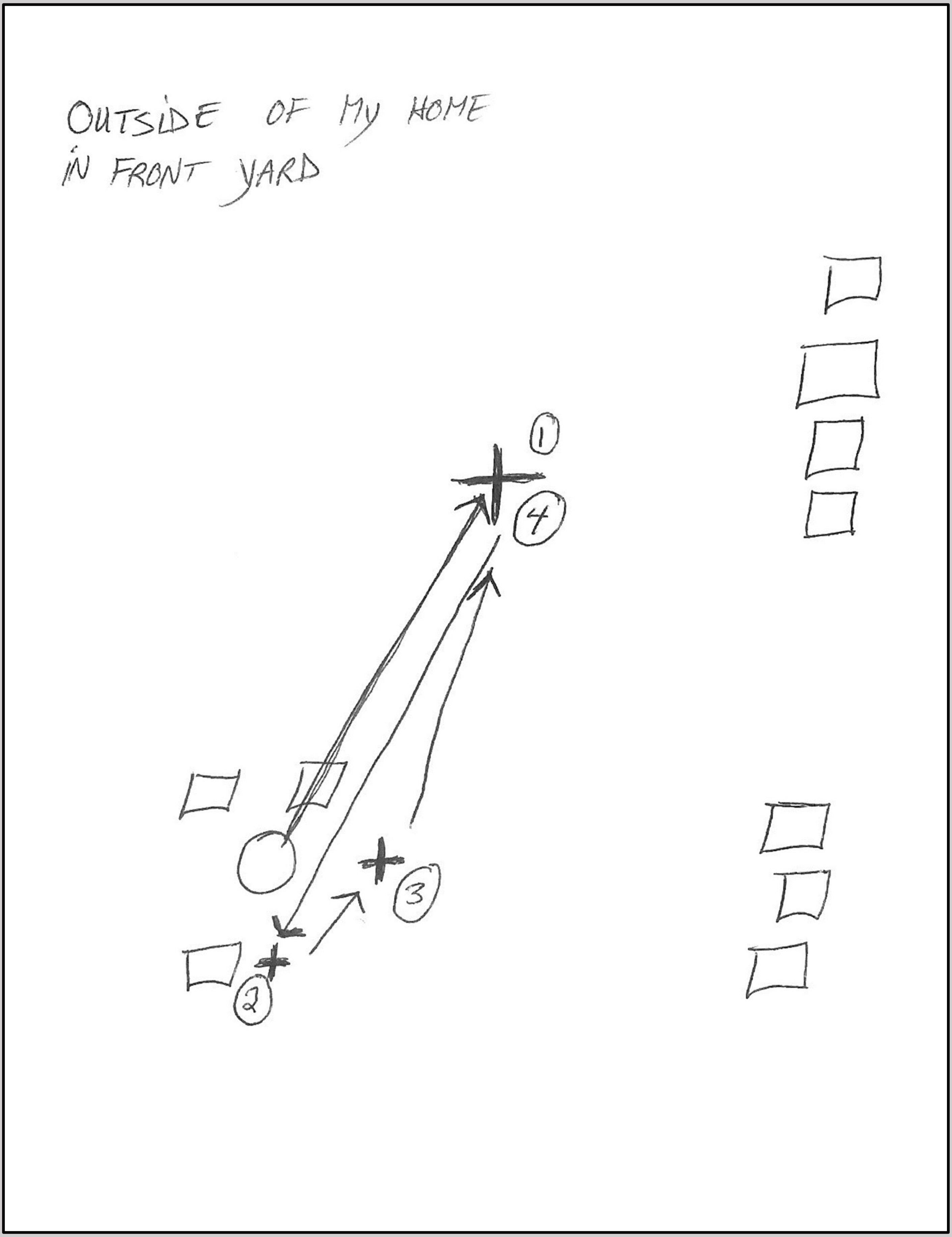


- OBE Dissociative

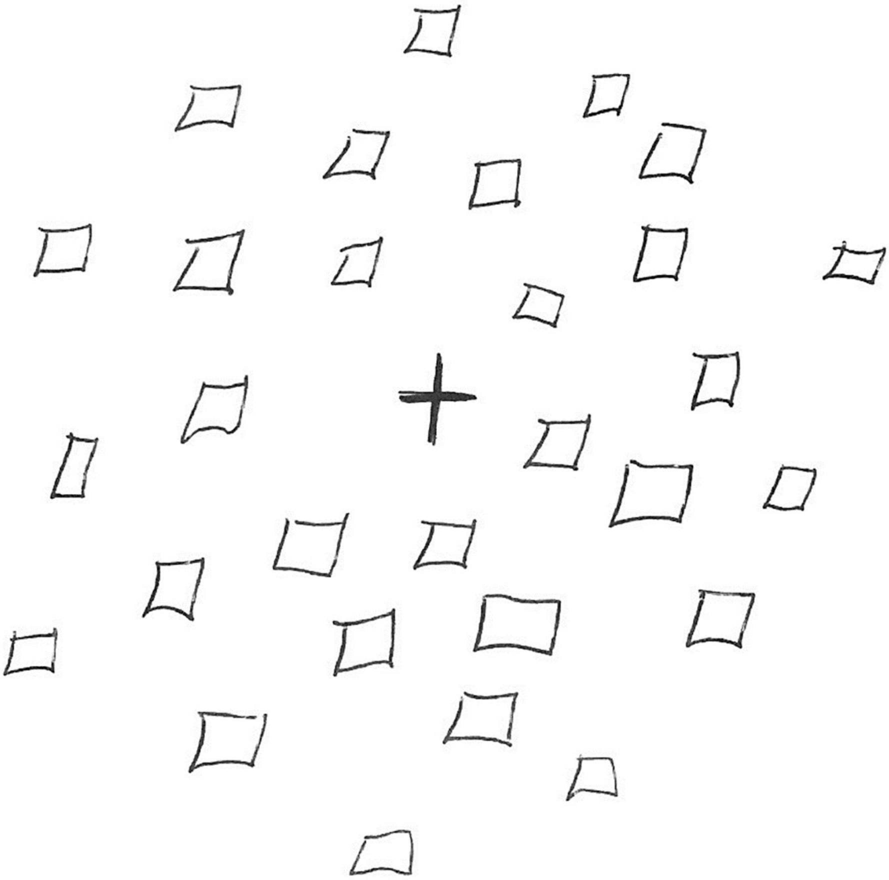

- Other space (freely hand-drawn)

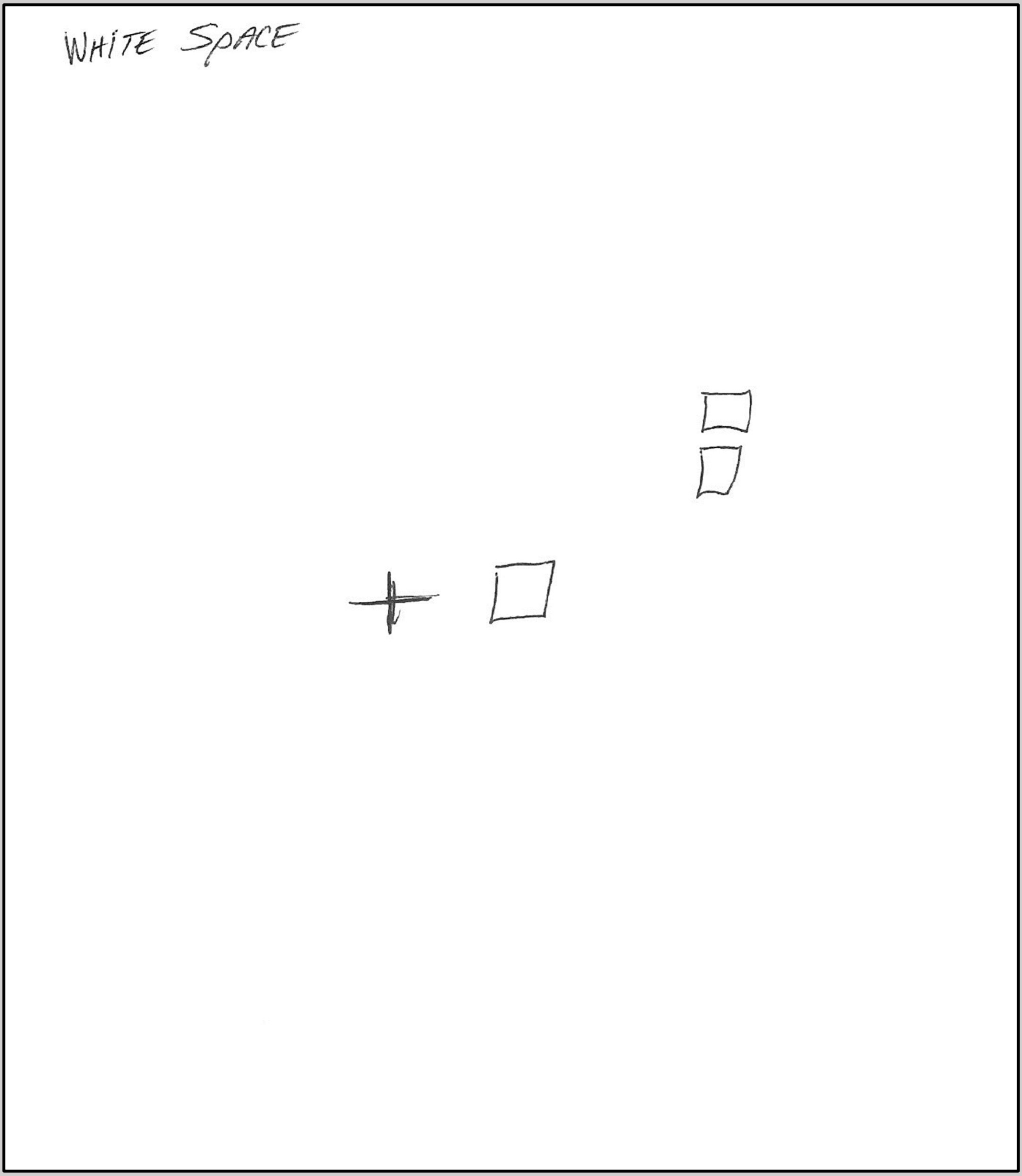


- Other space (freely hand-drawn)
