## Supplementary material for "Non-Ordinary Visual Spaces, Self-Motion and Sense of Agency in Near-Death Experiences": Sequence Descriptions.pdf

### Legend of Pictograms Representing NDE Spaces

#### NDE Spaces of Conical Type: A Shapes

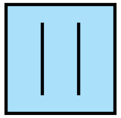

**A1**

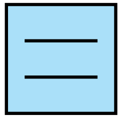

**A2**

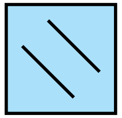

**A3**

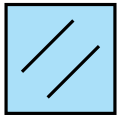

**A4**

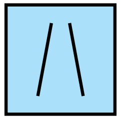

**A5**

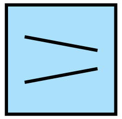

**A6**

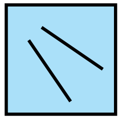

**A7**

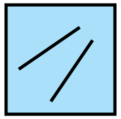

**A8**

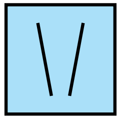

**A9**

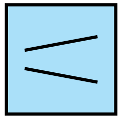

**A10**

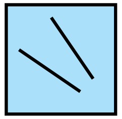

**A11**

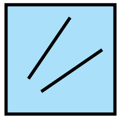

**A12**

### NDE Spaces of Elliptic Type: B and C Shapes

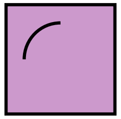

**B1**

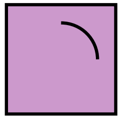

**B2**

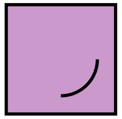

**B3**

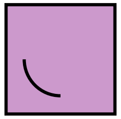

**B4**

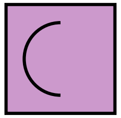

**B5**

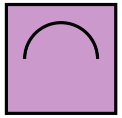

**B6**

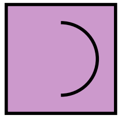

**B7**

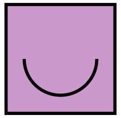

**B8**

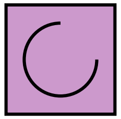

**B9**

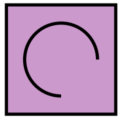

**B10**

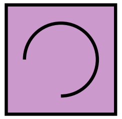

**B11**

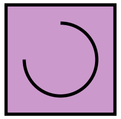

**B12**

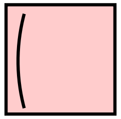

**C1**

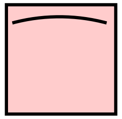

**C2**

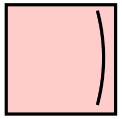

**C3**

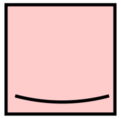

**C4**

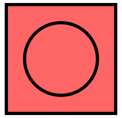

**C5**

### Exceptions

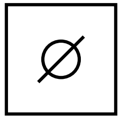

**No space**

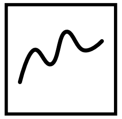

**Other space (freely hand-drawn)**

| **Subject Number** | **OBE Dissociative** | **Sequence of NDE Spaces** | **OBE Associative** |
|---|---|---|---|
| 1 | YES | 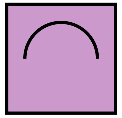 **B6** 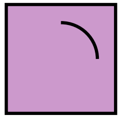 **B2** 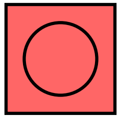 **C5** 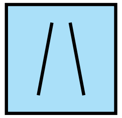 **A5** | NO |
| 2 | NO | 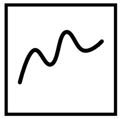 **Other space (freely hand-drawn)** | NO |
| 3 | NO | 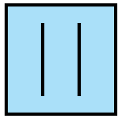 **A1** 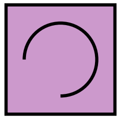 **B11** | NO |
| 4 | YES | 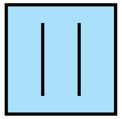 **A1** 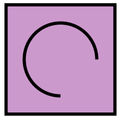 **B10** | NO |
| 5 | YES | 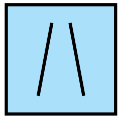 **A5** 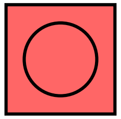 **C5** | YES |

| **Subject Number** | **OBE Dissociative** | **Sequence of NDE Spaces** | **OBE Associative** |
| --- | --- | --- | --- |
| 6 | YES | 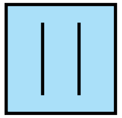 **A1** 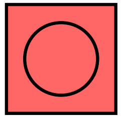 **C5** 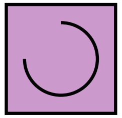 **B12** 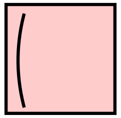 **C1** 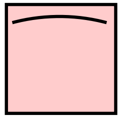 **C2** 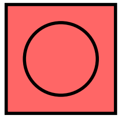 **C5** | YES |
| 7 | YES | 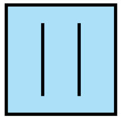 **A1** 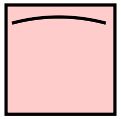 **C2** | NO |
| 8 | YES | 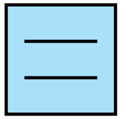 **A2** | NO |
| 9 | NO | 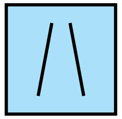 **A5** 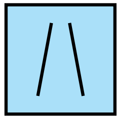 **A5** | YES |
| 10 | NO | 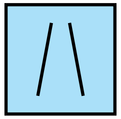 **A5** 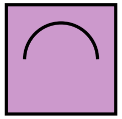 **B6** 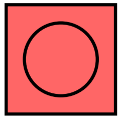 **C5** 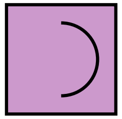 **B7** 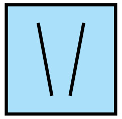 **A9** | YES |

| **Subject Number** | **OBE Dissociative** | **Sequence of NDE Spaces** | **OBE Associative** |
|---|---|---|---|
| 11 | YES | 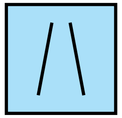 **A5** 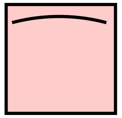 **C2** 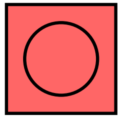 **C5** 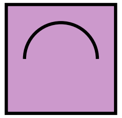 **B6** 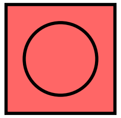 **C5** 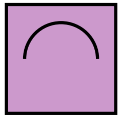 **B6** 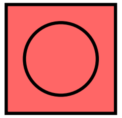 **C5** 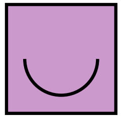 **B8** | YES |
| 12 | NO | 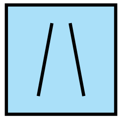 **A5** 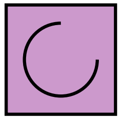 **B9** 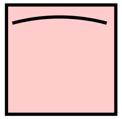 **C2** | YES |
| 13 | YES | 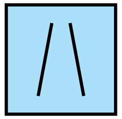 **A5** 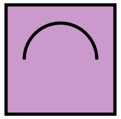 **B6** | NO |
| 14 | YES | 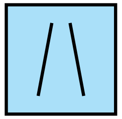 **A5** 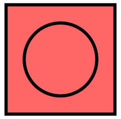 **C5** | YES |
| 15 | NO | 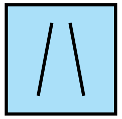 **A5** 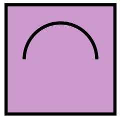 **B6** | YES |

| **Subject Number** | **OBE Dissociative** | **Sequence of NDE Spaces** | **OBE Associative** |
| --- | --- | --- | --- |
| 16 | NO | 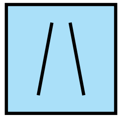 **A5** 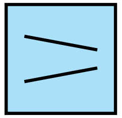 **A6** 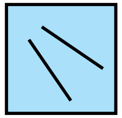 **A7** 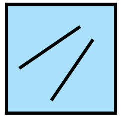 **A8** 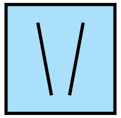 **A9** 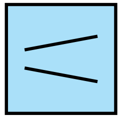 **A10** 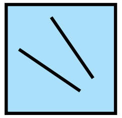 **A11** 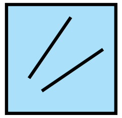 **A12** | NO |
| 17 | YES | 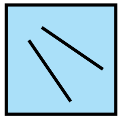 **A7** 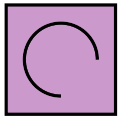 **B10** 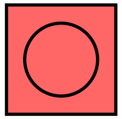 **C5** | NO |
| 18 | NO | 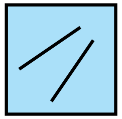 **A8** 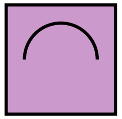 **B6** 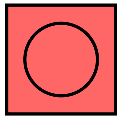 **C5** | NO |
| 19 | YES | 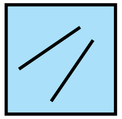 **A8** | NO |
| 20 | NO | 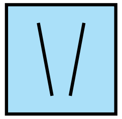 **A9** 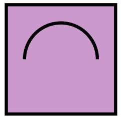 **B6** 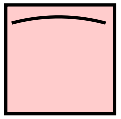 **C2** 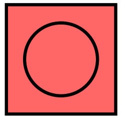 **C5** | YES |

| Subject Number | OBE Dissociative | Sequence of NDE Spaces | OBE Associative |
|---|---|---|---|
| 21 | NO | 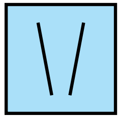 **A9** 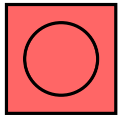 **C5** 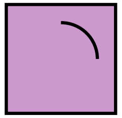 **B2** 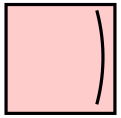 **C3** 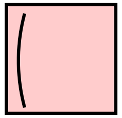 **C1** 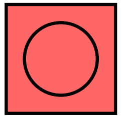 **C5** | YES |
| 22 | NO | 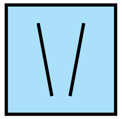 **A9** 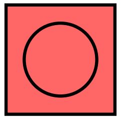 **C5** | NO |
| 23 | NO | 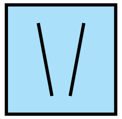 **A9** 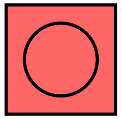 **C5** 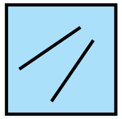 **A8** | NO |
| 24 | YES | 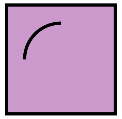 **B1** | YES |
| 25 | NO | 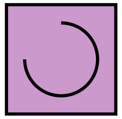 **B12** 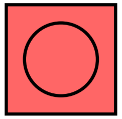 **C5** 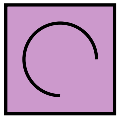 **B10** 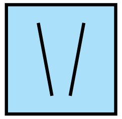 **A9** | NO |

| **Subject Number** | **OBE Dissociative** | **Sequence of NDE Spaces** | **OBE Associative** |
| --- | --- | --- | --- |
| 26 | NO | 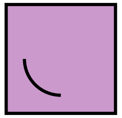<br>**B4** | NO |
| 27 | NO | 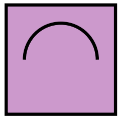<br>**B6** | NO |
| 28 | NO | 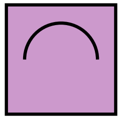 **B6**<br>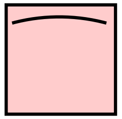 **C2**<br>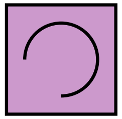 **B11** | NO |
| 29 | YES | 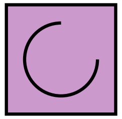 **B9**<br>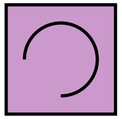 **B11**<br>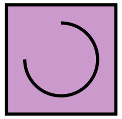 **B12** | YES |
| 30 | YES | 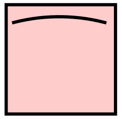<br>**C2** | YES |

| **Subject Number** | **OBE Dissociative** | **Sequence of NDE Spaces** | **OBE Associative** |
| --- | --- | --- | --- |
| 31 | NO | 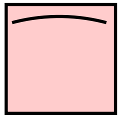<br>**C2** | NO |
| 32 | NO | 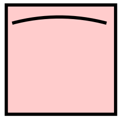 **C2**<br>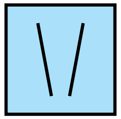 **A9** | NO |
| 33 | YES | 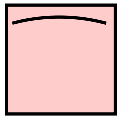<br>**C2** | YES |
| 34 | YES | 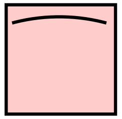<br>**C2** | YES |
| 35 | NO | 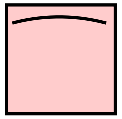<br>**C2** | NO |

| **Subject Number** | **OBE Dissociative** | **Sequence of NDE Spaces** | **OBE Associative** |
| --- | --- | --- | --- |
| 36 | NO | 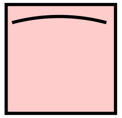<br>**C2** | NO |
| 37 | YES | 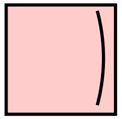<br>**C3** | NO |
| 38 | NO | 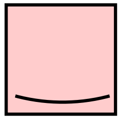<br>**C4** | NO |
| 39 | YES | 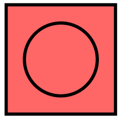<br>**C5** | YES |
| 40 | NO | 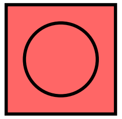<br>**C5** | YES |

| **Subject Number** | **OBE Dissociative** | **Sequence of NDE Spaces** | **OBE Associative** |
|---|---|---|---|
| 41 | YES | 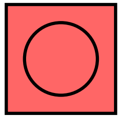 **C5** 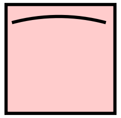 **C2** | NO |
| 42 | YES | 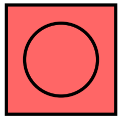 **C5** 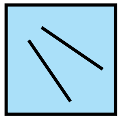 **A7** 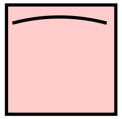 **C2** | YES |
| 43 | NO | 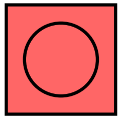 **C5** 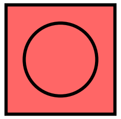 **C5** | NO |
| 44 | YES | 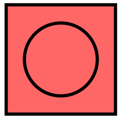 **C5** | YES |
| 45 | NO | 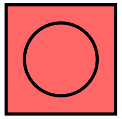 **C5** | NO |

| **Subject Number** | **OBE Dissociative** | **Sequence of NDE Spaces** | **OBE Associative** |
| --- | --- | --- | --- |
| 46 | NO | 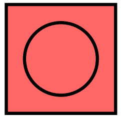 **C5** 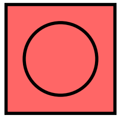 **C5** | YES |
| 47 | YES | 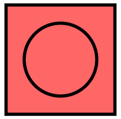 **C5** 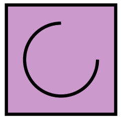 **B9** 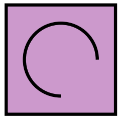 **B10** 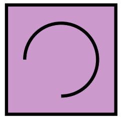 **B11** 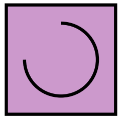 **B12** | NO |
| 48 | NO | 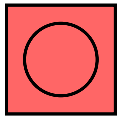 **C5** | NO |
| 49 | NO | 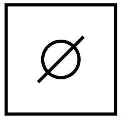 **No space** | YES |
| 50 | YES | 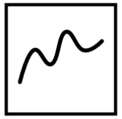 **Other space (freely hand-drawn)** 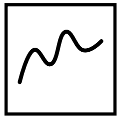 **Other space (freely hand-drawn)** | NO |
